# CoreEnrich: A Local LLM-Assisted Tool for Interpreting GSEA Results

**DOI:** 10.64898/2026.12.28.774338

**Authors:** Anthony S. Castanza, Aditya Parmar, David Eby, Helga Thorvaldsdóttir, Jill P. Mesirov

## Abstract

Gene Set Enrichment Analysis (GSEA) is a popular method for gaining insight into the underlying biological mechanisms in gene expression data through the identification of significantly activated or dysregulated biological pathways and processes typically provided as gene sets from the Molecular Signatures Database (MSigDB). Here we introduce CoreEnrich, a tool designed to facilitate the interpretation of GSEA results. The results of enrichment analysis may include dozens or hundreds of high scoring biologically annotated gene sets which may contain shared genes or mechanistic overlap. Users have traditionally been expected to manually interpret these results for relevant biological insight on their experiment. CoreEnrich extends the GSEA workflow by extracting the genes that drove the high scoring sets in user’s enrichment results and performing automated structured prompting of embedded Large Language Models (LLMs). This method provides interpretation of the GSEA results in structured reports generated from granular mechanistic analysis with summarization to high level overviews. Here we present the CoreEnrich tool, alongside analysis of three previously published datasets to demonstrate and validate the CoreEnrich capabilities. The tool is freely available as both Python code and desktop applications for Windows and MacOS.

## Main Text

Gene Set Enrichment Analysis (GSEA)^1^ is a cornerstone of functional genomics, providing a robust framework for identifying activated biological pathways and processes in gene expression data. In the Gene Set Enrichment Analysis (GSEA) method, predefined gene sets annotated by their involvement in specific biology are assessed for a statistically significant bias toward the top or bottom of a ranked list typically resulting from differential expression of a perturbation experiment. The results of the GSEA method, the significantly perturbed gene sets, allow researchers to move beyond the single “gene of interest” level of analysis to a broader assessment of how collections of genes, that are known to have some recognized association, are shifting collectively within the regulatory landscape of the experiment. This provides more insight into pathway level changes that which are potential targets for additional experimental investigation. Through the Molecular Signatures Database (MSigDB)^2,3^, users of GSEA can access a plethora of annotated gene sets covering a diverse array of biological processes and perturbational responses for use in enrichment testing. In order to identify the candidate gene sets of interest, GSEA utilizes a modified running-sum Kolmogorov-Smirnov statistic^4^ (K-S) to calculate enrichment scores, with significance evaluated by empirical permutation-based testing^1^.Through the statistical assessment of positively enriched (“co-upregulated”) and negatively enriched (“co-downregulated”) gene sets, the enrichment results can provide key insight into the biology perturbed in the experiment. However, interpreting these results can be complex, e.g., if GSEA returns many significant sets that require manual investigation to determine how enrichment relates to the biology being studied. Indeed, in that case the significant sets may overlap or represent the same biological process.

One avenue for interpretating results is to focus the member genes of the significantly enriched sets that contributed most strongly the enrichment signal. In the GSEA method, a gene set is scored by walking the genes in the ranked input dataset and calculating a running sum that is incremented by each hit (a gene in the ranked list that is in the set) and is decremented by each miss (a gene in the ranked list that is not in the set). The maximum score obtained for the running sum is that set’s Enrichment Score. The “hit” genes that contributed to the maximum running sum are typically referred to as the “leading-edge genes” (see Figure 1). These genes, which can also be considered the “core driver” genes of an enrichment score, are often shared across multiple high-scoring gene sets and likely reflect common underlying mechanisms, making them strong candidates for drivers of the phenotypes being studied. The GSEA software provides a “Leading Edge Analysis” tool, which extracts the leading-edge genes from the high-scoring gene sets and plots the overlap of those genes across the candidate sets, allowing users to view these common drivers of enrichment. Further assessment of these overlapping leading-edge driver genes can then provide insight into the broader molecular processes that expression shifts might drive. This investigation is typically performed manually by review of the individual genes or aided by methods such as overlap statistic tests, and one such option is also provided as an MSigDB tool (https://www.gsea-msigdb.org/gsea/msigdb/human/annotate.jsp). However, this process has historically been both subjective and time consuming. To help interpret these complex molecular pictures we present CoreEnrich, a new tool designed to automate the extraction and interpretation of “core driver genes” from GSEA results.

**Figure 1:**
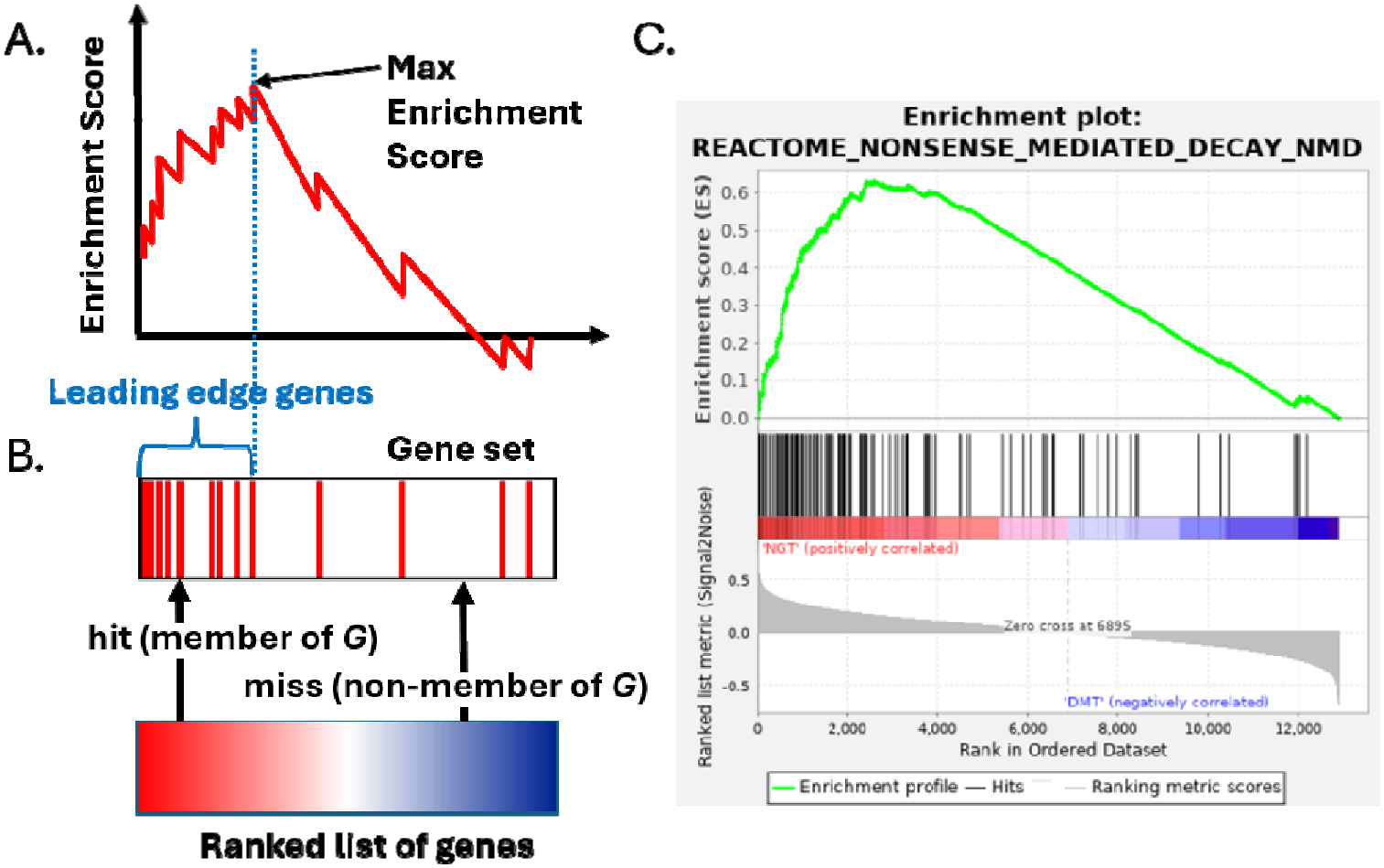
The GSEA Enrichment Plot. A. The enrichment score is calculated as the maximum deviation from zero obtained when computing the K-S derived running sum. B. The “Leading Edge” genes are those “hits” obtained from the gene while walking the ranked list set before the maximum score is obtained. C. An example of a real GSEA enrichment plot showing how the enrichment score curve and gene set genes are represented along the ranked list.

Tools like GeneGPT^5^, GeneAgent^6^, and GSAI^7^ have previously demonstrated the potential of Large Language Models (LLMs) to generate accurate functional annotations for arbitrary gene lists. The CoreEnrich software employs LLMs to provide a systematic interpretation report of GSEA leading-edge results. However, CoreEnrich differs from these tools in that its focus is the interpretation of GSEA results. CoreEnrich is constructed around a locally hosted open weight LLM to perform analytical steps in a defined, end-to-end, leading-edge analysis pipeline including; gene extraction, annotation, summarization, and report generation. In this method, clusters of leading-edge genes from enriched gene sets are extracted based on user-tuned statistical thresholds and annotated with canonical gene functional information. These annotated clusters are then structured into LLM prompts and fed into a multi-round prompting pipeline. The pipeline first produces an analysis of the biological processes underlying each cluster of leading-edge genes, then summarizes each cluster analysis, and integrates them into high-level reports of perturbed biological systems in the dataset. Through this application of LLMs, we provide a tool that quickly and effectively generates biologically meaningful summary reports on investigators’ experiments that are based on validated functional annotations and presented in plain, human readable text.

## Results

### The CoreEnrich Tool

The automated CoreEnrich analysis pipeline (Figure 2) consists of the following steps:

**Figure 2:**
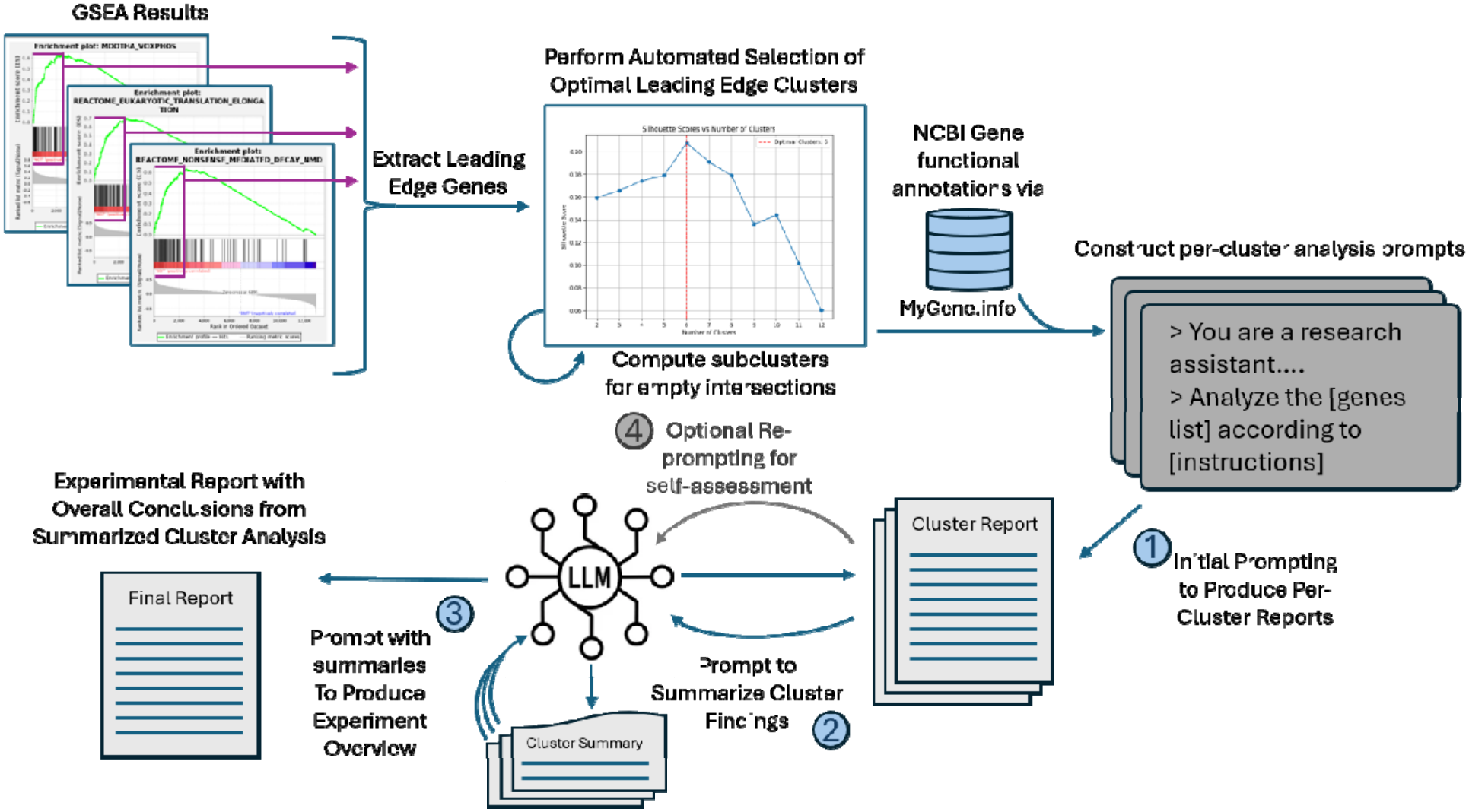
Diagram of CoreEnrich Leading Edge Analysis Pipeline. Users first perform gene set enrichment analysis (GSEA) and select thresholds to define gene sets of interest. The software then selects the leading-edge component genes from each set that passes the user-defined thresholds. The sets are then clustered by the selected component genes to obtain an optimal number of leading-edge gene clusters. Sub-clustering is performed as needed to resolve cases where no core drivers are shared among all selected leading-edge components. The pipeline then retrieves functional annotations for genes within each cluster, and packages these annotated genes into structured prompts for analysis. A language model is (1) prompted with each cluster’s annotated data to generate detailed interpretations, (2) prompted again with these individual cluster reports to produce brief cluster-level summaries, and finally (3) prompted with all cluster summaries to generate a high-level overview of the biological findings. Optionally, a second-pass self-assessment (4) can be performed on the cluster-level reports.

1) Extract the leading-edge genes from a selection of the top scoring gene sets; the selection is based on user-defined thresholds for enrichment and significance. 2) Identify clusters of the selected gene sets whose leading-edge components significantly overlap and thus are likely to be driven by similar underlying molecular mechanisms. 3) Retrieve functional annotations from online databases for the genes in the each of the identified clusters. 4) Insert the obtained gene annotation information into a predefined optimized LLM prompt template. 5) Use the constructed prompts to perform a Prompt-Response query on a user-selected LLM. 6) Per-cluster summarization. 7) Generate a global “biological themes” report.

The final structured report contains the complete analysis summary, each cluster summary, and the underlying cluster analysis. It is provided as a formatted HTML document that can be viewed in a web browser, as well as a structured JSON file that can be read by other tools. The pipeline also produces additional detailed supplementary files that capture the complete prompts and responses, including any reasoning supplied by the model, as well as all input parameters including filtering thresholds. By including the model inputs and outputs for all stages of analysis, users can trace any conclusions from the high-level report directly to their cluster of origin, and to the specific genes that the model has determined drive that mechanism. This also helps ensure reproducibility of results.

In order to make the CoreEnrich tool available to a broad audience, we provide it as both a Python script for running on the command line and as a desktop application with a friendly user interface that is implemented utilizing PySide6 and bundles an internal Python virtual environment. The internal model runner utilizes the llama.cpp back-end compiled for Vulkan (Windows, Linux) or Metal (MacOS) to provide high-performance GPU acceleration by default, with optional CPU fallback for systems with insufficient GPU compute capabilities.

To run the CoreEnrich tool the user provides an input file of GSEA results and optionally adjusts default parameters for gene set selection and the LLM. Parameters include thresholds used to select the top scoring gene sets from which to extract the leading-edge genes. These are based on the GSEA enrichment and significance statistics, including the normalized enrichment score (NES), which is the computed K-S statistic enrichment score normalized against the null distribution to correct for gene set size (see Subramanian et al.^1^ for details), the nominal p-value produced by GSEA’s empirical p-value estimation method (nom p-value), and the False Discovery Rate (FDR). Other parameters are designed to seamlessly handle prompt construction and LLM inference computations. To provide further context for the final report generation summarization step, the user can optionally provide plain text descriptions of the underlying experiment that was analyzed by GSEA. All parameters, including any set seeds, are logged to files stored in the result directory for a given analysis run.

### Application of the CoreEnrich Pipeline

We applied the CoreEnrich pipeline implementation to the analysis of three test datasets from published studies in different biological domains and compared CoreEnrich results to the published findings. These studies included: (1) a study of lung biopsy samples from 8 patients with nodular, self-limiting pulmonary sarcoidosis and 7 patients with progressive fibrotic pulmonary sarcoidosis^8^; (2) a study of 20 muscle biopsies from healthy subjects and 20 muscle biopsies from sarcopenic subjects^9^; and finally (3) pre-treatment melanoma biopsies of 13 progressor vs. 15 non-progressor patients^10^. In all cases GSEA was performed with the GSEA default value of 1000 phenotype permutations to assess significance. We describe the results of our reanalysis below. See the Supplementary Information for the full CoreEnrich output reports, which provide more detail including full prompts and model responses.

#### 1. Pulmonary Sarcoidosis

In this study of pulmonary sarcoidosis^8^ (GSE19976), gene expression profiles were obtained from transbronchial biopsies of granulomatous areas in 7 patients with progressive pulmonary disease and 8 patients with active, self-limiting disease. GSEA and manual leading edge analysis were performed by the authors. This manual approach identified 10 core categories of biological perturbations including: Response to Stimulus, Leukocyte Activation, Cytokine Production, Immune System Development, Signal Transduction, Apoptosis, Cell Proliferation, Mitosis, Homeostasis, and “Others”, with NF-κB and JAK-STAT cascades emerging as key signaling components.

In our reanalysis of the data, we performed GSEA using the MSigDB 2025.1 release of the KEGG Medicus gene set collection. CoreEnrich was then run on the results selecting leading-edge components using the top 15% of enriched sets by normalized enrichment score (NES) and further restricted to just those that pass a nominal p-value cutoff of 0.05 and an FDR cutoff of 0.25. These selection criteria yielded 41 gene sets that resolved into 19 clusters from which the leading-edge genes were extracted for annotation and prompting via the CoreEnrich process.

CoreEnrich analysis of the genes from these 19 clusters identified five major themes which recapitulate and expand on the findings of the original study. Specifically, themes reflecting Pro-inflammatory Signaling and Innate Immune Activation (Theme 1), Accelerated Cell Cycle Progression and Mitotic Dysregulation (Theme 2), MAPK Signaling and Survival Pathways (Theme 3), Cytoskeletal Remodeling and Microbicidal Capacity (Theme 4), and Stress Response and Regulatory Feedback (Theme 5). These themes included genes reflective of coordinated alpha interferon signaling (Cluster 2: *IFNA1, IFNA10, IFNA16*, etc.), chemokine expression and G-protein subunits involved in immune cell recruitment (Cluster 16: *GNA12* and *GNA13, CCL2, CCL3, CCL4*, etc.), and JAK3/STAT signaling cascades (Cluster 9). Indications of activation of the MAPK cascade (Cluster 15: *KRAS, ARAF, MAP2K1*, and *SRC*), G-protein coupled receptor modulation (Cluster 5), phosphatase-mediated regulatory feedback (Cluster 18), and NF-κB activation (Cluster 4: *IRAK1, IRAK4, MYD88*) consistent with its established role as a central inflammatory driver in granulomatous disease^11^.

The theme related to Accelerated Cell Cycle Progression and Mitotic Dysregulation, reflects a corollary of the original study’s categorizations of altered cell proliferation and mitosis. These included pathways driving S phase entry and proliferation via the E2F transcription factor family (Cluster 11), and DNA replication machinery (Cluster 12), mitotic spindle integrity (Cluster 6: *AURKB* and *PLK1*), and anti-apoptotic survival (Cluster 13: *BIRC5, XIAP*). Our analysis also highlights additional homeostatic and cellular adaptations, such as stress-induced G1 arrest and mitochondrial apoptosis (Cluster 19: *TP53, CDKN1A, GADD45*), cytoskeletal remodeling and cell motility driven (Cluster 14), and NADPH oxidase assembly and reactive oxygen species generation (Cluster 10) emphasizing the known role of oxidative stress in tissue remodeling in sarcoidosis^12^.

#### 2. Sarcopenia

We reanalyzed a dataset of 40 muscle biopsies, 20 from sarcopenia patients and 20 from age-matched controls^9^ (GSE111016). The original study demonstrated that sarcopenic muscle exhibited significant downregulation of pathways associated with mitochondrial function, including oxidative phosphorylation, the TCA cycle, and mitochondrial translation. The authors described these findings as a “prominent transcriptional signature of mitochondrial bioenergetic dysfunction in [sarcopenic] skeletal muscle”, which was linked to reduced expression of PGC-1α and ERRα, a pathway known to be involved in the dysregulation of mitochondrial biogenesis in diabetes^13^, along with repression of genes controlling mitochondrial dynamics and the mitochondrial unfolded protein response (UPR^mt^).

For our reanalysis, we performed GSEA with the MSigDB 2025.1 release of the GO Biological Process gene set collection, again using 1000 phenotype permutations, and then applied CoreEnrich to select leading-edge components from the top 15% of sets by NES, with a nominal p-value<=0.01 to account for high FDR values in the dataset. This approach yielded 46 gene sets which resolved into 28 clusters of leading-edge components whose genes which were summarized to four broadly connected molecular themes; Mitochondrial Dysfunction and Bioenergetic Collapse (Theme 1), Proteostasis and Redox Homeostasis Impairment (Theme 2), Metabolic Reprogramming and Xenobiotic Processing (Theme 3), Cellular Proliferation, Genomic Integrity, and Neuroendocrine Signaling (Theme 4).

Mirroring the original integrated molecular profile, the prominent pathological drivers identified in our reanalysis reflected mitochondrial bioenergetic collapse and proteostatic failure consistent with known aspects of sarcopenia pathology. The primary feature was downregulation of genes across six clusters associated with electron transport chain (ETC) Complexes I-V, OXPHOS assembly, and electron transfer capacity. These bioenergetics failures were coupled with impaired TIMM/SAM-mediated protein translocation (Clusters 5, 6: *TIMM21, TIMM23, SAMM50*), disrupted cristae morphology (Cluster 6: *CHCHD3, CHCHD10, MICOS13*), reduced mitoribosome assembly (Cluster 11: many *MRPL* and *MRPS* components), and compromised TCA cycle and pyruvate transport pathways (Cluster 25: *PDHA1, PDHB, MPC2*). Concurrently, downregulated proteostasis and redox networks (Theme 2) indicated potentially diminished chaperone-mediated folding and ERAD activity (Cluster 28: *CCDC47*), and ubiquitin-mediate degradation (Cluster 16: *UBB, USP15*). Disruption of protein homeostasis associated with altered regulation of the ubiquitin-proteosome system are recognized, but poorly understood processes in muscle aging and sarcopenic pathogeneis^14^.

In contrast, compensatory metabolic and adaptive stress responses genes were upregulated in the dataset (Themes 3 & 4). Coordinated upregulation of a Cytochrome P450 cluster was indicated to potentially contribute to metabolic disfunction through altered fatty acid processing and steroid metabolism (Clusters 15, 22: *CYP4A11, CYP4F12, CYP3A5, AKR1B15*) alongside shifts in glucose and insulin signaling (Cluster 23: *C1QTNF12, ECHDC3, SERPINA12*). Furthermore, cell cycle checkpoints and nucleotide excision repair were activated (Cluster 12: *MRE11, MDC1, FANCD2, XPC*), likely in response to replication stress, while calcineurin/NFAT, PI3K, and JAK/STAT signaling pathways increased (Cluster 8: *SMO, JAK2, PIK3R2, CHP2, PRKACA*), pathways known to be essential for maintaining muscle mass and regulation of myofiber phenotypes^15^ possibly indicating compensatory attempts at upregulating proliferative mechanisms driven by the accelerated loss of fast-twitch fibers observed in Sarcopenia^16^.

#### 3. Melanoma Progression

We performed a reanalysis of pre-treatment biopsies of progressor (N=13) vs. non-progressor (N=15) Melanomas^10^. Raw counts data was retrieved from GEO (GSE78220) [REF] and normalized using DESeq2’s^17^ internal methods. GSEA was performed using the MSigDB 2025.1 release of the GO Biological Process gene set collection, with 1000 phenotype permutations. CoreEnrich was applied to select leading-edge components from the top 15% NES scoring sets, with a nominal p-value cutoff of 0.05, and an FDR cutoff of 0.25. As in the original study, statistically significant enrichment of gene sets was only observed for the progressor phenotype, yielding 14 clusters of leading-edge components whose genes associated with the anti-PD1 resistance phenotype constructed from 23 gene sets passing the selection criteria. Analysis of these gene sets derived 5 core themes TGF-beta Signaling and Epithelial-Mesenchymal Transition (EMT) (Theme 1), Angiogenesis and Vascular Remodeling (Theme 2), Extracellular Matrix (ECM) Biosynthesis and Structural Dynamics (Theme 3), Developmental Signaling and Cellular Plasticity (Theme 4), and Metabolic and Endocrine Regulatory Shifts (Theme 5). Importantly, key transcriptional signatures identified in this reanalysis including enrichment for EMT, Angiogenesis, and WNT/β-catenin signaling, reflect the core findings of the original study^10^, while providing additional insight into potential underlying mechanisms.

The primary EMT program (Theme 1) is driven by upregulation of genes associated with TGF-β superfamily ligand-receptor complexes (Cluster 1: *BMP2, BMP4, ENG, TGFB3, TGFBR2*), β-catenin activation and anti-apoptotic signaling via the Akt pathway (Cluster 7: *CCN4, GDF5, GLI3*). Coordinated developmental signaling and cellular plasticity (Theme 4) further reinforce this presence of a molecular program for this aggressive state through upregulation of EMT associated Wnt pathway modulation though epigenetic repressors such as *SNAI1* and *SNAI2*^18^, and against antagonists like DKK1 (Clusters 10, 12: *DKK1, SFRPs, WNT5A/B*). The upregulation of Dickkopf-1 (*DKK1*), an inhibitor of canonical Wnt signaling in Cluster 10, is linked to creating an immunosuppressive microenvironment through regulation of myeloid-derived suppressor cells (MDSCs)^19^. Concurrently, vascular development and pro-angiogenic signaling (Theme 2) are heavily driven by the *VEGFA*-*KDR* axis and lymphangiogenic factors (Clusters 2, 6, 9, 11: *VEGFA, VEGFC, VEGFD, FLT4, KDR*), supporting pathological vascularization and metastatic expansion.

Together with increased expression of Extracellular Matrix components (Theme 3; Clusters 4, 6, 8) featuring collagen processing (*LOXL2, P4HA1*) and cytoskeletal motor dynamics (*MYH9, GSN, DNM2*), these processes point to a dense, fibrotic tumor microenvironment. This pro-fibrotic environment driven by TGF-β and ECM regulators is known to cause T-cell exclusion from tumors and limit checkpoint blockade immunotherapy efficacy^20^. Furthermore, Theme 5 documents metabolic adaptation and survival signaling under immune pressure, including apoptotic pathway shifts (Cluster 8). In the context of therapeutic failure, these combined features suggest that anti-PD1 therapy resistance in this cohort is driven by a WNT and TGF-β driven transcriptional program enabling immune-excluding fibrosis, developmental plasticity that protects tumor cells from immune-mediated clearance, while facilitating increased angiogenesis.

## Discussion

The integration of LLMs into the GSEA workflow addresses a long-standing lack of tools for high-level results interpretation in traditional post-GSEA analysis interpretation. The CoreEnrich analytical pipeline extracts leading-edge driver genes from high-scoring gene sets in GSEA results, annotates those genes with their canonical functional details. Then, leveraging the ability of LLMs to ingest, synthesize, and summarize large amounts of text, it processes and summarizes the detailed functional information for these genes into human-readable comprehensive reports.

By automating the process of leading-edge gene analysis, CoreEnrich significantly reduces the manual effort and potential biases (e.g., focus on “favorite” genes) associated downstream interpretation. CoreEnrich currently supports results files produced by the tools that implement the original GSEA method, available at gsea-msigdb.org. However, the pipeline could be adapted to any form of gene set enrichment analysis that returns significance statistics and prioritized genes for multiple sets.

CoreEnrich employs several methods to ensure reliability of the results. Retrieving NCBI detailed gene annotations at runtime directly from the live MyGene.info API^21,22^ web service ensures that current knowledge on gene functions is always used in the analysis, rather than fully relying on either the model’s general knowledge training or from bundled data that could become stale. The division into gene clusters derived from the enrichment results, rather than a single “all-in-one” analysis of the leading-edge genes from the top scoring gene sets, keeps prompts small and mechanistically coherent, allowing CoreEnrich to utilize local, small-footprint open-weight models for inference. Performing local analysis prevents the need for retransmission of scientific data, with the only external queries consisting of simple gene lists for mechanistic detail retrieval and no analytical context leaving the user’s local system. By default, several open-weight models from the Google Gemma 4 family^23^ are provided, as well as Microsoft’s open-source Phi4-mini^24^ reasoning model, with an extensible model management UI to allow users to perform analysis using public models from the HuggingFace repository. Support for OpenAI models served via API is also available for users who can supply an API key. However, the user should be aware that utilization of these proprietary models results in the transmission of gene lists and analysis prompts to the 3^rd^ party host service. Moreover, use of 3^rd^ party A.I. services for scientific data analysis may allow such services to use this supplied data in accordance with their revisable terms of service which frequently allow it to be used for their own research purposes. For example, the ethical controversy regarding the A.I. derived solutions to Navier–Stokes around unconfirmed possibilities of the hosting provider making use of their access to researcher’s chat discussions in the development of their own solution^25^.

CoreEnrich is primarily intended to perform analysis using local LLMs run on user’s hardware. Performing LLM inference using GPUs significantly accelerates inference speed, however, there are tradeoffs between (1) the number of model layers that can be fit in GPU memory, and (2) the context window available for the analysis prompts, data, and model responses. To address this, CoreEnrich implements active balancing of context window scaling and GPU layer offloading. These mechanisms also allow the requested context window to scale as needed for the variable cluster sizes and the longer summarization prompts while penalizing response generation speed through pushing layers to CPU-bottlenecked compute as minimally as possible. CoreEnrich includes support for preserving output from “reasoning” models when the default model parameters enable this functionality, such as is the case with the Phi-4 model. Reasoning output allows the model to first work through the gene lists step-by-step to effectively consider their functions and generate draft text before producing the final cluster analysis and may help to reduce hallucinations when the model has been trained to do so. CoreEnrich currently supports reasoning outputs when they are generated by the model. However some models, such as the Gemma4 series utilized by default, support this functionality but have it disabled by default by the model developers.

Examples of hallucinations produced by earlier versions of this tool included the invention of the non-existent gene “LYSYLD1” in reanalysis of melanoma progression instead of the lysyl oxidase genes that were present in the input data (LOXL1 and LOXL2), as well as a reference to COL17A1, which exists, but was not one of the collagen genes that were upregulated in the underlying molecular data from the study. We made numerous adjustments and optimizations to the prompting language and input data structure to address and minimize hallucinations such as these. The approaches included the adoption of the per-cluster prompting and summarization methodology to ensure that analysis doesn’t exceed model context capabilities; and gene annotation approaches to break apart long repetitive gene lists with functional text that additionally provide the model current evidence when constructing mechanistic narratives. Additionally, by implementing a user interface for managing local models we allow users to easily retrieve newer models as they are made available, as improvements to the underlying LLM training are a major source of continued improvement to the analytical output. Importantly, CoreEnrich also includes an option for the model to perform self-assessment, effectively simulating the reasoning process by taking the initial cluster analysis and re-prompting the model to assess it for inaccuracies. This can be performed as an internal stage of the analysis, or as a per-cluster assessment after an analysis report has been completed, albeit at the loss of this information in the summary generation. As newer, more sophisticated models are developed, particularly with more focus on internal reasoning and self-validation, we expect the rate of these inaccuracies to decrease further, particularly when coupled with these explicit instructions for self-assessment and results validation.

While the issue of hallucinations is persistent across fields that have adopted LLM based technologies, LLM text summarization generation and analytical capabilities continue to improve. For the pulmonary sarcoidosis test case, the CoreEnrich method not only agreed with the original findings regarding immune activation but also provided a detailed overview of affected signaling pathways including the components of NF-κB hyperactivation, the cytokines associated with the likely immune dysfunction, and the mechanisms of pathogenic tissue remodeling. For sarcopenia, the reanalysis confirmed mitochondrial dysfunction while highlighting Genomic Instability/DNA Repair and oxidative stress as major pathologies and identifying potential compensatory mechanisms like calcium homeostasis signaling. For melanoma progression, the analysis validated key transcriptional signatures such as EMT, Angiogenesis, and WNT signaling, while offering additional insight into the convergence of immune-excluding fibrosis and survival signaling driving anti-PD1 resistance. These findings demonstrate the capability of the LLM-centric CoreEnrich approach to produce reasonable scientific analysis that can serve researchers as an initial overview of gold-standard enrichment analysis and

We have shown that the incorporation of LLMs into the post-analysis interpretation of GSEA results can provide investigators with a reasonable and largely comprehensive overview of known perturbed biology within their expression study results. It can also highlight specific mechanisms that are likely to be high-priority targets for additional investigation. The CoreEnrich tool performs this LLM-based analysis of GSEA results using a methodology that is designed to produce a robust report following GSEA’s best practices. It minimizes the variance of LLM text generation while respecting user data privacy by using local models, while allowing for knowledge updates through the use of live gene annotations.

## Online Methods

### CoreEnrich Pipeline: Further Details

#### GSEA Results Parsing and Statistical Extraction

CoreEnrich extracts enrichment data from GSEA output by ingesting a ZIP file of a given GSEA analysis run and parsing the XML “enrichment database” (results.edb) included as part of GSEA’s default outputs. The parser extracts gene sets passing thresholds for the Normalized Enrichment Score (NES), either using a percentile filter (default) or absolute values, nominal p-value (pVal), and False Discovery Rate (FDR). From each passing gene set, leading-edge membership is reconstructed from HIT_INDICES, and RANK_AT_ES, considering the sign of the NES. In simple terms, positive and negative sets are handled from opposite ends of the ranked list. For positive enrichment, we keep “hits” (genes from the ranked list in the set of interest) up to the peak (index ≤ RANK_AT_ES), and for negative enrichment, we keep hits from the trough downward (index ≥ RANK_AT_ES). The extracted leading-edge genes are parsed into a gene-by-gene-set matrix that is binarized and transposed for subsequent gene-set clustering steps.

The implementation incorporates user-configurable parameters for the statistical thresholds (default: |NES| ≥ 0.5, pVal ≤ 0.05, FDR ≤ 0.25) that users can adjust based on their analysis stringency requirements. Consistent with GSEA methodological guidance, an FDR of ≤ 0.25 is commonly appropriate for phenotype permutation, while ≤ 0.05 is often preferred for gene-set permutation and GSEA Preranked analyses. Gene sets failing any threshold are excluded from downstream analysis.

#### Hierarchical Clustering

To subdivide the leading-edge components across all gene sets into reasonable subsets for analysis, CoreEnrich performs pairwise Jaccard distance clustering on the extracted binary matrix of gene-by-gene set membership. Jaccard distances are computed between every pair of gene sets, producing a distance matrix upon which average-linkage agglomerative clustering is performed (scikit-learn AgglomerativeClustering). The optimal number of clusters is selected by evaluating silhouette scores^26^ across all candidate cluster counts from 2 to the user-specified search maximum (default: 100). In order to determine the optimal clustering for the leading-edge components, two scores are computed: (1) the peak score before the first decrease in the silhouette curve, and (2) the global maximum silhouette score. To guard against over-partitioning the leading edge to preserve biologically coherent gene groups, the initial peak score is preferred unless the global maximum score exceeds the initial peak by 10%. This allows the software to prefer a small cluster number but to still escape a “local maximum” when a dramatically better clustering solution is available. A silhouette plot is generated to provide the user with a quality-assessment view of the selected clustering solution.

Once initial gene set clusters are selected, the gene selection for each cluster is determined by one of two strategies controlled by the “LEA Core” (--lea_core) parameter. In the default “intersection” mode, core genes represent those present in every gene set in the cluster. This represents a conservative gene selection where only driver genes directly impacting all gene sets in the cluster will be analyzed in subsequent steps. In this mode, any resulting clusters where the strict intersection is empty, CoreEnrich recursively re-clusters the parent cluster of the empty intersection up to three levels of depth until non-empty intersections are obtained. This approach is optimized for memory-constrained analysis where smaller clusters are better able to fit inside the context limitations imposed by system/GPU memory, or when it is scientifically desirable to assess only the strictly shared driver genes. A second “union” mode is also provided which includes any gene that appears in the leading-edge subset for any gene set assigned to a given cluster. This mode allows for a more holistic view of the potential processes involved in the clusters without the limitation of only assessing strictly shared driver genes. However, it does carry a significant tradeoff in the requirement for a much larger memory footprint to ingest the gene lists and the corresponding increase in computation run time.

#### Functional Annotation Retrieval

By default, CoreEnrich annotates genes in each cluster with functional descriptions derived from NCBI gene details retrieved via batch queries of the mygene.info API^21,22^ web service. For “full” mode annotations, NCBI gene summaries retrieved from mygene.info are lightly cleaned: boilerplate phrases are removed, and near-duplicate sentences across genes are filtered using TF–IDF cosine similarity (threshold = 0.8) to reduce redundancy in the prompt context. The detailed NCBI gene summaries are used as the most comprehensive source of data with an appropriate level of detail, including known molecular mechanisms and pathways, regulatory processes, and disease associations. Examples of removed boilerplate include “Alternative splicing results in multiple transcript variants encoding different isoforms” and “A pseudogene of this gene is located on the long/short arm of chromosome xyz.” These filtered annotations are then associated with their origin genes, assembled into cluster blocks, and formatted for inclusion in the LLM prompts. To support computationally constrained environments, an additional option is provided to include only the raw gene symbols in the prompts (disabling mygene.info annotation retrieval).

#### Prompt Construction and LLM Summarization

The analysis strategy comprises three primary prompts, each tailored to a subtask in the analytical process to guide the leading edge analysis procedure, plus one optional prompt used in the self-assessment method:

1. Cluster Analysis Prompt: Instructs the model to perform mechanistic interpretation of a cluster’s coordinated gene expression. The prompt provides gene symbols and functional descriptions (if configured), then requests identification of common biological features (pathways, regulatory relationships, functional annotations, associated diseases) directly derivable from the provided gene details. It includes explicit instruction for the model to avoid unsupported inferences and to ground all claims in the provided text.
2. Summary Prompt: Requests distillation of the cluster analysis into 1–2 sentences highlighting core biological implications.
3. Themes Prompt: Synthesizes summaries from all clusters into overarching biological themes by grouping related findings. The prompt requests organization by theme with concise paragraphs explaining each theme’s relationship to the input data.
4. Self-Assessment Prompt (Optional): A meta-prompt requesting the model to evaluate the quality and rigor of the preceding analysis. This optional step provides an automated quality control mechanism and is performed on each of the cluster analysis prompt completions if enabled.

Each prompt is preceded by a fixed system prompt that enforces the model role as a bioinformatics analyst and provides stylistic, formatting, and procedural guidelines.

Prompts were designed to guide the LLM through a structured analytical process designed to evoke chain-of-thought responses in a zero-shot manner. To address potential hallucinations when repeating lists of genes, prompts contain explicit instructions for self-validation, including instructions to cross-reference its outputs with the input gene list and annotations. The model is initially prompted with the collected gene functional annotations for each cluster independently. The initial round of prompting is designed to evoke a collective functional analysis of the mechanistic details of the cluster’s genes, along with any other relevant biological or disease processes associated with the genes. Subsequently, the model is re-prompted with each cluster’s analysis and an instructional prompt to produce a simplified high-level summary of the analytical findings. Finally, summaries are collated and the model is prompted with a complete collection of all summarized clusters, segmented into a component from clusters derived from upregulated sets and a component derived from clusters from downregulated sets, to generate a high-level overview of the biological “themes” of the dataset.

To develop a cohesive analysis pipeline, the prompt text and structure for all stages of analysis underwent multiple rounds of refinement based on qualitative assessments of model response to analysis of test datasets. Adjustments to prompt structure and instructions were made to correct observed errors in responses and to ensure alignment with the requested analysis content and structure.

### CoreEnrich Tool Implementation: Hardware Optimization

To enable this application to run on as wide a variety of systems as possible without requiring users to understand the specifics of how to initialize LLMs for inference, CoreEnrich is implemented with a runtime compute optimizer to facilitate model loading within a user’s hardware constraints. At analysis run time, the application evaluates the structural metadata of the selected model (number of layers, embedding dimension, maximum trained context, tensor weight size) against host-system hardware capabilities (GPU access and VRAM, System RAM) which is fed to an optimizer heuristic to determine if, and if so, how many, model layers can be offloaded to higher-performance GPU compute, and the maximum viable context length. GPU offload optimization is performed by computing available VRAM while applying a safety margin and runtime overhead; separately, a fraction of system RAM is reserved for the operating system. The algorithm then evaluates candidate configurations ranging from full GPU acceleration (all model layers assigned to the GPU) to pure CPU execution. The maximum supportable context size for each layer-offload configuration is then estimated by computing an approximate required memory per token for the KV cache using the model metadata for KV feature dimensions and element size. The initial execution configuration is then selected by performing K-means clustering across the feature space of maximum memory utilization fraction, calculated context length, total KV cache memory requirement, and number of offloaded GPU layers. The optimal offload parameter cluster is identified as the one that maximizes the average number of GPU-accelerated layers within the safe memory utilization limits. The configuration closest to the centroid of this optimal cluster is selected, and a validation load of the model is initialized with these parameters. Separately, if model loading or generation later encounters a memory-related failure, GPU-layer offloading is stepped down using the previously computed candidate configurations and retried. Similarly, during the analysis procedure described below, if a computed prompt exceeds the context limit supported by the selected offloading configuration a new parameter set is identified with fewer GPU layers and a larger context window to reinitialize the model so that it can accommodate the prompt and reattempt response generation.

## Code Availability

CoreEnrich is open source and available at github.com/GSEA-MSigDB/CoreEnrich under a BSD-style license. The results in this paper were based on the CoreEnrich initial release (version 0.9). User documentation is available at https://github.com/GSEA-MSigDB/CoreEnrich/blob/main/readme.md

## Acknowledgements

This work was funded by the National Institutes of Health National Cancer Institute grant U24CA295532 to J.P.M.

## Figures and Tables

**Table 1:** CoreEnrich analysis of three published datasets.

| **Dataset** | **Gene set collection** | **Gene sets selected** | **Clusters** | **Themes** |
|---|---|---|---|---|
| Pulmonary sarcoidosis (GSE19976) | KEGG Medicus | 41 | 19 | 5 |
| Sarcopenia (GSE111016) | GO Biological Process | 46 | 28 | 4 |
| Melanoma progression (GSE78220) | GO Biological Process | 23 | 14 | 5 |

## References

1. Subramanian, A. et al. Gene set enrichment analysis: a knowledge-based approach for interpreting genome-wide expression profiles. Proc. Natl. Acad. Sci. U. S. A. 102, 15545–15550 (2005).

2. Liberzon, A. et al. The Molecular Signatures Database (MSigDB) hallmark gene set collection. Cell Syst. 1, 417–425 (2015).

3. Castanza, A. S. et al. Extending support for mouse data in the Molecular Signatures Database (MSigDB). Nat. Methods 20, 1619–1620 (2023).

4. Mootha, V. K. et al. PGC-1α-responsive genes involved in oxidative phosphorylation are coordinately downregulated in human diabetes. Nat. Genet. 34, 267–273 (2003).

5. Jin, Q., Yang, Y., Chen, Q. & Lu, Z. GeneGPT: augmenting large language models with domain tools for improved access to biomedical information. Bioinformatics 40, btae075 (2024).

6. Wang, Z. et al. GeneAgent: self-verification language agent for gene-set analysis using domain databases. Nat. Methods 22, 1677–1685 (2025).

7. Hu, M. et al. Evaluation of large language models for discovery of gene set function. Nat. Methods 22, 82–91 (2025).

8. Lockstone, H. E. et al. Gene set analysis of lung samples provides insight into pathogenesis of progressive, fibrotic pulmonary sarcoidosis. Am. J. Respir. Crit. Care Med. 181, 1367–1375 (2010).

9. Migliavacca, E. et al. Mitochondrial oxidative capacity and NAD+ biosynthesis are reduced in human sarcopenia across ethnicities. Nat. Commun. 10, 5808 (2019).

10. Hugo, W. et al. Genomic and Transcriptomic Features of Response to Anti-PD-1 Therapy in Metastatic Melanoma. Cell 165, 35–44 (2016).

11. Ziegenhagen, M. W. et al. Increased expression of proinflammatory chemokines in bronchoalveolar lavage cells of patients with progressing idiopathic pulmonary fibrosis and sarcoidosis. J. Investig. Med. Off. Publ. Am. Fed. Clin. Res. 46, 223–231 (1998).

12. Fois, S. S., Canu, S. & Fois, A. G. The Role of Oxidative Stress in Sarcoidosis. Int. J. Mol. Sci. 22, 11712 (2021).

13. Mootha, V. K. et al. Errα and Gabpa/b specify PGC-1α-dependent oxidative phosphorylation gene expression that is altered in diabetic muscle. Proc. Natl. Acad. Sci. 101, 6570–6575 (2004).

14. Song, G., Lee, B.-Y. & Baek, K.-H. Dysregulation of the ubiquitin–proteasome system in aging skeletal muscle. Biomed. Pharmacother. 199, 119504 (2026).

15. Chin, E. R. et al. A calcineurin-dependent transcriptional pathway controls skeletal muscle fiber type. Genes Dev. 12, 2499–2509 (1998).

16. Drey, M. Sarcopenia - pathophysiology and clinical relevance. Wien. Med. Wochenschr. 161, 402–408 (2011).

17. Love, M. I., Huber, W. & Anders, S. Moderated estimation of fold change and dispersion for RNA-seq data with DESeq2. Genome Biol. 15, 550 (2014).

18. Wu, Z.-Q. et al. Canonical Wnt signaling regulates Slug activity and links epithelial-mesenchymal transition with epigenetic Breast Cancer 1, Early Onset (BRCA1) repression. Proc. Natl. Acad. Sci. U. S. A. 109, 16654–16659 (2012).

19. Kagey, M. H. & He, X. Rationale for targeting the Wnt signalling modulator Dickkopf-1 for oncology. Br. J. Pharmacol. 174, 4637–4650 (2017).

20. Jiang, H., Hegde, S. & DeNardo, D. G. Tumor-associated fibrosis as a regulator of tumor immunity and response to immunotherapy. Cancer Immunol. Immunother. CII 66, 1037–1048 (2017).

21. Wu, C., MacLeod, I. & Su, A. I. BioGPS and MyGene.info: organizing online, gene-centric information. Nucleic Acids Res. 41, D561–D565 (2013).

22. Xin, J. et al. High-performance web services for querying gene and variant annotation. Genome Biol. 17, 91 (2016).

23. Team, G. et al. Gemma 4 Technical Report. Preprint at 10.48550/arXiv.2607.02770 (2026).

24. Microsoft et al. Phi-4-Mini Technical Report: Compact yet Powerful Multimodal Language Models via Mixture-of-LoRAs. Preprint at 10.48550/arXiv.2503.01743 (2025).

25. Kahn, J. OpenAI says it cracked Navier-Stokes, one of math’s grand challenges. Fortune https://fortune.com/2026/09/08/openai-says-it-cracked-navier-stokes-math-grand-challenge-buckmaster-accusation-cheating-intimidation-tao-lament/.

26. Rousseeuw, P. J. Silhouettes: A graphical aid to the interpretation and validation of cluster analysis. J. Comput. Appl. Math. 20, 53–65 (1987).

