## Supplementary Information 1 for "CoreEnrich: A Local LLM-Assisted Tool for Interpreting GSEA Results"

### **Example Applications: Data Preparation and Enrichment Analysis**

The pulmonary sarcoidosis sample data was retrieved from GSE19976 and gene identifiers were mapped to gene symbols using default GSEA “collapse” settings with the Human_AFFY_HG_U95_MsigDB.v2025.1.Hs.chip file. The sarcopenia data was retrieved from GSE111016 and preprocessed using DESeq2’s default internal normalization before being collapsed with the Human_Ensembl_Gene_ID_MsigDB.v2025.1.Hs.chip using GSEA’s sum_of_probes collapse setting. The melanoma biopsy dataset was retrieved from GSE78220. All samples annotated with “Progressive Disease” were classified as progressors, and all samples with either partial or complete response as defined in the dataset series matrix were classified as “responders”. Melanoma biopsy sample data was collapsed using the Human_Gene_Symbol_with_Remapping_MsigDB.v2025.1.Hs.chip file to ensure that symbol annotations matched those used in MSigDB 2025.1.

Test datasets were run in GSEA 4.3.2. All datasets were collapsed to gene symbols using appropriate CHIP files as indicated in *Data Preparation* above and run with 1000 phenotype permutations. Gene set collections for analysis were selected from the 2025.1 release of the Molecular Signatures Database. Analysis collections and selection criteria for each test dataset are as described in the Results section above.

**Example Applications: Runtime Commands**

The Gemma 4 12b model from Google (google/gemma-4-12B-it-qat-q4_0-gguf) was employed here to generate responses. Models were prompted with a fixed seed, and Temperature=0.

python3 runtime.py --zip="Melanoma_Progressors_GOBP.Gsea.1757362634734.zip" --nes_mode="percentile" --nes_percentile=15
--pval=0.05 --fdr=0.25 --method="lea" --seed=42 --temp=0 --model=" gemma4-12b " --key="" --geneinfo="full"
--gct="" --self_assess=False --pos_phen="Melanoma Anti-PD1 Progressors" --neg_phen="Melanoma Anti-PD1 Responders"

python3 runtime.py --zip=" SarcGOBP.Gsea.1741452583199.rpt.zip" --nes_mode="percentile" --nes_percentile=15 --pval=0.01 --fdr=1
--method="lea" --seed=42 --temp=0 --model=" gemma4-12b " --key="" --geneinfo="full" --gct=""
--self_assess=False --pos_phen=" Sarcopenic Muscle" --neg_phen=" Normal Muscle"

python3 runtime.py --zip="PulmSarc_KEGGm.Gsea.1739993167539.zip" --nes_mode="percentile" --nes_percentile=15 --pval=0.05
--fdr=0.25 --method="lea" --seed=42 --temp=0 --model="gemma4-12b" --key="" --geneinfo="full" --gct=""
--self_assess=False --pos_phen="Progressive Pulmonary Sarcoidosis" --neg_phen="Limited Pulmonary Sarcoidosis"
