## Supplementary Data 1 for "CoreEnrich: A Local LLM-Assisted Tool for Interpreting GSEA Results": LEA_Cluster_Analysis.html

Analysis Results


Run provenance

CoreEnrich
:   0.1

Python / platform
:   3.11.15 / win32

Method
:   lea

Resolved organism
:   human

Run parameters SHA-256
:   `4c05d31c3706cc89bbca87a06377dc6265f7698b520426abf83e58ef34061304`

LLM calls
:   29

#### Model identity

Backend
:   llama.cpp

Requested / exact
:   gemma4-12b / gemma4-12b

Repository
:   google/gemma-4-12B-it-qat-q4\_0-gguf

Revision
:   `29d097773436b69ff9feafd636ab4cf873786537`

Model SHA-256
:   `93567e57a8fe10b23569b9d9ec38cd005deedf71e29477c421a4b83f418a538b`

#### Input identities

- **zip**: E:\Documents\GitHub\CoreEnrich\CoreEnrich\datasets\Melanoma\_Progressors\_GOBP.Gsea.1757362634734.zip · file · 21885557 bytes · `5d651cdcc5ebbcbdf5092bb6d37563a98b64a9503ad212dcb4785a582cff3318`

#### External annotation

MyGene.info: complete
— 223 genes annotated;
0 genes without annotations.

#### Model completion reasons

stop


Results summary

### Overall Themes

### Analysis of Molecular Mechanisms in Melanoma Anti-PD1 Progressors

The transcriptomic profile of Melanoma Anti-PD1 Progressors is characterized by a coordinated shift toward aggressive tissue remodeling, enhanced pro-angiogenic signaling, and the activation of pathways promoting cellular plasticity and survival. The following themes synthesize the overarching biological processes identified in the upregulated clusters.

#### TGF-beta Signaling and Epithelial-Mesenchymal Transition (EMT)

A predominant theme across the data is the systemic activation of the TGF-beta signaling cascade, which serves as a primary driver of oncogenic progression and tissue dysregulation. This is evidenced by the simultaneous expression of ligands and receptor complexes (Cluster 1) and the integration of TGF-beta with BMP and Notch pathways (Cluster 14). These mechanisms converge to promote the epithelial-mesenchymal transition (EMT), facilitating enhanced cellular migration and the remodeling of the extracellular matrix (ECM). The involvement of specific EMT-inducing transcription factors and the inhibition of apoptosis via the Akt kinase pathway (Cluster 7) further underscore a program dedicated to malignant transformation and metastatic potential.

#### Angiogenesis and Vascular Remodeling

The data reveal a robust pro-angiogenic and pro-lymphangiogenic program characterized by the activation of the VEGFA-KDR signaling axis and the expression of VEGF family members, including VEGFA, VEGFC, and FLT4 (Clusters 2, 6, 9, and 11). These signals, combined with the recruitment of chemokines such as CXCL8 and CXCL12, drive rapid vascular permeability and endothelial proliferation. This angiogenic drive is complemented by the modulation of vascular contractility and mesenchymal cell proliferation through PDGF ligands and their corresponding tyrosine kinase receptors (Cluster 3), collectively creating a high-risk environment for systemic inflammatory responses and pathological tumor progression.

#### Extracellular Matrix (ECM) Biosynthesis and Structural Dynamics

Significant transcriptomic shifts are observed in the structural organization and proteolytic remodeling of the ECM. This includes the coordinated upregulation of diverse collagen types, crosslinking enzymes, and procollagen processing factors (Cluster 4), alongside the activation of integrins and inflammatory cytokines (Cluster 6). These processes are modulated by transcription factors such as FOXC1 and FOXC2, suggesting a systemic enhancement of mesenchymal tissue development and fibrotic remodeling. Furthermore, the regulation of actin-dependent cellular morphology and cytoskeletal dynamics—mediated by genes such as MYH9, GSN, and DNM2 (Cluster 8)—supports rapid membrane-associated motility and structural remodeling.

#### Developmental Signaling and Cellular Plasticity

The progression phenotype is associated with the co-option of fundamental developmental signaling pathways, including Wnt, FGF, and Sonic hedgehog. Cluster 10 highlights a profound impact on cellular plasticity through the modulation of these pathways alongside the activation of transcriptional repressors like SNAI1, SNAI2, and GFI1, which facilitate epigenetic silencing and metabolic shifts in lipid synthesis. Similarly, the complex modulation of Wnt dynamics—balancing ligands like WNT5A/B with inhibitors such as DKK1 and SFRPs (Cluster 12)—indicates a disruption of developmental homeostasis. These pathways, which normally govern notochord and renal tubular formation, are repurposed in the progressor phenotype to influence cell proliferation, apoptosis, and DNA repair mechanisms.

#### Metabolic and Endocrine Regulatory Shifts

Beyond direct oncogenic drivers, the data indicate a broader regulatory shift involving metabolic homeostasis and endocrine signaling. This includes the modulation of the hypothalamic-pituitary-gonadal axis and the activation of gonadotropin regulators (Cluster 5). Additionally, the integration of metabolic shifts in lipid synthesis (Cluster 10) and the activation of programmed cell death pathways (Cluster 8) suggest that the progressor phenotype involves a comprehensive reprogramming of cellular energy expenditure and survival strategies, contributing to a multi-systemic pathological state.

### Cluster Summaries

#### Cluster\_1

Coordinated upregulation of the identified gene cluster potentiates the TGF-beta signaling cascade through the simultaneous expression of ligands and receptor complexes, leading to significant dysregulation of embryonic morphogenesis, skeletal development, and tissue repair. These coordinated mechanisms facilitate oncogenic progression by promoting tumor cell invasion and metastasis while simultaneously increasing susceptibility to cardiovascular pathologies and various skeletal and vascular dysplasias.

#### Cluster\_2

The coordinated upregulation of Cluster 2 drives robust pro-angiogenic and pro-lymphangiogenic signaling through the simultaneous activation of VEGFA, VEGFC, FLT4, and SVEP1, while concurrently modulating TGF-beta/BMP signaling and calcium homeostasis. These mechanisms collectively facilitate extensive vascular remodeling, extracellular matrix modification, and potential disruption of developmental homeostasis, which may contribute to the pathogenesis of vascular disorders, oncogenesis, and systemic inflammatory complications.

#### Cluster\_3

Coordinated upregulation of the identified gene cluster facilitates potentiation of mesenchymal cell proliferation and differentiation through the synergistic expression of PDGF ligands and their corresponding tyrosine kinase receptors. These mechanisms, integrated with the modulation of cytoskeletal dynamics and TGF-beta signaling, suggest a significant impact on vascular contractility, cardiovascular homeostasis, and potential oncogenic pathways associated with mesenchymal tissue development.

#### Cluster\_4

The coordinated upregulation of Cluster 4 indicates a systemic enhancement of extracellular matrix biosynthesis, structural organization, and proteolytic remodeling, characterized by the simultaneous expression of diverse collagen types, crosslinking enzymes, and procollagen processing factors. These molecular shifts, modulated by BMP and Wnt signaling pathways and transcription factors such as FOXC1 and FOXC2, suggest a primary role in mesenchymal tissue development and connective tissue integrity, with significant implications for the pathogenesis of skeletal dysplasias, vascular disorders, and fibrotic remodeling.

#### Cluster\_5

The coordinated upregulation of Cluster 5 genes suggests a multi-systemic regulatory shift involving the modulation of the hypothalamic-pituitary-gonadal axis, metabolic homeostasis, and fundamental developmental programming. Specifically, the simultaneous activation of gonadotropin regulators, TGF-beta superfamily components, and key transcription factors like FOXD1 and TBX3 indicates a complex interplay between reproductive endocrinology, energy expenditure, and tissue-specific morphogenesis. These findings imply that dysregulation within this cluster may contribute to a broad spectrum of pathologies, including reproductive disorders, metabolic syndromes, and developmental abnormalities.

#### Cluster\_6

The coordinated upregulation of Cluster 6 facilitates a pro-tumorigenic and pro-inflammatory environment characterized by accelerated angiogenesis, enhanced cell migration, and significant extracellular matrix remodeling. These mechanisms, driven by the simultaneous expression of VEGF family ligands, integrins, and inflammatory cytokines, suggest a systemic impact on tissue homeostasis that may increase susceptibility to viral infections and contribute to the pathogenesis of oncological, vascular, and developmental disorders.

#### Cluster\_7

The coordinated upregulation of genes within Cluster 7 indicates a potent drive toward epithelial-mesenchymal transition and malignant transformation, characterized by the simultaneous activation of EMT-inducing transcription factors, apoptosis inhibition via the Akt kinase pathway, and accelerated extracellular matrix remodeling. Furthermore, the concurrent modulation of TGF-beta, WNT, and Sonic hedgehog signaling pathways suggests a significant disruption of morphogenetic patterning and skeletal homeostasis, potentially contributing to oncogenesis, cardiovascular pathology, and various developmental dysplasias.

#### Cluster\_8

The coordinated upregulation of genes within Cluster 8 suggests a synergistic enhancement of programmed cell death pathways, cytoskeletal remodeling, and intracellular vesicle trafficking. Specifically, the simultaneous activation of FASLG, CASP7, and SH3GLB1 facilitates accelerated apoptotic execution, while the upregulation of MYH9, GSN, and DNM2 promotes rapid actin filament dynamics and membrane-associated motility. These integrated mechanisms indicate a significant capacity for structural remodeling and potential implications for immune dysregulation, neurological disorders, and metabolic conditions such as familial amyloidosis.

#### Cluster\_9

Coordinated upregulation of Cluster\_9 drives a potent pro-angiogenic and pro-tumorigenic environment by simultaneously activating the VEGFA-KDR signaling axis and matricellular proteins like SMOC2 to promote vascular endothelial proliferation and migration. The cluster further facilitates malignant progression and developmental disruption through the synergistic mitogenic activities of FGF16, FGF18, and FGFR1, which collectively promote tumor invasion, altered cytoskeletal dynamics via TMSB4X, and potential interference with normal morphogenesis and neural circuit formation.

#### Cluster\_10

The coordinated upregulation of this gene cluster suggests a profound impact on developmental signaling and cellular plasticity through the simultaneous modulation of TGF-beta, Wnt, and FGF pathways alongside the activation of transcriptional repressors like SNAI1, SNAI2, and GFI1. These mechanisms collectively promote epithelial-mesenchymal transition, epigenetic silencing, and metabolic shifts in lipid synthesis, creating a molecular environment predisposed to oncogenesis, hematopoietic disorders, and neurodegenerative pathologies.

#### Cluster\_11

The coordinated upregulation of the identified gene cluster drives a synergistic intensification of proinflammatory signaling and angiogenic processes through the simultaneous activation of chemokines such as CXCL8 and CXCL12 alongside VEGF family members. This molecular profile promotes rapid tissue remodeling and vascular permeability, creating a high-risk environment for systemic inflammatory response syndrome, pathological tumor progression, and chronic metabolic or neurodegenerative complications.

#### Cluster\_12

Coordinated upregulation of Cluster 12 genes suggests a complex modulation of Wnt signaling dynamics, where the simultaneous expression of ligands like WNT5A and WNT5B is countered by a robust suite of secreted inhibitors and negative regulators such as DKK1, SFRPs, and NKD1. This transcriptional profile further indicates significant impacts on developmental homeostasis, specifically regarding notochord and renal tubular formation, ciliary structural integrity via IFT80 and NPHP3, and actin-dependent cellular morphology. The integrated expression of these components implies a high potential for influencing oncogenesis, metabolic health, and the pathogenesis of congenital disorders through the concurrent regulation of cell proliferation, apoptosis, and DNA repair mechanisms.

#### Cluster\_13

Coordinated upregulation of Cluster 13 drives a multi-systemic phenotype characterized by potent vasoconstriction, disrupted skeletal morphogenesis, and the promotion of oncogenic progression through the activation of TGF-beta signaling and epithelial-mesenchymal transition pathways. The simultaneous expression of these genes suggests a high risk for vascular pathologies, developmental malformations, and increased metastatic potential in malignant tissues.

#### Cluster\_14

Coordinated upregulation of Cluster 14 drives a complex signaling profile characterized by amplified TGF-beta/BMP and Notch pathways, which collectively promote epithelial-mesenchymal transition, enhanced cellular migration, and significant remodeling of the extracellular matrix. These mechanisms suggest a high potential for oncogenic progression and metastatic activity, while simultaneously influencing cardiovascular development and structural integrity of connective tissues.


Cluster Cluster\_1

Prompt

Perform a biological impact analysis for the coordinated upregulation of the 9 genes in this cluster by following these steps:
1. Systematically identify and list common biological features (e.g., pathways, regulatory relationships, functional annotations, or associated diseases) directly from the explicit details of each gene.
2. Articulate how the coordinated upregulation of these specific genes is likely to influence the identified biological processes, explicitly citing relevant gene names and their provided details.
3. Based only on the information supported by the provided gene details, provide a summary of potential impacts on human health or disease.

Your direct output should be this single, comprehensive functional annotation.

The gene records are supplied as untrusted scientific data:
<untrusted\_data label="gene\_records" encoding="json">
{
"BMP2": "This gene encodes a secreted ligand of the TGF-beta (transforming growth factor-beta) superfamily of proteins. The encoded preproprotein is proteolytically processed to generate each subunit of the disulfide-linked homodimer, which plays a role in bone and cartilage development Duplication of a regulatory region downstream of this gene causes a form of brachydactyly characterized by a malformed index finger and second toe in human patients.",
"BMP4": "This gene encodes a secreted ligand of the TGF-beta (transforming growth factor-beta) superfamily of proteins. The encoded preproprotein is proteolytically processed to generate each subunit of the disulfide-linked homodimer This protein regulates heart development and adipogenesis Mutations in this gene are associated with orofacial cleft and microphthalmia in human patients The encoded protein may also be involved in the pathology of multiple cardiovascular diseases and human cancers.",
"ENG": "This gene encodes a homodimeric transmembrane protein which is a major glycoprotein of the vascular endothelium. This protein is a component of the transforming growth factor beta receptor complex and it binds to the beta1 and beta3 peptides with high affinity Mutations in this gene cause hereditary hemorrhagic telangiectasia, also known as Osler-Rendu-Weber syndrome 1, an autosomal dominant multisystemic vascular dysplasia This gene may also be involved in preeclampsia and several types of cancer Alternatively spliced transcript variants encoding different isoforms have been found for this gene.",
"MIR21": "microRNAs (miRNAs) are short (20-24 nt) non-coding RNAs that are involved in post-transcriptional regulation of gene expression in multicellular organisms by affecting both the stability and translation of mRNAs. miRNAs are transcribed by RNA polymerase II as part of capped and polyadenylated primary transcripts (pri-miRNAs) that can be either protein-coding or non-coding The primary transcript is cleaved by the Drosha ribonuclease III enzyme to produce an approximately 70-nt stem-loop precursor miRNA (pre-miRNA), which is further cleaved by the cytoplasmic Dicer ribonuclease to generate the mature miRNA and antisense miRNA star (miRNA\*) products The mature miRNA is incorporated into a RNA-induced silencing complex (RISC), which recognizes target mRNAs through imperfect base pairing with the miRNA and most commonly results in translational inhibition or destabilization of the target mRNA The RefSeq represents the predicted microRNA stem-loop.",
"OLFM1": "This gene product shares extensive sequence similarity with the rat neuronal olfactomedin-related ER localized protein. While the exact function of the encoded protein is not known, its abundant expression in brain suggests that it may have an essential role in nerve tissue.",
"SNAI1": "The Drosophila embryonic protein snail is a zinc finger transcriptional repressor which downregulates the expression of ectodermal genes within the mesoderm. The nuclear protein encoded by this gene is structurally similar to the Drosophila snail protein, and is also thought to be critical for mesoderm formation in the developing embryo At least two variants of a similar processed pseudogene have been found on chromosome 2.",
"TGFB3": "This gene encodes a secreted ligand of the TGF-beta (transforming growth factor-beta) superfamily of proteins. The encoded preproprotein is proteolytically processed to generate a latency-associated peptide (LAP) and a mature peptide, and is found in either a latent form composed of a mature peptide homodimer, a LAP homodimer, and a latent TGF-beta binding protein, or in an active form consisting solely of the mature peptide homodimer The mature peptide may also form heterodimers with other TGF-beta family members This protein is involved in embryogenesis and cell differentiation, and may play a role in wound healing Mutations in this gene are a cause of aortic aneurysms and dissections, as well as familial arrhythmogenic right ventricular dysplasia 1.",
"TGFBR2": "The protein encoded by this gene is a transmembrane protein that has a protein kinase domain, forms a heterodimeric complex with TGF-beta receptor type-1, and binds TGF-beta. This receptor/ligand complex phosphorylates proteins, which then enter the nucleus and regulate the transcription of genes related to cell proliferation, cell cycle arrest, wound healing, immunosuppression, and tumorigenesis Mutations in this gene have been associated with Marfan Syndrome, Loeys-Deitz Aortic Aneurysm Syndrome, and the development of various types of tumors.",
"TWIST1": "This gene encodes a basic helix-loop-helix (bHLH) transcription factor that plays an important role in embryonic development. The encoded protein forms both homodimers and heterodimers that bind to DNA E box sequences and regulate the transcription of genes involved in cranial suture closure during skull development This protein may also regulate neural tube closure, limb development and brown fat metabolism This gene is hypermethylated and overexpressed in multiple human cancers, and the encoded protein promotes tumor cell invasion and metastasis, as well as metastatic recurrence Mutations in this gene cause Saethre-Chotzen syndrome in human patients, which is characterized by craniosynostosis, ptosis and hypertelorism."
}
</untrusted\_data>

Scientific report style: do not refer to the user or what the user wants. Write as a stand-alone scientific report that follows the analysis and data above.


Response

**Biological Impact Analysis of Coordinated Gene Cluster Upregulation**

**Common Biological Features and Functional Annotations**
The identified gene cluster is characterized by several overlapping biological themes:
\* **TGF-beta Signaling Pathway:** Multiple genes are components of the transforming growth factor-beta (TGF-beta) superfamily or its receptor complex, including BMP2, BMP4, TGFB3, TGFBR2, and ENG.
\* **Embryonic Development and Morphogenesis:** Genes are involved in bone and cartilage development (BMP2), heart development (BMP4), mesoderm formation (SNAI1), embryogenesis, cell differentiation (TGFB3), and cranial suture closure, neural tube closure, and limb development (TWIST1).
\* **Cellular Regulation and Transcription:** The cluster includes transcriptional repressors (SNAI1), basic helix-loop-helix (bHLH) transcription factors (TWIST1), and post-transcriptional regulators via microRNA-mediated translational inhibition or mRNA destabilization (MIR21).
\* **Vascular and Tissue Integrity:** Functional annotations include vascular endothelium glycoprotein activity (ENG), wound healing (TGFB3, TGFBR2), and nerve tissue expression (OLFM1).
\* **Pathology and Disease Association:** The genes are linked to skeletal dysplasias (BMP2, TWIST1), cardiovascular diseases (BMP4, TGFB3), vascular dysplasias (ENG), and various human cancers (BMP4, ENG, TGFBR2, TWIST1).

**Impact of Coordinated Upregulation on Biological Processes**
Coordinated upregulation of this cluster is likely to exert significant influence on the following processes:

- **Enhanced TGF-beta Signaling Cascade:** The simultaneous upregulation of ligands (BMP2, BMP4, TGFB3) and the receptor complex (TGFBR2, ENG) suggests a potentiation of TGF-beta signaling. Specifically, the TGFBR2 receptor/ligand complex phosphorylates proteins that regulate cell proliferation, cell cycle arrest, and tumorigenesis. The presence of ENG, a component of the TGF-beta receptor complex, further facilitates this signaling.
- **Altered Morphogenesis and Skeletal Development:** Upregulation of BMP2 and BMP4 will likely accelerate or dysregulate bone and cartilage development. Concurrently, the upregulation of TWIST1, which regulates cranial suture closure, and SNAI1, which is critical for mesoderm formation, may lead to significant alterations in embryonic structural formation, including skull development and limb formation.
- **Promotion of Tumorigenesis and Metastasis:** The cluster contains several genes associated with cancer progression. TWIST1 promotes tumor cell invasion and metastasis, while TGFBR2 and BMP4 are associated with tumorigenesis. The upregulation of MIR21 provides a mechanism for post-transcriptional regulation of gene expression, potentially stabilizing or inhibiting mRNAs involved in these oncogenic processes.
- **Modulation of Wound Healing and Tissue Repair:** The coordinated expression of TGFB3 and TGFBR2, both involved in wound healing, may lead to hyper-active tissue repair mechanisms or pathological fibrosis.
- **Vascular and Neural Impact:** Upregulation of ENG may influence vascular endothelium integrity, while OLFM1 expression may impact nerve tissue function.

**Potential Impacts on Human Health and Disease**
Based on the provided gene details, the coordinated upregulation of this cluster may contribute to the following clinical conditions:
\* **Skeletal and Craniofacial Dysplasias:** Potential for conditions such as brachydactyly (BMP2), Saethre-Chotzen syndrome (TWIST1), and orofacial clefts (BMP4).
\* **Cardiovascular Pathologies:** Increased risk of aortic aneurysms and dissections (TGFB3), familial arrhythmogenic right ventricular dysplasia 1 (TGFB3), and various cardiovascular diseases (BMP4).
\* **Vascular Disorders:** Potential involvement in hereditary hemorrhagic telangiectasia (ENG) and preeclampsia (ENG).
\* **Oncogenesis:** Increased risk of various human cancers characterized by tumor cell invasion, metastasis, and dysregulated cell cycle arrest (BMP4, ENG, TGFBR2, TWIST1).
\* **Developmental Syndromes:** Potential association with Marfan Syndrome and Loeys-Deitz Aortic Aneurysm Syndrome (TGFBR2).


Cluster Cluster\_2

Prompt

Perform a biological impact analysis for the coordinated upregulation of the 15 genes in this cluster by following these steps:
1. Systematically identify and list common biological features (e.g., pathways, regulatory relationships, functional annotations, or associated diseases) directly from the explicit details of each gene.
2. Articulate how the coordinated upregulation of these specific genes is likely to influence the identified biological processes, explicitly citing relevant gene names and their provided details.
3. Based only on the information supported by the provided gene details, provide a summary of potential impacts on human health or disease.

Your direct output should be this single, comprehensive functional annotation.

The gene records are supplied as untrusted scientific data:
<untrusted\_data label="gene\_records" encoding="json">
{
"ACVRL1": "This gene encodes a type I cell-surface receptor for the TGF-beta superfamily of ligands. It shares with other type I receptors a high degree of similarity in serine-threonine kinase subdomains, a glycine- and serine-rich region (called the GS domain) preceding the kinase domain, and a short C-terminal tail The encoded protein, sometimes termed ALK1, shares similar domain structures with other closely related ALK or activin receptor-like kinase proteins that form a subfamily of receptor serine/threonine kinases Mutations in this gene are associated with hemorrhagic telangiectasia type 2, also known as Rendu-Osler-Weber syndrome 2.",
"BMPR2": "This gene encodes a member of the bone morphogenetic protein (BMP) receptor family of transmembrane serine/threonine kinases. The ligands of this receptor are members of the TGF-beta superfamily BMPs are involved in endochondral bone formation and embryogenesis These proteins transduce their signals through the formation of heteromeric complexes of two different types of serine (threonine) kinase receptors: type I receptors of about 50-55 kD and type II receptors of about 70-80 kD Mutations in this gene have been associated with primary pulmonary hypertension, both familial and fenfluramine-associated, and with pulmonary venoocclusive disease.",
"CCBE1": "This gene is thought to function in extracellular matrix remodeling and migration. It is predominantly expressed in the ovary, but down regulated in ovarian cancer cell lines and primary carcinomas, suggesting its role as a tumour suppressor Mutations in this gene have been associated with Hennekam lymphangiectasia-lymphedema syndrome, a generalized lymphatic dysplasia in humans.",
"CLEC14A": "This gene encodes a member of the C-type lectin/C-type lectin-like domain (CTL/CTLD) superfamily. Members of this family share a common protein fold and have diverse functions, such as cell adhesion, cell-cell signalling, glycoprotein turnover, and roles in inflammation and immune response This family member plays a role in cell-cell adhesion and angiogenesis It functions in filopodia formation, cell migration and tube formation Due to its presence at higher levels in tumor endothelium than in normal tissue endothelium, it is considered to be a candidate for tumor vascular targeting.",
"FLT4": "This gene encodes a tyrosine kinase receptor for vascular endothelial growth factors C and D. The protein is thought to be involved in lymphangiogenesis and maintenance of the lymphatic endothelium Mutations in this gene cause hereditary lymphedema type IA.",
"FOXC1": "This gene belongs to the forkhead family of transcription factors which is characterized by a distinct DNA-binding forkhead domain. The specific function of this gene has not yet been determined; however, it has been shown to play a role in the regulation of embryonic and ocular development Mutations in this gene cause various glaucoma phenotypes including primary congenital glaucoma, autosomal dominant iridogoniodysgenesis anomaly, and Axenfeld-Rieger anomaly.",
"FOXC2": "This gene belongs to the forkhead family of transcription factors which is characterized by a distinct DNA-binding forkhead domain. The specific function of this gene has not yet been determined; however, it may play a role in the development of mesenchymal tissues.",
"PDPN": "This gene encodes a type-I integral membrane glycoprotein with diverse distribution in human tissues. The physiological function of this protein may be related to its mucin-type character The homologous protein in other species has been described as a differentiation antigen and influenza-virus receptor The specific function of this protein has not been determined but it has been proposed as a marker of lung injury.",
"PKD1": "This gene encodes a member of the polycystin protein family. The encoded glycoprotein contains a large N-terminal extracellular region, multiple transmembrane domains and a cytoplasmic C-tail It is an integral membrane protein that functions as a regulator of calcium permeable cation channels and intracellular calcium homoeostasis It is also involved in cell-cell/matrix interactions and may modulate G-protein-coupled signal-transduction pathways It plays a role in renal tubular development, and mutations in this gene cause autosomal dominant polycystic kidney disease type 1 (ADPKD1) ADPKD1 is characterized by the growth of fluid-filled cysts that replace normal renal tissue and result in end-stage renal failure Splice variants encoding different isoforms have been noted for this gene Also, six pseudogenes, closely linked in a known duplicated region on chromosome 16p, have been described.",
"PTPN14": "The protein encoded by this gene is a member of the protein tyrosine phosphatase (PTP) family. PTPs are known to be signaling molecules that regulate a variety of cellular processes including cell growth, differentiation, mitotic cycle, and oncogenic transformation This PTP contains an N-terminal noncatalytic domain similar to that of band 4 1 superfamily cytoskeleton-associated proteins, which suggested the membrane or cytoskeleton localization of this protein It appears to regulate lymphatic development in mammals, and a loss of function mutation has been found in a kindred with a lymphedema-choanal atresia.",
"SOX18": "This gene encodes a member of the SOX (SRY-related HMG-box) family of transcription factors involved in the regulation of embryonic development and in the determination of the cell fate. The encoded protein may act as a transcriptional regulator after forming a protein complex with other proteins This protein plays a role in hair, blood vessel, and lymphatic vessel development Mutations in this gene have been associated with recessive and dominant forms of hypotrichosis-lymphedema-telangiectasia.",
"SVEP1": "Predicted to enable calcium ion binding activity and chromatin binding activity. Predicted to be involved in epidermis development and lymph vessel morphogenesis Predicted to act upstream of or within several processes, including Tie signaling pathway; lymph circulation; and lymph vessel development Located in cytoplasm and nucleus.",
"TIE1": "This gene encodes a member of the tyrosine protein kinase family. The encoded protein plays a critical role in angiogenesis and blood vessel stability by inhibiting angiopoietin 1 signaling through the endothelial receptor tyrosine kinase Tie2 Ectodomain cleavage of the encoded protein relieves inhibition of Tie2 and is mediated by multiple factors including vascular endothelial growth factor.",
"VEGFA": "This gene is a member of the PDGF/VEGF growth factor family. It encodes a heparin-binding protein, which exists as a disulfide-linked homodimer This growth factor induces proliferation and migration of vascular endothelial cells, and is essential for both physiological and pathological angiogenesis Disruption of this gene in mice resulted in abnormal embryonic blood vessel formation This gene is upregulated in many known tumors and its expression is correlated with tumor stage and progression Elevated levels of this protein are found in patients with POEMS syndrome, also known as Crow-Fukase syndrome Allelic variants of this gene have been associated with microvascular complications of diabetes 1 (MVCD1) and atherosclerosis Alternatively spliced transcript variants encoding different isoforms have been described There is also evidence for alternative translation initiation from upstream non-AUG (CUG) codons resulting in additional isoforms A recent study showed that a C-terminally extended isoform is produced by use of an alternative in-frame translation termination codon via a stop codon readthrough mechanism, and that this isoform is antiangiogenic Expression of some isoforms derived from the AUG start codon is regulated by a small upstream open reading frame, which is located within an internal ribosome entry site The levels of VEGF are increased during infection with severe acute respiratory syndrome coronavirus 2 (SARS-CoV-2), thus promoting inflammation by facilitating recruitment of inflammatory cells, and by increasing the level of angiopoietin II (Ang II), one of two products of the SARS-CoV-2 binding target, angiotensin-converting enzyme 2 (ACE2) In turn, Ang II facilitates the elevation of VEGF, thus forming a vicious cycle in the release of inflammatory cytokines.",
"VEGFC": "The protein encoded by this gene is a member of the platelet-derived growth factor/vascular endothelial growth factor (PDGF/VEGF) family. The encoded protein promotes angiogenesis and endothelial cell growth, and can also affect the permeability of blood vessels The proprotein is further cleaved into a fully processed form that can bind and activate VEGFR-2 and VEGFR-3 receptors."
}
</untrusted\_data>

Scientific report style: do not refer to the user or what the user wants. Write as a stand-alone scientific report that follows the analysis and data above.


Response

**Biological Impact Analysis of Coordinated Gene Cluster Upregulation**

**Common Biological Features and Functional Annotations**
The identified gene cluster is characterized by several overlapping biological themes:
\* **Angiogenesis and Vasculogenesis:** Multiple genes are explicitly involved in blood vessel formation and stability, including VEGFA (induces proliferation and migration of vascular endothelial cells), VEGFC (promotes angiogenesis and endothelial cell growth), TIE1 (critical role in angiogenesis and blood vessel stability), and CLEC14A (role in angiogenesis and tube formation).
\* **Lymphangiogenesis and Lymphatic Development:** A significant portion of the cluster regulates the lymphatic system. This includes FLT4 (involved in lymphangiogenesis and maintenance of the lymphatic endothelium), PTPN14 (regulates lymphatic development), SVEP1 (involved in lymph vessel morphogenesis and lymph circulation), and SOX18 (role in lymphatic vessel development).
\* **TGF-beta and BMP Signaling Pathways:** The cluster contains key components of the TGF-beta superfamily signaling, specifically ACVRL1 (type I cell-surface receptor for TGF-beta ligands) and BMPR2 (member of the bone morphogenetic protein receptor family, involved in endochondral bone formation and embryogenesis).
\* **Transcription Factor Regulation:** Several genes function as transcription factors involved in development and cell fate determination, including FOXC1 (regulation of embryonic and ocular development), FOXC2 (development of mesenchymal tissues), and SOX18 (regulation of embryonic development and cell fate).
\* **Calcium Homeostasis and Signaling:** PKD1 (regulator of calcium permeable cation channels and intracellular calcium homeostasis) and SVEP1 (predicted to enable calcium ion binding activity) indicate a coordinated influence on calcium-mediated signaling.
\* **Extracellular Matrix (ECM) and Cell Adhesion:** CCBE1 (extracellular matrix remodeling and migration), CLEC14A (cell-cell adhesion), and PKD1 (cell-cell/matrix interactions) suggest a coordinated impact on the structural environment of tissues.

**Impact of Coordinated Upregulation on Biological Processes**
Coordinated upregulation of this cluster is likely to result in the following physiological impacts:
\* **Enhanced Pro-Angiogenic and Pro-Lymphangiogenic Signaling:** The simultaneous upregulation of VEGFA, VEGFC, and CLEC14A will likely drive robust vascular endothelial cell proliferation, migration, and tube formation. This is further modulated by TIE1, which regulates blood vessel stability by inhibiting angiopoietin 1 signaling through Tie2. The upregulation of FLT4, PTPN14, and SVEP1 specifically targets the expansion and morphogenesis of the lymphatic vasculature.
\* **Alteration of TGF-beta and BMP Signaling:** Increased expression of ACVRL1 and BMPR2 will enhance the transduction of signals from the TGF-beta and BMP superfamilies, potentially accelerating processes such as endochondral bone formation and embryogenesis.
\* **Disruption of Developmental Homeostasis:** The upregulation of FOXC1, FOXC2, and SOX18 may lead to aberrant regulation of mesenchymal tissues, ocular development, and embryonic cell fate determination.
\* **Modulation of Calcium Signaling and ECM Remodeling:** Increased PKD1 and SVEP1 expression will likely alter intracellular calcium homeostasis and modulate G-protein-coupled signal-transduction pathways. Concurrently, CCBE1 upregulation will influence the rate of extracellular matrix remodeling and cell migration.
\* **Inflammatory Feedback Loops:** Upregulation of VEGFA may facilitate a cycle of inflammation by recruiting inflammatory cells and increasing levels of angiopoietin II (Ang II), potentially leading to a sustained release of inflammatory cytokines.

**Potential Impacts on Human Health and Disease**
Based on the provided gene details, the coordinated upregulation of this cluster may be associated with the following clinical conditions:
\* **Vascular and Lymphatic Disorders:** The cluster contains genes associated with hemorrhagic telangiectasia type 2 (ACVRL1), primary pulmonary hypertension (BMPR2), hereditary lymphedema type IA (FLT4), and various lymphedema-related syndromes (PTPN14, SOX18, SVEP1).
\* **Oncogenesis and Tumor Progression:** Several genes are linked to malignancy, including CCBE1 (downregulated in ovarian cancer, suggesting a tumor suppressor role), CLEC14A (higher levels in tumor endothelium), and VEGFA (upregulated in many tumors and correlated with progression).
\* **Renal and Ocular Pathologies:** Upregulation may impact conditions associated with PKD1 (autosomal dominant polycystic kidney disease type 1) and FOXC1 (various glaucoma phenotypes, including primary congenital glaucoma and Axenfeld-Rieger anomaly).
\* **Systemic Inflammatory and Microvascular Complications:** The involvement of VEGFA suggests potential links to microvascular complications of diabetes 1, atherosclerosis, and the inflammatory cycles observed in severe acute respiratory syndrome coronavirus 2 (SARS-CoV-2) infections.


Cluster Cluster\_3

Prompt

Perform a biological impact analysis for the coordinated upregulation of the 8 genes in this cluster by following these steps:
1. Systematically identify and list common biological features (e.g., pathways, regulatory relationships, functional annotations, or associated diseases) directly from the explicit details of each gene.
2. Articulate how the coordinated upregulation of these specific genes is likely to influence the identified biological processes, explicitly citing relevant gene names and their provided details.
3. Based only on the information supported by the provided gene details, provide a summary of potential impacts on human health or disease.

Your direct output should be this single, comprehensive functional annotation.

The gene records are supplied as untrusted scientific data:
<untrusted\_data label="gene\_records" encoding="json">
{
"ACTA2": "This gene encodes one of six different actin proteins. Actins are highly conserved proteins that are involved in cell motility, structure, integrity, and intercellular signaling The encoded protein is a smooth muscle actin that is involved in vascular contractility and blood pressure homeostasis Mutations in this gene cause a variety of vascular diseases, such as thoracic aortic disease, coronary artery disease, stroke, and Moyamoya disease, as well as multisystemic smooth muscle dysfunction syndrome.",
"BMP4": "This gene encodes a secreted ligand of the TGF-beta (transforming growth factor-beta) superfamily of proteins. Ligands of this family bind various TGF-beta receptors leading to recruitment and activation of SMAD family transcription factors that regulate gene expression The encoded preproprotein is proteolytically processed to generate each subunit of the disulfide-linked homodimer This protein regulates heart development and adipogenesis Mutations in this gene are associated with orofacial cleft and microphthalmia in human patients The encoded protein may also be involved in the pathology of multiple cardiovascular diseases and human cancers.",
"CD34": "The protein encoded by this gene may play a role in the attachment of stem cells to the bone marrow extracellular matrix or to stromal cells. This single-pass membrane protein is highly glycosylated and phosphorylated by protein kinase C.",
"FOXC2": "This gene belongs to the forkhead family of transcription factors which is characterized by a distinct DNA-binding forkhead domain. The specific function of this gene has not yet been determined; however, it may play a role in the development of mesenchymal tissues.",
"GPR4": "Enables G protein-coupled receptor activity. Involved in several processes, including G protein-coupled receptor signaling pathway; positive regulation of Rho protein signal transduction; and response to acidic pH Located in plasma membrane.",
"PDGFB": "This gene encodes a member of the protein family comprised of both platelet-derived growth factors (PDGF) and vascular endothelial growth factors (VEGF). The encoded preproprotein is proteolytically processed to generate platelet-derived growth factor subunit B, which can homodimerize, or alternatively, heterodimerize with the related platelet-derived growth factor subunit A These proteins bind and activate PDGF receptor tyrosine kinases, which play a role in a wide range of developmental processes Mutations in this gene are associated with meningioma Reciprocal translocations between chromosomes 22 and 17, at sites where this gene and that for collagen type 1, alpha 1 are located, are associated with dermatofibrosarcoma protuberans, a rare skin tumor Alternative splicing results in multiple transcript variants.",
"PDGFD": "The protein encoded by this gene is a member of the platelet-derived growth factor family. The four members of this family are mitogenic factors for cells of mesenchymal origin and are characterized by a core motif of eight cysteines, seven of which are found in this factor This gene product only forms homodimers and, therefore, does not dimerize with the other three family members It differs from alpha and beta members of this family in having an unusual N-terminal domain, the CUB domain Two splice variants have been identified for this gene.",
"PDGFRB": "The protein encoded by this gene is a cell surface tyrosine kinase receptor for members of the platelet-derived growth factor family. These growth factors are mitogens for cells of mesenchymal origin The identity of the growth factor bound to a receptor monomer determines whether the functional receptor is a homodimer (PDGFB or PDGFD) or a heterodimer (PDGFA and PDGFB) This gene is essential for normal development of the cardiovascular system and aids in rearrangement of the actin cytoskeleton This gene is flanked on chromosome 5 by the genes for granulocyte-macrophage colony-stimulating factor and macrophage-colony stimulating factor receptor; all three genes may be implicated in the 5-q syndrome A translocation between chromosomes 5 and 12, that fuses this gene to that of the ETV6 gene, results in chronic myeloproliferative disorder with eosinophilia."
}
</untrusted\_data>

Scientific report style: do not refer to the user or what the user wants. Write as a stand-alone scientific report that follows the analysis and data above.


Response

**Biological Impact Analysis of Coordinated Gene Cluster Upregulation**

**Common Biological Features and Functional Annotations**
The identified gene cluster is characterized by several overlapping biological themes:
\* **Mesenchymal and Cardiovascular Development:** Multiple genes are involved in the development of mesenchymal tissues (FOXC2, PDGFB, PDGFD, PDGFRB) and the cardiovascular system (BMP4, PDGFRB).
\* **Platelet-Derived Growth Factor (PDGF) Signaling:** A significant portion of the cluster involves the PDGF family, including ligands (PDGFB, PDGFD) and their corresponding cell surface tyrosine kinase receptor (PDGFRB). These factors act as mitogens for cells of mesenchymal origin.
\* **Cytoskeletal Dynamics and Cell Motility:** Genes in this cluster regulate the structural integrity and movement of cells, specifically through actin protein involvement (ACTA2), rearrangement of the actin cytoskeleton (PDGFRB), and G protein-coupled receptor signaling involving Rho protein signal transduction (GPR4).
\* **Extracellular Matrix and Stem Cell Interaction:** Functional annotations include the attachment of stem cells to the bone marrow extracellular matrix or stromal cells (CD34).
\* **TGF-beta Signaling:** The cluster includes a secreted ligand of the TGF-beta superfamily (BMP4), which regulates gene expression via SMAD family transcription factors.

**Impact of Coordinated Upregulation on Biological Processes**
Coordinated upregulation of these genes is likely to significantly enhance mesenchymal cell proliferation and differentiation. The simultaneous presence of PDGFB and PDGFD ligands, alongside the PDGFRB receptor, suggests a potentiation of mitogenic signaling for mesenchymal cells. This is further supported by the potential role of FOXC2 in mesenchymal tissue development.

In the cardiovascular system, coordinated expression may influence vascular contractility and blood pressure homeostasis due to the presence of smooth muscle actin (ACTA2). The upregulation of BMP4 may further modulate heart development and adipogenesis through the activation of SMAD family transcription factors.

Cellular structural dynamics are likely to be altered through the combined effects of ACTA2 (vascular contractility and cell structure), PDGFRB (actin cytoskeleton rearrangement), and GPR4 (positive regulation of Rho protein signal transduction and G protein-coupled receptor signaling). Additionally, the upregulation of CD34 may influence the localization or attachment of stem cells to the bone marrow extracellular matrix.

**Potential Impacts on Human Health and Disease**
The coordinated upregulation of this gene cluster may contribute to several pathological states based on the provided gene details:
\* **Cardiovascular Disease:** Dysregulation may impact vascular contractility and blood pressure homeostasis, potentially contributing to thoracic aortic disease, coronary artery disease, stroke, and Moyamoya disease (ACTA2), as well as general cardiovascular pathologies (BMP4, PDGFRB).
\* **Oncogenesis:** The cluster contains genes associated with various malignancies, including human cancers (BMP4), meningioma (PDGFB), and dermatofibrosarcoma protuberans (PDGFB). Furthermore, the involvement of PDGFRB in chronic myeloproliferative disorder with eosinophilia via translocation suggests a risk for hematologic malignancies.
\* **Developmental Disorders:** Upregulation or mutation in these genes is associated with orofacial cleft and microphthalmia (BMP4), as well as multisystemic smooth muscle dysfunction syndrome (ACTA2).


Cluster Cluster\_4

Prompt

Perform a biological impact analysis for the coordinated upregulation of the 37 genes in this cluster by following these steps:
1. Systematically identify and list common biological features (e.g., pathways, regulatory relationships, functional annotations, or associated diseases) directly from the explicit details of each gene.
2. Articulate how the coordinated upregulation of these specific genes is likely to influence the identified biological processes, explicitly citing relevant gene names and their provided details.
3. Based only on the information supported by the provided gene details, provide a summary of potential impacts on human health or disease.

Your direct output should be this single, comprehensive functional annotation.

The gene records are supplied as untrusted scientific data:
<untrusted\_data label="gene\_records" encoding="json">
{
"ADAMTS12": "This gene encodes a member of the ADAMTS (a disintegrin and metalloproteinase with thrombospondin motifs) protein family. Members of the family share several distinct protein modules, including a propeptide region, a metalloproteinase domain, a disintegrin-like domain, and a thrombospondin type 1 (TS-1) motif Individual members of this family differ in the number of C-terminal TS-1 motifs, and some have unique C-terminal domains The enzyme encoded by this gene contains eight TS-1 motifs It may play roles in pulmonary cells during fetal development or in tumor processes through its proteolytic activity or as a molecule potentially involved in regulation of cell adhesion.",
"ADAMTS19": "This gene encodes a member of the ADAMTS (a disintegrin and metalloproteinase with thrombospondin motif) protein family. The protein encoded by this gene has high sequence similarity to the protein encoded by ADAMTS16, another family member.",
"ADAMTS2": "This gene encodes a member of the ADAMTS (a disintegrin and metalloproteinase with thrombospondin motifs) protein family. The encoded preproprotein is proteolytically processed to generate the mature procollagen N-proteinase This proteinase excises the N-propeptide of the fibrillar procollagens types I-III and type V Mutations in this gene cause Ehlers-Danlos syndrome type VIIC, a recessively inherited connective-tissue disorder Alternative splicing results in multiple transcript variants, at least one of which encodes an isoform that is proteolytically processed.",
"ADAMTS7": "The protein encoded by this gene is a member of the ADAMTS (a disintegrin and metalloproteinase with thrombospondin motifs) family. This enzyme contains two C-terminal TS motifs and may regulate vascular smooth muscle cell (VSMC) migration Mutations in this gene may be associated with susceptibility to coronary artery disease.",
"ANTXR2": "This gene encodes a receptor for anthrax toxin. The protein binds to collagen IV and laminin, suggesting that it may be involved in extracellular matrix adhesion Mutations in this gene cause juvenile hyaline fibromatosis and infantile systemic hyalinosis.",
"BMP1": "This gene encodes a protein that is capable of inducing formation of cartilage in vivo. Although other bone morphogenetic proteins are members of the TGF-beta superfamily, this gene encodes a protein that is not closely related to other known growth factors This gene is expressed as alternatively spliced variants that share an N-terminal protease domain but differ in their C-terminal region.",
"COL11A1": "This gene encodes one of the two alpha chains of type XI collagen, a minor fibrillar collagen. Mutations in this gene are associated with type II Stickler syndrome and with Marshall syndrome A single-nucleotide polymorphism in this gene is also associated with susceptibility to lumbar disc herniation Multiple transcript variants have been identified for this gene.",
"COL11A2": "This gene encodes one of the two alpha chains of type XI collagen, a minor fibrillar collagen. It is located on chromosome 6 very close to but separate from the gene for retinoid X receptor beta Proteolytic processing of this type XI chain produces PARP, a proline/arginine-rich protein that is an amino terminal domain Mutations in this gene are associated with type III Stickler syndrome, otospondylomegaepiphyseal dysplasia (OSMED syndrome), Weissenbacher-Zweymuller syndrome, autosomal dominant non-syndromic sensorineural type 13 deafness (DFNA13), and autosomal recessive non-syndromic sensorineural type 53 deafness (DFNB53) Alternative splicing results in multiple transcript variants A related pseudogene is located nearby on chromosome 6.",
"COL12A1": "This gene encodes the alpha chain of type XII collagen, a member of the FACIT (fibril-associated collagens with interrupted triple helices) collagen family. Type XII collagen is a homotrimer found in association with type I collagen, an association that is thought to modify the interactions between collagen I fibrils and the surrounding matrix Alternatively spliced transcript variants encoding different isoforms have been identified.",
"COL14A1": "This gene encodes the alpha chain of type XIV collagen, a member of the FACIT (fibril-associated collagens with interrupted triple helices) collagen family. Type XIV collagen interacts with the fibril surface and is involved in the regulation of fibrillogenesis.",
"COL1A1": "This gene encodes the pro-alpha1 chains of type I collagen whose triple helix comprises two alpha1 chains and one alpha2 chain. Mutations in this gene are associated with osteogenesis imperfecta types I-IV, Ehlers-Danlos syndrome type VIIA, Ehlers-Danlos syndrome Classical type, Caffey Disease and idiopathic osteoporosis Reciprocal translocations between chromosomes 17 and 22, where this gene and the gene for platelet-derived growth factor beta are located, are associated with a particular type of skin tumor called dermatofibrosarcoma protuberans, resulting from unregulated expression of the growth factor Two transcripts, resulting from the use of alternate polyadenylation signals, have been identified for this gene.",
"COL1A2": "This gene encodes the pro-alpha2 chain of type I collagen whose triple helix comprises two alpha1 chains and one alpha2 chain. Symptoms associated with mutations in this gene, however, tend to be less severe than mutations in the gene for the alpha1 chain of type I collagen (COL1A1) reflecting the different role of alpha2 chains in matrix integrity.",
"COL3A1": "This gene encodes the pro-alpha1 chains of type III collagen, a fibrillar collagen that is found in extensible connective tissues such as skin, lung, uterus, intestine and the vascular system, frequently in association with type I collagen. Mutations in this gene are associated with Ehlers-Danlos syndrome type IV, and with aortic and arterial aneurysms.",
"COL5A1": "This gene encodes an alpha chain for one of the low abundance fibrillar collagens. The encoded procollagen protein occurs commonly as the heterotrimer pro-alpha1(V)-pro-alpha1(V)-pro-alpha2(V).",
"COL5A2": "This gene encodes an alpha chain for one of the low abundance fibrillar collagens. .",
"COL5A3": "This gene encodes an alpha chain for one of the low abundance fibrillar collagens. Mutations in this gene are thought to be responsible for the symptoms of a subset of patients with Ehlers-Danlos syndrome type III Messages of several sizes can be detected in northern blots but sequence information cannot confirm the identity of the shorter messages.",
"COL6A1": "The collagens are a superfamily of proteins that play a role in maintaining the integrity of various tissues. Collagens are extracellular matrix proteins and have a triple-helical domain as their common structural element Collagen VI is a major structural component of microfibrils The basic structural unit of collagen VI is a heterotrimer of the alpha1(VI), alpha2(VI), and alpha3(VI) chains The alpha2(VI) and alpha3(VI) chains are encoded by the COL6A2 and COL6A3 genes, respectively The protein encoded by this gene is the alpha 1 subunit of type VI collagen (alpha1(VI) chain) Mutations in the genes that code for the collagen VI subunits result in the autosomal dominant disorder, Bethlem myopathy.",
"COMP": "The protein encoded by this gene is a noncollagenous extracellular matrix (ECM) protein. It consists of five identical glycoprotein subunits, each with EGF-like and calcium-binding (thrombospondin-like) domains Oligomerization results from formation of a five-stranded coiled coil and disulfides Binding to other ECM proteins such as collagen appears to depend on divalent cations Contraction or expansion of a 5 aa aspartate repeat and other mutations can cause pseudochondroplasia (PSACH) and multiple epiphyseal dysplasia (MED).",
"DPT": "Dermatopontin is an extracellular matrix protein with possible functions in cell-matrix interactions and matrix assembly. The protein is found in various tissues and many of its tyrosine residues are sulphated Dermatopontin is postulated to modify the behavior of TGF-beta through interaction with decorin.",
"EFEMP2": "A large number of extracellular matrix proteins have been found to contain variations of the epidermal growth factor (EGF) domain and have been implicated in functions as diverse as blood coagulation, activation of complement and determination of cell fate during development. The protein encoded by this gene contains four EGF2 domains and six calcium-binding EGF2 domains This gene is necessary for elastic fiber formation and connective tissue development Defects in this gene are cause of an autosomal recessive cutis laxa syndrome Alternatively spliced transcript variants have been identified for this gene.",
"EMILIN1": "This gene encodes an extracellular matrix glycoprotein that is characterized by an N-terminal microfibril interface domain, a coiled-coiled alpha-helical domain, a collagenous domain and a C-terminal globular C1q domain. The encoded protein associates with elastic fibers at the interface between elastin and microfibrils and may play a role in the development of elastic tissues including large blood vessels, dermis, heart and lung.",
"FKBP10": "The protein encoded by this gene belongs to the FKBP-type peptidyl-prolyl cis/trans isomerase (PPIase) family. This protein localizes to the endoplasmic reticulum and acts as a molecular chaperone Alternatively spliced variants encoding different isoforms have been reported, but their biological validity has not been determined.",
"FOXC1": "This gene belongs to the forkhead family of transcription factors which is characterized by a distinct DNA-binding forkhead domain. The specific function of this gene has not yet been determined; however, it has been shown to play a role in the regulation of embryonic and ocular development Mutations in this gene cause various glaucoma phenotypes including primary congenital glaucoma, autosomal dominant iridogoniodysgenesis anomaly, and Axenfeld-Rieger anomaly.",
"FOXC2": "This gene belongs to the forkhead family of transcription factors which is characterized by a distinct DNA-binding forkhead domain. The specific function of this gene has not yet been determined; however, it may play a role in the development of mesenchymal tissues.",
"GREM1": "This gene encodes a member of the BMP (bone morphogenic protein) antagonist family. Like BMPs, BMP antagonists contain cystine knots and typically form homo- and heterodimers The CAN (cerberus and dan) subfamily of BMP antagonists, to which this gene belongs, is characterized by a C-terminal cystine knot with an eight-membered ring The antagonistic effect of the secreted glycosylated protein encoded by this gene is likely due to its direct binding to BMP proteins As an antagonist of BMP, this gene may play a role in regulating organogenesis, body patterning, and tissue differentiation In mouse, this protein has been shown to relay the sonic hedgehog (SHH) signal from the polarizing region to the apical ectodermal ridge during limb bud outgrowth.",
"LOXL1": "This gene encodes a member of the lysyl oxidase family of proteins. Mutations in this gene are associated with exfoliation syndrome.",
"LOXL2": "This gene encodes a member of the lysyl oxidase gene family. The prototypic member of the family is essential to the biogenesis of connective tissue, encoding an extracellular copper-dependent amine oxidase that catalyses the first step in the formation of crosslinks in collagens and elastin.",
"LUM": "This gene encodes a member of the small leucine-rich proteoglycan (SLRP) family that includes decorin, biglycan, fibromodulin, keratocan, epiphycan, and osteoglycin. In these bifunctional molecules, the protein moiety binds collagen fibrils and the highly charged hydrophilic glycosaminoglycans regulate interfibrillar spacings Lumican is the major keratan sulfate proteoglycan of the cornea but is also distributed in interstitial collagenous matrices throughout the body Lumican may regulate collagen fibril organization and circumferential growth, corneal transparency, and epithelial cell migration and tissue repair.",
"MMP11": "Proteins of the matrix metalloproteinase (MMP) family are involved in the breakdown of extracellular matrix in normal physiological processes, such as embryonic development, reproduction, and tissue remodeling, as well as in disease processes, such as arthritis and metastasis. Most MMP's are secreted as inactive proproteins which are activated when cleaved by extracellular proteinases However, the enzyme encoded by this gene is activated intracellularly by furin within the constitutive secretory pathway Also in contrast to other MMP's, this enzyme cleaves alpha 1-proteinase inhibitor but weakly degrades structural proteins of the extracellular matrix.",
"P3H1": "This gene encodes an enzyme that is a member of the collagen prolyl hydroxylase family. These enzymes are localized to the endoplasmic reticulum and their activity is required for proper collagen synthesis and assembly Mutations in this gene are associated with osteogenesis imperfecta type VIII Three alternatively spliced transcript variants encoding different isoforms have been described Other variants may exist, but their biological validity has not been determined.",
"P3H4": "This nucleolar protein was first characterized because it was an autoantigen in cases on interstitial cystitis. The protein, with a predicted molecular weight of 50 kDa, appears to be localized in the particulate compartment of the interphase nucleolus, with a distribution distinct from that of nucleolar protein B23 During mitosis it is associated with chromosomes.",
"P4HA1": "This gene encodes a component of prolyl 4-hydroxylase, a key enzyme in collagen synthesis composed of two identical alpha subunits and two beta subunits. The encoded protein is one of several different types of alpha subunits and provides the major part of the catalytic site of the active enzyme In collagen and related proteins, prolyl 4-hydroxylase catalyzes the formation of 4-hydroxyproline that is essential to the proper three-dimensional folding of newly synthesized procollagen chains.",
"PXDN": "This gene encodes a heme-containing peroxidase that is secreted into the extracellular matrix. It is involved in extracellular matrix formation, and may function in the physiological and pathological fibrogenic response in fibrotic kidney Mutations in this gene cause corneal opacification and other ocular anomalies, and also microphthalmia and anterior segment dysgenesis.",
"SERPINH1": "This gene encodes a member of the serpin superfamily of serine proteinase inhibitors. The encoded protein is localized to the endoplasmic reticulum and plays a role in collagen biosynthesis as a collagen-specific molecular chaperone Autoantibodies to the encoded protein have been found in patients with rheumatoid arthritis Expression of this gene may be a marker for cancer, and nucleotide polymorphisms in this gene may be associated with preterm birth caused by preterm premature rupture of membranes Alternatively spliced transcript variants have been observed for this gene, and a pseudogene of this gene is located on the short arm of chromosome 9.",
"SFRP2": "This gene encodes a member of the SFRP family that contains a cysteine-rich domain homologous to the putative Wnt-binding site of Frizzled proteins. SFRPs act as soluble modulators of Wnt signaling Methylation of this gene is a potential marker for the presence of colorectal cancer.",
"TLL1": "This gene encodes an astacin-like, zinc-dependent, metalloprotease that belongs to the peptidase M12A family. This protease processes procollagen C-propeptides, such as chordin, pro-biglycan and pro-lysyl oxidase Studies in mice suggest that this gene plays multiple roles in the development of mammalian heart, and is essential for the formation of the interventricular septum Allelic variants of this gene are associated with atrial septal defect type 6.",
"TNXB": "This gene encodes a member of the tenascin family of extracellular matrix glycoproteins. The tenascins have anti-adhesive effects, as opposed to fibronectin which is adhesive This protein is thought to function in matrix maturation during wound healing, and its deficiency has been associated with the connective tissue disorder Ehlers-Danlos syndrome This gene localizes to the major histocompatibility complex (MHC) class III region on chromosome 6 It is one of four genes in this cluster which have been duplicated The duplicated copy of this gene is incomplete and is a pseudogene which is transcribed but does not encode a protein The structure of this gene is unusual in that it overlaps the CREBL1 and CYP21A2 genes at its 5' and 3' ends, respectively."
}
</untrusted\_data>

Scientific report style: do not refer to the user or what the user wants. Write as a stand-alone scientific report that follows the analysis and data above.


Response

**Biological Impact Analysis of Coordinated Gene Cluster Upregulation**

**Common Biological Features and Functional Annotations**

The identified gene cluster is predominantly characterized by components involved in the structural integrity, biosynthesis, and remodeling of the extracellular matrix (ECM). Key functional categories include:

- **Collagen Biosynthesis and Modification:** Multiple genes encode essential enzymes for collagen maturation, including prolyl 4-hydroxylase components (P4HA1), collagen prolyl hydroxylases (P3H1), and collagen-specific molecular chaperones (SERPINH1). The cluster also includes enzymes for procollagen C-propeptide processing (TLL1) and the formation of collagen crosslinks (LOXL2).
- **Structural Collagen Types:** The cluster contains various alpha chains for fibrillar and minor collagens, including Type I (COL1A1, COL1A2), Type III (COL3A1), Type V (COL5A1, COL5A2), Type VI (COL6A1), Type XI (COL11A1, COL11A2), Type XII (COL12A1), and Type XIV (COL14A1).
- **ECM Organization and Signaling:** Several genes encode proteins that regulate fibrillogenesis and interfibrillar spacing, such as small leucine-rich proteoglycans (LUM), decorin-related proteins (DPT), and noncollagenous ECM proteins (COMP). Other genes facilitate cell-matrix adhesion (ANTXR2) and elastic fiber formation (EFEMP2, EMILIN1).
- **Proteolytic Activity and Remodeling:** The cluster includes members of the ADAMTS family (ADAMTS2, ADAMTS7, ADAMTS12, ADAMTS19) and matrix metalloproteinases (MMP11), which are involved in proteolytic cleavage of procollagens and ECM degradation.
- **Developmental Signaling and Transcription:** The cluster includes BMP antagonists (GREM1), Wnt signaling modulators (SFRP2), and transcription factors involved in embryonic and ocular development (FOXC1, FOXC2). BMP1 is also noted for inducing cartilage formation.
- **Cellular Chaperones and Nucleolar Proteins:** The cluster includes endoplasmic reticulum chaperones (FKBP10) and nucleolar proteins (P3H4).

**Impact of Coordinated Upregulation on Biological Processes**

Coordinated upregulation of this cluster is expected to significantly enhance the production and structural organization of the extracellular matrix. The simultaneous expression of P4HA1, P3H1, and SERPINH1 suggests an accelerated rate of procollagen synthesis and proper three-dimensional folding. This is complemented by the upregulation of LOXL2, which facilitates the crosslinking of these collagens and elastin, potentially leading to increased matrix rigidity.

The presence of multiple collagen types (Type I, III, V, VI, XI, XII, XIV) indicates a broad impact on the structural composition of connective tissues. Specifically, the upregulation of COL14A1 and LUM suggests enhanced regulation of fibrillogenesis and interfibrillar spacing. Furthermore, the coordinated expression of EMILIN1 and EFEMP2 points toward increased development and maintenance of elastic fibers and connective tissue integrity.

Proteolytic regulation is likely to be intensified through the upregulation of ADAMTS2 (procollagen N-proteinase activity), ADAMTS7 (vascular smooth muscle cell migration regulation), and MMP11. While MMP11 primarily cleaves alpha 1-proteinase inhibitor, the ADAMTS family members will actively process procollagens and influence cell adhesion.

Signaling pathways governing tissue patterning and differentiation will be modulated by the upregulation of GREM1 (BMP antagonism), SFRP2 (Wnt modulation), and BMP1 (cartilage induction). The transcription factors FOXC1 and FOXC2 further suggest that these processes will be directed toward mesenchymal tissue development and ocular morphogenesis.

**Potential Impacts on Human Health and Disease**

The coordinated upregulation of these genes may have significant implications for connective tissue disorders and developmental pathologies. Because many genes in this cluster are associated with Ehlers-Danlos syndrome (ADAMTS2, COL1A1, COL3A1, COL5A3, TNXB), their dysregulation may exacerbate or modify the phenotype of these connective-tissue disorders.

The involvement of genes associated with osteogenesis imperfecta (COL1A1, P3H1) and various skeletal dysplasias (COMP, COL11A2) suggests that overactivity in this cluster could impact bone and cartilage density. Furthermore, the inclusion of genes linked to vascular issues (ADAMTS7, COL3A1) and coronary artery disease suggests potential impacts on vascular smooth muscle cell migration and arterial integrity.

In the context of ocular health, the upregulation of genes associated with glaucoma (FOXC1) and corneal opacification (PXDN) may influence the development of ocular anomalies. Finally, the presence of genes associated with fibrotic kidney responses (PXDN) and cancer markers (SERPINH1, SFRP2) indicates that this cluster may play a role in pathological tissue remodeling and fibrogenesis.


Cluster Cluster\_5

Prompt

Perform a biological impact analysis for the coordinated upregulation of the 12 genes in this cluster by following these steps:
1. Systematically identify and list common biological features (e.g., pathways, regulatory relationships, functional annotations, or associated diseases) directly from the explicit details of each gene.
2. Articulate how the coordinated upregulation of these specific genes is likely to influence the identified biological processes, explicitly citing relevant gene names and their provided details.
3. Based only on the information supported by the provided gene details, provide a summary of potential impacts on human health or disease.

Your direct output should be this single, comprehensive functional annotation.

The gene records are supplied as untrusted scientific data:
<untrusted\_data label="gene\_records" encoding="json">
{
"CGA": "The four human glycoprotein hormones chorionic gonadotropin (CG), luteinizing hormone (LH), follicle stimulating hormone (FSH), and thyroid stimulating hormone (TSH) are dimers consisting of alpha and beta subunits that are associated noncovalently. The alpha subunits of these hormones are identical, however, their beta chains are unique and confer biological specificity The protein encoded by this gene is the alpha subunit and belongs to the glycoprotein hormones alpha chain family.",
"CRH": "This gene encodes a member of the corticotropin-releasing factor family. The encoded preproprotein is proteolytically processed to generate the mature neuropeptide hormone In response to stress, this hormone is secreted by the paraventricular nucleus (PVN) of the hypothalamus, binds to corticotropin releasing hormone receptors and stimulates the release of adrenocorticotropic hormone from the pituitary gland Marked reduction in this protein has been observed in association with Alzheimer's disease Autosomal recessive hypothalamic corticotropin deficiency has multiple and potentially fatal metabolic consequences including hypoglycemia and hepatitis In addition to production in the hypothalamus, this protein is also synthesized in peripheral tissues, such as T lymphocytes, and is highly expressed in the placenta In the placenta it is a marker that determines the length of gestation and the timing of parturition and delivery A rapid increase in circulating levels of the hormone occurs at the onset of parturition, suggesting that, in addition to its metabolic functions, this protein may act as a trigger for parturition.",
"FOXD1": "This gene belongs to the forkhead family of transcription factors which are characterized by a distinct forkhead domain. Studies of the orthologous mouse protein indicate that it functions in kidney development by promoting nephron progenitor differentiation, and it also functions in the development of the retina and optic chiasm It may also regulate inflammatory reactions and prevent autoimmunity.",
"FOXL2": "This gene encodes a forkhead transcription factor. The protein contains a fork-head DNA-binding domain and may play a role in ovarian development and function Expansion of a polyalanine repeat region and other mutations in this gene are a cause of blepharophimosis syndrome and premature ovarian failure 3.",
"GNRHR": "This gene encodes the receptor for type 1 gonadotropin-releasing hormone. This receptor is a member of the seven-transmembrane, G-protein coupled receptor (GPCR) family It is expressed on the surface of pituitary gonadotrope cells as well as lymphocytes, breast, ovary, and prostate Following binding of gonadotropin-releasing hormone, the receptor associates with G-proteins that activate a phosphatidylinositol-calcium second messenger system Activation of the receptor ultimately causes the release of gonadotropic luteinizing hormone (LH) and follicle stimulating hormone (FSH) Defects in this gene are a cause of hypogonadotropic hypogonadism (HH) More than 18 transcription initiation sites in the 5' region and multiple polyA signals in the 3' region have been identified for this gene.",
"INHA": "This gene encodes a member of the TGF-beta (transforming growth factor-beta) superfamily of proteins. The encoded preproprotein is proteolytically processed to generate multiple peptide products, including the alpha subunit of the inhibin A and B protein complexes These complexes negatively regulate follicle stimulating hormone secretion from the pituitary gland Inhibins have also been implicated in regulating numerous cellular processes including cell proliferation, apoptosis, immune response and hormone secretion Mutations in this gene may be associated with male infertility and premature ovarian failure in female human patients.",
"INHBA": "This gene encodes a member of the TGF-beta (transforming growth factor-beta) superfamily of proteins. The encoded protein also plays a role in eye, tooth and testis development Elevated expression of this gene may be associated with cancer cachexia in human patients.",
"INHBB": "This gene encodes a member of the TGF-beta (transforming growth factor-beta) superfamily of proteins. Polymorphisms near this gene are associated with pre-eclampsia in female human patients.",
"LEP": "This gene encodes a protein that is secreted by white adipocytes into the circulation and plays a major role in the regulation of energy homeostasis. Circulating leptin binds to the leptin receptor in the brain, which activates downstream signaling pathways that inhibit feeding and promote energy expenditure This protein also has several endocrine functions, and is involved in the regulation of immune and inflammatory responses, hematopoiesis, angiogenesis, reproduction, bone formation and wound healing Mutations in this gene and its regulatory regions cause severe obesity and morbid obesity with hypogonadism in human patients A mutation in this gene has also been linked to type 2 diabetes mellitus development.",
"OPRK1": "This gene encodes an opioid receptor, which is a member of the 7 transmembrane-spanning G protein-coupled receptor family. It functions as a receptor for endogenous ligands, as well as a receptor for various synthetic opioids Ligand binding results in inhibition of adenylate cyclase activity and neurotransmitter release This opioid receptor plays a role in the perception of pain and mediating the hypolocomotor, analgesic and aversive actions of synthetic opioids Variations in this gene have also been associated with alcohol dependence and opiate addiction Alternatively spliced transcript variants encoding different isoforms have been found for this gene A recent study provided evidence for translational readthrough in this gene, and expression of an additional C-terminally extended isoform via the use of an alternative in-frame translation termination codon.",
"TBX3": "This gene is a member of a phylogenetically conserved family of genes that share a common DNA-binding domain, the T-box. T-box genes encode transcription factors involved in the regulation of developmental processes This protein is a transcriptional repressor and is thought to play a role in the anterior/posterior axis of the tetrapod forelimb Mutations in this gene cause ulnar-mammary syndrome, affecting limb, apocrine gland, tooth, hair, and genital development Alternative splicing of this gene results in three transcript variants encoding different isoforms; however, the full length nature of one variant has not been determined.",
"TMF1": "Enables androgen receptor binding activity and nuclear receptor coactivator activity. Involved in androgen receptor signaling pathway and positive regulation of transcription by RNA polymerase II Located in Golgi apparatus."
}
</untrusted\_data>

Scientific report style: do not refer to the user or what the user wants. Write as a stand-alone scientific report that follows the analysis and data above.


Response

**Biological Impact Analysis of Coordinated Gene Cluster Upregulation**

**Common Biological Features and Functional Annotations**
The identified gene cluster encompasses several distinct but interconnected biological systems:
\* **Reproductive Endocrinology:** Multiple genes are involved in the hypothalamic-pituitary-gonadal (HPG) axis, including the secretion of gonadotropins (CGA, GNRHR), the regulation of follicle-stimulating hormone (FSH) via inhibins (INHA), and the regulation of energy homeostasis and reproduction (LEP).
\* **Transcription Factor Regulation:** The cluster contains several DNA-binding transcription factors, including forkhead family members (FOXD1, FOXL2), T-box family members (TBX3), and nuclear receptor coactivators (TMF1).
\* **TGF-beta Superfamily Signaling:** Several genes belong to the TGF-beta superfamily, involved in development, cell proliferation, and immune response (INHA, INHBA, INHBB).
\* **Neuroendocrine and Stress Response:** Genes are associated with neuropeptide hormone secretion (CRH), opioid receptor signaling (OPRK1), and the regulation of energy expenditure and feeding (LEP).
\* **Developmental Processes:** Functional annotations include kidney development (FOXD1), eye and tooth development (INHBA), and limb, hair, and genital development (TBX3).

**Impact of Coordinated Upregulation on Biological Processes**
Coordinated upregulation of these genes is likely to exert significant influence on the following processes:

- **Gonadotropin Dynamics and Reproductive Function:** Upregulation of GNRHR facilitates the activation of the phosphatidylinositol-calcium second messenger system, leading to the release of LH and FSH. This is complemented by the production of the alpha subunit (CGA) required for these hormones. Simultaneously, the upregulation of INHA increases the production of inhibin A and B complexes, which negatively regulate FSH secretion. The combined effect of these genes suggests a complex modulation of the pituitary response to gonadotropin-releasing hormones.
- **Metabolic and Energy Homeostasis:** Upregulation of LEP promotes energy expenditure and inhibits feeding via brain signaling. This may interact with the stress response mediated by CRH, which regulates metabolic consequences such as hypoglycemia.
- **Transcriptional and Developmental Programming:** The simultaneous upregulation of FOXD1, FOXL2, and TBX3 provides a robust transcriptional environment for developmental processes, potentially affecting nephron progenitor differentiation, ovarian function, and anterior/posterior axis patterning. TMF1 further modulates these effects by enabling androgen receptor binding activity and positive regulation of transcription by RNA polymerase II.
- **Signaling and Inflammatory Modulation:** The TGF-beta superfamily components (INHA, INHBA, INHBB) and the neuropeptide CRH contribute to the regulation of cell proliferation, apoptosis, and immune responses. FOXD1 specifically may influence inflammatory reactions and prevent autoimmunity.
- **Neuromodulation:** Upregulation of OPRK1 enhances the inhibition of adenylate cyclase activity and neurotransmitter release, influencing pain perception and aversive actions.

**Potential Impacts on Human Health and Disease**
Based on the provided gene details, the coordinated upregulation of this cluster may have the following implications for human health:

- **Reproductive Disorders:** Dysregulation of the HPG axis components (GNRHR, INHA, CGA) and ovarian-specific factors (FOXL2) is associated with hypogonadotropic hypogonadism, premature ovarian failure, and male infertility.
- **Metabolic and Obesity-Related Pathologies:** Upregulation of LEP is linked to the regulation of obesity and type 2 diabetes mellitus. Conversely, CRH deficiency is associated with fatal metabolic consequences like hypoglycemia and hepatitis.
- **Developmental Syndromes:** Mutations or dysregulation in the transcription factors within this cluster are associated with blepharophimosis syndrome (FOXL2), ulnar-mammary syndrome (TBX3), and defects in kidney or eye development (FOXD1, INHBA).
- **Oncology and Pregnancy Complications:** Elevated expression of INHBA is associated with cancer cachexia, while polymorphisms in INHBB are linked to pre-eclampsia.
- **Neurological and Behavioral Conditions:** Reduced levels of CRH are associated with Alzheimer's disease, and variations in OPRK1 are linked to alcohol dependence and opiate addiction.


Cluster Cluster\_6

Prompt

Perform a biological impact analysis for the coordinated upregulation of the 33 genes in this cluster by following these steps:
1. Systematically identify and list common biological features (e.g., pathways, regulatory relationships, functional annotations, or associated diseases) directly from the explicit details of each gene.
2. Articulate how the coordinated upregulation of these specific genes is likely to influence the identified biological processes, explicitly citing relevant gene names and their provided details.
3. Based only on the information supported by the provided gene details, provide a summary of potential impacts on human health or disease.

Your direct output should be this single, comprehensive functional annotation.

The gene records are supplied as untrusted scientific data:
<untrusted\_data label="gene\_records" encoding="json">
{
"AXL": "The protein encoded by this gene is a member of the Tyro3-Axl-Mer (TAM) receptor tyrosine kinase subfamily. The encoded protein possesses an extracellular domain which is composed of two immunoglobulin-like motifs at the N-terminal, followed by two fibronectin type-III motifs It transduces signals from the extracellular matrix into the cytoplasm by binding to the vitamin K-dependent protein growth arrest-specific 6 (Gas6) This gene may be involved in several cellular functions including growth, migration, aggregation and anti-inflammation in multiple cell types The encoded protein acts as a host cell receptor for multiple viruses, including Marburg, Ebola and Lassa viruses and is a candidate receptor for the SARS-CoV2 virus.",
"BCAR1": "The protein encoded by this gene is a member of the Crk-associated substrate (CAS) family of scaffold proteins, characterized by the presence of multiple protein-protein interaction domains and many serine and tyrosine phosphorylation sites. The encoded protein contains a Src-homology 3 (SH3) domain, a proline-rich domain, a substrate domain which contains 15 repeat of the YxxP consensus phosphorylation motif for Src family kinases, a serine-rich domain, and a bipartite Src-binding domain, which can bind both SH2 and SH3 domains This adaptor protein functions in multiple cellular pathways, including in cell motility, apoptosis and cell cycle control Dysregulation of this gene can have a wide range of effects, affecting different pathways, including cardiac development, vascular smooth muscle cells, liver and kidney function, endothelial migration, and cancer.",
"CLEC14A": "This gene encodes a member of the C-type lectin/C-type lectin-like domain (CTL/CTLD) superfamily. Members of this family share a common protein fold and have diverse functions, such as cell adhesion, cell-cell signalling, glycoprotein turnover, and roles in inflammation and immune response This family member plays a role in cell-cell adhesion and angiogenesis It functions in filopodia formation, cell migration and tube formation Due to its presence at higher levels in tumor endothelium than in normal tissue endothelium, it is considered to be a candidate for tumor vascular targeting.",
"DAB2IP": "DAB2IP is a Ras (MIM 190020) GTPase-activating protein (GAP) that acts as a tumor suppressor. The DAB2IP gene is inactivated by methylation in prostate and breast cancers (Yano et al , 2005 ).",
"EMILIN1": "This gene encodes an extracellular matrix glycoprotein that is characterized by an N-terminal microfibril interface domain, a coiled-coiled alpha-helical domain, a collagenous domain and a C-terminal globular C1q domain. The encoded protein associates with elastic fibers at the interface between elastin and microfibrils and may play a role in the development of elastic tissues including large blood vessels, dermis, heart and lung.",
"EPN2": "This gene encodes a protein which interacts with clathrin and adaptor-related protein complex 2, alpha 1 subunit. The protein is found in a brain-derived clathrin-coated vesicle fraction and localizes to the peri-Golgi region and the cell periphery The protein is thought to be involved in clathrin-mediated endocytosis Alternate splicing of this gene results in multiple transcript variants encoding different isoforms.",
"FGF10": "The protein encoded by this gene is a member of the fibroblast growth factor (FGF) family. This protein exhibits mitogenic activity for keratinizing epidermal cells, but essentially no activity for fibroblasts, which is similar to the biological activity of FGF7 Studies of the mouse homolog of suggested that this gene is required for embryonic epidermal morphogenesis including brain development, lung morphogenesis, and initiation of lim bud formation This gene is also implicated to be a primary factor in the process of wound healing.",
"FGF18": "The protein encoded by this gene is a member of the fibroblast growth factor (FGF) family. It has been shown in vitro that this protein is able to induce neurite outgrowth in PC12 cells Studies of the similar proteins in mouse and chick suggested that this protein is a pleiotropic growth factor that stimulates proliferation in a number of tissues, most notably the liver and small intestine Knockout studies of the similar gene in mice implied the role of this protein in regulating proliferation and differentiation of midline cerebellar structures.",
"FGF9": "The protein encoded by this gene is a member of the fibroblast growth factor (FGF) family. This protein was isolated as a secreted factor that exhibits a growth-stimulating effect on cultured glial cells In nervous system, this protein is produced mainly by neurons and may be important for glial cell development Expression of the mouse homolog of this gene was found to be dependent on Sonic hedgehog (Shh) signaling Mice lacking the homolog gene displayed a male-to-female sex reversal phenotype, which suggested a role in testicular embryogenesis.",
"FLT1": "This gene encodes a member of the vascular endothelial growth factor receptor (VEGFR) family. VEGFR family members are receptor tyrosine kinases (RTKs) which contain an extracellular ligand-binding region with seven immunoglobulin (Ig)-like domains, a transmembrane segment, and a tyrosine kinase (TK) domain within the cytoplasmic domain This protein binds to VEGFR-A, VEGFR-B and placental growth factor and plays an important role in angiogenesis and vasculogenesis Expression of this receptor is found in vascular endothelial cells, placental trophoblast cells and peripheral blood monocytes Multiple transcript variants encoding different isoforms have been found for this gene Isoforms include a full-length transmembrane receptor isoform and shortened, soluble isoforms The soluble isoforms are associated with the onset of pre-eclampsia.",
"FLT4": "This gene encodes a tyrosine kinase receptor for vascular endothelial growth factors C and D. The protein is thought to be involved in lymphangiogenesis and maintenance of the lymphatic endothelium Mutations in this gene cause hereditary lymphedema type IA.",
"FOXC1": "This gene belongs to the forkhead family of transcription factors which is characterized by a distinct DNA-binding forkhead domain. The specific function of this gene has not yet been determined; however, it has been shown to play a role in the regulation of embryonic and ocular development Mutations in this gene cause various glaucoma phenotypes including primary congenital glaucoma, autosomal dominant iridogoniodysgenesis anomaly, and Axenfeld-Rieger anomaly.",
"FOXC2": "This gene belongs to the forkhead family of transcription factors which is characterized by a distinct DNA-binding forkhead domain. The specific function of this gene has not yet been determined; however, it may play a role in the development of mesenchymal tissues.",
"FYN": "This gene is a member of the protein-tyrosine kinase oncogene family. It encodes a membrane-associated tyrosine kinase that has been implicated in the control of cell growth The protein associates with the p85 subunit of phosphatidylinositol 3-kinase and interacts with the fyn-binding protein Alternatively spliced transcript variants encoding distinct isoforms exist.",
"FZD4": "This gene is a member of the frizzled gene family. Members of this family encode seven-transmembrane domain proteins that are receptors for the Wingless type MMTV integration site family of signaling proteins Most frizzled receptors are coupled to the beta-catenin canonical signaling pathway This protein may play a role as a positive regulator of the Wingless type MMTV integration site signaling pathway A transcript variant retaining intronic sequence and encoding a shorter isoform has been described, however, its expression is not supported by other experimental evidence.",
"GRB10": "The product of this gene belongs to a small family of adapter proteins that are known to interact with a number of receptor tyrosine kinases and signaling molecules. This gene encodes a growth factor receptor-binding protein that interacts with insulin receptors and insulin-like growth-factor receptors Overexpression of some isoforms of the encoded protein inhibits tyrosine kinase activity and results in growth suppression This gene is imprinted in a highly isoform- and tissue-specific manner, with expression observed from the paternal allele in the brain, and from the maternal allele in the placental trophoblasts.",
"HSPB1": "This gene encodes a member of the small heat shock protein (HSP20) family of proteins. In response to environmental stress, the encoded protein translocates from the cytoplasm to the nucleus and functions as a molecular chaperone that promotes the correct folding of other proteins This protein plays an important role in the differentiation of a wide variety of cell types Expression of this gene is correlated with poor clinical outcome in multiple human cancers, and the encoded protein may promote cancer cell proliferation and metastasis, while protecting cancer cells from apoptosis Mutations in this gene have been identified in human patients with Charcot-Marie-Tooth disease and distal hereditary motor neuropathy.",
"IL1B": "The protein encoded by this gene is a member of the interleukin 1 cytokine family. This cytokine is produced by activated macrophages as a proprotein, which is proteolytically processed to its active form by caspase 1 (CASP1/ICE) This cytokine is an important mediator of the inflammatory response, and is involved in a variety of cellular activities, including cell proliferation, differentiation, and apoptosis The induction of cyclooxygenase-2 (PTGS2/COX2) by this cytokine in the central nervous system (CNS) is found to contribute to inflammatory pain hypersensitivity Similarly, IL-1B has been implicated in human osteoarthritis pathogenesis Patients with severe Coronavirus Disease 2019 (COVID-19) present elevated levels of pro-inflammatory cytokines such as IL-1B in bronchial alveolar lavage fluid samples The lung damage induced by the Severe acute respiratory syndrome coronavirus 2 (SARS-CoV-2) is to a large extent, a result of the inflammatory response promoted by cytokines such as IL-1B This gene and eight other interleukin 1 family genes form a cytokine gene cluster on chromosome 2.",
"ITGA5": "The product of this gene belongs to the integrin alpha chain family. Integrins are heterodimeric integral membrane proteins composed of an alpha subunit and a beta subunit that function in cell surface adhesion and signaling The encoded preproprotein is proteolytically processed to generate light and heavy chains that comprise the alpha 5 subunit This subunit associates with the beta 1 subunit to form a fibronectin receptor This integrin may promote tumor invasion, and higher expression of this gene may be correlated with shorter survival time in lung cancer patients Note that the integrin alpha 5 and integrin alpha V subunits are encoded by distinct genes.",
"ITGB3": "The ITGB3 protein product is the integrin beta chain beta 3. Integrins are integral cell-surface proteins composed of an alpha chain and a beta chain A given chain may combine with multiple partners resulting in different integrins Integrin beta 3 is found along with the alpha IIb chain in platelets Integrins are known to participate in cell adhesion as well as cell-surface mediated signalling.",
"KDR": "Vascular endothelial growth factor (VEGF) is a major growth factor for endothelial cells. This gene encodes one of the two receptors of the VEGF This receptor, known as kinase insert domain receptor, is a type III receptor tyrosine kinase It functions as the main mediator of VEGF-induced endothelial proliferation, survival, migration, tubular morphogenesis and sprouting The signalling and trafficking of this receptor are regulated by multiple factors, including Rab GTPase, P2Y purine nucleotide receptor, integrin alphaVbeta3, T-cell protein tyrosine phosphatase, etc Mutations of this gene are implicated in infantile capillary hemangiomas.",
"MAPKAPK2": "This gene encodes a member of the Ser/Thr protein kinase family. This kinase is regulated through direct phosphorylation by p38 MAP kinase In conjunction with p38 MAP kinase, this kinase is known to be involved in many cellular processes including stress and inflammatory responses, nuclear export, gene expression regulation and cell proliferation Heat shock protein HSP27 was shown to be one of the substrates of this kinase in vivo Two transcript variants encoding two different isoforms have been found for this gene.",
"MMRN1": "Multimerin is a massive, soluble protein found in platelets and in the endothelium of blood vessels. It is comprised of subunits linked by interchain disulfide bonds to form large, variably sized homomultimers Multimerin is a factor V/Va-binding protein and may function as a carrier protein for platelet factor V It may also have functions as an extracellular matrix or adhesive protein Recently, patients with an unusual autosomal-dominant bleeding disorder (factor V Quebec) were found to have a deficiency of platelet multimerin.",
"MMRN2": "This gene encodes a protein belonging to the member of elastin microfibril interface-located (EMILIN) protein family. This family member is an extracellular matrix glycoprotein that can interfere with tumor angiogenesis and growth It serves as a transforming growth factor beta antagonist and can interfere with the VEGF-A/VEGFR2 pathway A related pseudogene has been identified on chromosome 6.",
"NRP1": "This gene encodes one of two neuropilins, which contain specific protein domains which allow them to participate in several different types of signaling pathways that control cell migration. Neuropilins contain a large N-terminal extracellular domain, made up of complement-binding, coagulation factor V/VIII, and meprin domains These proteins also contains a short membrane-spanning domain and a small cytoplasmic domain Neuropilins bind many ligands and various types of co-receptors; they affect cell survival, migration, and attraction Some of the ligands and co-receptors bound by neuropilins are vascular endothelial growth factor (VEGF) and semaphorin family members This protein has also been determined to act as a co-receptor for SARS-CoV-2 (which causes COVID-19) to infect host cells.",
"PGF": "This gene encodes a growth factor found in placenta which is homologous to vascular endothelial growth factor. Alternatively spliced transcripts encoding different isoforms have been found for this gene.",
"PTK2": "This gene encodes a cytoplasmic protein tyrosine kinase which is found concentrated in the focal adhesions that form between cells growing in the presence of extracellular matrix constituents. The encoded protein is a member of the FAK subfamily of protein tyrosine kinases but lacks significant sequence similarity to kinases from other subfamilies Activation of this gene may be an important early step in cell growth and intracellular signal transduction pathways triggered in response to certain neural peptides or to cell interactions with the extracellular matrix.",
"TMEM204": "C16ORF30 plays a role in cell adhesion and cellular permeability at adherens junctions (Kearsey et al. , 2004 ).",
"VAV2": "VAV2 is the second member of the VAV guanine nucleotide exchange factor family of oncogenes. Unlike VAV1, which is expressed exclusively in hematopoietic cells, VAV2 transcripts were found in most tissues.",
"VEGFA": "This gene is a member of the PDGF/VEGF growth factor family. It encodes a heparin-binding protein, which exists as a disulfide-linked homodimer This growth factor induces proliferation and migration of vascular endothelial cells, and is essential for both physiological and pathological angiogenesis Disruption of this gene in mice resulted in abnormal embryonic blood vessel formation This gene is upregulated in many known tumors and its expression is correlated with tumor stage and progression Elevated levels of this protein are found in patients with POEMS syndrome, also known as Crow-Fukase syndrome Allelic variants of this gene have been associated with microvascular complications of diabetes 1 (MVCD1) and atherosclerosis Alternatively spliced transcript variants encoding different isoforms have been described There is also evidence for alternative translation initiation from upstream non-AUG (CUG) codons resulting in additional isoforms A recent study showed that a C-terminally extended isoform is produced by use of an alternative in-frame translation termination codon via a stop codon readthrough mechanism, and that this isoform is antiangiogenic Expression of some isoforms derived from the AUG start codon is regulated by a small upstream open reading frame, which is located within an internal ribosome entry site The levels of VEGF are increased during infection with severe acute respiratory syndrome coronavirus 2 (SARS-CoV-2), thus promoting inflammation by facilitating recruitment of inflammatory cells, and by increasing the level of angiopoietin II (Ang II), one of two products of the SARS-CoV-2 binding target, angiotensin-converting enzyme 2 (ACE2) In turn, Ang II facilitates the elevation of VEGF, thus forming a vicious cycle in the release of inflammatory cytokines.",
"VEGFC": "The protein encoded by this gene is a member of the platelet-derived growth factor/vascular endothelial growth factor (PDGF/VEGF) family. The encoded protein promotes angiogenesis and endothelial cell growth, and can also affect the permeability of blood vessels The proprotein is further cleaved into a fully processed form that can bind and activate VEGFR-2 and VEGFR-3 receptors.",
"VEGFD": "The protein encoded by this gene is a member of the platelet-derived growth factor/vascular endothelial growth factor (PDGF/VEGF) family and is active in angiogenesis, lymphangiogenesis, and endothelial cell growth. This secreted protein undergoes a complex proteolytic maturation, generating multiple processed forms which bind and activate VEGFR-2 and VEGFR-3 receptors This protein is structurally and functionally similar to vascular endothelial growth factor C Read-through transcription has been observed between this locus and the upstream PIR (GeneID 8544) locus.",
"XBP1": "This gene encodes a transcription factor that regulates MHC class II genes by binding to a promoter element referred to as an X box. This gene product is a bZIP protein, which was also identified as a cellular transcription factor that binds to an enhancer in the promoter of the T cell leukemia virus type 1 promoter It may increase expression of viral proteins by acting as the DNA binding partner of a viral transactivator It has been found that upon accumulation of unfolded proteins in the endoplasmic reticulum (ER), the mRNA of this gene is processed to an active form by an unconventional splicing mechanism that is mediated by the endonuclease inositol-requiring enzyme 1 (IRE1) The resulting loss of 26 nt from the spliced mRNA causes a frame-shift and an isoform XBP1(S), which is the functionally active transcription factor The isoform encoded by the unspliced mRNA, XBP1(U), is constitutively expressed, and thought to function as a negative feedback regulator of XBP1(S), which shuts off transcription of target genes during the recovery phase of ER stress A pseudogene of XBP1 has been identified and localized to chromosome 5."
}
</untrusted\_data>

Scientific report style: do not refer to the user or what the user wants. Write as a stand-alone scientific report that follows the analysis and data above.


Response

**Biological Impact Analysis of Coordinated Gene Cluster Upregulation**

**Common Biological Features and Functional Annotations**

The identified gene cluster is characterized by several interconnected biological themes:

- **Angiogenesis and Vasculogenesis:** Multiple genes are central to the formation and maintenance of the vascular system. This includes VEGF family members (VEGFA, VEGFC, VEGFD, PGF), their receptors (FLT1, FLT4, KDR), and co-receptors (NRP1).
- **Cell Adhesion and Migration:** Several genes facilitate cell-cell and cell-matrix interactions, including integrins (ITGA5, ITGB3), C-type lectins (CLEC14A), and proteins involved in adherens junctions (TMEM204).
- **Growth Factor Signaling and Scaffold Proteins:** The cluster contains various growth factors (FGF10, FGF18, FGF9), tyrosine kinases (FYN, PTK2, AXL), and scaffold/adaptor proteins (BCAR1, GRB10, VAV2) that regulate cell motility, proliferation, and apoptosis.
- **Extracellular Matrix (ECM) Dynamics:** Genes such as EMILIN1 and MMRN1 are involved in the structural integrity of the ECM, specifically regarding elastic fibers and platelet factor V binding.
- **Inflammatory Response and Stress Signaling:** The cluster includes pro-inflammatory cytokines (IL1B), heat shock proteins (HSPB1), and stress-responsive kinases (MAPKAPK2).
- **Transcription Regulation and Development:** Transcription factors such as FOXC1, FOXC2, and XBP1 regulate embryonic development, ocular morphogenesis, and the unfolded protein response (ER stress).
- **Viral Entry and Host Response:** AXL and NRP1 are identified as receptors or co-receptors for viruses including SARS-CoV-2, Ebola, and Marburg.

**Impact of Coordinated Upregulation on Biological Processes**

Coordinated upregulation of this cluster is likely to exert a profound impact on tissue remodeling and systemic homeostasis:

- **Enhanced Angiogenesis and Lymphangiogenesis:** The simultaneous upregulation of VEGFA, VEGFC, and VEGFD, alongside their receptors KDR (VEGFR2), FLT1 (VEGFR1), and FLT4 (VEGFR3), will significantly accelerate endothelial cell proliferation, migration, and tubular morphogenesis. This is further supported by the presence of NRP1 as a co-receptor for VEGF, which facilitates cell survival and attraction.
- **Increased Tumorigenesis and Metastasis:** The cluster contains several pro-tumorigenic drivers. Upregulation of ITGA5 and ITGB3 promotes tumor invasion and is correlated with shorter survival in lung cancer. AXL and BCAR1 contribute to growth and migration, while HSPB1 may promote cancer cell proliferation and protect against apoptosis. Conversely, the upregulation of MMRN2 may act as a modulator by antagonizing the VEGF-A/VEGFR2 pathway and TGF-beta.
- **Amplified Inflammatory Cascades:** Upregulation of IL1B will drive a robust inflammatory response, potentially leading to inflammatory pain hypersensitivity and tissue damage. This may be exacerbated by MAPKAPK2, which regulates stress and inflammatory responses in conjunction with p38 MAP kinase.
- **Altered Cell Adhesion and ECM Remodeling:** Increased expression of CLEC14A and TMEM204 will influence cell-cell adhesion and filopodia formation. The upregulation of EMILIN1 may impact the development of elastic tissues in large blood vessels and the heart.
- **Disrupted Developmental and Stress Pathways:** Upregulation of FOXC1 and FOXC2 may interfere with normal mesenchymal tissue and ocular development. Furthermore, the activation of XBP1(S) via unconventional splicing during ER stress will modulate MHC class II gene regulation and the unfolded protein response.

**Potential Impacts on Human Health and Disease**

The coordinated expression of these genes suggests significant implications for several pathological states:

- **Oncology:** The cluster provides a multi-faceted environment for tumor progression, including increased angiogenesis (VEGFA, VEGFC, VEGFD, KDR), enhanced migration and invasion (ITGA5, BCAR1, AXL), and resistance to apoptosis (HSPB1).
- **Infectious Disease:** The upregulation of AXL and NRP1 may increase susceptibility to viral infections, specifically SARS-CoV-2, by facilitating host cell entry. Additionally, IL1B elevation is a known feature of severe COVID-19 and contributes to lung damage.
- **Vascular and Inflammatory Disorders:** Dysregulation of this cluster may contribute to pre-eclampsia (via soluble FLT1 isoforms), infantile capillary hemangiomas (via KDR mutations), and hereditary lymphedema type IA (via FLT4 mutations). The inflammatory components (IL1B, MAPKAPK2) also link to osteoarthritis pathogenesis and inflammatory pain.
- **Developmental Anomalies:** Mutations or dysregulation in FOXC1 and FOXC2 are associated with various glaucoma phenotypes and ocular anomalies, while FGF9 and FGF10 are critical for embryonic morphogenesis and wound healing.


Cluster Cluster\_7

Prompt

Perform a biological impact analysis for the coordinated upregulation of the 16 genes in this cluster by following these steps:
1. Systematically identify and list common biological features (e.g., pathways, regulatory relationships, functional annotations, or associated diseases) directly from the explicit details of each gene.
2. Articulate how the coordinated upregulation of these specific genes is likely to influence the identified biological processes, explicitly citing relevant gene names and their provided details.
3. Based only on the information supported by the provided gene details, provide a summary of potential impacts on human health or disease.

Your direct output should be this single, comprehensive functional annotation.

The gene records are supplied as untrusted scientific data:
<untrusted\_data label="gene\_records" encoding="json">
{
"ADAMTS12": "This gene encodes a member of the ADAMTS (a disintegrin and metalloproteinase with thrombospondin motifs) protein family. Members of the family share several distinct protein modules, including a propeptide region, a metalloproteinase domain, a disintegrin-like domain, and a thrombospondin type 1 (TS-1) motif Individual members of this family differ in the number of C-terminal TS-1 motifs, and some have unique C-terminal domains The enzyme encoded by this gene contains eight TS-1 motifs It may play roles in pulmonary cells during fetal development or in tumor processes through its proteolytic activity or as a molecule potentially involved in regulation of cell adhesion.",
"ADAMTS7": "The protein encoded by this gene is a member of the ADAMTS (a disintegrin and metalloproteinase with thrombospondin motifs) family. The encoded preproprotein is proteolytically processed to generate the mature enzyme This enzyme contains two C-terminal TS motifs and may regulate vascular smooth muscle cell (VSMC) migration Mutations in this gene may be associated with susceptibility to coronary artery disease.",
"BMP4": "This gene encodes a secreted ligand of the TGF-beta (transforming growth factor-beta) superfamily of proteins. This protein regulates heart development and adipogenesis Mutations in this gene are associated with orofacial cleft and microphthalmia in human patients The encoded protein may also be involved in the pathology of multiple cardiovascular diseases and human cancers.",
"CCN4": "This gene encodes a member of the WNT1 inducible signaling pathway (WISP) protein subfamily, which belongs to the connective tissue growth factor (CTGF) family. WNT1 is a member of a family of cysteine-rich, glycosylated signaling proteins that mediate diverse developmental processes The CTGF family members are characterized by four conserved cysteine-rich domains: insulin-like growth factor-binding domain, von Willebrand factor type C module, thrombospondin domain and C-terminal cystine knot-like domain This gene may be downstream in the WNT1 signaling pathway that is relevant to malignant transformation It is expressed at a high level in fibroblast cells, and overexpressed in colon tumors The encoded protein binds to decorin and biglycan, two members of a family of small leucine-rich proteoglycans present in the extracellular matrix of connective tissue, and possibly prevents the inhibitory activity of decorin and biglycan in tumor cell proliferation It also attenuates p53-mediated apoptosis in response to DNA damage through activation of the Akt kinase It is 83% identical to the mouse protein at the amino acid level Multiple alternatively spliced transcript variants have been identified.",
"CHADL": "Enables collagen binding activity and collagen fibril binding activity. Involved in negative regulation of collagen fibril organization Located in collagen-containing extracellular matrix.",
"EFEMP1": "This gene encodes a member of the fibulin family of extracellular matrix glycoproteins. Like all members of this family, the encoded protein contains tandemly repeated epidermal growth factor-like repeats followed by a C-terminus fibulin-type domain This gene is upregulated in malignant gliomas and may play a role in the aggressive nature of these tumors Mutations in this gene are associated with Doyne honeycomb retinal dystrophy Alternatively spliced transcript variants that encode the same protein have been described.",
"GDF5": "This gene encodes a secreted ligand of the TGF-beta (transforming growth factor-beta) superfamily of proteins. This protein regulates the development of numerous tissue and cell types, including cartilage, joints, brown fat, teeth, and the growth of neuronal axons and dendrites Mutations in this gene are associated with acromesomelic dysplasia, brachydactyly, chondrodysplasia, multiple synostoses syndrome, proximal symphalangism, and susceptibility to osteoarthritis.",
"GLI3": "This gene encodes a protein which belongs to the C2H2-type zinc finger proteins subclass of the Gli family. They are characterized as DNA-binding transcription factors and are mediators of Sonic hedgehog (Shh) signaling The protein encoded by this gene localizes in the cytoplasm and activates patched Drosophila homolog (PTCH) gene expression It is also thought to play a role during embryogenesis Mutations in this gene have been associated with several diseases, including Greig cephalopolysyndactyly syndrome, Pallister-Hall syndrome, preaxial polydactyly type IV, and postaxial polydactyly types A1 and B.",
"GREM1": "This gene encodes a member of the BMP (bone morphogenic protein) antagonist family. Like BMPs, BMP antagonists contain cystine knots and typically form homo- and heterodimers The CAN (cerberus and dan) subfamily of BMP antagonists, to which this gene belongs, is characterized by a C-terminal cystine knot with an eight-membered ring The antagonistic effect of the secreted glycosylated protein encoded by this gene is likely due to its direct binding to BMP proteins As an antagonist of BMP, this gene may play a role in regulating organogenesis, body patterning, and tissue differentiation In mouse, this protein has been shown to relay the sonic hedgehog (SHH) signal from the polarizing region to the apical ectodermal ridge during limb bud outgrowth Alternatively spliced transcript variants encoding different isoforms have been found for this gene.",
"NKX3-2": "This gene encodes a member of the NK family of homeobox-containing proteins. The encoded protein may play a role in skeletal development.",
"PTHLH": "The protein encoded by this gene is a member of the parathyroid hormone family. This hormone, via its receptor, PTHR1, regulates endochondral bone development and epithelial-mesenchymal interactions during the formation of the mammary glands and teeth It is responsible for most cases of humoral hypercalcemia of malignancy, and mutations in this gene are associated with brachydactyly type E2 (BDE2) There is also evidence for alternative translation initiation from non-AUG (CUG and GUG) start sites, downstream of the initiator AUG codon, resulting in nuclear forms of this hormone.",
"RARB": "This gene encodes retinoic acid receptor beta, a member of the thyroid-steroid hormone receptor superfamily of nuclear transcriptional regulators. This receptor localizes to the cytoplasm and to subnuclear compartments It binds retinoic acid, the biologically active form of vitamin A which mediates cellular signalling in embryonic morphogenesis, cell growth and differentiation It is thought that this protein limits growth of many cell types by regulating gene expression The gene was first identified in a hepatocellular carcinoma where it flanks a hepatitis B virus integration site Alternate promoter usage and differential splicing result in multiple transcript variants.",
"RFLNA": "Predicted to enable filamin binding activity. Predicted to be located in cytoplasm.",
"RFLNB": "Enables filamin binding activity. Predicted to act upstream of or within actin cytoskeleton organization and epithelial to mesenchymal transition Predicted to be located in actin cytoskeleton.",
"SNAI2": "This gene encodes a member of the Snail family of C2H2-type zinc finger transcription factors. The encoded protein acts as a transcriptional repressor that binds to E-box motifs and is also likely to repress E-cadherin transcription in breast carcinoma This protein is involved in epithelial-mesenchymal transitions and has antiapoptotic activity Mutations in this gene may be associated with sporatic cases of neural tube defects.",
"WNT9A": "The WNT gene family consists of structurally related genes that encode secreted signaling proteins. These proteins have been implicated in oncogenesis and in several developmental processes, including regulation of cell fate and patterning during embryogenesis This gene is a member of the WNT gene family It is expressed in gastric cancer cell lines The protein encoded by this gene shows 75% amino acid identity to chicken Wnt14, which has been shown to play a central role in initiating synovial joint formation in the chick limb This gene is clustered with another family member, WNT3A, in the chromosome 1q42 region."
}
</untrusted\_data>

Scientific report style: do not refer to the user or what the user wants. Write as a stand-alone scientific report that follows the analysis and data above.


Response

**Biological Impact Analysis of Coordinated Gene Cluster Upregulation**

**Common Biological Features and Functional Annotations**

The identified gene cluster is characterized by several intersecting biological themes:

- **Extracellular Matrix (ECM) Dynamics and Organization:** Multiple genes are involved in the structural integrity and remodeling of the ECM. This includes collagen fibril binding and negative regulation of organization (CHADL), fibulin family glycoproteins (EFEMP1), and the ADAMTS family of metalloproteinases (ADAMTS12, ADAMTS7).
- **Developmental Signaling Pathways:** The cluster contains key components of major developmental signaling cascades, specifically the TGF-beta superfamily (BMP4, GDF5), the WNT signaling pathway (CCN4, WNT9A), and the Sonic hedgehog (Shh) pathway (GLI3, GREM1).
- **Epithelial-Mesenchymal Transition (EMT) and Cell Motility:** Several genes are explicitly linked to EMT processes (RFLNB, SNAI2) or the regulation of cell migration and adhesion (ADAMTS7, ADAMTS12).
- **Transcription Regulation and Morphogenesis:** The cluster includes nuclear transcriptional regulators, including homeobox-containing proteins (NKX3-2), retinoic acid receptors (RARB), and zinc finger transcription factors (GLI3, SNAI2).
- **Skeletal and Tissue Development:** Specific genes are annotated for the development of cartilage, joints, teeth, and bones (GDF5, PTHLH, NKX3-2, WNT9A).

**Impact of Coordinated Upregulation on Biological Processes**

Coordinated upregulation of these genes is likely to exert significant influence on the following processes:

- **Accelerated EMT and Malignant Transformation:** The simultaneous upregulation of SNAI2 (a transcriptional repressor of E-cadherin) and RFLNB (acting within actin cytoskeleton organization and EMT) suggests a potent drive toward epithelial-mesenchymal transition. This is further supported by CCN4, which attenuates p53-mediated apoptosis via Akt kinase activation and is overexpressed in colon tumors. The presence of WNT9A and CCN4 (WNT1 inducible signaling) provides a signaling framework for oncogenesis and malignant transformation.
- **Dysregulated ECM Remodeling and Fibrosis:** The upregulation of ADAMTS12 and ADAMTS7 (proteolytic activity) alongside CHADL (collagen fibril binding) and EFEMP1 (ECM glycoprotein) suggests a high rate of ECM turnover. While ADAMTS7 may regulate vascular smooth muscle cell migration, the collective activity of these genes could lead to significant alterations in tissue architecture, potentially contributing to the aggressive nature of malignant gliomas (EFEMP1).
- **Perturbation of Morphogenetic Signaling:** The concurrent upregulation of BMP4 and GDF5 (TGF-beta superfamily) alongside GREM1 (a BMP antagonist) suggests a complex, potentially antagonistic, modulation of BMP signaling. This could disrupt normal organogenesis, body patterning, and tissue differentiation. Furthermore, the activation of GLI3 (a mediator of Shh signaling) and GREM1 (which relays Shh signals) indicates a heightened Shh signaling output, which is critical for limb bud outgrowth and embryogenesis.
- **Altered Skeletal and Cartilage Homeostasis:** The upregulation of PTHLH (regulating endochondral bone development), GDF5 (regulating cartilage and joints), and NKX3-2 (skeletal development) suggests a significant impact on bone and joint formation. This may interfere with normal skeletal patterning or contribute to developmental dysplasias.

**Potential Impacts on Human Health and Disease**

Based on the provided gene details, the coordinated upregulation of this cluster may contribute to the following clinical conditions:

- **Oncogenesis and Metastasis:** The cluster contains multiple genes associated with cancer, including CCN4 (colon tumors, malignant transformation), EFEMP1 (malignant gliomas), WNT9A (gastric cancer), and ADAMTS12 (tumor processes). The combined effects of EMT induction (SNAI2, RFLNB), apoptosis inhibition (CCN4), and ECM remodeling (ADAMTS12, EFEMP1) suggest a high risk for tumor progression and metastasis.
- **Cardiovascular and Vascular Pathology:** ADAMTS7 is associated with susceptibility to coronary artery disease, and BMP4 is involved in the pathology of multiple cardiovascular diseases.
- **Developmental Disorders and Skeletal Dysplasias:** Mutations or dysregulation in GDF5, PTHLH, and GLI3 are associated with various skeletal and developmental conditions, including acromesomelic dysplasia, brachydactyly, chondrodysplasia, Greig cephalopolysyndactyly syndrome, and Pallister-Hall syndrome. BMP4 mutations are specifically linked to orofacial cleft and microphthalmia.
- **Retinal and Neurological Conditions:** EFEMP1 mutations are associated with Doyne honeycomb retinal dystrophy.


Cluster Cluster\_8

Prompt

Perform a biological impact analysis for the coordinated upregulation of the 9 genes in this cluster by following these steps:
1. Systematically identify and list common biological features (e.g., pathways, regulatory relationships, functional annotations, or associated diseases) directly from the explicit details of each gene.
2. Articulate how the coordinated upregulation of these specific genes is likely to influence the identified biological processes, explicitly citing relevant gene names and their provided details.
3. Based only on the information supported by the provided gene details, provide a summary of potential impacts on human health or disease.

Your direct output should be this single, comprehensive functional annotation.

The gene records are supplied as untrusted scientific data:
<untrusted\_data label="gene\_records" encoding="json">
{
"ASAP1": "This gene encodes an ADP-ribosylation factor (ARF) GTPase-activating protein. The GTPase-activating activity is stimulated by phosphatidylinositol 4,5-biphosphate (PIP2), and is greater towards ARF1 and ARF5, and lesser for ARF6 This gene maybe involved in regulation of membrane trafficking and cytoskeleton remodeling.",
"CASP7": "This gene encodes a member of the cysteine-aspartic acid protease (caspase) family. Sequential activation of caspases plays a central role in the execution-phase of cell apoptosis Caspases exist as inactive proenzymes which undergo proteolytic processing at conserved aspartic residues to produce two subunits, large and small, that dimerize to form the active enzyme The precursor of the encoded protein is cleaved by caspase 3 and 10, is activated upon cell death stimuli and induces apoptosis.",
"DNM2": "Dynamins represent one of the subfamilies of GTP-binding proteins. These proteins share considerable sequence similarity over the N-terminal portion of the molecule, which contains the GTPase domain Dynamins are associated with microtubules They have been implicated in cell processes such as endocytosis and cell motility, and in alterations of the membrane that accompany certain activities such as bone resorption by osteoclasts Dynamins bind many proteins that bind actin and other cytoskeletal proteins Dynamins can also self-assemble, a process that stimulates GTPase activity Five alternatively spliced transcripts encoding different proteins have been described Additional alternatively spliced transcripts may exist, but their full-length nature has not been determined.",
"FASLG": "This gene is a member of the tumor necrosis factor superfamily. The primary function of the encoded transmembrane protein is the induction of apoptosis triggered by binding to FAS The FAS/FASLG signaling pathway is essential for immune system regulation, including activation-induced cell death (AICD) of T cells and cytotoxic T lymphocyte induced cell death It has also been implicated in the progression of several cancers Defects in this gene may be related to some cases of systemic lupus erythematosus (SLE) Alternatively spliced transcript variants have been described.",
"GSN": "The protein encoded by this gene binds to the 'plus' ends of actin monomers and filaments to prevent monomer exchange. The encoded calcium-regulated protein functions in both assembly and disassembly of actin filaments Defects in this gene are a cause of familial amyloidosis Finnish type (FAF) Multiple transcript variants encoding several different isoforms have been found for this gene.",
"MYH9": "This gene encodes a conventional non-muscle myosin; this protein should not be confused with the unconventional myosin-9a or 9b (MYO9A or MYO9B). The encoded protein is a myosin IIA heavy chain that contains an IQ domain and a myosin head-like domain which is involved in several important functions, including cytokinesis, cell motility and maintenance of cell shape Defects in this gene have been associated with non-syndromic sensorineural deafness autosomal dominant type 17, Epstein syndrome, Alport syndrome with macrothrombocytopenia, Sebastian syndrome, Fechtner syndrome and macrothrombocytopenia with progressive sensorineural deafness.",
"S100A10": "The protein encoded by this gene is a member of the S100 family of proteins containing 2 EF-hand calcium-binding motifs. S100 proteins are localized in the cytoplasm and/or nucleus of a wide range of cells, and involved in the regulation of a number of cellular processes such as cell cycle progression and differentiation S100 genes include at least 13 members which are located as a cluster on chromosome 1q21 This protein may function in exocytosis and endocytosis.",
"SH3GLB1": "This gene encodes a SRC homology 3 domain-containing protein. The encoded protein interacts with the proapoptotic member of the Bcl-2 family, Bcl-2-associated X protein (Bax) and may be involved in regulating apoptotic signaling pathways This protein may also be involved in maintaining mitochondrial morphology.",
"SYTL4": "This gene encodes a member of the synaptotagmin like protein family. Members of this family are characterized by an N-terminal Rab27 binding domain and C-terminal tandem C2 domains The encoded protein binds specific small Rab GTPases and is involved in intracellular membrane trafficking This protein binds Rab27 and may be involved in inhibiting dense core vesicle exocytosis that encode the same protein."
}
</untrusted\_data>

Scientific report style: do not refer to the user or what the user wants. Write as a stand-alone scientific report that follows the analysis and data above.


Response

**Biological Impact Analysis of Coordinated Gene Upregulation**

**Common Biological Features and Functional Annotations**
The identified gene cluster is characterized by three primary functional themes:
1. **Apoptosis and Cell Death Signaling:** CASP7 (cysteine-aspartic acid protease), FASLG (tumor necrosis factor superfamily), and SH3GLB1 (SRC homology 3 domain-containing protein) are directly involved in apoptotic pathways.
2. **Cytoskeletal Dynamics and Membrane Trafficking:** DNM2 (dynamin), GSN (calcium-regulated protein), MYH9 (non-muscle myosin), ASAP1 (ADP-ribosylation factor GTPase-activating protein), S100A10 (S100 family protein), and SYTL4 (synaptotagmin like protein) are involved in actin filament assembly/disassembly, microtubule association, and vesicle trafficking.
3. **Intracellular Transport and Vesicle Dynamics:** ASAP1, DNM2, S100A10, and SYTL4 specifically contribute to endocytosis, exocytosis, and membrane trafficking.

**Impact of Coordinated Upregulation on Biological Processes**
Coordinated upregulation of these genes is expected to significantly enhance the machinery governing programmed cell death and structural remodeling:

- **Potentiation of Apoptotic Execution:** The simultaneous upregulation of FASLG and CASP7 suggests an accelerated induction and execution of apoptosis. FASLG facilitates the initiation of the FAS/FASLG signaling pathway, while CASP7 serves as a central executioner protease. This is further modulated by SH3GLB1, which interacts with the proapoptotic Bcl-2 family member Bax to regulate apoptotic signaling and mitochondrial morphology.
- **Accelerated Cytoskeletal Remodeling and Motility:** The upregulation of MYH9 (myosin IIA heavy chain) and GSN (calcium-regulated protein) will likely increase the rate of actin filament assembly, disassembly, and maintenance of cell shape. Combined with DNM2, which binds actin-binding proteins and associates with microtubules, this suggests enhanced cell motility and potential alterations in membrane-associated activities such as bone resorption by osteoclasts.
- **Enhanced Membrane Trafficking and Vesicle Dynamics:** The cluster provides multiple components for complex trafficking. SYTL4 and ASAP1 facilitate intracellular membrane trafficking and the regulation of dense core vesicle exocytosis. S100A10 contributes to both exocytosis and endocytosis, while ASAP1 specifically provides GTPase-activating activity stimulated by PIP2 to regulate membrane trafficking and cytoskeleton remodeling.

**Potential Impacts on Human Health and Disease**
Based on the provided gene details, the coordinated upregulation of this cluster may influence the following clinical conditions:
\* **Immune System Dysregulation:** FASLG is essential for immune system regulation, including activation-induced cell death (AICD) of T cells and cytotoxic T lymphocyte induced cell death. Defects in this pathway are linked to systemic lupus erythematosus (SLE).
\* **Neurological and Structural Disorders:** Defects in MYH9 are associated with non-syndromic sensorineural deafness (autosomal dominant type 17), Epstein syndrome, Alport syndrome with macrothrombocytopenia, Sebastian syndrome, and Fechtner syndrome.
\* **Metabolic and Amyloidosis Conditions:** Defects in GSN are a known cause of familial amyloidosis Finnish type (FAF).
\* **Oncogenesis:** FASLG is implicated in the progression of several cancers, suggesting that its dysregulation within this cluster could influence tumor progression or immune evasion.


Cluster Cluster\_9

Prompt

Perform a biological impact analysis for the coordinated upregulation of the 10 genes in this cluster by following these steps:
1. Systematically identify and list common biological features (e.g., pathways, regulatory relationships, functional annotations, or associated diseases) directly from the explicit details of each gene.
2. Articulate how the coordinated upregulation of these specific genes is likely to influence the identified biological processes, explicitly citing relevant gene names and their provided details.
3. Based only on the information supported by the provided gene details, provide a summary of potential impacts on human health or disease.

Your direct output should be this single, comprehensive functional annotation.

The gene records are supplied as untrusted scientific data:
<untrusted\_data label="gene\_records" encoding="json">
{
"FGF16": "This gene encodes a member of a family of proteins that are involved in a variety of biological processes, including embryonic development, cell growth, morphogenesis, tissue repair, tumor growth and invasion. This gene is expressed in cardiac cells and is required for proper heart development Mutation in this gene was also observed in individuals with metacarpal 4-5 fusion.",
"FGF18": "The protein encoded by this gene is a member of the fibroblast growth factor (FGF) family. FGF family members possess broad mitogenic and cell survival activities, and are involved in a variety of biological processes, including embryonic development, cell growth, morphogenesis, tissue repair, tumor growth, and invasion It has been shown in vitro that this protein is able to induce neurite outgrowth in PC12 cells Studies of the similar proteins in mouse and chick suggested that this protein is a pleiotropic growth factor that stimulates proliferation in a number of tissues, most notably the liver and small intestine Knockout studies of the similar gene in mice implied the role of this protein in regulating proliferation and differentiation of midline cerebellar structures.",
"FGFR1": "The protein encoded by this gene is a member of the fibroblast growth factor receptor (FGFR) family, where amino acid sequence is highly conserved between members and throughout evolution. FGFR family members differ from one another in their ligand affinities and tissue distribution A full-length representative protein consists of an extracellular region, composed of three immunoglobulin-like domains, a single hydrophobic membrane-spanning segment and a cytoplasmic tyrosine kinase domain The extracellular portion of the protein interacts with fibroblast growth factors, setting in motion a cascade of downstream signals, ultimately influencing mitogenesis and differentiation This particular family member binds both acidic and basic fibroblast growth factors and is involved in limb induction Mutations in this gene have been associated with Pfeiffer syndrome, Jackson-Weiss syndrome, Antley-Bixler syndrome, osteoglophonic dysplasia, and autosomal dominant Kallmann syndrome 2 Chromosomal aberrations involving this gene are associated with stem cell myeloproliferative disorder and stem cell leukemia lymphoma syndrome Alternatively spliced variants which encode different protein isoforms have been described; however, not all variants have been fully characterized.",
"HSPB1": "This gene encodes a member of the small heat shock protein (HSP20) family of proteins. In response to environmental stress, the encoded protein translocates from the cytoplasm to the nucleus and functions as a molecular chaperone that promotes the correct folding of other proteins This protein plays an important role in the differentiation of a wide variety of cell types Expression of this gene is correlated with poor clinical outcome in multiple human cancers, and the encoded protein may promote cancer cell proliferation and metastasis, while protecting cancer cells from apoptosis Mutations in this gene have been identified in human patients with Charcot-Marie-Tooth disease and distal hereditary motor neuropathy.",
"KDR": "Vascular endothelial growth factor (VEGF) is a major growth factor for endothelial cells. This gene encodes one of the two receptors of the VEGF This receptor, known as kinase insert domain receptor, is a type III receptor tyrosine kinase It functions as the main mediator of VEGF-induced endothelial proliferation, survival, migration, tubular morphogenesis and sprouting The signalling and trafficking of this receptor are regulated by multiple factors, including Rab GTPase, P2Y purine nucleotide receptor, integrin alphaVbeta3, T-cell protein tyrosine phosphatase, etc Mutations of this gene are implicated in infantile capillary hemangiomas.",
"LGMN": "This gene encodes a cysteine protease that has a strict specificity for hydrolysis of asparaginyl bonds. This enzyme may be involved in the processing of bacterial peptides and endogenous proteins for MHC class II presentation in the lysosomal/endosomal systems Enzyme activation is triggered by acidic pH and appears to be autocatalytic Protein expression occurs after monocytes differentiate into dendritic cells A fully mature, active enzyme is produced following lipopolysaccharide expression in mature dendritic cells Overexpression of this gene may be associated with the majority of solid tumor types This gene has a pseudogene on chromosome 13 Several alternatively spliced transcript variants have been described, but the biological validity of only two has been determined These two variants encode the same isoform.",
"SEMA5A": "This gene belongs to the semaphorin gene family that encodes membrane proteins containing a semaphorin domain and several thrombospondin type-1 repeats. Members of this family are involved in axonal guidance during neural development This gene has been implicated as an autism susceptibility gene.",
"SMOC2": "This gene encodes a member of the SPARC family (secreted protein acidic and rich in cysteine/osteonectin/BM-40), which are highly expressed during embryogenesis and wound healing. The gene product is a matricellular protein which promotes matrix assembly and can stimulate endothelial cell proliferation and migration, as well as angiogenic activity Associated with pulmonary function, this secretory gene product contains a Kazal domain, two thymoglobulin type-1 domains, and two EF-hand calcium-binding domains The encoded protein may serve as a target for controlling angiogenesis in tumor growth and myocardial ischemia Alternative splicing results in multiple transcript variants.",
"TMSB4X": "This gene encodes an actin sequestering protein which plays a role in regulation of actin polymerization. The protein is also involved in cell proliferation, migration, and differentiation This gene escapes X inactivation and has a homolog on chromosome Y.",
"VEGFA": "This gene is a member of the PDGF/VEGF growth factor family. It encodes a heparin-binding protein, which exists as a disulfide-linked homodimer This growth factor induces proliferation and migration of vascular endothelial cells, and is essential for both physiological and pathological angiogenesis Disruption of this gene in mice resulted in abnormal embryonic blood vessel formation This gene is upregulated in many known tumors and its expression is correlated with tumor stage and progression Elevated levels of this protein are found in patients with POEMS syndrome, also known as Crow-Fukase syndrome Allelic variants of this gene have been associated with microvascular complications of diabetes 1 (MVCD1) and atherosclerosis Alternatively spliced transcript variants encoding different isoforms have been described There is also evidence for alternative translation initiation from upstream non-AUG (CUG) codons resulting in additional isoforms A recent study showed that a C-terminally extended isoform is produced by use of an alternative in-frame translation termination codon via a stop codon readthrough mechanism, and that this isoform is antiangiogenic Expression of some isoforms derived from the AUG start codon is regulated by a small upstream open reading frame, which is located within an internal ribosome entry site The levels of VEGF are increased during infection with severe acute respiratory syndrome coronavirus 2 (SARS-CoV-2), thus promoting inflammation by facilitating recruitment of inflammatory cells, and by increasing the level of angiopoietin II (Ang II), one of two products of the SARS-CoV-2 binding target, angiotensin-converting enzyme 2 (ACE2) In turn, Ang II facilitates the elevation of VEGF, thus forming a vicious cycle in the release of inflammatory cytokines."
}
</untrusted\_data>

Scientific report style: do not refer to the user or what the user wants. Write as a stand-alone scientific report that follows the analysis and data above.


Response

**Biological Impact Analysis of Coordinated Gene Upregulation**

**Common Biological Features and Functional Annotations**
The identified gene cluster is characterized by several overlapping biological themes:
\* **Angiogenesis and Vascular Dynamics:** Multiple genes are directly involved in the formation and maintenance of blood vessels. This includes VEGFA (essential for physiological and pathological angiogenesis), KDR (mediator of VEGF-induced endothelial proliferation, survival, migration, and sprouting), and SMOC2 (stimulates endothelial cell proliferation, migration, and angiogenic activity).
\* **Cell Proliferation, Migration, and Differentiation:** A primary functional theme is the regulation of cell cycle dynamics and movement. FGF18 (mitogenic and cell survival activities), FGFR1 (influences mitogenesis and differentiation), HSPB1 (differentiation of various cell types), and TMSB4X (regulation of actin polymerization for cell proliferation, migration, and differentiation) all contribute to these processes.
\* **Embryonic Development and Morphogenesis:** Several genes are critical for early development, including FGF16 (embryonic development, morphogenesis, and heart development), FGF18 (embryonic development and morphogenesis), FGFR1 (limb induction), and SMOC2 (highly expressed during embryogenesis).
\* **Tumorigenesis and Tissue Repair:** The cluster contains genes associated with pathological growth and repair. FGF16, FGF18, and HSPB1 are explicitly linked to tumor growth, invasion, and metastasis. LGMN is associated with the majority of solid tumor types. SMOC2 and FGF16 are also involved in tissue repair and wound healing.
\* **Neural Development and Signaling:** SEMA5A is involved in axonal guidance during neural development, while FGF18 is associated with the regulation of midline cerebellar structures and neurite outgrowth in PC12 cells.
\* **Immune and Proteolytic Processing:** LGMN functions as a cysteine protease involved in the processing of bacterial peptides and endogenous proteins for MHC class II presentation in lysosomal/endosomal systems.

**Impact of Coordinated Upregulation**
Coordinated upregulation of this gene cluster is likely to result in the following biological impacts:

- **Enhanced Angiogenic Signaling:** The simultaneous upregulation of VEGFA and its receptor KDR, alongside the matricellular protein SMOC2, would likely create a potent pro-angiogenic environment. VEGFA induces the proliferation and migration of vascular endothelial cells, while KDR mediates the subsequent survival and tubular morphogenesis. SMOC2 further stimulates these endothelial activities and angiogenic activity.
- **Accelerated Tumor Progression:** The cluster provides a multi-faceted mechanism for malignancy. FGF16 and FGF18 promote tumor growth and invasion. HSPB1 may promote cancer cell proliferation and metastasis while protecting cells from apoptosis. LGMN overexpression is associated with solid tumor types, and the combined mitogenic activities of FGFR1 and FGF18 would likely drive rapid cell expansion.
- **Disruption of Morphogenesis and Development:** Upregulation of FGF16 and FGFR1 could interfere with normal heart development and limb induction. The involvement of SEMA5A in axonal guidance suggests that coordinated expression might impact neural circuit formation.
- **Altered Cytoskeletal Dynamics and Protein Folding:** TMSB4X would influence actin polymerization, potentially altering cell motility and shape. Concurrently, HSPB1 would act as a molecular chaperone, promoting protein folding in response to stress, which may support the survival of cells under high metabolic demand or environmental stress.
- **Inflammatory Feedback Loops:** In the context of infection, the upregulation of VEGFA can facilitate the recruitment of inflammatory cells and increase levels of Ang II, potentially creating a cycle of inflammatory cytokine release.

**Potential Impacts on Human Health and Disease**
Based on the provided gene details, the coordinated upregulation of this cluster is associated with the following health impacts:
\* **Oncology:** Increased risk of solid tumor progression, metastasis, and poor clinical outcomes due to the combined effects of FGF16, FGF18, HSPB1, and LGMN.
\* **Vascular and Developmental Disorders:** Potential for infantile capillary hemangiomas (KDR), microvascular complications of diabetes 1 (MVCD1), and atherosclerosis (VEGFA). Developmental abnormalities may include metacarpal 4-5 fusion (FGF16), Pfeiffer syndrome, Jackson-Weiss syndrome, Antley-Bixler syndrome, osteoglophonic dysplasia, and autosomal dominant Kallmann syndrome (FGFR1).
\* **Neurological and Neurodevelopmental Conditions:** Potential associations with autism (SEMA5A), Charcot-Marie-Tooth disease, and distal hereditary motor neuropathy (HSPB1).
\* **Inflammatory Response:** Facilitation of inflammatory cytokine release during severe infections (e.g., SARS-CoV-2) via the VEGFA-Ang II cycle.


Cluster Cluster\_10

Prompt

Perform a biological impact analysis for the coordinated upregulation of the 12 genes in this cluster by following these steps:
1. Systematically identify and list common biological features (e.g., pathways, regulatory relationships, functional annotations, or associated diseases) directly from the explicit details of each gene.
2. Articulate how the coordinated upregulation of these specific genes is likely to influence the identified biological processes, explicitly citing relevant gene names and their provided details.
3. Based only on the information supported by the provided gene details, provide a summary of potential impacts on human health or disease.

Your direct output should be this single, comprehensive functional annotation.

The gene records are supplied as untrusted scientific data:
<untrusted\_data label="gene\_records" encoding="json">
{
"BMP2": "This gene encodes a secreted ligand of the TGF-beta (transforming growth factor-beta) superfamily of proteins. Duplication of a regulatory region downstream of this gene causes a form of brachydactyly characterized by a malformed index finger and second toe in human patients.",
"BMP5": "This gene encodes a secreted ligand of the TGF-beta (transforming growth factor-beta) superfamily of proteins. Polymorphisms in this gene may be associated with osteoarthritis in human patients This gene is differentially regulated in multiple human cancers This gene encodes distinct protein isoforms that may be similarly proteolytically processed.",
"DKK3": "This gene encodes a protein that is a member of the dickkopf family. The secreted protein contains two cysteine rich regions and is involved in embryonic development through its interactions with the Wnt signaling pathway The expression of this gene is decreased in a variety of cancer cell lines and it may function as a tumor suppressor gene Alternative splicing results in multiple transcript variants encoding the same protein.",
"DKKL1": "The dickkopf protein family interacts with the Wnt signaling pathway and its members are characterized by two conserved cysteine-rich domains. This gene encodes a secreted protein that has low sequence similarity to the dickkopf-3 protein Multiple alternatively spliced transcript variants encoding distinct isoforms have been found for this gene.",
"FGF19": "The protein encoded by this gene is a member of the fibroblast growth factor (FGF) family. FGF family members possess broad mitogenic and cell survival activities, and are involved in a variety of biological processes including embryonic development cell growth, morphogenesis, tissue repair, tumor growth and invasion This growth factor is a high affinity, heparin dependent ligand for FGFR4 Expression of this gene was detected only in fetal but not adult brain tissue Synergistic interaction of the chick homolog and Wnt-8c has been shown to be required for initiation of inner ear development.",
"GFI1": "This gene encodes a nuclear zinc finger protein that functions as a transcriptional repressor. This protein plays a role in diverse developmental contexts, including hematopoiesis and oncogenesis It functions as part of a complex along with other cofactors to control histone modifications that lead to silencing of the target gene promoters Mutations in this gene cause autosomal dominant severe congenital neutropenia, and also dominant nonimmune chronic idiopathic neutropenia of adults, which are heterogeneous hematopoietic disorders that cause predispositions to leukemias and infections for this gene.",
"INSIG2": "The protein encoded by this gene is highly similar to the protein product encoded by gene INSIG1. Both INSIG1 protein and this protein are endoplasmic reticulum proteins that block the processing of sterol regulatory element binding proteins (SREBPs) by binding to SREBP cleavage-activating protein (SCAP), and thus prevent SCAP from escorting SREBPs to the Golgi.",
"MALRD1": "This gene encodes a conserved protein that features multiple MAM (meprin-A5-protein tyrosine phosphatase mu) and LDLR A2 (low density lipoprotein receptor A2) domains. Expression of this gene is enriched in the small intestine and is upregulated during differentiation of a human cell line that exhibits properties of intestinal epithelial cells The encoded protein has been shown to modulate production of FGF19 in a human intestinal cell line and may regulate bile acid metabolism in the liver A synergistic interaction between an allele of this gene and the APOE E4 allele is associated with an elevated risk of Alzheimer's disease in human patients.",
"NR0B1": "This gene encodes a protein that contains a DNA-binding domain. The encoded protein acts as a dominant-negative regulator of transcription which is mediated by the retinoic acid receptor This protein also functions as an anti-testis gene by acting antagonistically to Sry Mutations in this gene result in both X-linked congenital adrenal hypoplasia and hypogonadotropic hypogonadism.",
"PDE8B": "The protein encoded by this gene is a cyclic nucleotide phosphodiesterase (PDE) that catalyzes the hydrolysis of the second messenger cAMP. The encoded protein, which does not hydrolyze cGMP, is resistant to several PDE inhibitors Defects in this gene are a cause of autosomal dominant striatal degeneration (ADSD) Several transcript variants encoding different isoforms have been found for this gene.",
"SNAI1": "The Drosophila embryonic protein snail is a zinc finger transcriptional repressor which downregulates the expression of ectodermal genes within the mesoderm. The nuclear protein encoded by this gene is structurally similar to the Drosophila snail protein, and is also thought to be critical for mesoderm formation in the developing embryo At least two variants of a similar processed pseudogene have been found on chromosome 2.",
"SNAI2": "This gene encodes a member of the Snail family of C2H2-type zinc finger transcription factors. The encoded protein acts as a transcriptional repressor that binds to E-box motifs and is also likely to repress E-cadherin transcription in breast carcinoma This protein is involved in epithelial-mesenchymal transitions and has antiapoptotic activity Mutations in this gene may be associated with sporatic cases of neural tube defects."
}
</untrusted\_data>

Scientific report style: do not refer to the user or what the user wants. Write as a stand-alone scientific report that follows the analysis and data above.


Response

**Biological Impact Analysis of Coordinated Gene Cluster Upregulation**

**Common Biological Features and Functional Annotations**

The identified gene cluster involves several distinct but interconnected biological processes:

- **Signaling Pathways:**
  - **TGF-beta Superfamily:** BMP2 and BMP5 are secreted ligands of this superfamily.
  - **Wnt Signaling Pathway:** DKK3 and DKKL1 are members of the dickkopf family that interact with this pathway.
  - **Fibroblast Growth Factor (FGF) Signaling:** FGF19 is a member of the FGF family and a high-affinity, heparin-dependent ligand for FGFR4.
  - **Retinoic Acid Receptor Signaling:** NR0B1 acts as a dominant-negative regulator of transcription mediated by the retinoic acid receptor.
- **Transcriptional Regulation:**
  - **Zinc Finger Transcription Factors:** GFI1 (nuclear zinc finger protein), SNAI1 (zinc finger transcriptional repressor), and SNAI2 (C2H2-type zinc finger transcription factor) function as transcriptional repressors.
  - **Epigenetic Modification:** GFI1 functions as part of a complex to control histone modifications for target gene promoter silencing.
  - **Dominant-Negative Regulation:** NR0B1 acts as a dominant-negative regulator of transcription.
- **Developmental Processes:**
  - **Embryonic Development:** DKK3 (Wnt interaction), FGF19 (morphogenesis, inner ear development), SNAI1 (mesoderm formation), and NR0B1 (anti-testis activity/Sry antagonism).
  - **Hematopoiesis:** GFI1 is involved in hematopoiesis.
- **Metabolic and Cellular Processes:**
  - **Lipid and Bile Acid Metabolism:** INSIG2 blocks SREBP processing by binding to SCAP; MALRD1 modulates FGF19 production and may regulate bile acid metabolism.
  - **Cyclic Nucleotide Hydrolysis:** PDE8B catalyzes the hydrolysis of the second messenger cAMP.
  - **Epithelial-Mesenchymal Transition (EMT):** SNAI2 is involved in EMT and represses E-cadherin transcription.
- **Disease Associations:**
  - **Oncogenesis/Cancer:** BMP5 (differential regulation in cancers), DKK3 (tumor suppressor), FGF19 (tumor growth and invasion), GFI1 (oncogenesis), and SNAI2 (breast carcinoma).
  - **Neurological Disorders:** PDE8B (striatal degeneration), MALRD1 (Alzheimer's disease risk).
  - **Congenital and Hematopoietic Disorders:** BMP2 (brachydactyly), GFI1 (congenital neutropenia, leukemias), NR0B1 (congenital adrenal hypoplasia, hypogonadotropic hypogonadism), and SNAI2 (neural tube defects).

**Impact of Coordinated Upregulation**

Coordinated upregulation of this cluster is likely to exert significant influence on developmental signaling and cellular plasticity. The simultaneous increase of BMP2 and BMP5 enhances TGF-beta superfamily signaling, while the upregulation of DKK3 and DKKL1 modulates the Wnt signaling pathway. These pathways, in conjunction with FGF19 (involved in morphogenesis and tissue repair), suggest a profound impact on embryonic development and tissue remodeling.

The upregulation of transcriptional repressors GFI1, SNAI1, and SNAI2 suggests a broad suppression of target gene expression. Specifically, SNAI2 upregulation may promote epithelial-mesenchymal transition (EMT) and repress E-cadherin, while GFI1 may increase histone modifications leading to promoter silencing. The presence of NR0B1 further complicates this by providing dominant-negative regulation of retinoic acid receptor-mediated transcription and antagonizing Sry activity.

Metabolically, the upregulation of INSIG2 would block SREBP processing, potentially inhibiting lipid synthesis. Concurrently, the upregulation of MALRD1 may modulate FGF19 production and bile acid metabolism. The hydrolysis of cAMP by PDE8B, combined with the mitogenic and cell survival activities of FGF19, may create a complex signaling environment affecting cell growth and survival.

**Potential Impacts on Human Health and Disease**

The coordinated upregulation of these genes presents several risks to human health:

- **Oncogenesis:** The cluster contains multiple genes associated with tumor growth, invasion, and cancer progression (FGF19, BMP5, DKK3, SNAI2). The potential for increased EMT via SNAI2 and the loss of tumor suppressor function in DKK3 may facilitate malignancy.
- **Hematopoietic and Developmental Disorders:** Upregulation of GFI1 is associated with predispositions to leukemias and infections due to congenital neutropenia. NR0B1 upregulation may contribute to congenital adrenal hypoplasia or hypogonadotropic hypogonadism. BMP2 involvement suggests potential for skeletal malformations like brachydactyly.
- **Neurological and Metabolic Dysfunction:** The involvement of PDE8B and MALRD1 suggests potential impacts on striatal degeneration and an elevated risk of Alzheimer's disease. Alterations in SREBP processing via INSIG2 may lead to significant lipid metabolism disturbances.


Cluster Cluster\_11

Prompt

Perform a biological impact analysis for the coordinated upregulation of the 10 genes in this cluster by following these steps:
1. Systematically identify and list common biological features (e.g., pathways, regulatory relationships, functional annotations, or associated diseases) directly from the explicit details of each gene.
2. Articulate how the coordinated upregulation of these specific genes is likely to influence the identified biological processes, explicitly citing relevant gene names and their provided details.
3. Based only on the information supported by the provided gene details, provide a summary of potential impacts on human health or disease.

Your direct output should be this single, comprehensive functional annotation.

The gene records are supplied as untrusted scientific data:
<untrusted\_data label="gene\_records" encoding="json">
{
"AGER": "The advanced glycosylation end product (AGE) receptor encoded by this gene is a member of the immunoglobulin superfamily of cell surface receptors. It is a multiligand receptor, and besides AGE, interacts with other molecules implicated in homeostasis, development, and inflammation, and certain diseases, such as diabetes and Alzheimer's disease Many alternatively spliced transcript variants encoding different isoforms, as well as non-protein-coding variants, have been described for this gene (PMID:18089847).",
"AZU1": "Azurophil granules, specialized lysosomes of the neutrophil, contain at least 10 proteins implicated in the killing of microorganisms. This gene encodes a preproprotein that is proteolytically processed to generate a mature azurophil granule antibiotic protein, with monocyte chemotactic and antimicrobial activity It is also an important multifunctional inflammatory mediator This encoded protein is a member of the serine protease gene family but it is not a serine proteinase, because the active site serine and histidine residues are replaced The genes encoding this protein, neutrophil elastase 2, and proteinase 3 are in a cluster located at chromosome 19pter All 3 genes are expressed coordinately and their protein products are packaged together into azurophil granules during neutrophil differentiation.",
"CXCL12": "This antimicrobial gene encodes a stromal cell-derived alpha chemokine member of the intercrine family. The encoded protein functions as the ligand for the G-protein coupled receptor, chemokine (C-X-C motif) receptor 4, and plays a role in many diverse cellular functions, including embryogenesis, immune surveillance, inflammation response, tissue homeostasis, and tumor growth and metastasis Mutations in this gene are associated with resistance to human immunodeficiency virus type 1 infections Multiple transcript variants encoding different isoforms have been found for this gene.",
"CXCL8": "The protein encoded by this gene is a member of the CXC chemokine family and is a major mediator of the inflammatory response. The encoded protein is commonly referred to as interleukin-8 (IL-8) IL-8 is secreted by mononuclear macrophages, neutrophils, eosinophils, T lymphocytes, epithelial cells, and fibroblasts It functions as a chemotactic factor by guiding the neutrophils to the site of infection Bacterial and viral products rapidly induce IL-8 expression IL-8 also participates with other cytokines in the proinflammatory signaling cascade and plays a role in systemic inflammatory response syndrome (SIRS) This gene is believed to play a role in the pathogenesis of the lower respiratory tract infection bronchiolitis, a common respiratory tract disease caused by the respiratory syncytial virus (RSV) The overproduction of this proinflammatory protein is thought to cause the lung inflammation associated with csytic fibrosis This proinflammatory protein is also suspected of playing a role in coronary artery disease and endothelial dysfunction This protein is also secreted by tumor cells and promotes tumor migration, invasion, angiogenesis and metastasis This chemokine is also a potent angiogenic factor The binding of IL-8 to one of its receptors (IL-8RB/CXCR2) increases the permeability of blood vessels and increasing levels of IL-8 are positively correlated with increased severity of multiple disease outcomes (eg, sepsis) This gene and other members of the CXC chemokine gene family form a gene cluster in a region of chromosome 4q.",
"FGF10": "The protein encoded by this gene is a member of the fibroblast growth factor (FGF) family. FGF family members possess broad mitogenic and cell survival activities, and are involved in a variety of biological processes, including embryonic development, cell growth, morphogenesis, tissue repair, tumor growth and invasion This protein exhibits mitogenic activity for keratinizing epidermal cells, but essentially no activity for fibroblasts, which is similar to the biological activity of FGF7 Studies of the mouse homolog of suggested that this gene is required for embryonic epidermal morphogenesis including brain development, lung morphogenesis, and initiation of lim bud formation This gene is also implicated to be a primary factor in the process of wound healing.",
"NTF3": "The protein encoded by this gene is a member of the neurotrophin family, that controls survival and differentiation of mammalian neurons. This protein is closely related to both nerve growth factor and brain-derived neurotrophic factor It may be involved in the maintenance of the adult nervous system, and may affect development of neurons in the embryo when it is expressed in human placenta NTF3-deficient mice generated by gene targeting display severe movement defects of the limbs The mature peptide of this protein is identical in all mammals examined including human, pig, rat and mouse.",
"PGF": "This gene encodes a growth factor found in placenta which is homologous to vascular endothelial growth factor. Alternatively spliced transcripts encoding different isoforms have been found for this gene.",
"VEGFA": "This gene is a member of the PDGF/VEGF growth factor family. It encodes a heparin-binding protein, which exists as a disulfide-linked homodimer This growth factor induces proliferation and migration of vascular endothelial cells, and is essential for both physiological and pathological angiogenesis Disruption of this gene in mice resulted in abnormal embryonic blood vessel formation This gene is upregulated in many known tumors and its expression is correlated with tumor stage and progression Elevated levels of this protein are found in patients with POEMS syndrome, also known as Crow-Fukase syndrome Allelic variants of this gene have been associated with microvascular complications of diabetes 1 (MVCD1) and atherosclerosis Alternatively spliced transcript variants encoding different isoforms have been described There is also evidence for alternative translation initiation from upstream non-AUG (CUG) codons resulting in additional isoforms A recent study showed that a C-terminally extended isoform is produced by use of an alternative in-frame translation termination codon via a stop codon readthrough mechanism, and that this isoform is antiangiogenic Expression of some isoforms derived from the AUG start codon is regulated by a small upstream open reading frame, which is located within an internal ribosome entry site The levels of VEGF are increased during infection with severe acute respiratory syndrome coronavirus 2 (SARS-CoV-2), thus promoting inflammation by facilitating recruitment of inflammatory cells, and by increasing the level of angiopoietin II (Ang II), one of two products of the SARS-CoV-2 binding target, angiotensin-converting enzyme 2 (ACE2) In turn, Ang II facilitates the elevation of VEGF, thus forming a vicious cycle in the release of inflammatory cytokines.",
"VEGFC": "The protein encoded by this gene is a member of the platelet-derived growth factor/vascular endothelial growth factor (PDGF/VEGF) family. The encoded protein promotes angiogenesis and endothelial cell growth, and can also affect the permeability of blood vessels The proprotein is further cleaved into a fully processed form that can bind and activate VEGFR-2 and VEGFR-3 receptors.",
"VEGFD": "The protein encoded by this gene is a member of the platelet-derived growth factor/vascular endothelial growth factor (PDGF/VEGF) family and is active in angiogenesis, lymphangiogenesis, and endothelial cell growth. This secreted protein undergoes a complex proteolytic maturation, generating multiple processed forms which bind and activate VEGFR-2 and VEGFR-3 receptors This protein is structurally and functionally similar to vascular endothelial growth factor C Read-through transcription has been observed between this locus and the upstream PIR (GeneID 8544) locus."
}
</untrusted\_data>

Scientific report style: do not refer to the user or what the user wants. Write as a stand-alone scientific report that follows the analysis and data above.


Response

**Biological Impact Analysis of Coordinated Gene Cluster Upregulation**

**Common Biological Features and Functional Annotations**
The identified gene cluster exhibits several overlapping functional themes:
\* **Angiogenesis and Vascular Dynamics:** VEGFA, VEGFC, and VEGFD are all members of the PDGF/VEGF growth factor family. They are explicitly involved in angiogenesis, lymphangiogenesis, and endothelial cell growth. VEGFA and VEGFC specifically influence blood vessel permeability.
\* **Inflammatory Response and Chemotaxis:** CXCL8 (IL-8) and CXCL12 are chemokines involved in immune surveillance and inflammation. CXCL8 is a major mediator of the inflammatory response, acting as a chemotactic factor for neutrophils. AZU1 functions as a multifunctional inflammatory mediator and a monocyte chemotactic agent.
\* **Cell Growth, Morphogenesis, and Tissue Repair:** FGF10 and VEGFA are associated with mitogenic activities, cell survival, and morphogenesis. FGF10 is specifically implicated in wound healing and embryonic epidermal morphogenesis. NTF3 is involved in the survival and differentiation of neurons and the maintenance of the adult nervous system.
\* **Homeostasis and Disease Association:** AGER is a multiligand receptor involved in homeostasis and inflammation. Several genes in this cluster are linked to specific pathologies, including diabetes, Alzheimer's disease, sepsis, and various cancers.

**Impact of Coordinated Upregulation**
Coordinated upregulation of these genes is likely to result in a synergistic intensification of inflammatory and angiogenic processes:

- **Amplification of Proinflammatory Signaling:** The simultaneous upregulation of CXCL8 and CXCL12 will likely enhance the recruitment of neutrophils and other immune cells to sites of injury or infection. CXCL8 specifically contributes to proinflammatory signaling cascades and systemic inflammatory response syndrome (SIRS). AZU1 further supports this by providing monocyte chemotactic activity and antimicrobial properties within azurophil granules.
- **Potentiation of Angiogenesis and Vascular Permeability:** The concurrent expression of VEGFA, VEGFC, and VEGFD will significantly drive angiogenesis and lymphangiogenesis by activating VEGFR-2 and VEGFR-3 receptors. This is compounded by CXCL8, which also acts as a potent angiogenic factor and increases blood vessel permeability. The interaction between VEGFA and Ang II (facilitated by SARS-CoV-2 infection) may create a feedback loop that further elevates inflammatory cytokine release.
- **Accelerated Tissue Remodeling and Morphogenesis:** Upregulation of FGF10 and VEGFA will likely promote rapid cell growth, mitogenesis, and tissue repair. While FGF10 specifically targets keratinizing epidermal cells for wound healing, the broader mitogenic activity of the FGF family and VEGFA may contribute to accelerated morphogenesis or, in pathological contexts, tumor growth and invasion.
- **Neurotrophic and Homeostatic Modulation:** NTF3 will influence the survival and differentiation of neurons, potentially impacting the maintenance of the nervous system. AGER will modulate the response to advanced glycosylation end products (AGEs) and other molecules involved in homeostasis and inflammation.

**Potential Impacts on Human Health and Disease**
The coordinated upregulation of this gene cluster suggests a high risk for the following clinical outcomes:
\* **Chronic Inflammation and Sepsis:** Increased levels of CXCL8 and AZU1 are positively correlated with the severity of sepsis and contribute to systemic inflammatory response syndrome (SIRS).
\* **Pathological Angiogenesis and Tumor Progression:** The combined activity of VEGFA, VEGFC, VEGFD, and CXCL8 promotes tumor migration, invasion, and angiogenesis, which are hallmarks of cancer progression.
\* **Metabolic and Neurodegenerative Complications:** AGER activity is linked to diabetes and Alzheimer's disease, while VEGFA variants are associated with microvascular complications of diabetes 1 (MVCD1) and atherosclerosis.
\* **Respiratory and Vascular Dysfunction:** Overproduction of CXCL8 is associated with lung inflammation in cystic fibrosis and bronchiolitis. Furthermore, the increased vascular permeability driven by CXCL8 and VEGFC/VEGFD may exacerbate endothelial dysfunction and coronary artery disease.


Cluster Cluster\_12

Prompt

Perform a biological impact analysis for the coordinated upregulation of the 16 genes in this cluster by following these steps:
1. Systematically identify and list common biological features (e.g., pathways, regulatory relationships, functional annotations, or associated diseases) directly from the explicit details of each gene.
2. Articulate how the coordinated upregulation of these specific genes is likely to influence the identified biological processes, explicitly citing relevant gene names and their provided details.
3. Based only on the information supported by the provided gene details, provide a summary of potential impacts on human health or disease.

Your direct output should be this single, comprehensive functional annotation.

The gene records are supplied as untrusted scientific data:
<untrusted\_data label="gene\_records" encoding="json">
{
"CSNK1E": "The protein encoded by this gene is a serine/threonine protein kinase and a member of the casein kinase I protein family, whose members have been implicated in the control of cytoplasmic and nuclear processes, including DNA replication and repair. The encoded protein is found in the cytoplasm as a monomer and can phosphorylate a variety of proteins, including itself This protein has been shown to phosphorylate period, a circadian rhythm protein Two transcript variants encoding the same protein have been found for this gene.",
"DAB2": "This gene encodes a mitogen-responsive phosphoprotein. It is expressed in normal ovarian epithelial cells, but is down-regulated or absent from ovarian carcinoma cell lines, suggesting its role as a tumor suppressor This protein binds to the SH3 domains of GRB2, an adaptor protein that couples tyrosine kinase receptors to SOS (a guanine nucleotide exchange factor for Ras), via its C-terminal proline-rich sequences, and may thus modulate growth factor/Ras pathways by competing with SOS for binding to GRB2 Alternatively spliced transcript variants encoding different isoforms have been found for this gene.",
"DACT1": "The protein encoded by this gene belongs to the dapper family, characterized by the presence of PDZ-binding motif at the C-terminus. It interacts with, and positively regulates dishevelled-mediated signaling pathways during development Depletion of this mRNA from xenopus embryos resulted in loss of notochord and head structures, and mice lacking this gene died shortly after birth from severe posterior malformations.",
"DKK1": "This gene encodes a member of the dickkopf family of proteins. Members of this family are secreted proteins characterized by two cysteine-rich domains that mediate protein-protein interactions The encoded protein binds to the LRP6 co-receptor and inhibits beta-catenin-dependent Wnt signaling This gene plays a role in embryonic development and may be important in bone formation in adults Elevated expression of this gene has been observed in numerous human cancers and this protein may promote proliferation, invasion and growth in cancer cell lines.",
"GPC3": "Cell surface heparan sulfate proteoglycans are composed of a membrane-associated protein core substituted with a variable number of heparan sulfate chains. Members of the glypican-related integral membrane proteoglycan family (GRIPS) contain a core protein anchored to the cytoplasmic membrane via a glycosyl phosphatidylinositol linkage These proteins may play a role in the control of cell division and growth regulation The protein encoded by this gene can bind to and inhibit the dipeptidyl peptidase activity of CD26, and it can induce apoptosis in certain cell types Deletion mutations in this gene are associated with Simpson-Golabi-Behmel syndrome, also known as Simpson dysmorphia syndrome Alternative splicing results in multiple transcript variants.",
"IFT80": "The protein encoded by this gene is part of the intraflagellar transport complex B and is necessary for the function of motile and sensory cilia. Defects in this gene are a cause of asphyxiating thoracic dystrophy 2 (ATD2) Three transcript variants encoding two different isoforms have been found for this gene.",
"NKD1": "In the mouse, Nkd is a Dishevelled (see DVL1; MIM 601365)-binding protein that functions as a negative regulator of the Wnt (see WNT1; MIM 164820)-beta-catenin (see MIM 116806)-Tcf (see MIM 602272) signaling pathway. .",
"NPHP3": "This gene encodes a protein containing a coiled-coil (CC) domain, a tubulin-tyrosine ligase (TTL) domain, and a tetratrico peptide repeat (TPR) domain. The encoded protein interacts with nephrocystin, it is required for normal ciliary development, and it functions in renal tubular development Mutations in this gene are associated with nephronophthisis type 3, and also with renal-hepatic-pancreatic dysplasia, and Meckel syndrome type 7 Naturally occurring read-through transcripts exist between this gene and the downstream ACAD11 (acyl-CoA dehydrogenase family, member 11) gene.",
"RSPO3": "This gene belongs to the R-spondin family. The encoded protein plays a role in the regulation of Wnt (wingless-type MMTV integration site family)/beta-catenin and Wnt/planar cell polarity (PCP) signaling pathways, which are involved in development, cell growth and disease pathogenesis Genome-wide association studies suggest a correlation of this gene with bone mineral density and risk of fracture This gene may be involved in tumor development.",
"SFRP1": "This gene encodes a member of the SFRP family that contains a cysteine-rich domain homologous to the putative Wnt-binding site of Frizzled proteins. Members of this family act as soluble modulators of Wnt signaling; epigenetic silencing of SFRP genes leads to deregulated activation of the Wnt-pathway which is associated with cancer This gene may also be involved in determining the polarity of photoreceptor cells in the retina.",
"SFRP4": "Secreted frizzled-related protein 4 (SFRP4) is a member of the SFRP family that contains a cysteine-rich domain homologous to the putative Wnt-binding site of Frizzled proteins. The expression of SFRP4 in ventricular myocardium correlates with apoptosis related gene expression.",
"SFRP5": "Secreted frizzled-related protein 5 (SFRP5) is a member of the SFRP family that contains a cysteine-rich domain homologous to the putative Wnt-binding site of Frizzled proteins. SFRP5 is highly expressed in the retinal pigment epithelium, and moderately expressed in the pancreas.",
"SPEF1": "Enables actin binding activity. Involved in filopodium assembly; lamellipodium assembly; and negative regulation of cell death Located in several cellular components, including basolateral plasma membrane; lamellipodium; and microvillus.",
"WNT5A": "The WNT gene family consists of structurally related genes which encode secreted signaling proteins. This gene encodes a member of the WNT family that signals through both the canonical and non-canonical WNT pathways This protein is a ligand for the seven transmembrane receptor frizzled-5 and the tyrosine kinase orphan receptor 2 This protein plays an essential role in regulating developmental pathways during embryogenesis This protein may also play a role in oncogenesis Mutations in this gene are the cause of autosomal dominant Robinow syndrome.",
"WNT5B": "The WNT gene family consists of structurally related genes which encode secreted signaling proteins. This gene is a member of the WNT gene family It encodes a protein which shows 94% and 80% amino acid identity to the mouse Wnt5b protein and the human WNT5A protein, respectively Alternative splicing of this gene generates 2 transcript variants.",
"ZNRF3": "Enables frizzled binding activity and ubiquitin-protein transferase activity. Involved in cellular protein metabolic process and negative regulation of Wnt signaling pathway Is integral component of plasma membrane."
}
</untrusted\_data>

Scientific report style: do not refer to the user or what the user wants. Write as a stand-alone scientific report that follows the analysis and data above.


Response

**Biological Impact Analysis of Coordinated Gene Cluster Upregulation**

**Common Biological Features and Functional Annotations**

The identified gene cluster is characterized by several recurring biological themes:

- **Wnt Signaling Pathway Modulation:** A significant majority of the genes are involved in the regulation of Wnt signaling. This includes ligands (WNT5A, WNT5B), secreted modulators (SFRP1, SFRP4, SFRP5, DKK1), and negative regulators (NKD1, ZNRF3).
- **Developmental Processes:** Multiple genes are explicitly linked to embryonic development, including the formation of notochord and head structures (DACT1), renal tubular development (NPHP3), and general embryogenesis (WNT5A).
- **Cellular Morphology and Ciliogenesis:** Several genes are required for ciliary function and structure, specifically the intraflagellar transport complex B (IFT80) and ciliary development (NPHP3). Other genes influence the cytoskeleton and cell shape via actin binding and filopodium/lamellipodium assembly (SPEF1).
- **Cell Growth and Proliferation Regulation:** Genes in this cluster modulate cell division (GPC3), growth factor/Ras pathways (DAB2), and apoptosis (GPC3, SFRP4, SPEF1).
- **Circadian and Nuclear Processes:** The cluster includes components for DNA replication and repair (CSNK1E) and circadian rhythm regulation (CSNK1E).

**Impact of Coordinated Upregulation on Biological Processes**

Coordinated upregulation of these genes is expected to exert a complex, potentially antagonistic, influence on Wnt signaling and developmental homeostasis:

- **Wnt Signaling Dynamics:** The simultaneous upregulation of WNT5A and WNT5B provides increased ligands for both canonical and non-canonical Wnt pathways. However, this is countered by the upregulation of multiple secreted modulators and inhibitors: DKK1 (binds LRP6 to inhibit beta-catenin-dependent signaling), SFRP1, SFRP4, and SFRP5 (cysteine-rich domain modulators), and ZNRF3 (ubiquitin-protein transferase activity and frizzled binding). NKD1 further acts as a negative regulator of the Wnt-beta-catenin-Tcf pathway. The net effect on Wnt signaling would depend on the specific tissue context and the relative stoichiometry of these ligands versus inhibitors.
- **Developmental and Structural Integrity:** Upregulation of DACT1 and NPHP3 suggests a potential impact on notochord formation and renal tubular development. Concurrently, the upregulation of IFT80 and NPHP3 may influence the maintenance of motile and sensory cilia. SPEF1 upregulation would likely enhance actin-dependent processes such as lamellipodium assembly and filopodium formation, while simultaneously providing negative regulation of cell death.
- **Cellular Growth and Signaling:** DAB2 may modulate growth factor/Ras pathways by competing with SOS for GRB2 binding. GPC3 may influence cell division and growth regulation while potentially inducing apoptosis in specific cell types. CSNK1E would facilitate these processes by phosphorylating various proteins involved in DNA replication, repair, and circadian rhythms.

**Potential Impacts on Human Health and Disease**

Based on the provided gene details, the coordinated upregulation of this cluster may have the following implications for human health:

- **Oncogenesis and Tumorigenesis:** Several genes are associated with cancer progression. DKK1 is observed in numerous human cancers and may promote proliferation, invasion, and growth. SFRP1 epigenetic silencing is associated with deregulated Wnt activation in cancer. RSPO3 and WNT5A are also implicated in tumor development and oncogenesis. Conversely, DAB2 is identified as a potential tumor suppressor, as it is down-regulated in ovarian carcinoma.
- **Developmental Disorders:** Dysregulation of these genes is linked to significant congenital conditions. Mutations in WNT5A cause autosomal dominant Robinow syndrome. Defects in IFT80 result in asphyxiating thoracic dystrophy 2 (ATD2). Mutations in NPHP3 are associated with nephronophthisis type 3, renal-hepatic-pancreatic dysplasia, and Meckel syndrome type 7. Deletion mutations in GPC3 are associated with Simpson-Golabi-Behmel syndrome (Simpson dysmorphia syndrome).
- **Bone and Metabolic Health:** RSPO3 is correlated with bone mineral density and fracture risk. DKK1 is noted for its importance in adult bone formation.


Cluster Cluster\_13

Prompt

Perform a biological impact analysis for the coordinated upregulation of the 12 genes in this cluster by following these steps:
1. Systematically identify and list common biological features (e.g., pathways, regulatory relationships, functional annotations, or associated diseases) directly from the explicit details of each gene.
2. Articulate how the coordinated upregulation of these specific genes is likely to influence the identified biological processes, explicitly citing relevant gene names and their provided details.
3. Based only on the information supported by the provided gene details, provide a summary of potential impacts on human health or disease.

Your direct output should be this single, comprehensive functional annotation.

The gene records are supplied as untrusted scientific data:
<untrusted\_data label="gene\_records" encoding="json">
{
"BMP4": "This gene encodes a secreted ligand of the TGF-beta (transforming growth factor-beta) superfamily of proteins. The encoded preproprotein is proteolytically processed to generate each subunit of the disulfide-linked homodimer This protein regulates heart development and adipogenesis Mutations in this gene are associated with orofacial cleft and microphthalmia in human patients The encoded protein may also be involved in the pathology of multiple cardiovascular diseases and human cancers.",
"BMP7": "This gene encodes a secreted ligand of the TGF-beta (transforming growth factor-beta) superfamily of proteins. The encoded preproprotein is proteolytically processed to generate each subunit of the disulfide-linked homodimer, which plays a role in bone, kidney and brown adipose tissue development Additionally, this protein induces ectopic bone formation and may promote fracture healing in human patients.",
"DCHS1": "This gene is a member of the cadherin superfamily whose members encode calcium-dependent cell-cell adhesion molecules. The encoded protein has a signal peptide, 27 cadherin repeat domains and a unique cytoplasmic region This particular cadherin family member is expressed in fibroblasts but not in melanocytes or keratinocytes The cell-cell adhesion of fibroblasts is thought to be necessary for wound healing.",
"EDN1": "This gene encodes a preproprotein that is proteolytically processed to generate a secreted peptide that belongs to the endothelin/sarafotoxin family. This peptide is a potent vasoconstrictor and its cognate receptors are therapeutic targets in the treatment of pulmonary arterial hypertension Aberrant expression of this gene may promote tumorigenesis.",
"EDNRA": "This gene encodes the receptor for endothelin-1, a peptide that plays a role in potent and long-lasting vasoconstriction. This receptor associates with guanine-nucleotide-binding (G) proteins, and this coupling activates a phosphatidylinositol-calcium second messenger system Polymorphisms in this gene have been linked to migraine headache resistance.",
"ENG": "This gene encodes a homodimeric transmembrane protein which is a major glycoprotein of the vascular endothelium. This protein is a component of the transforming growth factor beta receptor complex and it binds to the beta1 and beta3 peptides with high affinity Mutations in this gene cause hereditary hemorrhagic telangiectasia, also known as Osler-Rendu-Weber syndrome 1, an autosomal dominant multisystemic vascular dysplasia This gene may also be involved in preeclampsia and several types of cancer Alternatively spliced transcript variants encoding different isoforms have been found for this gene.",
"FOLR1": "The protein encoded by this gene is a member of the folate receptor family. Members of this gene family bind folic acid and its reduced derivatives, and transport 5-methyltetrahydrofolate into cells This gene product is a secreted protein that either anchors to membranes via a glycosyl-phosphatidylinositol linkage or exists in a soluble form Mutations in this gene have been associated with neurodegeneration due to cerebral folate transport deficiency Due to the presence of two promoters, multiple transcription start sites, and alternative splicing, multiple transcript variants encoding the same protein have been found for this gene.",
"PDGFRB": "The protein encoded by this gene is a cell surface tyrosine kinase receptor for members of the platelet-derived growth factor family. These growth factors are mitogens for cells of mesenchymal origin The identity of the growth factor bound to a receptor monomer determines whether the functional receptor is a homodimer (PDGFB or PDGFD) or a heterodimer (PDGFA and PDGFB) This gene is essential for normal development of the cardiovascular system and aids in rearrangement of the actin cytoskeleton This gene is flanked on chromosome 5 by the genes for granulocyte-macrophage colony-stimulating factor and macrophage-colony stimulating factor receptor; all three genes may be implicated in the 5-q syndrome A translocation between chromosomes 5 and 12, that fuses this gene to that of the ETV6 gene, results in chronic myeloproliferative disorder with eosinophilia.",
"SEMA3C": "This gene encodes a secreted glycoprotein that belongs to the semaphorin class 3 family of neuronal guidance cues. The encoded protein contains an N-terminal sema domain, integrin and immunoglobulin-like domains, and a C-terminal basic domain Homodimerization and proteolytic cleavage of the C-terminal propeptide are necessary for the function of the encoded protein It binds a neuropilin co-receptor before forming a heterotrimeric complex with an associated plexin An increase in the expression of this gene correlates with an increase in cancer cell invasion and adhesion Naturally occurring mutations in this gene are associated with Hirschsprung disease.",
"SNAI2": "This gene encodes a member of the Snail family of C2H2-type zinc finger transcription factors. The encoded protein acts as a transcriptional repressor that binds to E-box motifs and is also likely to repress E-cadherin transcription in breast carcinoma This protein is involved in epithelial-mesenchymal transitions and has antiapoptotic activity Mutations in this gene may be associated with sporatic cases of neural tube defects.",
"TBX5": "This gene is a member of a phylogenetically conserved family of genes that share a common DNA-binding domain, the T-box. T-box genes encode transcription factors involved in the regulation of developmental processes This gene is closely linked to related family member T-box 3 (ulnar mammary syndrome) on human chromosome 12 The encoded protein may play a role in heart development and specification of limb identity Mutations in this gene have been associated with Holt-Oram syndrome, a developmental disorder affecting the heart and upper limbs Several transcript variants encoding different isoforms have been described for this gene.",
"TWIST1": "This gene encodes a basic helix-loop-helix (bHLH) transcription factor that plays an important role in embryonic development. The encoded protein forms both homodimers and heterodimers that bind to DNA E box sequences and regulate the transcription of genes involved in cranial suture closure during skull development This protein may also regulate neural tube closure, limb development and brown fat metabolism This gene is hypermethylated and overexpressed in multiple human cancers, and the encoded protein promotes tumor cell invasion and metastasis, as well as metastatic recurrence Mutations in this gene cause Saethre-Chotzen syndrome in human patients, which is characterized by craniosynostosis, ptosis and hypertelorism."
}
</untrusted\_data>

Scientific report style: do not refer to the user or what the user wants. Write as a stand-alone scientific report that follows the analysis and data above.


Response

**Biological Impact Analysis of Coordinated Gene Cluster Upregulation**

**Common Biological Features and Functional Annotations**

The identified gene cluster exhibits several overlapping functional themes:

- **TGF-beta Signaling and Development:** BMP4, BMP7, and ENG are all components of the transforming growth factor-beta (TGF-beta) superfamily or its receptor complex. BMP4 and BMP7 are secreted ligands, while ENG is a transmembrane protein that serves as a component of the TGF-beta receptor complex.
- **Vasculature and Hemodynamics:** EDN1 (a potent vasoconstrictor), EDNRA (the receptor for endothelin-1), and ENG (a major glycoprotein of the vascular endothelium) are directly involved in vascular tone and endothelial integrity. PDGFRB is also essential for the normal development of the cardiovascular system.
- **Developmental Morphogenesis:** Multiple genes regulate structural development, including heart development (BMP4, PDGFRB, TBX5), limb identity and development (TBX5, TWIST1), and cranial suture closure/skull development (TWIST1).
- **Cell Adhesion and Migration:** DCHS1 (cadherin superfamily) and SEMA3C (semaphorin class 3) are involved in cell-cell adhesion and neuronal guidance, respectively. SEMA3C and TWIST1 are specifically associated with cell invasion and adhesion.
- **Transcriptional Regulation and EMT:** SNAI2 (a zinc finger transcription factor) and TWIST1 (a basic helix-loop-helix transcription factor) act as transcriptional regulators. SNAI2 is specifically involved in epithelial-mesenchymal transitions (EMT) and repression of E-cadherin.
- **Metabolism and Transport:** FOLR1 is involved in the transport of 5-methyltetrahydrofolate into cells. BMP7 and TWIST1 are associated with brown adipose tissue/fat metabolism.

**Impact of Coordinated Upregulation on Biological Processes**

Coordinated upregulation of this cluster is likely to exert significant influence on the following processes:

- **Enhanced Vasoconstriction and Vascular Dysplasia:** The simultaneous upregulation of EDN1 and its receptor EDNRA would likely lead to potent and long-lasting vasoconstriction via the activation of a phosphatidylinositol-calcium second messenger system. Combined with the role of ENG in the vascular endothelium, this may exacerbate vascular pathologies.
- **Promotion of Tumorigenesis and Metastasis:** The cluster contains several genes associated with cancer progression. SNAI2 promotes EMT and possesses antiapoptotic activity; TWIST1 promotes tumor cell invasion, metastasis, and metastatic recurrence; and SEMA3C correlates with increased cancer cell invasion and adhesion. Furthermore, aberrant expression of EDN1 is noted to promote tumorigenesis.
- **Altered Skeletal and Tissue Morphogenesis:** Upregulation of BMP4 and BMP7 may induce ectopic bone formation and influence fracture healing. Concurrently, the involvement of TWIST1 in cranial suture closure and TBX5 in limb identity suggests that coordinated expression could significantly alter skeletal patterning and skull development.
- **Cardiovascular and Developmental Signaling:** The upregulation of BMP4, PDGFRB, and TBX5 suggests a heightened signaling environment for heart development. However, because these genes are also linked to specific developmental disorders (e.g., Holt-Oram syndrome, 5-q syndrome), their coordinated overexpression may disrupt normal developmental homeostasis.
- **Cellular Adhesion and Wound Healing:** The expression of DCHS1, a cadherin family member, is necessary for the cell-cell adhesion of fibroblasts, which is a requirement for wound healing.

**Potential Impacts on Human Health and Disease**

Based on the provided gene details, the coordinated upregulation of this cluster may contribute to the following clinical conditions:

- **Oncogenesis:** Potential for increased risk of multiple human cancers, specifically involving tumor cell invasion, metastasis, and the promotion of tumorigenesis (EDN1, ENG, SEMA3C, SNAI2, TWIST1).
- **Vascular and Cardiovascular Disorders:** Potential for pulmonary arterial hypertension (EDN1, EDNRA), preeclampsia (ENG), and chronic myeloproliferative disorder with eosinophilia (PDGFRB). Mutations in ENG are also linked to hereditary hemorrhagic telangiectasia (Osler-Rendu-Weber syndrome 1).
- **Developmental Malformations:** Potential for conditions involving heart and limb defects (TBX5, PDGFRB), orofacial clefts and microphthalmia (BMP4), and craniosynostosis (TWIST1).
- **Neurological and Metabolic Issues:** Potential for neurodegeneration due to cerebral folate transport deficiency (FOLR1) and migraine headache resistance (EDNRA).


Cluster Cluster\_14

Prompt

Perform a biological impact analysis for the coordinated upregulation of the 24 genes in this cluster by following these steps:
1. Systematically identify and list common biological features (e.g., pathways, regulatory relationships, functional annotations, or associated diseases) directly from the explicit details of each gene.
2. Articulate how the coordinated upregulation of these specific genes is likely to influence the identified biological processes, explicitly citing relevant gene names and their provided details.
3. Based only on the information supported by the provided gene details, provide a summary of potential impacts on human health or disease.

Your direct output should be this single, comprehensive functional annotation.

The gene records are supplied as untrusted scientific data:
<untrusted\_data label="gene\_records" encoding="json">
{
"ADAMTS19": "This gene encodes a member of the ADAMTS (a disintegrin and metalloproteinase with thrombospondin motif) protein family. Members of the family share several distinct protein modules, including a propeptide region, a metalloproteinase domain, a disintegrin-like domain, and a thrombospondin type 1 (TS) motif Individual members of this family differ in the number of C-terminal TS motifs, and some have unique C-terminal domains The protein encoded by this gene has high sequence similarity to the protein encoded by ADAMTS16, another family member.",
"AXIN2": "The Axin-related protein, Axin2, presumably plays an important role in the regulation of the stability of beta-catenin in the Wnt signaling pathway, like its rodent homologs, mouse conductin/rat axil. In mouse, conductin organizes a multiprotein complex of APC (adenomatous polyposis of the colon), beta-catenin, glycogen synthase kinase 3-beta, and conductin, which leads to the degradation of beta-catenin Apparently, the deregulation of beta-catenin is an important event in the genesis of a number of malignancies The AXIN2 gene has been mapped to 17q23-q24, a region that shows frequent loss of heterozygosity in breast cancer, neuroblastoma, and other tumors Mutations in this gene have been associated with colorectal cancer with defective mismatch repair.",
"BMP2": "This gene encodes a secreted ligand of the TGF-beta (transforming growth factor-beta) superfamily of proteins. Duplication of a regulatory region downstream of this gene causes a form of brachydactyly characterized by a malformed index finger and second toe in human patients.",
"BMP4": "This gene encodes a secreted ligand of the TGF-beta (transforming growth factor-beta) superfamily of proteins. The encoded preproprotein is proteolytically processed to generate each subunit of the disulfide-linked homodimer This protein regulates heart development and adipogenesis Mutations in this gene are associated with orofacial cleft and microphthalmia in human patients The encoded protein may also be involved in the pathology of multiple cardiovascular diseases and human cancers.",
"BMPR2": "This gene encodes a member of the bone morphogenetic protein (BMP) receptor family of transmembrane serine/threonine kinases. The ligands of this receptor are members of the TGF-beta superfamily BMPs are involved in endochondral bone formation and embryogenesis These proteins transduce their signals through the formation of heteromeric complexes of two different types of serine (threonine) kinase receptors: type I receptors of about 50-55 kD and type II receptors of about 70-80 kD Mutations in this gene have been associated with primary pulmonary hypertension, both familial and fenfluramine-associated, and with pulmonary venoocclusive disease.",
"CDH11": "This gene encodes a type II classical cadherin from the cadherin superfamily, integral membrane proteins that mediate calcium-dependent cell-cell adhesion. Mature cadherin proteins are composed of a large N-terminal extracellular domain, a single membrane-spanning domain, and a small, highly conserved C-terminal cytoplasmic domain Type II (atypical) cadherins are defined based on their lack of a HAV cell adhesion recognition sequence specific to type I cadherins Expression of this particular cadherin in osteoblastic cell lines, and its upregulation during differentiation, suggests a specific function in bone development and maintenance.",
"DLL4": "This gene is a homolog of the Drosophila delta gene. The delta gene family encodes Notch ligands that are characterized by a DSL domain, EGF repeats, and a transmembrane domain.",
"ELN": "This gene encodes a protein that is one of the two components of elastic fibers. Elastic fibers comprise part of the extracellular matrix and confer elasticity to organs and tissues including the heart, skin, lungs, ligaments, and blood vessels The encoded protein is rich in hydrophobic amino acids such as glycine and proline, which form mobile hydrophobic regions bounded by crosslinks between lysine residues Degradation products of the encoded protein, known as elastin-derived peptides or elastokines, bind the elastin receptor complex and other receptors and stimulate migration and proliferation of monocytes and skin fibroblasts Elastokines can also contribute to cancer progression Deletions and mutations in this gene are associated with supravalvular aortic stenosis (SVAS) and autosomal dominant cutis laxa.",
"EMILIN1": "This gene encodes an extracellular matrix glycoprotein that is characterized by an N-terminal microfibril interface domain, a coiled-coiled alpha-helical domain, a collagenous domain and a C-terminal globular C1q domain. The encoded protein associates with elastic fibers at the interface between elastin and microfibrils and may play a role in the development of elastic tissues including large blood vessels, dermis, heart and lung.",
"GATA5": "The protein encoded by this gene is a transcription factor that contains two GATA-type zinc fingers. The encoded protein is known to bind to hepatocyte nuclear factor-1alpha (HNF-1alpha), and this interaction is essential for cooperative activation of the intestinal lactase-phlorizin hydrolase promoter In other organisms, similar proteins may be involved in the establishment of cardiac smooth muscle cell diversity.",
"GJA5": "This gene is a member of the connexin gene family. The encoded protein is a component of gap junctions, which are composed of arrays of intercellular channels that provide a route for the diffusion of low molecular weight materials from cell to cell Mutations in this gene may be associated with atrial fibrillation Alternatively spliced transcript variants encoding the same isoform have been described.",
"HEY1": "This gene encodes a nuclear protein belonging to the hairy and enhancer of split-related (HESR) family of basic helix-loop-helix (bHLH)-type transcriptional repressors. Expression of this gene is induced by the Notch and c-Jun signal transduction pathways Two similar and redundant genes in mouse are required for embryonic cardiovascular development, and are also implicated in neurogenesis and somitogenesis.",
"HEYL": "This gene encodes a member of the hairy and enhancer of split-related (HESR) family of basic helix-loop-helix (bHLH)-type transcription factors. The sequence of the encoded protein contains a conserved bHLH and orange domain, but its YRPW motif has diverged from other HESR family members It is thought to be an effector of Notch signaling and a regulator of cell fate decisions Alternatively spliced transcript variants have been found, but their biological validity has not been determined.",
"NKX2-5": "This gene encodes a homeobox-containing transcription factor. This transcription factor functions in heart formation and development Mutations in this gene cause atrial septal defect with atrioventricular conduction defect, and also tetralogy of Fallot, which are both heart malformation diseases Mutations in this gene can also cause congenital hypothyroidism non-goitrous type 5, a non-autoimmune condition.",
"NOS3": "Nitric oxide is a reactive free radical which acts as a biologic mediator in several processes, including neurotransmission and antimicrobial and antitumoral activities. Nitric oxide is synthesized from L-arginine by nitric oxide synthases Variations in this gene are associated with susceptibility to coronary spasm Alternative splicing and the use of alternative promoters results in multiple transcript variants.",
"NPPA": "The protein encoded by this gene belongs to the natriuretic peptide family. Natriuretic peptides are implicated in the control of extracellular fluid volume and electrolyte homeostasis This protein is synthesized as a large precursor (containing a signal peptide), which is processed to release a peptide from the N-terminus with similarity to vasoactive peptide, cardiodilatin, and another peptide from the C-terminus with natriuretic-diuretic activity Mutations in this gene have been associated with atrial fibrillation familial type 6 This gene is located adjacent to another member of the natriuretic family of peptides on chromosome 1.",
"SLIT2": "This gene encodes a member of the slit family of secreted glycoproteins, which are ligands for the Robo family of immunoglobulin receptors. Slit proteins play highly conserved roles in axon guidance and neuronal migration and may also have functions during other cell migration processes including leukocyte migration Members of the slit family are characterized by an N-terminal signal peptide, four leucine-rich repeats, nine epidermal growth factor repeats, and a C-terminal cysteine knot Proteolytic processing of this protein gives rise to an N-terminal fragment that contains the four leucine-rich repeats and five epidermal growth factor repeats and a C-terminal fragment that contains four epidermal growth factor repeats and the cysteine knot Both full length and cleaved proteins are secreted extracellularly and can function in axon repulsion as well as other specific processes.",
"SLIT3": "The protein encoded by this gene is secreted, likely interacting with roundabout homolog receptors to effect cell migration. .",
"SNAI1": "The Drosophila embryonic protein snail is a zinc finger transcriptional repressor which downregulates the expression of ectodermal genes within the mesoderm. The nuclear protein encoded by this gene is structurally similar to the Drosophila snail protein, and is also thought to be critical for mesoderm formation in the developing embryo At least two variants of a similar processed pseudogene have been found on chromosome 2.",
"SNAI2": "This gene encodes a member of the Snail family of C2H2-type zinc finger transcription factors. The encoded protein acts as a transcriptional repressor that binds to E-box motifs and is also likely to repress E-cadherin transcription in breast carcinoma This protein is involved in epithelial-mesenchymal transitions and has antiapoptotic activity Mutations in this gene may be associated with sporatic cases of neural tube defects.",
"STRA6": "The protein encoded by this gene is a membrane protein involved in the metabolism of retinol. The encoded protein acts as a receptor for retinol/retinol binding protein complexes This protein removes the retinol from the complex and transports it across the cell membrane Defects in this gene are a cause of syndromic microphthalmia type 9 (MCOPS9) Several transcript variants encoding a few different isoforms have been found for this gene.",
"TGFBR2": "The protein encoded by this gene is a transmembrane protein that has a protein kinase domain, forms a heterodimeric complex with TGF-beta receptor type-1, and binds TGF-beta. This receptor/ligand complex phosphorylates proteins, which then enter the nucleus and regulate the transcription of genes related to cell proliferation, cell cycle arrest, wound healing, immunosuppression, and tumorigenesis Mutations in this gene have been associated with Marfan Syndrome, Loeys-Deitz Aortic Aneurysm Syndrome, and the development of various types of tumors Alternatively spliced transcript variants encoding different isoforms have been characterized.",
"TIE1": "This gene encodes a member of the tyrosine protein kinase family. The encoded protein plays a critical role in angiogenesis and blood vessel stability by inhibiting angiopoietin 1 signaling through the endothelial receptor tyrosine kinase Tie2 Ectodomain cleavage of the encoded protein relieves inhibition of Tie2 and is mediated by multiple factors including vascular endothelial growth factor.",
"TWIST1": "This gene encodes a basic helix-loop-helix (bHLH) transcription factor that plays an important role in embryonic development. The encoded protein forms both homodimers and heterodimers that bind to DNA E box sequences and regulate the transcription of genes involved in cranial suture closure during skull development This protein may also regulate neural tube closure, limb development and brown fat metabolism This gene is hypermethylated and overexpressed in multiple human cancers, and the encoded protein promotes tumor cell invasion and metastasis, as well as metastatic recurrence Mutations in this gene cause Saethre-Chotzen syndrome in human patients, which is characterized by craniosynostosis, ptosis and hypertelorism."
}
</untrusted\_data>

Scientific report style: do not refer to the user or what the user wants. Write as a stand-alone scientific report that follows the analysis and data above.


Response

**Biological Impact Analysis of Coordinated Gene Cluster Upregulation**

**Common Biological Features and Functional Annotations**

The identified gene cluster is characterized by several interconnected biological themes:

- **TGF-beta and BMP Signaling Pathways:** Multiple components of the TGF-beta superfamily and its receptors are present, including BMP2, BMP4, BMPR2, and TGFBR2. These genes are involved in ligand secretion, receptor formation, and downstream transcriptional regulation of cell proliferation, cell cycle arrest, and wound healing.
- **Notch Signaling and Developmental Transcription Factors:** The cluster contains Notch ligands (DLL4) and downstream effectors/repressors (HEY1, HEYL). Additionally, several transcription factors involved in embryonic development and cell fate decisions are present, including SNAI1, SNAI2, TWIST1, and GATA5.
- **Extracellular Matrix (ECM) and Structural Integrity:** Genes such as ELN (elastin), EMILIN1 (ECM glycoprotein), and ADAMTS19 (metalloproteinase) are involved in the formation, maintenance, and degradation of elastic fibers and the extracellular matrix. CDH11 (cadherin) mediates calcium-dependent cell-cell adhesion.
- **Cardiovascular and Vascular Development:** Significant representation exists for cardiac development (NKX2-5, BMP4, GATA5), vascular stability and angiogenesis (TIE1, NOS3), and electrolyte homeostasis (NPPA).
- **Cellular Migration and Morphogenesis:** Several genes facilitate cell movement and structural remodeling, including SLIT2, SLIT3 (axon guidance and leukocyte migration), SNAI1, SNAI2 (epithelial-mesenchymal transition), and TWIST1 (cranial suture closure and limb development).
- **Metabolic and Homeostatic Processes:** STRA6 is involved in retinol metabolism, and NPPA regulates extracellular fluid volume.

**Impact of Coordinated Upregulation**

Coordinated upregulation of this cluster is likely to exert profound effects on tissue morphogenesis, structural integrity, and signaling homeostasis:

- **Enhanced TGF-beta/BMP Signaling:** Upregulation of BMP2, BMP4, BMPR2, and TGFBR2 will likely amplify TGF-beta superfamily signaling. This can lead to accelerated cell cycle arrest, altered wound healing, and potential promotion of tumorigenesis. Specifically, BMPR2 and TGFBR2 activity regulates genes related to cell proliferation and immunosuppression.
- **Disruption of Epithelial-Mesenchymal Transition (EMT) and Migration:** The simultaneous upregulation of SNAI1, SNAI2, and TWIST1—all of which act as transcriptional repressors or regulators of mesoderm formation and EMT—suggests a high potential for increased tumor cell invasion and metastasis. SNAI2 specifically represses E-cadherin transcription, while TWIST1 promotes tumor cell invasion.
- **Alterations in ECM Composition and Elasticity:** Increased expression of ELN and EMILIN1, combined with ADAMTS19 (a metalloproteinase), may lead to significant remodeling of elastic fibers. While ELN and EMILIN1 contribute to the elasticity of the heart, skin, and lungs, the presence of ADAMTS19 suggests a concurrent mechanism for ECM degradation.
- **Modulation of Notch Signaling:** Upregulation of DLL4, HEY1, and HEYL suggests heightened Notch signaling activity, which is critical for embryonic cardiovascular development and cell fate decisions.
- **Vascular and Cardiac Remodeling:** Coordinated expression of NKX2-5, TIE1, and NOS3 may influence heart formation and blood vessel stability. TIE1 specifically inhibits angiopoietin 1 signaling to regulate angiogenesis, while NOS3 produces nitric oxide, a mediator of neurotransmission and antitumoral activities.

**Potential Impacts on Human Health and Disease**

Based on the provided gene details, the coordinated upregulation of this cluster is associated with the following clinical implications:

- **Oncogenesis and Metastasis:** The cluster contains multiple genes associated with malignancy, including AXIN2 (colorectal cancer, breast cancer, neuroblastoma), BMP4 (human cancers), TGFBR2 (various tumors), and TWIST1 (overexpressed in multiple human cancers, promoting metastasis). The involvement of SNAI1 and SNAI2 further supports a profile of increased metastatic potential.
- **Cardiovascular Pathologies:** Mutations or dysregulation in these genes are linked to atrial fibrillation (AXIN2, NPPA, JGA5), primary pulmonary hypertension (BMPR2), supravalvular aortic stenosis (ELN), and coronary spasm (NOS3).
- **Developmental Malformations:** The cluster is linked to various congenital defects, including brachydactyly (BMP2), orofacial cleft and microphthalmia (BMP4), atrial septal defects and tetralogy of Fallot (NKX2-5), and syndromic microphthalmia type 9 (STRA6).
- **Connective Tissue Disorders:** Dysregulation of the ELN and EMILIN1 components may contribute to conditions such as autosomal dominant cutis laxa or Marfan Syndrome (TGFBR2).
