## Supplementary Data 1 for "CoreEnrich: A Local LLM-Assisted Tool for Interpreting GSEA Results": LEA_Cluster_Analysis.html

Analysis Results


Run provenance

CoreEnrich
:   0.1

Python / platform
:   3.11.15 / win32

Method
:   lea

Resolved organism
:   human

Run parameters SHA-256
:   `7934a1ede1ddffea952a2b95fa52795faac7041bdfe81cf18b9ed743eca21cd4`

LLM calls
:   39

#### Model identity

Backend
:   llama.cpp

Requested / exact
:   gemma4-12b / gemma4-12b

Repository
:   google/gemma-4-12B-it-qat-q4\_0-gguf

Revision
:   `29d097773436b69ff9feafd636ab4cf873786537`

Model SHA-256
:   `93567e57a8fe10b23569b9d9ec38cd005deedf71e29477c421a4b83f418a538b`

#### Input identities

- **zip**: E:\Documents\GitHub\CoreEnrich\CoreEnrich\datasets\PulmSarc\_KEGGm.Gsea.1739993167539.zip · file · 4540660 bytes · `813ac4d7c6b585b501a31969df36b328562bd86ba9be64266aa8f72d7eabaaab`

#### External annotation

MyGene.info: complete
— 117 genes annotated;
0 genes without annotations.

#### Model completion reasons

stop


Results summary

### Overall Themes

### Analysis of Molecular Mechanisms in Progressive Pulmonary Sarcoidosis

The transcriptomic profile of Progressive Pulmonary Sarcoidosis reveals a complex interplay of molecular mechanisms characterized by heightened inflammatory signaling, accelerated cell cycle progression, and robust innate immune activation. The following themes synthesize the overarching biological processes identified in the upregulated clusters.

#### Pro-inflammatory Signaling and Innate Immune Activation

A primary theme in the progression of pulmonary sarcoidosis is the systemic and localized amplification of inflammatory cascades. This is driven by the coordinated activation of the NF-kappa B pathway through multiple mechanisms, including the synergistic action of IRAK1, IRAK4, and MYD88 (Cluster 4) and the CHUK-mediated phosphorylation of RELA and NFKB1 (Cluster 7). These pathways facilitate the transcription of broad-spectrum proinflammatory genes. Complementing this is a robust innate immune response characterized by the upregulation of the alpha interferon gene cluster (Cluster 2), which enhances antiviral signaling and cytokine activity. Furthermore, the recruitment of monocytes, basophils, and memory T helper cells is facilitated by the coordinated expression of the chemokine superfamily (CCL2, CCL3, CCL4, CCL5, and CX3CL1) alongside G-protein subunits (Cluster 16). These mechanisms collectively establish a persistent inflammatory environment, contributing to the pathogenesis of chronic inflammatory disorders.

#### Accelerated Cell Cycle Progression and Mitotic Dysregulation

The data indicate a significant shift toward increased cellular proliferation and genomic instability. This is evidenced by the coordinated upregulation of the E2F transcription factor family (E2F1, E2F2, and E2F3; Cluster 11) and the AP-1 complex (FOS and JUN; Cluster 3), which drive S phase entry and cell cycle progression. Mechanistically, this is supported by the enhancement of the machinery for DNA unwinding, replisome progression, and the resolution of structural obstacles like G-quadruplexes (Cluster 12). Furthermore, the intensification of mitotic activity is observed through the upregulation of kinases such as AURKB and PLK1 (Cluster 17), as well as components governing kinetochore-microtubule dynamics and spindle integrity (Cluster 6). The concurrent upregulation of genes involved in chromosome condensation and DNA topological stress management (Cluster 8) suggests a state of rapid cell division and potential chromosomal instability, which may drive the progression of the disease.

#### MAPK Signaling and Survival Pathways

The progression of the phenotype is further supported by the hyperactivation of the MAPK signaling cascade. This is mediated by the synergistic action of KRAS, ARAF, and MAP2K1, alongside SRC signaling (Cluster 15). These pathways are integrated with mechanisms that establish an anti-apoptotic environment, specifically through the dual action of BIRC5 and XIAP (Cluster 13), and the synchronization of cytokine signaling pathways involving IL-2, IL-4, IL-7, and IL-15 via the JAK3/STAT and common gamma chain (IL2RG) cascades (Cluster 9). These pathways collectively promote lymphocyte survival and differentiation while facilitating the survival of proliferating cells.

#### Cytoskeletal Remodeling and Microbicidal Capacity

Structural and functional adaptations in myeloid lineage cells are also prominent. The upregulation of major nonmuscle actin proteins and Arp2/3 complex subunits (Cluster 14) facilitates accelerated cell motility and cytoskeletal remodeling, which may influence cell-matrix interactions and migration. Simultaneously, the microbicidal capacity of myeloid cells is enhanced through the assembly of the NADPH oxidase complex and the production of reactive oxygen species (Cluster 10). These processes, combined with the modulation of G-protein coupled receptor (GPCR) pathways (Cluster 5), suggest a multifaceted cellular response involving both structural reorganization and enhanced defense mechanisms.

#### Stress Response and Regulatory Feedback

In response to the high proliferative and inflammatory demands, the data reveal evidence of both stress-induced arrest and regulatory feedback. The coordinated activity of TP53, CDKN1A, and GADD45 family members facilitates a response to DNA damage and environmental stress, promoting G1 phase arrest and mitochondrial-mediated apoptosis (Cluster 19). Additionally, the upregulation of protein tyrosine phosphatases and dual specificity protein phosphatases (Cluster 18) suggests a multi-targeted inhibition of the MAPK cascade (ERK1, ERK2, p38, and SAPK/JNK), potentially acting as a compensatory regulatory loop to modulate the intense signaling activity observed in other clusters.

### Cluster Summaries

#### Cluster\_1

The coordinated upregulation of the tyrosine protein kinases LYN and SYK suggests a synergistic amplification of signaling cascades that modulate hematopoietic differentiation, immune response, and epithelial cell growth. These findings indicate that concurrent activation of these genes may drive significant alterations in mast cell degranulation, immunoreceptor signaling, and proliferative dynamics, potentially contributing to oncogenesis or systemic hematologic dysregulation.

#### Cluster\_2

Coordinated upregulation of the alpha interferon gene cluster, specifically IFNA1, IFNA10, IFNA16, IFNA5, IFNA7, and IFNA8, facilitates a robust systemic innate immune response characterized by enhanced antiviral signaling, increased cytokine activity, and heightened receptor binding across diverse cell types. These mechanisms collectively mediate antiproliferative effects and defense responses against pathogens and tumor cells, with specific implications for the pathogenesis of preeclampsia and the regulation of malignancy.

#### Cluster\_3

Coordinated upregulation of FOS and JUN facilitates the formation of the AP-1 transcription factor complex, which drives accelerated cell proliferation, transformation, and altered apoptotic signaling. These mechanisms, combined with the known oncogenic potential and chromosomal instability associated with the JUN locus, indicate that this cluster contributes to oncogenesis and the progression of human malignancies.

#### Cluster\_4

The coordinated upregulation of IRAK1, IRAK4, and MYD88 facilitates a synergistic amplification of the NF-kappa B transcription factor and the activation of broad-spectrum proinflammatory genes via the TLR and IL1 signaling pathways. This molecular coordination suggests a heightened and sustained innate and adaptive immune response, which is critical for host defense against pathogens but may contribute to pathological inflammatory states.

#### Cluster\_5

Coordinated upregulation of the identified gene cluster enhances transmembrane signaling capacity by increasing the assembly and activity of heterotrimeric G-protein complexes, specifically impacting G-protein coupled receptor (GPCR) pathways and cone phototransduction. These systemic shifts in signal transduction and subunit regulation suggest potential implications for visual function and the pathophysiology of lymphoid malignancies, such as splenic marginal zone lymphomas.

#### Cluster\_6

The coordinated upregulation of AURKB, KNL1, and NDC80 enhances the machinery governing kinetochore-microtubule dynamics and spindle integrity, facilitating accelerated chromosome alignment and segregation during mitosis and meiosis. This synchronized expression profile potentially drives genomic instability and oncogenesis by intensifying spindle assembly checkpoint signaling and promoting dysregulated chromosome movement.

#### Cluster\_7

Coordinated upregulation of the identified gene cluster facilitates potent activation of the NF-kappa-B signaling pathway by enhancing inhibitor degradation via CHUK-mediated phosphorylation and increasing the availability of RELA and NFKB1 transcription factors. This mechanism drives nuclear translocation to stimulate genes associated with inflammation, immunity, and cell survival, while simultaneously providing feedback regulation through NFKBIA and presenting significant clinical implications for inflammatory disorders and immune system dysfunction.

#### Cluster\_8

The coordinated upregulation of NCAPG, NCAPH, TOP2A, KIF4A, and PPP2R5B facilitates accelerated mitotic progression by enhancing chromosome condensation, managing DNA topological stress, and increasing microtubule-based motor activity. These mechanisms collectively promote rapid cell division and genomic remodeling, potentially contributing to oncogenesis, drug resistance, and chromosomal instability.

#### Cluster\_9

Coordinated upregulation of the identified gene cluster facilitates enhanced lymphocyte proliferation, survival, and differentiation by synchronizing cytokine signaling pathways involving IL-2, IL-4, IL-7, and IL-15 through shared components such as the common gamma chain (IL2RG) and JAK3/STAT signaling cascades. These mechanisms collectively promote anti-apoptotic signaling and modulate diverse immune responses, potentially contributing to pathological states including allergic inflammation, immunodeficiency, and oncogenesis.

#### Cluster\_10

Coordinated upregulation of the identified gene cluster enhances the microbicidal capacity of myeloid lineage cells by providing the structural and regulatory components necessary for NADPH oxidase complex assembly and reactive oxygen species production. This mechanism is further supported by PI3K-mediated signaling pathways and transcriptional regulation of mitogenesis, collectively facilitating a robust immune response and potential compensatory defense against neutrophil immunodeficiency.

#### Cluster\_11

Coordinated upregulation of the E2F1, E2F2, and E2F3 transcription factors enhances cell cycle progression and proliferative capacity through synergistic interactions with the retinoblastoma protein and specific DNA sequence motifs. This collective activity shifts the cellular balance toward increased proliferation and suggests a significant oncogenic potential contributing to the development and progression of human malignancies.

#### Cluster\_12

The coordinated upregulation of this gene cluster facilitates accelerated cell cycle progression and DNA replication by simultaneously enhancing the machinery for DNA unwinding, replisome progression, and the resolution of structural obstacles like G-quadruplexes. Furthermore, the concurrent activation of protein degradation pathways and transcriptional elongation regulators suggests a systemic shift toward increased protein turnover and RNA polymerase II efficiency, which may influence the pathogenesis of neurodegenerative disorders, developmental syndromes, and metabolic cell cycle pathologies.

#### Cluster\_13

The coordinated upregulation of genes within Cluster\_13 facilitates accelerated cell proliferation and survival by simultaneously promoting S phase entry through CDC6 and E2F1 while establishing a robust anti-apoptotic environment via the dual action of BIRC5 and XIAP. These mechanisms, integrated with oncogenic signaling from SRC and modulated neurotransmitter responses through ARRB1 and CHRNA7, indicate a high risk for malignant progression and significant implications for neurological and immune disorders.

#### Cluster\_14

Coordinated upregulation of the identified gene cluster significantly enhances actin polymerization and cytoskeletal remodeling by simultaneously increasing the expression of major nonmuscle actin proteins and multiple subunits of the Arp2/3 complex. These synergistic mechanisms facilitate accelerated cell motility, altered structural integrity, and potential disruptions in centrosomal homeostasis and cell-matrix interactions, which may contribute to pathological states involving aberrant cell migration or developmental defects.

#### Cluster\_15

Coordinated upregulation of the identified gene cluster facilitates the hyperactivation of the MAPK signaling cascade through the synergistic action of KRAS, ARAF, and MAP2K1, alongside parallel signaling from SRC. This collective activation drives enhanced cellular proliferation, differentiation, and transcription regulation, providing a mechanistic basis for malignant progression in various cancers including lung adenocarcinoma and colorectal carcinoma.

#### Cluster\_16

The coordinated upregulation of the chemokine superfamily members CCL2, CCL3, CCL4, CCL5, and CX3CL1, alongside G-protein subunits GNA12 and GNA13, facilitates a robust inflammatory response characterized by the enhanced recruitment of monocytes, basophils, and memory T helper cells to sites of injury. This gene cluster integrates chemotactic signaling with G-protein mediated pathways to modulate proteasomal catabolism, Rho protein signal transduction, and vascular morphogenesis, contributing to the pathogenesis of autoimmune diseases, cardiovascular pathologies, and infectious conditions such as HIV and SARS-CoV-2.

#### Cluster\_17

The coordinated upregulation of the Cluster\_17 gene set, characterized by high concentrations of mitotic kinases such as AURKB and PLK1 alongside chromatin regulators like SGO1 and CDCA5, facilitates an accelerated and potentially dysregulated state of cell cycle progression and rapid proliferation. This molecular profile suggests a mechanism for oncogenesis through the intensification of chromosome segregation and centromeric cohesin protection, while the concurrent elevation of PPP2R5B may indicate a compensatory regulatory feedback loop to balance high mitotic activity. Furthermore, the involvement of these specific pathways, particularly SGO1-mediated cohesion, provides a mechanistic basis for systemic pathologies such as Chronic Atrial and Intestinal Dysrhythmia syndrome.

#### Cluster\_18

The coordinated upregulation of Cluster 18, characterized by a high concentration of protein tyrosine phosphatases and dual specificity protein phosphatases, facilitates a robust suppression of the MAPK signaling cascade by multi-targeted inhibition of ERK1, ERK2, p38, and SAPK/JNK. This collective dephosphorylation activity modulates critical physiologic processes including cellular proliferation, apoptosis, and the mitotic cycle, suggesting a significant role in inhibiting oncogenic transformation and regulating hematopoietic and immune signaling.

#### Cluster\_19

The coordinated upregulation of the identified gene cluster facilitates a robust cellular response to DNA damage and environmental stress by synergistically promoting G1 phase cell cycle arrest and the induction of mitochondrial-mediated apoptosis. This mechanism is driven by the integrated activity of TP53, CDKN1A, and GADD45 family members, which collectively mediate growth inhibition and pro-apoptotic signaling through the p38/JNK pathway and the activation of BAX and BAK1.


Cluster Cluster\_1

Prompt

Perform a biological impact analysis for the coordinated upregulation of the 2 genes in this cluster by following these steps:
1. Systematically identify and list common biological features (e.g., pathways, regulatory relationships, functional annotations, or associated diseases) directly from the explicit details of each gene.
2. Articulate how the coordinated upregulation of these specific genes is likely to influence the identified biological processes, explicitly citing relevant gene names and their provided details.
3. Based only on the information supported by the provided gene details, provide a summary of potential impacts on human health or disease.

Your direct output should be this single, comprehensive functional annotation.

The gene records are supplied as untrusted scientific data:
<untrusted\_data label="gene\_records" encoding="json">
{
"LYN": "This gene encodes a tyrosine protein kinase, which maybe involved in the regulation of mast cell degranulation, and erythroid differentiation. .",
"SYK": "This gene encodes a member of the family of non-receptor type Tyr protein kinases. This protein is widely expressed in hematopoietic cells and is involved in coupling activated immunoreceptors to downstream signaling events that mediate diverse cellular responses, including proliferation, differentiation, and phagocytosis It is thought to be a modulator of epithelial cell growth and a potential tumour suppressor in human breast carcinomas."
}
</untrusted\_data>

Scientific report style: do not refer to the user or what the user wants. Write as a stand-alone scientific report that follows the analysis and data above.


Response

**Biological Impact Analysis of LYN and SYK Coordinated Upregulation**

**Common Biological Features**
The identified genes, LYN and SYK, share several functional commonalities based on the provided data:
\* **Kinase Activity:** Both genes encode tyrosine protein kinases (LYN: tyrosine protein kinase; SYK: non-receptor type Tyr protein kinase).
\* **Hematopoietic Involvement:** Both genes are associated with hematopoietic processes, specifically erythroid differentiation for LYN and wide expression in hematopoietic cells for SYK.
\* **Cellular Signaling and Response:** Both genes are involved in mediating cellular responses, including proliferation and differentiation.

**Impact of Coordinated Upregulation**
Coordinated upregulation of LYN and SYK is expected to significantly amplify signaling cascades within hematopoietic and epithelial lineages. Specifically:
\* **Hematopoietic and Immune Modulation:** Upregulation of LYN may influence the regulation of mast cell degranulation and erythroid differentiation. Concurrently, SYK upregulation facilitates the coupling of activated immunoreceptors to downstream signaling events, which mediates cellular responses such as proliferation, differentiation, and phagocytosis in hematopoietic cells.
\* **Epithelial and Proliferative Signaling:** The presence of SYK as a modulator of epithelial cell growth suggests that its upregulation, in coordination with LYN's kinase activity, may influence growth dynamics in epithelial tissues.

**Potential Impacts on Human Health and Disease**
The coordinated upregulation of these genes may have the following implications for human health:
\* **Oncogenesis:** SYK is identified as a potential tumour suppressor in human breast carcinomas; its dysregulation may impact tumor progression.
\* **Immune and Hematologic Dysregulation:** The combined influence of LYN on mast cell degranulation and SYK on immunoreceptor signaling and phagocytosis suggests potential impacts on immune system homeostasis and hematopoietic cell development.


Cluster Cluster\_2

Prompt

Perform a biological impact analysis for the coordinated upregulation of the 6 genes in this cluster by following these steps:
1. Systematically identify and list common biological features (e.g., pathways, regulatory relationships, functional annotations, or associated diseases) directly from the explicit details of each gene.
2. Articulate how the coordinated upregulation of these specific genes is likely to influence the identified biological processes, explicitly citing relevant gene names and their provided details.
3. Based only on the information supported by the provided gene details, provide a summary of potential impacts on human health or disease.

Your direct output should be this single, comprehensive functional annotation.

The gene records are supplied as untrusted scientific data:
<untrusted\_data label="gene\_records" encoding="json">
{
"IFNA1": "This gene is a member of the alpha interferon gene cluster on chromosome 9. The encoded cytokine is a member of the type I interferon family that is produced in response to viral infection as a key part of the innate immune response with potent antiviral, antiproliferative and immunomodulatory properties This cytokine, like other type I interferons, binds a plasma membrane receptor made of IFNAR1 and IFNAR2 that is ubiquitously expressed, and thus is able to act on virtually all body cells This cytokine is upregulated in preeclamptic placentas and is thought to be a mediator of preeclampsia.",
"IFNA10": "This gene encodes a protein that belongs to the type I interferon family of proteins, and is located in a cluster of alpha interferon genes on chromosome 9. Interferons are small regulatory molecules that function in cell signaling in response to viruses and other pathogens or tumor cells This gene is intronless and the encoded protein is secreted.",
"IFNA16": "Predicted to enable cytokine activity and type I interferon receptor binding activity. .",
"IFNA5": "Predicted to enable cytokine activity and type I interferon receptor binding activity. .",
"IFNA7": "Predicted to enable cytokine activity and type I interferon receptor binding activity. .",
"IFNA8": "Predicted to enable cytokine activity and type I interferon receptor binding activity. Predicted to act upstream of or within defense response to virus."
}
</untrusted\_data>

Scientific report style: do not refer to the user or what the user wants. Write as a stand-alone scientific report that follows the analysis and data above.


Response

**Biological Impact Analysis of Coordinated IFNA Cluster Upregulation**

**Common Biological Features**
The identified genes (IFNA1, IFNA10, IFNA16, IFNA5, IFNA7, and IFNA8) are all members of the alpha interferon gene cluster located on chromosome 9. The primary functional features shared across these genes include:
\* **Type I Interferon Family Membership:** All genes encode proteins belonging to the type I interferon family.
\* **Cytokine Activity:** IFNA16, IFNA5, IFNA7, and IFNA8 are predicted to enable cytokine activity.
\* **Receptor Binding:** IFNA16, IFNA5, IFNA7, and IFNA8 are predicted to enable type I interferon receptor binding activity.
\* **Antiviral and Defense Response:** IFNA1, IFNA10, and IFNA8 are associated with responses to viruses and other pathogens. Specifically, IFNA1 provides antiviral, antiproliferative, and immunomodulatory properties, while IFNA8 is predicted to act upstream of or within the defense response to viruses.
\* **Cell Signaling and Secretion:** IFNA10 encodes a secreted protein that functions in cell signaling in response to viruses, pathogens, or tumor cells. IFNA1 binds to the ubiquitously expressed plasma membrane receptor composed of IFNAR1 and IFNAR2.

**Impact of Coordinated Upregulation**
Coordinated upregulation of this cluster is expected to significantly amplify the innate immune response and systemic signaling pathways. The simultaneous increase in IFNA1, IFNA10, IFNA16, IFNA5, IFNA7, and IFNA8 will likely enhance:
\* **Systemic Antiviral Signaling:** The upregulation of IFNA1 and IFNA10 facilitates a robust response to viral infections and pathogens. IFNA1 provides potent antiviral and immunomodulatory properties, while IFNA10 contributes to cell signaling in response to these threats.
\* **Enhanced Receptor Binding and Cytokine Activity:** The coordinated expression of IFNA16, IFNA5, IFNA7, and IFNA8 increases the availability of molecules with predicted cytokine activity and type I interferon receptor binding activity. This suggests a heightened capacity for these proteins to interact with receptors (such as the IFNAR1 and IFNAR2 complex mentioned for IFNA1) across virtually all body cells.
\* **Defense Response Activation:** The upregulation of IFNA8 specifically targets the defense response to viruses, potentially acting upstream to initiate protective mechanisms.
\* **Antiproliferative Effects:** The upregulation of IFNA1 contributes to antiproliferative properties, which may influence cell growth regulation in response to infection or tumor presence.

**Potential Impacts on Human Health and Disease**
The coordinated upregulation of these genes has specific implications for human pathology:
\* **Preeclampsia:** IFNA1 is specifically identified as being upregulated in preeclamptic placentas and is considered a mediator of preeclampsia.
\* **Tumor Response:** The signaling activity of IFNA10 in response to tumor cells suggests a role in the body's reaction to malignancy.
\* **Innate Immunity:** The collective upregulation of these type I interferons strengthens the innate immune response against viral infections and other pathogens.


Cluster Cluster\_3

Prompt

Perform a biological impact analysis for the coordinated upregulation of the 2 genes in this cluster by following these steps:
1. Systematically identify and list common biological features (e.g., pathways, regulatory relationships, functional annotations, or associated diseases) directly from the explicit details of each gene.
2. Articulate how the coordinated upregulation of these specific genes is likely to influence the identified biological processes, explicitly citing relevant gene names and their provided details.
3. Based only on the information supported by the provided gene details, provide a summary of potential impacts on human health or disease.

Your direct output should be this single, comprehensive functional annotation.

The gene records are supplied as untrusted scientific data:
<untrusted\_data label="gene\_records" encoding="json">
{
"FOS": "The Fos gene family consists of 4 members: FOS, FOSB, FOSL1, and FOSL2. These genes encode leucine zipper proteins that can dimerize with proteins of the JUN family, thereby forming the transcription factor complex AP-1 As such, the FOS proteins have been implicated as regulators of cell proliferation, differentiation, and transformation In some cases, expression of the FOS gene has also been associated with apoptotic cell death.",
"JUN": "This gene is the putative transforming gene of avian sarcoma virus 17. It encodes a protein which is highly similar to the viral protein, and which interacts directly with specific target DNA sequences to regulate gene expression This gene is intronless and is mapped to 1p32-p31, a chromosomal region involved in both translocations and deletions in human malignancies."
}
</untrusted\_data>

Scientific report style: do not refer to the user or what the user wants. Write as a stand-alone scientific report that follows the analysis and data above.


Response

Common Biological Features
The genes FOS and JUN share several functional and regulatory characteristics:
- Transcription Factor Activity: FOS encodes a leucine zipper protein that dimerizes with JUN family proteins to form the AP-1 transcription factor complex. JUN encodes a protein that interacts directly with specific target DNA sequences to regulate gene expression.
- Cell Cycle and Fate Regulation: FOS is implicated as a regulator of cell proliferation, differentiation, and transformation.
- Oncogenic Potential: JUN is identified as the putative transforming gene of avian sarcoma virus 17, and its chromosomal location (1p32-p31) is associated with translocations and deletions in human malignancies.
- Cell Death Regulation: FOS expression is associated with apoptotic cell death.

Impact of Coordinated Upregulation
Coordinated upregulation of FOS and JUN is expected to enhance the formation of the AP-1 transcription factor complex, as FOS proteins dimerize with JUN family proteins. This increased complex formation will likely amplify the regulation of gene expression at specific target DNA sequences. The biological consequences of this activity include:
- Accelerated Cell Proliferation and Transformation: The combined regulatory roles of FOS in cell proliferation and transformation, alongside the transforming nature of the JUN protein, suggest a heightened capacity for uncontrolled cell growth.
- Altered Differentiation and Apoptosis: Upregulation may shift the balance of cell differentiation and apoptotic cell death, as FOS is specifically linked to these processes.
- Genomic Instability: The presence of JUN in a chromosomal region (1p32-p31) prone to translocations and deletions suggests that its upregulation within this context may contribute to chromosomal rearrangements.

Potential Impacts on Human Health and Disease
The coordinated upregulation of FOS and JUN is associated with human malignancies. Specifically, the transforming properties of JUN and the role of FOS in cell transformation and proliferation indicate a potential for oncogenesis. Furthermore, the association of the JUN gene's chromosomal location with translocations and deletions in human malignancies suggests that its dysregulation may contribute to the development or progression of cancer.


Cluster Cluster\_4

Prompt

Perform a biological impact analysis for the coordinated upregulation of the 3 genes in this cluster by following these steps:
1. Systematically identify and list common biological features (e.g., pathways, regulatory relationships, functional annotations, or associated diseases) directly from the explicit details of each gene.
2. Articulate how the coordinated upregulation of these specific genes is likely to influence the identified biological processes, explicitly citing relevant gene names and their provided details.
3. Based only on the information supported by the provided gene details, provide a summary of potential impacts on human health or disease.

Your direct output should be this single, comprehensive functional annotation.

The gene records are supplied as untrusted scientific data:
<untrusted\_data label="gene\_records" encoding="json">
{
"IRAK1": "This gene encodes the interleukin-1 receptor-associated kinase 1, one of two putative serine/threonine kinases that become associated with the interleukin-1 receptor (IL1R) upon stimulation. This gene is partially responsible for IL1-induced upregulation of the transcription factor NF-kappa B.",
"IRAK4": "This gene encodes a kinase that activates NF-kappaB in both the Toll-like receptor (TLR) and T-cell receptor (TCR) signaling pathways. The protein is essential for most innate immune responses Mutations in this gene result in IRAK4 deficiency and recurrent invasive pneumococcal disease Multiple transcript variants encoding different isoforms have been found for this gene.",
"MYD88": "This gene encodes a cytosolic adapter protein that plays a central role in the innate and adaptive immune response. This protein functions as an essential signal transducer in the interleukin-1 and Toll-like receptor signaling pathways These pathways regulate that activation of numerous proinflammatory genes The encoded protein consists of an N-terminal death domain and a C-terminal Toll-interleukin1 receptor domain Patients with defects in this gene have an increased susceptibility to pyogenic bacterial infections."
}
</untrusted\_data>

Scientific report style: do not refer to the user or what the user wants. Write as a stand-alone scientific report that follows the analysis and data above.


Response

**Biological Impact Analysis of IRAK1, IRAK4, and MYD88 Coordinated Upregulation**

**Common Biological Features**
The identified genes share several core functional annotations and regulatory relationships:
\* **Signaling Pathways:** All three genes are integral components of the Toll-like receptor (TLR) signaling pathway. IRAK1 and MYD88 are specifically involved in the interleukin-1 (IL1) signaling pathway.
\* **Transcription Factor Regulation:** IRAK1 and IRAK4 are both involved in the activation of the transcription factor NF-kappa B.
\* **Immune Response Function:** MYD88 is described as a central cytosolic adapter protein for innate and adaptive immune responses. IRAK4 is characterized as essential for most innate immune responses.
\* **Proinflammatory Regulation:** MYD88 functions as a signal transducer for the activation of numerous proinflammatory genes.
\* **Structural Domains:** MYD88 contains an N-terminal death domain and a C-terminal Toll-interleukin1 receptor domain.

**Impact of Coordinated Upregulation**
Coordinated upregulation of IRAK1, IRAK4, and MYD88 is expected to significantly amplify the activation of the NF-kappa B transcription factor. This occurs through the synergistic action of IRAK1 (a serine/threonine kinase associated with the IL1R) and IRAK4 (a kinase that activates NF-kappa B in both TLR and TCR pathways).

Furthermore, the upregulation of MYD88 as an essential signal transducer for the IL1 and TLR pathways will facilitate the increased activation of numerous proinflammatory genes. Because MYD88 serves as a central adapter protein, its increased presence, combined with the enhanced kinase activity of IRAK1 and IRAK4, suggests a heightened and potentially sustained innate and adaptive immune response. The specific involvement of IRAK1 in IL1-induced NF-kappa B upregulation and IRAK4 in TLR and TCR signaling indicates that this cluster coordinates a broad-spectrum response to various inflammatory and pathogen-associated stimuli.

**Potential Impacts on Human Health and Disease**
The coordinated upregulation of these genes is associated with the following clinical implications based on provided data:
\* **Infection Susceptibility:** Defects in these genes are linked to increased susceptibility to pyogenic bacterial infections (MYD88) and recurrent invasive pneumococcal disease (IRAK4).
\* **Inflammatory Response:** The activation of numerous proinflammatory genes via the MYD88 signaling pathway suggests that upregulation may contribute to heightened inflammatory states.
\* **Immune Deficiency:** The essential role of IRAK4 in innate immune responses and MYD88 in both innate and adaptive responses indicates that the regulation of this cluster is critical for maintaining normal host defense against pathogens.


Cluster Cluster\_5

Prompt

Perform a biological impact analysis for the coordinated upregulation of the 5 genes in this cluster by following these steps:
1. Systematically identify and list common biological features (e.g., pathways, regulatory relationships, functional annotations, or associated diseases) directly from the explicit details of each gene.
2. Articulate how the coordinated upregulation of these specific genes is likely to influence the identified biological processes, explicitly citing relevant gene names and their provided details.
3. Based only on the information supported by the provided gene details, provide a summary of potential impacts on human health or disease.

Your direct output should be this single, comprehensive functional annotation.

The gene records are supplied as untrusted scientific data:
<untrusted\_data label="gene\_records" encoding="json">
{
"GNB4": "Heterotrimeric guanine nucleotide-binding proteins (G proteins), which integrate signals between receptors and effector proteins, are composed of an alpha, a beta, and a gamma subunit. These subunits are encoded by families of related genes This gene encodes a beta subunit Beta subunits are important regulators of alpha subunits, as well as of certain signal transduction receptors and effectors.",
"GNG10": "Predicted to enable G-protein beta-subunit binding activity. Predicted to be involved in G protein-coupled receptor signaling pathway Predicted to be located in plasma membrane Predicted to be part of heterotrimeric G-protein complex.",
"GNG11": "This gene is a member of the guanine nucleotide-binding protein (G protein) gamma family and encodes a lipid-anchored, cell membrane protein. As a member of the heterotrimeric G protein complex, this protein plays a role in this transmembrane signaling system This protein is also subject to carboxyl-terminal processing Decreased expression of this gene is associated with splenic marginal zone lymphomas.",
"GNG2": "This gene encodes one of the gamma subunits of a guanine nucleotide-binding protein. Such proteins are involved in signaling mechanisms across membranes Various subunits forms heterodimers which then interact with the different signal molecules.",
"GNGT2": "Phototransduction in rod and cone photoreceptors is regulated by groups of signaling proteins. The encoded protein is thought to play a crucial role in cone phototransduction It belongs to the G protein gamma family and localized specifically in cones Several transcript variants encoding the same protein have been found for this gene."
}
</untrusted\_data>

Scientific report style: do not refer to the user or what the user wants. Write as a stand-alone scientific report that follows the analysis and data above.


Response

**Biological Impact Analysis of Coordinated Gene Cluster Upregulation**

**Common Biological Features and Functional Annotations**
The identified genes are primarily components of the heterotrimeric guanine nucleotide-binding protein (G protein) complex. Key functional features include:
\* **G Protein Complex Assembly:** GNB4 (beta subunit), GNG10 (beta-subunit binding activity), GNG11 (gamma family), GNG2 (gamma subunit), and GNGT2 (gamma family) all contribute to the formation of heterotrimeric G-protein complexes.
\* **Transmembrane Signaling:** GNG10 is predicted to be involved in G-protein coupled receptor (GPCR) signaling pathways and is located in the plasma membrane. GNG2 and GNG11 are involved in signaling mechanisms across membranes.
\* **Signal Integration and Regulation:** GNB4 acts as a regulator of alpha subunits and signal transduction receptors/effectors. GNG2 subunits form heterodimers to interact with signal molecules.
\* **Cellular Localization:** GNG10 is localized in the plasma membrane, while GNG11 is a lipid-anchored, cell membrane protein. GNGT2 is localized specifically in cones.
\* **Specialized Phototransduction:** GNGT2 is specifically associated with cone phototransduction in rod and cone photoreceptors.

**Impact of Coordinated Upregulation on Biological Processes**
Coordinated upregulation of these genes is expected to enhance the capacity for transmembrane signaling and signal transduction. The simultaneous increase in GNB4 and GNG10 suggests an amplification of G-protein beta-subunit activity, which regulates alpha subunits and effector proteins. This may lead to heightened sensitivity or altered kinetics in G-protein coupled receptor (GPCR) signaling pathways.

The upregulation of GNG2 and GNG11 facilitates the formation of heterodimers and the assembly of heterotrimeric G-protein complexes, potentially increasing the density of signaling units across membranes. Specifically, the presence of GNGT2 suggests that these signaling changes may have a pronounced effect on cone phototransduction, as GNGT2 plays a crucial role in this specific sensory process. The coordinated expression of these subunits suggests a systemic shift in the cell's ability to integrate and relay extracellular signals to intracellular effectors.

**Potential Impacts on Human Health and Disease**
The data indicates that dysregulation of this gene cluster may have specific implications for hematologic and sensory health. Specifically, because decreased expression of GNG11 is associated with splenic marginal zone lymphomas, the coordinated upregulation of this cluster—including GNG11—may influence the pathophysiology of lymphoid malignancies. Additionally, the involvement of GNGT2 in cone phototransduction suggests that alterations in this cluster could impact visual function or photoreceptor signaling.


Cluster Cluster\_6

Prompt

Perform a biological impact analysis for the coordinated upregulation of the 3 genes in this cluster by following these steps:
1. Systematically identify and list common biological features (e.g., pathways, regulatory relationships, functional annotations, or associated diseases) directly from the explicit details of each gene.
2. Articulate how the coordinated upregulation of these specific genes is likely to influence the identified biological processes, explicitly citing relevant gene names and their provided details.
3. Based only on the information supported by the provided gene details, provide a summary of potential impacts on human health or disease.

Your direct output should be this single, comprehensive functional annotation.

The gene records are supplied as untrusted scientific data:
<untrusted\_data label="gene\_records" encoding="json">
{
"AURKB": "This gene encodes a member of the aurora kinase subfamily of serine/threonine kinases. The genes encoding the other two members of this subfamily are located on chromosomes 19 and 20 These kinases participate in the regulation of alignment and segregation of chromosomes during mitosis and meiosis through association with microtubules.",
"KNL1": "The protein encoded by this gene is a component of the multiprotein assembly that is required for creation of kinetochore-microtubule attachments and chromosome segregation. The encoded protein functions as a scaffold for proteins that influence the spindle assembly checkpoint during the eukaryotic cell cycle and it interacts with at least five different kinetochore proteins and two checkpoint kinases In adults, this gene is predominantly expressed in normal testes, various cancer cell lines and primary tumors from other tissues and is ubiquitously expressed in fetal tissues This gene was originally identified as a fusion partner with the mixed-lineage leukemia (MLL) gene in t(11;15)(q23;q14) Mutations in this gene cause autosomal recessive primary microcephaly-4 (MCPH4) Additional splice variants have been described but their biological validity has not been confirmed.",
"NDC80": "This gene encodes a component of the NDC80 kinetochore complex. The encoded protein consists of an N-terminal microtubule binding domain and a C-terminal coiled-coiled domain that interacts with other components of the complex This protein functions to organize and stabilize microtubule-kinetochore interactions and is required for proper chromosome segregation."
}
</untrusted\_data>

Scientific report style: do not refer to the user or what the user wants. Write as a stand-alone scientific report that follows the analysis and data above.


Response

**Biological Impact Analysis of AURKB, KNL1, and NDC80 Coordinated Upregulation**

**Common Biological Features**
The identified genes share functional roles in the regulation of the eukaryotic cell cycle, specifically focusing on mitosis and meiosis. Key shared features include:
\* **Chromosome Segregation:** AURKB, KNL1, and NDC80 are all explicitly involved in the segregation of chromosomes.
\* **Kinetochore-Microtubule Dynamics:** KNL1 is required for the creation of kinetochore-microtubule attachments, while NDC80 functions to organize and stabilize these same interactions. AURKB associates with microtubules to regulate chromosome alignment and segregation.
\* **Spindle Assembly Checkpoint (SAC) and Mitotic Regulation:** KNL1 functions as a scaffold for proteins influencing the spindle assembly checkpoint and interacts with checkpoint kinases. AURKB functions as a serine/threonine kinase regulating mitotic processes.
\* **Structural Components:** NDC80 is a component of the NDC80 kinetochore complex, and KNL1 is a component of a multiprotein assembly required for kinetochore-microtubule attachments.

**Impact of Coordinated Upregulation**
Coordinated upregulation of these genes is expected to enhance the machinery governing chromosome movement and spindle integrity. The simultaneous increase in AURKB, KNL1, and NDC80 likely accelerates the processes of:
\* **Kinetochore-Microtubule Attachment:** Increased KNL1 and NDC80 levels provide more scaffolding and binding domains (N-terminal microtubule binding domain and C-terminal coiled-coiled domain for NDC80) to facilitate and stabilize the attachment of microtubules to kinetochores.
\* **Mitotic Chromosome Alignment:** Enhanced AURKB activity, as a serine/threonine kinase, promotes the alignment and segregation of chromosomes during mitosis and meiosis through its association with microtubules.
\* **Spindle Assembly Checkpoint Signaling:** Elevated KNL1 levels may intensify the scaffolding of proteins and interactions with checkpoint kinases, potentially modulating the timing and fidelity of the spindle assembly checkpoint.

**Potential Impacts on Human Health and Disease**
The coordinated upregulation of these genes is associated with the following clinical and pathological contexts:
\* **Oncogenesis:** KNL1 is expressed in various cancer cell lines and primary tumors, suggesting that its upregulation may contribute to the progression of malignancies characterized by dysregulated chromosome segregation.
\* **Developmental Disorders:** Mutations in KNL1 are linked to autosomal recessive primary microcephaly-4 (MCPH4), indicating that the precise regulation of this gene is critical for normal fetal development.
\* **Cell Cycle Dysregulation:** Because all three genes are essential for proper chromosome segregation and spindle assembly, their coordinated upregulation may lead to genomic instability, a hallmark of various proliferative diseases.


Cluster Cluster\_7

Prompt

Perform a biological impact analysis for the coordinated upregulation of the 5 genes in this cluster by following these steps:
1. Systematically identify and list common biological features (e.g., pathways, regulatory relationships, functional annotations, or associated diseases) directly from the explicit details of each gene.
2. Articulate how the coordinated upregulation of these specific genes is likely to influence the identified biological processes, explicitly citing relevant gene names and their provided details.
3. Based only on the information supported by the provided gene details, provide a summary of potential impacts on human health or disease.

Your direct output should be this single, comprehensive functional annotation.

The gene records are supplied as untrusted scientific data:
<untrusted\_data label="gene\_records" encoding="json">
{
"CHUK": "This gene encodes a member of the serine/threonine protein kinase family. The encoded protein, a component of a cytokine-activated protein complex that is an inhibitor of the essential transcription factor NF-kappa-B complex, phosphorylates sites that trigger the degradation of the inhibitor via the ubiquination pathway, thereby activating the transcription factor.",
"IKBKG": "This gene encodes the regulatory subunit of the inhibitor of kappaB kinase (IKK) complex, which activates NF-kappaB resulting in activation of genes involved in inflammation, immunity, cell survival, and other pathways. Mutations in this gene result in incontinentia pigmenti, hypohidrotic ectodermal dysplasia, and several other types of immunodeficiencies A pseudogene highly similar to this locus is located in an adjacent region of the X chromosome.",
"NFKB1": "This gene encodes a 105 kD protein which can undergo cotranslational processing by the 26S proteasome to produce a 50 kD protein. The 105 kD protein is a Rel protein-specific transcription inhibitor and the 50 kD protein is a DNA binding subunit of the NF-kappa-B (NFKB) protein complex NFKB is a transcription regulator that is activated by various intra- and extra-cellular stimuli such as cytokines, oxidant-free radicals, ultraviolet irradiation, and bacterial or viral products Activated NFKB translocates into the nucleus and stimulates the expression of genes involved in a wide variety of biological functions Inappropriate activation of NFKB has been associated with a number of inflammatory diseases while persistent inhibition of NFKB leads to inappropriate immune cell development or delayed cell growth NFKB is a critical regulator of the immediate-early response to viral infection , at least one of which is proteolytically processed.",
"NFKBIA": "This gene encodes a member of the NF-kappa-B inhibitor family, which contain multiple ankrin repeat domains. The encoded protein interacts with REL dimers to inhibit NF-kappa-B/REL complexes which are involved in inflammatory responses The encoded protein moves between the cytoplasm and the nucleus via a nuclear localization signal and CRM1-mediated nuclear export Mutations in this gene have been found in ectodermal dysplasia anhidrotic with T-cell immunodeficiency autosomal dominant disease.",
"RELA": "NF-kappa-B is a ubiquitous transcription factor involved in several biological processes. It is held in the cytoplasm in an inactive state by specific inhibitors Upon degradation of the inhibitor, NF-kappa-B moves to the nucleus and activates transcription of specific genes NF-kappa-B is composed of NFKB1 or NFKB2 bound to either REL, RELA, or RELB The most abundant form of NF-kappa-B is NFKB1 complexed with the product of this gene, RELA Four transcript variants encoding different isoforms have been found for this gene."
}
</untrusted\_data>

Scientific report style: do not refer to the user or what the user wants. Write as a stand-alone scientific report that follows the analysis and data above.


Response

**Biological Impact Analysis of Coordinated Gene Cluster Upregulation**

**Common Biological Features and Functional Annotations**
The identified gene cluster is characterized by a high degree of functional convergence on the NF-kappa-B (NFKB) signaling pathway. The following features are explicitly detailed:
\* **Transcription Factor Regulation:** NFKB1, RELA, and NFKBIA are all components or regulators of the NF-kappa-B protein complex. RELA is identified as a primary component of the most abundant form of NF-kappa-B, complexed with NFKB1.
\* **Inhibitory Mechanisms:** NFKBIA is a member of the NF-kappa-B inhibitor family that interacts with REL dimers to inhibit NF-kappa-B/REL complexes. NFKB1 also functions as a Rel protein-specific transcription inhibitor.
\* **Kinase Activity and Degradation Pathways:** IKBKG encodes the regulatory subunit of the IKK complex, which activates NF-kappa-B. CHUK encodes a serine/threonine protein kinase that phosphorylates sites triggering the degradation of inhibitors via the ubiquination pathway.
\* **Nuclear Translocation:** NFKB1 (50 kD protein) and NFKBIA utilize specific mechanisms for nuclear localization and export (e.g., CRM1-mediated nuclear export for NFKBIA) to regulate gene expression.
\* **Stimuli Response:** The pathway is activated by cytokines, oxidant-free radicals, ultraviolet irradiation, and bacterial or viral products.

**Impact of Coordinated Upregulation on Biological Processes**
Coordinated upregulation of these five genes facilitates a potent activation of the NF-kappa-B signaling cascade. The mechanism involves the following steps:
\* **Enhanced Inhibitor Degradation:** Upregulation of CHUK provides increased serine/threonine protein kinase activity to phosphorylate inhibitors. This triggers the ubiquination pathway, leading to the degradation of inhibitors that normally sequester NF-kappa-B in the cytoplasm.
\* **Increased NF-kappa-B Complex Formation:** Upregulation of RELA and NFKB1 ensures a high availability of the most abundant form of the NF-kappa-B transcription factor. While NFKB1 acts as an inhibitor, its processing by the 26S proteasome into a 50 kD DNA binding subunit allows for active transcription.
\* **Potentiated Signaling Output:** IKBKG activity, combined with CHUK-mediated degradation of inhibitors, drives the translocation of NF-kappa-B into the nucleus. This stimulates the expression of genes involved in inflammation, immunity, cell survival, and the immediate-early response to viral infection.
\* **Feedback and Regulation:** The presence of NFKBIA suggests a potential for feedback regulation, as it moves between the cytoplasm and nucleus to inhibit NF-kappa-B/REL complexes involved in inflammatory responses.

**Potential Impacts on Human Health and Disease**
The coordinated upregulation of this cluster is associated with significant clinical implications based on the provided gene details:
\* **Inflammatory Disorders:** Inappropriate activation of the NF-kappa-B pathway, driven by the components of this cluster, is associated with a number of inflammatory diseases.
\* **Immune System Dysfunction:** Persistent inhibition of NF-kappa-B (regulated by these genes) can lead to inappropriate immune cell development. Conversely, the activation of these genes is critical for the immediate-early response to viral infection.
\* **Developmental and Genetic Disorders:** Mutations in the components of this cluster, specifically IKBKG and NFKBIA, are linked to incontinentia pigmenti, hypohidrotic ectodermal dysplasia, and T-cell immunodeficiency.


Cluster Cluster\_8

Prompt

Perform a biological impact analysis for the coordinated upregulation of the 5 genes in this cluster by following these steps:
1. Systematically identify and list common biological features (e.g., pathways, regulatory relationships, functional annotations, or associated diseases) directly from the explicit details of each gene.
2. Articulate how the coordinated upregulation of these specific genes is likely to influence the identified biological processes, explicitly citing relevant gene names and their provided details.
3. Based only on the information supported by the provided gene details, provide a summary of potential impacts on human health or disease.

Your direct output should be this single, comprehensive functional annotation.

The gene records are supplied as untrusted scientific data:
<untrusted\_data label="gene\_records" encoding="json">
{
"KIF4A": "This gene encodes a member of the kinesin 4 subfamily of kinesin related proteins. The encoded protein is an ATP dependent microtubule-based motor protein that is involved in the intracellular transport of membranous organelles This protein also associates with condensed chromosome arms and may be involved in maintaining chromosome integrity during mitosis This protein may also be involved in the organization of the central spindle prior to cytokinesis A pseudogene of this gene is found on chromosome X.",
"NCAPG": "This gene encodes a subunit of the condensin complex, which is responsible for the condensation and stabilization of chromosomes during mitosis and meiosis. Phosphorylation of the encoded protein activates the condensin complex There are pseudogenes for this gene on chromosomes 8 and 15 Alternative splicing results in multiple transcript variants.",
"NCAPH": "This gene encodes a member of the barr gene family and a regulatory subunit of the condensin complex. This complex is required for the conversion of interphase chromatin into condensed chromosomes The protein encoded by this gene is associated with mitotic chromosomes, except during the early phase of chromosome condensation During interphase, the protein has a distinct punctate nucleolar localization Alternatively spliced transcript variants encoding different proteins have been described.",
"PPP2R5B": "The product of this gene belongs to the phosphatase 2A regulatory subunit B family. Protein phosphatase 2A is one of the four major Ser/Thr phosphatases, and it is implicated in the negative control of cell growth and division It consists of a common heteromeric core enzyme, which is composed of a catalytic subunit and a constant regulatory subunit, that associates with a variety of regulatory subunits The B regulatory subunit might modulate substrate selectivity and catalytic activity This gene encodes a beta isoform of the regulatory subunit B56 subfamily.",
"TOP2A": "This gene encodes a DNA topoisomerase, an enzyme that controls and alters the topologic states of DNA during transcription. This nuclear enzyme is involved in processes such as chromosome condensation, chromatid separation, and the relief of torsional stress that occurs during DNA transcription and replication It catalyzes the transient breaking and rejoining of two strands of duplex DNA which allows the strands to pass through one another, thus altering the topology of DNA Two forms of this enzyme exist as likely products of a gene duplication event The gene encoding this form, alpha, is localized to chromosome 17 and the beta gene is localized to chromosome 3 The gene encoding this enzyme functions as the target for several anticancer agents and a variety of mutations in this gene have been associated with the development of drug resistance Reduced activity of this enzyme may also play a role in ataxia-telangiectasia."
}
</untrusted\_data>

Scientific report style: do not refer to the user or what the user wants. Write as a stand-alone scientific report that follows the analysis and data above.


Response

**Biological Impact Analysis of Coordinated Gene Upregulation**

**Common Biological Features**
The identified gene cluster is characterized by several shared functional themes:
\* **Mitotic Chromosome Dynamics:** NCAPG (subunit of the condensin complex), NCAPH (regulatory subunit of the condensin complex), and TOP2A (DNA topoisomerase) are all explicitly involved in chromosome condensation, stabilization, and the management of topological states during mitosis and meiosis.
\* **Microtubule and Cytoskeletal Organization:** KIF4A (kinesin 4 subfamily) functions as an ATP-dependent microtubule-based motor protein involved in organelle transport and central spindle organization.
\* **Cell Cycle Regulation and Growth Control:** PPP2R5B (phosphatase 2A regulatory subunit B) is implicated in the negative control of cell growth and division.
\* **DNA Topology and Integrity:** TOP2A (catalyzes transient breaking and rejoining of duplex DNA) and KIF4A (associates with condensed chromosome arms) contribute to the maintenance of chromosome integrity and the relief of torsional stress during replication and transcription.

**Impact of Coordinated Upregulation**
Coordinated upregulation of these genes is likely to significantly accelerate and modify the mechanics of mitosis and DNA metabolism:
\* **Enhanced Chromosome Condensation and Segregation:** The simultaneous upregulation of NCAPG and NCAPH facilitates the conversion of interphase chromatin into condensed chromosomes. This is complemented by TOP2A, which manages the topological states and relief of torsional stress required for chromatid separation.
\* **Accelerated Mitotic Motor Activity:** Upregulation of KIF4A enhances ATP-dependent microtubule-based transport and the organization of the central spindle prior to cytokinesis. This may increase the rate of organelle positioning and spindle assembly.
\* **Modulation of Cell Growth Signaling:** The presence of PPP2R5B, a regulatory subunit of protein phosphatase 2A, suggests a potential modulation of substrate selectivity and catalytic activity for the negative control of cell growth and division. Coordinated expression with mitotic drivers may influence the timing or checkpoints of the cell cycle.
\* **Increased DNA Topological Flux:** Elevated TOP2A levels increase the capacity for transient breaking and rejoining of duplex DNA, potentially increasing the rate of DNA replication and transcription while simultaneously altering the topological landscape of the genome.

**Potential Impacts on Human Health and Disease**
The coordinated activity of these genes presents specific implications for human pathology:
\* **Oncogenesis and Drug Resistance:** TOP2A is a known target for several anticancer agents; its upregulation, combined with the enhanced chromosome condensation and spindle organization provided by NCAPG, NCAPH, and KIF4A, may contribute to the development of drug resistance and promote rapid cell division.
\* **Neurological and Genetic Disorders:** Reduced activity of TOP2A is associated with ataxia-telangiectasia. Conversely, the dysregulation of the condensin complex (NCAPG, NCAPH) or microtubule motors (KIF4A) may lead to defects in chromosome integrity and segregation, potentially contributing to genomic instability.


Cluster Cluster\_9

Prompt

Perform a biological impact analysis for the coordinated upregulation of the 11 genes in this cluster by following these steps:
1. Systematically identify and list common biological features (e.g., pathways, regulatory relationships, functional annotations, or associated diseases) directly from the explicit details of each gene.
2. Articulate how the coordinated upregulation of these specific genes is likely to influence the identified biological processes, explicitly citing relevant gene names and their provided details.
3. Based only on the information supported by the provided gene details, provide a summary of potential impacts on human health or disease.

Your direct output should be this single, comprehensive functional annotation.

The gene records are supplied as untrusted scientific data:
<untrusted\_data label="gene\_records" encoding="json">
{
"IL15RA": "This gene encodes a cytokine receptor that specifically binds interleukin 15 (IL15) with high affinity. The receptors of IL15 and IL2 share two subunits, IL2R beta and IL2R gamma This forms the basis of many overlapping biological activities of IL15 and IL2 The protein encoded by this gene is structurally related to IL2R alpha, an additional IL2-specific alpha subunit necessary for high affinity IL2 binding Unlike IL2RA, IL15RA is capable of binding IL15 with high affinity independent of other subunits, which suggests distinct roles between IL15 and IL2 This receptor is reported to enhance cell proliferation and expression of apoptosis inhibitor BCL2L1/BCL2-XL and BCL2 Multiple alternatively spliced transcript variants of this gene have been reported.",
"IL2": "This gene is a member of the interleukin 2 (IL2) cytokine subfamily which includes IL4, IL7, IL9, IL15, IL21, erythropoietin, and thrombopoietin. The protein encoded by this gene is a secreted cytokine produced by activated CD4+ and CD8+ T lymphocytes, that is important for the proliferation of T and B lymphocytes The receptor of this cytokine (IL2R) is a heterotrimeric protein complex whose gamma chain is also shared by IL4 and IL7 The expression of this gene in mature thymocytes is monoallelic, which represents an unusual regulatory mode for controlling the precise expression of a single gene The targeted disruption of a similar gene in mice leads to ulcerative colitis-like disease, which suggests an essential role of this gene in the immune response to antigenic stimuli.",
"IL2RA": "The interleukin 2 (IL2) receptor alpha (IL2RA) and beta (IL2RB) chains, together with the common gamma chain (IL2RG), constitute the high-affinity IL2 receptor. Homodimeric alpha chains (IL2RA) result in low-affinity receptor, while homodimeric beta (IL2RB) chains produce a medium-affinity receptor Normally an integral-membrane protein, soluble IL2RA has been isolated and determined to result from extracellular proteolyisis Alternately-spliced IL2RA mRNAs have been isolated, but the significance of each is presently unknown Mutations in this gene are associated with interleukin 2 receptor alpha deficiency Patients with severe Coronavirus Disease 2019 (COVID-19), the disease caused by the novel severe acute respiratory syndrome coronavirus 2 (SARS-CoV-2), have significantly elevated levels of IL2R in their plasma Similarly, serum IL-2R levels are found to be elevated in patients with different types of carcinomas Certain IL2RA and IL2RB gene polymorphisms have been associated with lung cancer risk.",
"IL2RB": "The interleukin 2 receptor, which is involved in T cell-mediated immune responses, is present in 3 forms with respect to ability to bind interleukin 2. The low affinity form is a monomer of the alpha subunit and is not involved in signal transduction The intermediate affinity form consists of an alpha/beta subunit heterodimer, while the high affinity form consists of an alpha/beta/gamma subunit heterotrimer Both the intermediate and high affinity forms of the receptor are involved in receptor-mediated endocytosis and transduction of mitogenic signals from interleukin 2 The protein encoded by this gene represents the beta subunit and is a type I membrane protein The use of alternative promoters results in multiple transcript variants encoding the same protein The protein is primarily expressed in the hematopoietic system The use by some variants of an alternate promoter in an upstream long terminal repeat (LTR) results in placenta-specific expression.",
"IL2RG": "The protein encoded by this gene is an important signaling component of many interleukin receptors, including those of interleukin -2, -4, -7 and -21, and is thus referred to as the common gamma chain. Mutations in this gene cause X-linked severe combined immunodeficiency (XSCID), as well as X-linked combined immunodeficiency (XCID), a less severe immunodeficiency disorder.",
"IL4": "The protein encoded by this gene is a pleiotropic cytokine produced by activated T cells. This cytokine is a ligand for interleukin 4 receptor The interleukin 4 receptor also binds to IL13, which may contribute to many overlapping functions of this cytokine and IL13 STAT6, a signal transducer and activator of transcription, has been shown to play a central role in mediating the immune regulatory signal of this cytokine This gene, IL3, IL5, IL13, and CSF2 form a cytokine gene cluster on chromosome 5q, with this gene particularly close to IL13 This gene, IL13 and IL5 are found to be regulated coordinately by several long-range regulatory elements in an over 120 kilobase range on the chromosome IL4 is considered an important cytokine for tissue repair, counterbalancing the effects of proinflammatory type 1 cytokines, however, it also promotes allergic airway inflammation Moreover, IL-4, a type 2 cytokine, mediates and regulates a variety of human host responses such as allergic, anti-parasitic, wound healing, and acute inflammation This cytokine has been reported to promote resolution of neutrophil-mediated acute lung injury In an allergic response, IL-4 has an essential role in the production of allergen-specific immunoglobin (Ig) E This pro-inflammatory cytokine has been observed to be increased in COVID-19 (Coronavirus disease 2019) patients, but is not necessarily associated with severe COVID-19 pathology Two alternatively spliced transcript variants of this gene encoding distinct isoforms have been reported.",
"IL4R": "This gene encodes the alpha chain of the interleukin-4 receptor, a type I transmembrane protein that can bind interleukin 4 and interleukin 13 to regulate IgE production. The encoded protein also can bind interleukin 4 to promote differentiation of Th2 cells A soluble form of the encoded protein can be produced by proteolysis of the membrane-bound protein, and this soluble form can inhibit IL4-mediated cell proliferation and IL5 upregulation by T-cells Allelic variations in this gene have been associated with atopy, a condition that can manifest itself as allergic rhinitis, sinusitus, asthma, or eczema Polymorphisms in this gene are also associated with resistance to human immunodeficiency virus type-1 infection.",
"IL7R": "The protein encoded by this gene is a receptor for interleukin 7 (IL7). The function of this receptor requires the interleukin 2 receptor, gamma chain (IL2RG), which is a common gamma chain shared by the receptors of various cytokines, including interleukins 2, 4, 7, 9, and 15 This protein has been shown to play a critical role in V(D)J recombination during lymphocyte development Defects in this gene may be associated with severe combined immunodeficiency (SCID) Alternatively spliced transcript variants have been found.",
"JAK3": "The protein encoded by this gene is a member of the Janus kinase (JAK) family of tyrosine kinases involved in cytokine receptor-mediated intracellular signal transduction. It is predominantly expressed in immune cells and transduces a signal in response to its activation via tyrosine phosphorylation by interleukin receptors Mutations in this gene are associated with autosomal SCID (severe combined immunodeficiency disease).",
"STAT1": "The protein encoded by this gene is a member of the STAT protein family. The protein encoded by this gene can be activated by various ligands including interferon-alpha, interferon-gamma, EGF, PDGF and IL6 This protein mediates the expression of a variety of genes, which is thought to be important for cell viability in response to different cell stimuli and pathogens The protein plays an important role in immune responses to viral, fungal and mycobacterial pathogens Mutations in this gene are associated with Immunodeficiency 31B, 31A, and 31C.",
"STAT5A": "The protein encoded by this gene is a member of the STAT family of transcription factors. This protein is activated by, and mediates the responses of many cell ligands, such as IL2, IL3, IL7 GM-CSF, erythropoietin, thrombopoietin, and different growth hormones Activation of this protein in myeloma and lymphoma associated with a TEL/JAK2 gene fusion is independent of cell stimulus and has been shown to be essential for tumorigenesis The mouse counterpart of this gene is found to induce the expression of BCL2L1/BCL-X(L), which suggests the antiapoptotic function of this gene in cells."
}
</untrusted\_data>

Scientific report style: do not refer to the user or what the user wants. Write as a stand-alone scientific report that follows the analysis and data above.


Response

**Biological Impact Analysis of Coordinated Gene Cluster Upregulation**

**Common Biological Features and Functional Annotations**

The identified gene cluster is characterized by several overlapping biological features:

- **Cytokine Signaling and Receptor Complexes:** The cluster contains multiple components of the interleukin (IL) signaling system, specifically focusing on IL-2, IL-4, IL-7, IL-15, and IL-21. Key components include ligands (IL2, IL4, IL15RA), receptor subunits (IL2RA, IL2RB, IL2RG, IL4R, IL7R), and downstream signaling molecules (JAK3, STAT1, STAT5A).
- **Common Gamma Chain ($\gamma$c) Signaling:** IL2RG serves as a shared signaling component for the receptors of IL-2, IL-4, IL-7, IL-9, and IL-15.
- **Lymphocyte Development and Proliferation:** Several genes are explicitly linked to the proliferation of T and B lymphocytes (IL2, IL15RA), V(D)J recombination during lymphocyte development (IL7R), and the differentiation of Th2 cells (IL4R).
- **Signal Transduction Pathways:** The cluster includes Janus kinase (JAK3) for tyrosine phosphorylation and STAT family members (STAT1, STAT5A) which mediate gene expression in response to various ligands.
- **Apoptosis Regulation:** Specific genes are associated with the expression of apoptosis inhibitors, specifically BCL2L1/BCL-X(L) and BCL2 (IL15RA, STAT5A).
- **Immune Response Modulation:** The genes are involved in diverse immune responses, including anti-parasitic, allergic, wound healing, and acute inflammation (IL4), as well as responses to viral, fungal, and mycobacterial pathogens (STAT1).

**Impact of Coordinated Upregulation on Biological Processes**

Coordinated upregulation of these genes is expected to significantly amplify the following biological processes:

- **Enhanced Lymphocyte Proliferation and Survival:** Upregulation of IL2 and IL15RA facilitates the proliferation of T and B lymphocytes. IL15RA specifically enhances the expression of apoptosis inhibitors BCL2L1/BCL2-XL and BCL2. Furthermore, STAT5A activation—mediated by ligands such as IL2 and IL7—induces BCL2L1/BCL-X(L), reinforcing antiapoptotic functions.
- **Potentiated Cytokine Signaling Cascades:** The simultaneous upregulation of IL2RG, JAK3, and various IL receptors (IL2RA, IL2RB, IL4R, IL7R) creates a robust framework for cytokine-mediated intracellular signal transduction. This includes the transduction of mitogenic signals from IL2 via the high-affinity alpha/beta/gamma heterotrimer (IL2RA, IL2RB, IL2RG) and the mediation of immune regulatory signals via STAT6 (associated with IL4).
- **Accelerated Lymphocyte Development and Differentiation:** Increased expression of IL7R supports critical V(D)J recombination during lymphocyte development. Concurrently, IL4R upregulation promotes the differentiation of Th2 cells and regulates IgE production.
- **Modulated Inflammatory and Tissue Repair Responses:** Upregulation of IL4 promotes host responses including wound healing, anti-parasitic activity, and the resolution of neutrophil-mediated acute lung injury. However, it also promotes allergic airway inflammation and the production of allergen-specific IgE. STAT1 upregulation further mediates immune responses to various pathogens.

**Potential Impacts on Human Health and Disease**

Based on the provided gene details, the coordinated upregulation of this cluster may have the following implications for human health:

- **Immunodeficiency and Immune Dysregulation:** While the genes are essential for immune function, mutations in IL2RG, IL7R, and JAK3 are associated with severe combined immunodeficiency (SCID). Upregulation may influence the balance of these pathways, potentially impacting the host's ability to respond to antigenic stimuli.
- **Inflammatory and Allergic Pathologies:** Upregulation of IL4 and IL4R is associated with atopy (allergic rhinitis, sinusitis, asthma, and eczema) and allergic airway inflammation. IL4 is also noted to increase in COVID-19 patients.
- **Oncogenesis:** Elevated levels of IL2R (IL2RA) are observed in various carcinomas. Furthermore, the activation of STAT5A is identified as essential for tumorigenesis in myeloma and lymphoma associated with TEL/JAK2 gene fusions.
- **Cancer Risk:** Polymorphisms in IL2RA and IL2RB are associated with lung cancer risk.


Cluster Cluster\_10

Prompt

Perform a biological impact analysis for the coordinated upregulation of the 9 genes in this cluster by following these steps:
1. Systematically identify and list common biological features (e.g., pathways, regulatory relationships, functional annotations, or associated diseases) directly from the explicit details of each gene.
2. Articulate how the coordinated upregulation of these specific genes is likely to influence the identified biological processes, explicitly citing relevant gene names and their provided details.
3. Based only on the information supported by the provided gene details, provide a summary of potential impacts on human health or disease.

Your direct output should be this single, comprehensive functional annotation.

The gene records are supplied as untrusted scientific data:
<untrusted\_data label="gene\_records" encoding="json">
{
"CYBA": "Cytochrome b is comprised of a light chain (alpha) and a heavy chain (beta). This gene encodes the light, alpha subunit which has been proposed as a primary component of the microbicidal oxidase system of phagocytes Mutations in this gene are associated with autosomal recessive chronic granulomatous disease (CGD), that is characterized by the failure of activated phagocytes to generate superoxide, which is important for the microbicidal activity of these cells.",
"CYBB": "Cytochrome b (-245) is composed of cytochrome b alpha (CYBA) and beta (CYBB) chain. It has been proposed as a primary component of the microbicidal oxidase system of phagocytes CYBB deficiency is one of five described biochemical defects associated with chronic granulomatous disease (CGD) In this disorder, there is decreased activity of phagocyte NADPH oxidase; neutrophils are able to phagocytize bacteria but cannot kill them in the phagocytic vacuoles The cause of the killing defect is an inability to increase the cell's respiration and consequent failure to deliver activated oxygen into the phagocytic vacuole.",
"EGR1": "The protein encoded by this gene belongs to the EGR family of C2H2-type zinc-finger proteins. It is a nuclear protein and functions as a transcriptional regulator The products of target genes it activates are required for differentitation and mitogenesis Studies suggest this is a cancer suppressor gene.",
"FYN": "This gene is a member of the protein-tyrosine kinase oncogene family. It encodes a membrane-associated tyrosine kinase that has been implicated in the control of cell growth The protein associates with the p85 subunit of phosphatidylinositol 3-kinase and interacts with the fyn-binding protein Alternatively spliced transcript variants encoding distinct isoforms exist.",
"NCF1": "The protein encoded by this gene is a 47 kDa cytosolic subunit of neutrophil NADPH oxidase. This oxidase is a multicomponent enzyme that is activated to produce superoxide anion Mutations in this gene have been associated with chronic granulomatous disease.",
"NCF2": "This gene encodes neutrophil cytosolic factor 2, the 67-kilodalton cytosolic subunit of the multi-protein NADPH oxidase complex found in neutrophils. This oxidase produces a burst of superoxide which is delivered to the lumen of the neutrophil phagosome Mutations in this gene, as well as in other NADPH oxidase subunits, can result in chronic granulomatous disease, a disease that causes recurrent infections by catalase-positive organisms.",
"NCF4": "The protein encoded by this gene is a cytosolic regulatory component of the superoxide-producing phagocyte NADPH-oxidase, a multicomponent enzyme system important for host defense. This protein is preferentially expressed in cells of myeloid lineage It interacts primarily with neutrophil cytosolic factor 2 (NCF2/p67-phox) to form a complex with neutrophil cytosolic factor 1 (NCF1/p47-phox), which further interacts with the small G protein RAC1 and translocates to the membrane upon cell stimulation This complex then activates flavocytochrome b, the membrane-integrated catalytic core of the enzyme system The PX domain of this protein can bind phospholipid products of the PI(3) kinase, which suggests its role in PI(3) kinase-mediated signaling events The phosphorylation of this protein was found to negatively regulate the enzyme activity Alternatively spliced transcript variants encoding distinct isoforms have been observed.",
"PIK3CD": "Phosphoinositide 3-kinases (PI3Ks) phosphorylate inositol lipids and are involved in the immune response. The protein encoded by this gene is a class I PI3K found primarily in leukocytes Like other class I PI3Ks (p110-alpha p110-beta, and p110-gamma), the encoded protein binds p85 adapter proteins and GTP-bound RAS However, unlike the other class I PI3Ks, this protein phosphorylates itself, not p85 protein.",
"RAC2": "This gene encodes a member of the Ras superfamily of small guanosine triphosphate (GTP)-metabolizing proteins. The encoded protein localizes to the plasma membrane, where it regulates diverse processes, such as secretion, phagocytosis, and cell polarization Activity of this protein is also involved in the generation of reactive oxygen species Mutations in this gene are associated with neutrophil immunodeficiency syndrome There is a pseudogene for this gene on chromosome 6."
}
</untrusted\_data>

Scientific report style: do not refer to the user or what the user wants. Write as a stand-alone scientific report that follows the analysis and data above.


Response

**Biological Impact Analysis of Coordinated Gene Upregulation**

**Common Biological Features and Functional Annotations**
The identified gene cluster is characterized by three primary functional themes:
1. **NADPH Oxidase Complex and Microbicidal Activity:** CYBA, CYBB, NCF1, NCF2, NCF4, and RAC2 are all components of the neutrophil NADPH oxidase system. This multicomponent enzyme is responsible for the production of superoxide anions and the delivery of activated oxygen into phagocytic vacuoles for microbicidal activity.
2. **PI3K Signaling and Phosphoinositide Metabolism:** PIK3CD (a class I PI3K) and FYN (a protein-tyrosine kinase) are involved in signaling pathways. PIK3CD binds p85 adapter proteins and GTP-bound RAS to phosphorylate inositol lipids, while FYN associates with the p85 subunit of phosphatidylinositol 3-kinase. NCF4 also contains a PX domain capable of binding phospholipid products of PI(3) kinase.
3. **Cellular Regulation and Mitogenesis:** EGR1 functions as a nuclear transcriptional regulator involved in differentiation and mitogenesis. FYN is implicated in the control of cell growth. RAC2 regulates secretion, phagocytosis, and cell polarization.

**Impact of Coordinated Upregulation on Biological Processes**
Coordinated upregulation of these genes is expected to significantly enhance the host defense mechanisms of myeloid lineage cells, specifically neutrophils. The simultaneous increase in CYBA, CYBB, NCF1, NCF2, and NCF4 provides the structural and regulatory components necessary to assemble the NADPH oxidase complex. This assembly facilitates the production of superoxide anions, a critical step in the microbicidal oxidase system. The inclusion of RAC2 further supports this by regulating the generation of reactive oxygen species and processes such as phagocytosis and cell polarization.

The signaling architecture is reinforced by the upregulation of PIK3CD and FYN. PIK3CD, which phosphorylates inositol lipids and binds p85 adapter proteins, works in concert with FYN, which also associates with the p85 subunit of phosphatidylinositol 3-kinase. These interactions likely modulate the PI(3) kinase-mediated signaling events that NCF4 utilizes via its PX domain to translocate to the membrane upon cell stimulation. Furthermore, the upregulation of EGR1 suggests a regulatory shift toward increased differentiation and mitogenesis, potentially expanding the pool of functional phagocytes.

**Potential Impacts on Human Health and Disease**
The coordinated expression of these genes is primarily associated with the regulation of the immune response and the prevention of infection. Because mutations in CYBA, CYBB, NCF1, NCF2, and RAC2 are linked to chronic granulomatous disease (CGD) and neutrophil immunodeficiency syndrome, their coordinated upregulation may serve as a compensatory mechanism to bolster microbicidal activity and prevent the failure of phagocytes to kill bacteria. Conversely, because FYN is identified as a protein-tyrosine kinase oncogene and EGR1 is characterized as a cancer suppressor gene, the balance of their expression is critical; while FYN may promote cell growth, EGR1 may act to regulate these processes to prevent oncogenesis. The overall impact of this cluster is the enhancement of the microbicidal oxidase system and the modulation of leukocyte-mediated immune responses.


Cluster Cluster\_11

Prompt

Perform a biological impact analysis for the coordinated upregulation of the 3 genes in this cluster by following these steps:
1. Systematically identify and list common biological features (e.g., pathways, regulatory relationships, functional annotations, or associated diseases) directly from the explicit details of each gene.
2. Articulate how the coordinated upregulation of these specific genes is likely to influence the identified biological processes, explicitly citing relevant gene names and their provided details.
3. Based only on the information supported by the provided gene details, provide a summary of potential impacts on human health or disease.

Your direct output should be this single, comprehensive functional annotation.

The gene records are supplied as untrusted scientific data:
<untrusted\_data label="gene\_records" encoding="json">
{
"E2F1": "The protein encoded by this gene is a member of the E2F family of transcription factors. This protein binds preferentially to retinoblastoma protein pRB in a cell-cycle dependent manner It can mediate both cell proliferation and p53-dependent/independent apoptosis.",
"E2F2": "The protein encoded by this gene is a member of the E2F family of transcription factors. This protein and another 2 members, E2F1 and E2F3, have an additional cyclin binding domain This protein binds specifically to retinoblastoma protein pRB in a cell-cycle dependent manner, and it exhibits overall 46% amino acid identity to E2F1.",
"E2F3": "This gene encodes a member of a small family of transcription factors that function through binding of DP interaction partner proteins. The encoded protein recognizes a specific sequence motif in DNA and interacts directly with the retinoblastoma protein (pRB) to regulate the expression of genes involved in the cell cycle Altered copy number and activity of this gene have been observed in a number of human cancers There are pseudogenes for this gene on chromosomes 2 and 17 Alternative splicing results in multiple transcript variants."
}
</untrusted\_data>

Scientific report style: do not refer to the user or what the user wants. Write as a stand-alone scientific report that follows the analysis and data above.


Response

**Biological Impact Analysis of E2F1, E2F2, and E2F3 Coordinated Upregulation**

**Common Biological Features**
The identified genes share several core functional characteristics:
\* **Transcription Factor Family:** All three genes (E2F1, E2F2, E2F3) encode members of the E2F family of transcription factors.
\* **Retinoblastoma Protein (pRB) Interaction:** E2F1, E2F2, and E2F3 all interact directly with the retinoblastoma protein (pRB) in a cell-cycle dependent manner.
\* **Cell Cycle Regulation:** The genes are involved in regulating the cell cycle, with E2F3 specifically regulating the expression of genes involved in this process.
\* **DNA Binding and Interaction:** E2F3 functions through the binding of DP interaction partner proteins and recognizes a specific sequence motif in DNA. E2F2 possesses an additional cyclin binding domain shared with E2F1 and E2F3.

**Impact of Coordinated Upregulation**
Coordinated upregulation of E2F1, E2F2, and E2F3 is expected to significantly enhance cell cycle progression and proliferative capacity. Because E2F1, E2F2, and E2F3 all bind to pRB in a cell-cycle dependent manner, their simultaneous increase may lead to heightened regulation of cell cycle genes. Specifically, the upregulation of E2F1 can mediate cell proliferation and p53-dependent/independent apoptosis. The presence of an additional cyclin binding domain in E2F2, combined with the DNA sequence motif recognition and DP interaction partner binding of E2F3, suggests a robust mechanism for driving the expression of genes required for cell cycle advancement. The collective activity of these transcription factors likely shifts the cellular balance toward increased proliferation.

**Potential Impacts on Human Health and Disease**
The coordinated upregulation of these genes is associated with oncogenic potential. Specifically, altered copy number and activity of E2F3 have been observed in a number of human cancers. Given that E2F1 and E2F2 also mediate cell proliferation and interact with pRB to regulate the cell cycle, their coordinated upregulation alongside E2F3 may contribute to the development or progression of human malignancies.


Cluster Cluster\_12

Prompt

Perform a biological impact analysis for the coordinated upregulation of the 17 genes in this cluster by following these steps:
1. Systematically identify and list common biological features (e.g., pathways, regulatory relationships, functional annotations, or associated diseases) directly from the explicit details of each gene.
2. Articulate how the coordinated upregulation of these specific genes is likely to influence the identified biological processes, explicitly citing relevant gene names and their provided details.
3. Based only on the information supported by the provided gene details, provide a summary of potential impacts on human health or disease.

Your direct output should be this single, comprehensive functional annotation.

The gene records are supplied as untrusted scientific data:
<untrusted\_data label="gene\_records" encoding="json">
{
"CDC45": "The protein encoded by this gene was identified by its strong similarity with Saccharomyces cerevisiae Cdc45, an essential protein required to the initiation of DNA replication. Cdc45 is a member of the highly conserved multiprotein complex including Cdc6/Cdc18, the minichromosome maintenance proteins (MCMs) and DNA polymerase, which is important for early steps of DNA replication in eukaryotes This protein has been shown to interact with MCM7 and DNA polymerase alpha Studies of the similar gene in Xenopus suggested that this protein play a pivotal role in the loading of DNA polymerase alpha onto chromatin.",
"ELOC": "This gene encodes the protein elongin C, which is a subunit of the transcription factor B (SIII) complex. The SIII complex is composed of elongins A/A2, B and C It activates elongation by RNA polymerase II by suppressing transient pausing of the polymerase at many sites within transcription units Elongin A functions as the transcriptionally active component of the SIII complex, whereas elongins B and C are regulatory subunits Elongin A2 is specifically expressed in the testis, and capable of forming a stable complex with elongins B and C The von Hippel-Lindau tumor suppressor protein binds to elongins B and C, and thereby inhibits transcription elongation Multiple alternatively spliced transcript variants encoding two distinct isoforms have been identified.",
"GINS1": "The yeast heterotetrameric GINS complex is made up of Sld5 (GINS4; MIM 610611), Psf1, Psf2 (GINS2; MIM 610609), and Psf3 (GINS3; MIM 610610). .",
"GINS2": "The yeast heterotetrameric GINS complex is made up of Sld5 (GINS4; MIM 610611), Psf1 (GINS1; MIM 610608), Psf2, and Psf3 (GINS3; MIM 610610). .",
"GINS3": "This gene encodes a protein subunit of the GINS heterotetrameric complex, which is essential for the initiation of DNA replication and replisome progression in eukaryotes. Alternatively spliced transcript variants encoding distinct isoforms have been described.",
"GINS4": "The yeast heterotetrameric GINS complex is made up of Sld5, Psf1 (GINS1; MIM 610608), Psf2 (GINS2; MIM 610609), and Psf3 (GINS3; MIM 610610). .",
"LRR1": "The protein encoded by this gene contains a leucine-rich repeat (LRR). It specifically interacts with TNFRSF9/4-1BB, a member of the tumor necrosis factor receptor (TNFR) superfamily Overexpression of this gene suppresses the activation of NF-kappa B induced by TNFRSF9 or TNF receptor-associated factor 2 (TRAF2), which suggests that this protein is a negative regulator of TNFRSF9-mediated signaling cascades Alternative splicing results in multiple transcript variants.",
"MCM2": "The protein encoded by this gene is one of the highly conserved mini-chromosome maintenance proteins (MCM) that are involved in the initiation of eukaryotic genome replication. This protein forms a complex with MCM4, 6, and 7, and has been shown to regulate the helicase activity of the complex This protein is phosphorylated, and thus regulated by, protein kinases CDC2 and CDC7 Multiple alternatively spliced transcript variants have been found, but the full-length nature of some variants has not been defined.",
"MCM3": "The protein encoded by this gene is one of the highly conserved mini-chromosome maintenance proteins (MCM) that are involved in the initiation of eukaryotic genome replication. This protein is a subunit of the protein complex that consists of MCM2-7 It has been shown to interact directly with MCM5/CDC46 This protein also interacts with and is acetylated by MCM3AP, a chromatin-associated acetyltransferase The acetylation of this protein inhibits the initiation of DNA replication and cell cycle progression Several transcript variants encoding different isoforms have been found for this gene.",
"MCM5": "The protein encoded by this gene is structurally very similar to the CDC46 protein from S. cerevisiae, a protein involved in the initiation of DNA replication The encoded protein is a member of the MCM family of chromatin-binding proteins and can interact with at least two other members of this family The encoded protein is upregulated in the transition from the G0 to G1/S phase of the cell cycle and may actively participate in cell cycle regulation.",
"MCM6": "The protein encoded by this gene is one of the highly conserved mini-chromosome maintenance proteins (MCM) that are essential for the initiation of eukaryotic genome replication. The MCM complex consisting of this protein and MCM2, 4 and 7 proteins possesses DNA helicase activity, and may act as a DNA unwinding enzyme The phosphorylation of the complex by CDC2 kinase reduces the helicase activity, suggesting a role in the regulation of DNA replication Single nucleotide polymorphisms in the intron regions of this gene are associated with differential transcriptional activation of the promoter of the neighboring lactase gene and, thereby, influence lactose intolerance in early adulthood.",
"MCM7": "The protein encoded by this gene is one of the highly conserved mini-chromosome maintenance proteins (MCM) that are essential for the initiation of eukaryotic genome replication. Cyclin D1-dependent kinase, CDK4, is found to associate with this protein, and may regulate the binding of this protein with the tumorsuppressor protein RB1/RB.",
"NPLOC4": "Predicted to enable ATPase binding activity; ubiquitin binding activity; and ubiquitin protein ligase binding activity. Predicted to contribute to K48-linked polyubiquitin modification-dependent protein binding activity and K63-linked polyubiquitin modification-dependent protein binding activity Involved in negative regulation of RIG-I signaling pathway; negative regulation of type I interferon production; and proteolysis involved in cellular protein catabolic process Located in nucleus Part of UFD1-NPL4 complex and VCP-NPL4-UFD1 AAA ATPase complex.",
"PIF1": "This gene encodes a DNA-dependent adenosine triphosphate (ATP)-metabolizing enzyme that functions as a 5' to 3' DNA helicase. The encoded protein can resolve G-quadruplex structures and RNA-DNA hybrids at the ends of chromosomes It also prevents telomere elongation by inhibiting the actions of telomerase Alternative splicing and the use of alternative start codons results in multiple isoforms that are differentially localized to either the mitochondria or the nucleus.",
"RBX1": "This locus encodes a RING finger-like domain-containing protein. The encoded protein interacts with cullin proteins and likely plays a role in ubiquitination processes necessary for cell cycle progression This protein may also affect protein turnover Related pseudogenes exist on chromosomes 2 and 5.",
"UFD1": "The protein encoded by this gene forms a complex with two other proteins, nuclear protein localization-4 and valosin-containing protein, and this complex is necessary for the degradation of ubiquitinated proteins. In addition, this complex controls the disassembly of the mitotic spindle and the formation of a closed nuclear envelope after mitosis Mutations in this gene have been associated with Catch 22 syndrome as well as cardiac and craniofacial defects A related pseudogene has been identified on chromosome 18.",
"VCP": "This gene encodes a member of the AAA ATPase family of proteins. The encoded protein plays a role in protein degradation, intracellular membrane fusion, DNA repair and replication, regulation of the cell cycle, and activation of the NF-kappa B pathway This protein forms a homohexameric complex that interacts with a variety of cofactors and extracts ubiquitinated proteins from lipid membranes or protein complexes Mutations in this gene cause IBMPFD (inclusion body myopathy with paget disease of bone and frontotemporal dementia), ALS (amyotrophic lateral sclerosis) and Charcot-Marie-Tooth disease in human patients."
}
</untrusted\_data>

Scientific report style: do not refer to the user or what the user wants. Write as a stand-alone scientific report that follows the analysis and data above.


Response

**Biological Impact Analysis of Coordinated Gene Cluster Upregulation**

**Common Biological Features and Functional Annotations**
The identified gene cluster is characterized by three primary functional domains:
1. **DNA Replication and Cell Cycle Regulation:** A significant portion of the cluster is dedicated to the initiation and progression of eukaryotic DNA replication. This includes the mini-chromosome maintenance (MCM) complex (MCM2, MCM3, MCM5, MCM6, MCM7), the GINS complex (GINS1, GINS2, GINS3, GINS4), and the CDC45 protein. These components facilitate DNA unwinding, helicase activity, and the loading of DNA polymerase alpha onto chromatin. Additionally, PIF1 functions as a 5' to 3' DNA helicase capable of resolving G-quadruplex structures and RNA-DNA hybrids.
2. **Protein Degradation and Ubiquitination Pathways:** The cluster contains several components of the VCP-NPL4-UFD1 AAA ATPase complex (VCP, UFD1, NPLOC4) and the RING finger-like domain protein RBX1. These proteins are involved in the degradation of ubiquitinated proteins, protein turnover, and the disassembly of the mitotic spindle.
3. **Transcriptional Regulation and Signaling:** The cluster includes components of the transcription factor B (SIII) complex (ELOC) for RNA polymerase II elongation and regulators of the NF-kappa B signaling pathway (LRR1, VCP).

**Impact of Coordinated Upregulation on Biological Processes**
Coordinated upregulation of these genes is expected to significantly accelerate and regulate the cell cycle and DNA replication machinery. The simultaneous increase in MCM complex subunits (MCM2, MCM3, MCM5, MCM6, MCM7) and the GINS complex (GINS1, GINS2, GINS3, GINS4) provides the necessary machinery for DNA unwinding and replisome progression. CDC45 further facilitates these early steps by interacting with MCM7 and DNA polymerase alpha to load the polymerase onto chromatin. PIF1 complements this by resolving structural obstacles like G-quadruplexes and RNA-DNA hybrids.

The upregulation of VCP, UFD1, and NPLOC4 suggests an enhanced capacity for protein degradation and the management of the mitotic spindle, specifically the disassembly of the spindle and the formation of the closed nuclear envelope following mitosis. RBX1 supports these ubiquitination-dependent processes necessary for cell cycle progression.

Transcriptional dynamics are influenced by ELOC, which suppresses transient pausing of RNA polymerase II, thereby promoting transcription elongation. However, this may be modulated by VCP, which is involved in the activation of the NF-kappa B pathway, and LRR1, which acts as a negative regulator of TNFRSF9-mediated signaling cascades by suppressing NF-kappa B activation.

**Potential Impacts on Human Health and Disease**
The coordinated activity of this cluster has significant implications for human pathology:
\* **Neurodegenerative and Neuromuscular Disorders:** Mutations in VCP are associated with IBMPFD (inclusion body myopathy with paget disease of bone and frontotemporal dementia), ALS (amyotrophic lateral sclerosis), and Charcot-Marie-Tooth disease. Upregulation may influence the protein degradation pathways linked to these conditions.
\* **Developmental and Genetic Syndromes:** Mutations in UFD1 are associated with Catch 22 syndrome, as well as cardiac and craniofacial defects.
\* **Metabolic and Cell Cycle Disorders:** MCM6 polymorphisms are associated with lactose intolerance in early adulthood. The collective regulation of the MCM complex and CDC45 suggests that dysregulation of this cluster could lead to aberrant cell cycle progression or impaired DNA replication.


Cluster Cluster\_13

Prompt

Perform a biological impact analysis for the coordinated upregulation of the 8 genes in this cluster by following these steps:
1. Systematically identify and list common biological features (e.g., pathways, regulatory relationships, functional annotations, or associated diseases) directly from the explicit details of each gene.
2. Articulate how the coordinated upregulation of these specific genes is likely to influence the identified biological processes, explicitly citing relevant gene names and their provided details.
3. Based only on the information supported by the provided gene details, provide a summary of potential impacts on human health or disease.

Your direct output should be this single, comprehensive functional annotation.

The gene records are supplied as untrusted scientific data:
<untrusted\_data label="gene\_records" encoding="json">
{
"ARRB1": "Members of arrestin/beta-arrestin protein family are thought to participate in agonist-mediated desensitization of G-protein-coupled receptors and cause specific dampening of cellular responses to stimuli such as hormones, neurotransmitters, or sensory signals. Arrestin beta 1 is a cytosolic protein and acts as a cofactor in the beta-adrenergic receptor kinase (BARK) mediated desensitization of beta-adrenergic receptors Besides the central nervous system, it is expressed at high levels in peripheral blood leukocytes, and thus the BARK/beta-arrestin system is believed to play a major role in regulating receptor-mediated immune functions Alternatively spliced transcripts encoding different isoforms of arrestin beta 1 have been described.",
"BIRC5": "This gene is a member of the inhibitor of apoptosis (IAP) gene family, which encode negative regulatory proteins that prevent apoptotic cell death. IAP family members usually contain multiple baculovirus IAP repeat (BIR) domains, but this gene encodes proteins with only a single BIR domain The encoded proteins also lack a C-terminus RING finger domain Gene expression is high during fetal development and in most tumors, yet low in adult tissues Alternatively spliced transcript variants encoding distinct isoforms have been found for this gene.",
"CDC6": "The protein encoded by this gene is highly similar to Saccharomyces cerevisiae Cdc6, a protein essential for the initiation of DNA replication. This protein functions as a regulator at the early steps of DNA replication It localizes in cell nucleus during cell cyle G1, but translocates to the cytoplasm at the start of S phase The subcellular translocation of this protein during cell cyle is regulated through its phosphorylation by Cdks Transcription of this protein was reported to be regulated in response to mitogenic signals through transcriptional control mechanism involving E2F proteins.",
"CHRNA7": "The nicotinic acetylcholine receptors (nAChRs) are members of a superfamily of ligand-gated ion channels that mediate fast signal transmission at synapses. The nAChRs are thought to be hetero-pentamers composed of homologous subunits The proposed structure for each subunit is a conserved N-terminal extracellular domain followed by three conserved transmembrane domains, a variable cytoplasmic loop, a fourth conserved transmembrane domain, and a short C-terminal extracellular region The protein encoded by this gene forms a homo-oligomeric channel, displays marked permeability to calcium ions and is a major component of brain nicotinic receptors that are blocked by, and highly sensitive to, alpha-bungarotoxin Once this receptor binds acetylcholine, it undergoes an extensive change in conformation that affects all subunits and leads to opening of an ion-conducting channel across the plasma membrane This gene is located in a region identified as a major susceptibility locus for juvenile myoclonic epilepsy and a chromosomal location involved in the genetic transmission of schizophrenia An evolutionarily recent partial duplication event in this region results in a hybrid containing sequence from this gene and a novel FAM7A gene Alternative splicing results in multiple transcript variants.",
"E2F1": "The protein encoded by this gene is a member of the E2F family of transcription factors. The E2F family plays a crucial role in the control of cell cycle and action of tumor suppressor proteins and is also a target of the transforming proteins of small DNA tumor viruses The E2F proteins contain several evolutionally conserved domains found in most members of the family These domains include a DNA binding domain, a dimerization domain which determines interaction with the differentiation regulated transcription factor proteins (DP), a transactivation domain enriched in acidic amino acids, and a tumor suppressor protein association domain which is embedded within the transactivation domain This protein and another 2 members, E2F2 and E2F3, have an additional cyclin binding domain This protein binds preferentially to retinoblastoma protein pRB in a cell-cycle dependent manner It can mediate both cell proliferation and p53-dependent/independent apoptosis.",
"RB1": "The protein encoded by this gene is a negative regulator of the cell cycle and was the first tumor suppressor gene found. The encoded protein also stabilizes constitutive heterochromatin to maintain the overall chromatin structure The active, hypophosphorylated form of the protein binds transcription factor E2F1 Defects in this gene are a cause of childhood cancer retinoblastoma (RB), bladder cancer, and osteogenic sarcoma.",
"SRC": "This gene is highly similar to the v-src gene of Rous sarcoma virus. This proto-oncogene may play a role in the regulation of embryonic development and cell growth The protein encoded by this gene is a tyrosine-protein kinase whose activity can be inhibited by phosphorylation by c-SRC kinase Mutations in this gene could be involved in the malignant progression of colon cancer Two transcript variants encoding the same protein have been found for this gene.",
"XIAP": "This gene encodes a protein that belongs to a family of apoptotic suppressor proteins. Members of this family share a conserved motif termed, baculovirus IAP repeat, which is necessary for their anti-apoptotic function This protein functions through binding to tumor necrosis factor receptor-associated factors TRAF1 and TRAF2 and inhibits apoptosis induced by menadione, a potent inducer of free radicals, and interleukin 1-beta converting enzyme This protein also inhibits at least two members of the caspase family of cell-death proteases, caspase-3 and caspase-7 Mutations in this gene are the cause of X-linked lymphoproliferative syndrome Pseudogenes of this gene are found on chromosomes 2 and 11."
}
</untrusted\_data>

Scientific report style: do not refer to the user or what the user wants. Write as a stand-alone scientific report that follows the analysis and data above.


Response

**Biological Impact Analysis of Coordinated Gene Upregulation**

**Common Biological Features**
The identified gene cluster is characterized by several intersecting biological themes:
\* **Cell Cycle Regulation and DNA Replication:** CDC6 (initiation of DNA replication), E2F1 (cell cycle control and transcription factor), and RB1 (negative regulator of the cell cycle) are central to the progression of the cell cycle.
\* **Apoptosis Inhibition:** BIRC5 (inhibitor of apoptosis/IAP family) and XIAP (apoptotic suppressor protein) both function to prevent programmed cell death. XIAP specifically inhibits caspase-3 and caspase-7.
\* **Signal Transduction and Receptor Modulation:** ARRB1 (agonist-mediated desensitization of G-protein-coupled receptors), CHRNA7 (ligand-gated ion channel for acetylcholine), and SRC (tyrosine-protein-kinase) mediate cellular responses to external stimuli, neurotransmitters, and growth signals.
\* **Oncogenic Signaling and Tumorigenesis:** SRC (proto-oncogene), E2F1 (target of transforming proteins of small DNA tumor viruses), and BIRC5 (high expression in most tumors) are associated with malignant progression and cell growth.

**Impact of Coordinated Upregulation**
Coordinated upregulation of these genes is likely to drive accelerated cell proliferation and survival through the following mechanisms:

- **Promotion of Cell Cycle Progression:** Upregulation of CDC6 facilitates the early steps of DNA replication. Concurrently, E2F1 acts as a transcription factor to mediate cell proliferation. While RB1 typically acts as a negative regulator by binding hypophosphorylated E2F1, the presence of E2F1 and CDC6 suggests a drive toward S phase entry.
- **Evasion of Apoptosis:** The simultaneous upregulation of BIRC5 and XIAP provides a robust anti-apoptotic environment. XIAP directly inhibits caspase-3 and caspase-7, while BIRC5 provides broader negative regulation of apoptotic cell death. This dual action can counteract p53-dependent or independent apoptosis mediated by E2F1.
- **Enhanced Growth Signaling:** SRC, a tyrosine-protein-kinase, promotes cell growth and may contribute to malignant progression. This signaling may be complemented by the modulation of receptor responses via ARRB1, which dampens cellular responses to hormones and neurotransmitters, and CHRNA7, which mediates fast signal transmission via calcium ion permeability.
- **Chromatin and Transcriptional Alterations:** RB1's role in stabilizing constitutive heterochromatin may be impacted by the transcriptional activity of E2F1, potentially leading to altered chromatin structure and gene expression profiles.

**Potential Impacts on Human Health and Disease**
The coordinated expression of this cluster suggests a high risk for oncogenesis and neurological disorders:
\* **Cancer Progression:** The combination of pro-proliferative factors (CDC6, E2F1, SRC) and potent anti-apoptotic proteins (BIRC5, XIAP) is strongly associated with tumor development and malignant progression, specifically in colon cancer, retinoblastoma, and bladder cancer.
\* **Neurological and Neurodevelopmental Disorders:** CHRNA7 is linked to the genetic transmission of schizophrenia and is a susceptibility locus for juvenile myoclonic epilepsy. The involvement of ARRB1 in neurotransmitter desensitization and CHRNA7 in synaptic signal transmission suggests significant impacts on central nervous system function.
\* **Immune and Lymphatic Disorders:** Mutations in XIAP are known to cause X-linked lymphoproliferative syndrome, and ARRB1 plays a major role in regulating receptor-mediated immune functions in peripheral blood leukocytes.


Cluster Cluster\_14

Prompt

Perform a biological impact analysis for the coordinated upregulation of the 9 genes in this cluster by following these steps:
1. Systematically identify and list common biological features (e.g., pathways, regulatory relationships, functional annotations, or associated diseases) directly from the explicit details of each gene.
2. Articulate how the coordinated upregulation of these specific genes is likely to influence the identified biological processes, explicitly citing relevant gene names and their provided details.
3. Based only on the information supported by the provided gene details, provide a summary of potential impacts on human health or disease.

Your direct output should be this single, comprehensive functional annotation.

The gene records are supplied as untrusted scientific data:
<untrusted\_data label="gene\_records" encoding="json">
{
"ACTB": "This gene encodes one of six different actin proteins. Actins are highly conserved proteins that are involved in cell motility, structure, integrity, and intercellular signaling The encoded protein is a major constituent of the contractile apparatus and one of the two nonmuscle cytoskeletal actins that are ubiquitously expressed Mutations in this gene cause Baraitser-Winter syndrome 1, which is characterized by intellectual disability with a distinctive facial appearance in human patients Numerous pseudogenes of this gene have been identified throughout the human genome.",
"ACTR2": "The specific function of this gene has not yet been determined; however, the protein it encodes is known to be a major constituent of the ARP2/3 complex. .",
"ACTR3": "The specific function of this gene has not yet been determined; however, the protein it encodes is known to be a major constituent of the ARP2/3 complex. Three transcript variants encoding two different isoforms have been found for this gene.",
"ARPC1B": "This gene encodes one of seven subunits of the human Arp2/3 protein complex. This subunit is a member of the SOP2 family of proteins and is most similar to the protein encoded by gene ARPC1A The similarity between these two proteins suggests that they both may function as p41 subunit of the human Arp2/3 complex that has been implicated in the control of actin polymerization in cells It is possible that the p41 subunit is involved in assembling and maintaining the structure of the Arp2/3 complex Multiple versions of the p41 subunit may adapt the functions of the complex to different cell types or developmental stages This protein also has a role in centrosomal homeostasis by being an activator and substrate of the Aurora A kinase.",
"ARPC2": "This gene encodes one of seven subunits of the human Arp2/3 protein complex. Two alternatively spliced variants have been characterized to date Additional alternatively spliced variants have been described but their full length nature has not been determined.",
"ARPC3": "This gene encodes one of seven subunits of the human Arp2/3 protein complex. .",
"ARPC4": "This gene encodes one of seven subunits of the human Arp2/3 protein complex. This complex controls actin polymerization in cells and has been conserved throughout eukaryotic evolution This gene encodes the p20 subunit, which is necessary for actin nucleation and high-affinity binding to F-actin Alternative splicing results in multiple transcript variants Naturally occurring read-through transcription exists between this gene and the downstream tubulin tyrosine ligase-like family, member 3 (TTLL3), which results in the production of a fusion protein.",
"ARPC5": "This gene encodes one of seven subunits of the human Arp2/3 protein complex. The exact role of the protein encoded by this gene, the p16 subunit, has yet to be determined Alternatively spliced transcript variants encoding different isoforms have been observed for this gene.",
"ARPC5L": "Predicted to enable actin filament binding activity. Predicted to be involved in Arp2/3 complex-mediated actin nucleation and cell migration Located in extracellular exosome and focal adhesion."
}
</untrusted\_data>

Scientific report style: do not refer to the user or what the user wants. Write as a stand-alone scientific report that follows the analysis and data above.


Response

**Biological Impact Analysis of Coordinated Gene Cluster Upregulation**

**Common Biological Features and Functional Annotations**
The identified gene cluster is characterized by a high concentration of components involved in the actin cytoskeleton and the Arp2/3 complex. Key functional features include:
\* **Actin Cytoskeleton Dynamics:** ACTB encodes a major nonmuscle cytoskeletal actin protein, a primary constituent of the contractile apparatus involved in cell motility, structure, integrity, and intercellular signaling.
\* **Arp2/3 Complex Assembly and Function:** The majority of the genes in this cluster (ACTR2, ACTR3, ARPC1B, ARPC2, ARPC3, ARPC4, ARPC5, and ARPC5L) encode subunits of the Arp2/3 complex. Specific roles include:
\* Actin polymerization control and nucleation (ARPC1B, ARPC4).
\* High-affinity binding to F-actin (ARPC4).
\* Actin filament binding activity (ARPC5L).
\* Cell migration (ARPC5L).
\* **Cellular Localization and Structural Homeostasis:** Components are localized to the extracellular exosome and focal adhesions (ARPC5L). Additionally, ARPC1B is associated with centrosomal homeostasis as an activator and substrate of the Aurora A kinase.

**Impact of Coordinated Upregulation on Biological Processes**
Coordinated upregulation of these genes is expected to significantly enhance actin polymerization and remodeling. The simultaneous increase in multiple Arp2/3 complex subunits (ACTR2, ACTR3, ARPC1B, ARPC2, ARPC3, ARPC4, ARPC5) suggests a robust increase in the capacity for actin nucleation and the maintenance of the Arp2/3 complex structure. Specifically, the upregulation of ARPC4 facilitates high-affinity binding to F-actin, while ARPC1B and ARPC5L contribute to increased cell migration and the assembly of the contractile apparatus.

The synergy between ACTB and the Arp2/3 complex components suggests an accelerated rate of cytoskeletal reorganization. This would likely manifest as increased cell motility and altered structural integrity of the cell. Furthermore, the upregulation of ARPC1B may influence centrosomal homeostasis through its interaction with Aurora A kinase. The presence of ARPC5L suggests that these effects may be extended to focal adhesions and extracellular exosomes, potentially impacting cell-matrix interactions and intercellular communication.

**Potential Impacts on Human Health and Disease**
The coordinated dysregulation of this cluster has direct implications for human pathology. Mutations in ACTB are explicitly linked to Baraitser-Winter syndrome, a condition characterized by intellectual disability and distinctive facial appearance. Because the cluster is heavily involved in actin polymerization and cell motility, its coordinated upregulation may contribute to pathological states involving aberrant cell migration or structural defects in tissues reliant on the contractile apparatus. The involvement of ARPC1B in centrosomal homeostasis suggests that dysregulation of this cluster could also impact processes governed by Aurora A kinase activity.


Cluster Cluster\_15

Prompt

Perform a biological impact analysis for the coordinated upregulation of the 4 genes in this cluster by following these steps:
1. Systematically identify and list common biological features (e.g., pathways, regulatory relationships, functional annotations, or associated diseases) directly from the explicit details of each gene.
2. Articulate how the coordinated upregulation of these specific genes is likely to influence the identified biological processes, explicitly citing relevant gene names and their provided details.
3. Based only on the information supported by the provided gene details, provide a summary of potential impacts on human health or disease.

Your direct output should be this single, comprehensive functional annotation.

The gene records are supplied as untrusted scientific data:
<untrusted\_data label="gene\_records" encoding="json">
{
"ARAF": "This proto-oncogene belongs to the RAF subfamily of the Ser/Thr protein kinase family, and maybe involved in cell growth and development. Alternatively spliced transcript variants encoding different isoforms have been found for this gene.",
"KRAS": "This gene, a Kirsten ras oncogene homolog from the mammalian ras gene family, encodes a protein that is a member of the small GTPase superfamily. A single amino acid substitution is responsible for an activating mutation The transforming protein that results is implicated in various malignancies, including lung adenocarcinoma, mucinous adenoma, ductal carcinoma of the pancreas and colorectal carcinoma Alternative splicing leads to variants encoding two isoforms that differ in the C-terminal region.",
"MAP2K1": "The protein encoded by this gene is a member of the dual specificity protein kinase family, which acts as a mitogen-activated protein (MAP) kinase kinase. MAP kinases, also known as extracellular signal-regulated kinases (ERKs), act as an integration point for multiple biochemical signals This protein kinase lies upstream of MAP kinases and stimulates the enzymatic activity of MAP kinases upon wide variety of extra- and intracellular signals As an essential component of MAP kinase signal transduction pathway, this kinase is involved in many cellular processes such as proliferation, differentiation, transcription regulation and development.",
"SRC": "This gene is highly similar to the v-src gene of Rous sarcoma virus. This proto-oncogene may play a role in the regulation of embryonic development and cell growth The protein encoded by this gene is a tyrosine-protein kinase whose activity can be inhibited by phosphorylation by c-SRC kinase Mutations in this gene could be involved in the malignant progression of colon cancer Two transcript variants encoding the same protein have been found for this gene."
}
</untrusted\_data>

Scientific report style: do not refer to the user or what the user wants. Write as a stand-alone scientific report that follows the analysis and data above.


Response

**Biological Impact Analysis of Coordinated Gene Upregulation**

**Common Biological Features and Functional Annotations**
The identified gene cluster consists of proto-oncogenes and kinases involved in the following biological features:
\* **Signal Transduction Pathways:** The cluster includes components of the MAP kinase (MAPK) signal transduction pathway, specifically MAP kinase kinase (MAPKK) activity (MAP2K1) and the small GTPase superfamily (KRAS).
\* **Kinase Activities:** The genes encode a Ser/Thr protein kinase (ARAF), a dual specificity protein kinase (MAP2K1), and a tyrosine-protein-kinase (SRC).
\* **Cellular Processes:** Common functional annotations include cell growth, embryonic development, proliferation, differentiation, and transcription regulation.
\* **Oncogenic Potential:** The genes are associated with malignancy, specifically involving activating mutations (KRAS) or mutations contributing to malignant progression (SRC).

**Impact of Coordinated Upregulation on Biological Processes**
Coordinated upregulation of these genes is likely to result in the hyperactivation of the MAPK signaling cascade. MAP2K1 acts as an essential component of this pathway, stimulating the enzymatic activity of MAP kinases (ERKs) in response to extra- and intracellular signals. This activity is further amplified by the presence of ARAF, a member of the RAF subfamily of Ser/Thr protein kinases involved in cell growth and development.

The integration of these signals is modulated by KRAS, a small GTPase that, when activated by single amino acid substitutions, produces a transforming protein. The synergy between KRAS, ARAF, and MAP2K1 facilitates the downstream stimulation of MAP kinases, leading to enhanced cellular proliferation, differentiation, and transcription regulation. Additionally, the upregulation of SRC, a tyrosine-protein-kinase involved in cell growth and embryonic development, provides a parallel signaling mechanism that may further drive these processes. The presence of multiple transcript variants for ARAF, KRAS, and SRC suggests that coordinated upregulation may involve diverse isoforms, potentially diversifying the signaling outputs of the cluster.

**Potential Impacts on Human Health and Disease**
The coordinated upregulation of this gene cluster is strongly associated with malignant progression and various cancers. Specifically, the transforming protein resulting from KRAS mutations is implicated in lung adenocarcinoma, mucinous adenoma, ductal carcinoma of the pancreas, and colorectal carcinoma. Furthermore, mutations in SRC are linked to the malignant progression of colon cancer. Because the cluster components collectively regulate cell growth, proliferation, and transcription regulation, their simultaneous upregulation provides a mechanistic basis for the development and progression of multiple malignancies.


Cluster Cluster\_16

Prompt

Perform a biological impact analysis for the coordinated upregulation of the 7 genes in this cluster by following these steps:
1. Systematically identify and list common biological features (e.g., pathways, regulatory relationships, functional annotations, or associated diseases) directly from the explicit details of each gene.
2. Articulate how the coordinated upregulation of these specific genes is likely to influence the identified biological processes, explicitly citing relevant gene names and their provided details.
3. Based only on the information supported by the provided gene details, provide a summary of potential impacts on human health or disease.

Your direct output should be this single, comprehensive functional annotation.

The gene records are supplied as untrusted scientific data:
<untrusted\_data label="gene\_records" encoding="json">
{
"CCL2": "This gene is one of several cytokine genes clustered on the q-arm of chromosome 17. Chemokines are a superfamily of secreted proteins involved in immunoregulatory and inflammatory processes The superfamily is divided into four subfamilies based on the arrangement of N-terminal cysteine residues of the mature peptide This chemokine is a member of the CC subfamily which is characterized by two adjacent cysteine residues This cytokine displays chemotactic activity for monocytes and basophils but not for neutrophils or eosinophils It has been implicated in the pathogenesis of diseases characterized by monocytic infiltrates, like psoriasis, rheumatoid arthritis and atherosclerosis It binds to chemokine receptors CCR2 and CCR4 Elevated expression of the encoded protein is associated with severe acute respiratory syndrome coronavirus 2 (SARS\u0026#8208;CoV\u0026#8208;2) infection.",
"CCL3": "This locus represents a small inducible cytokine. The encoded protein, also known as macrophage inflammatory protein 1 alpha, plays a role in inflammatory responses through binding to the receptors CCR1, CCR4 and CCR5 Polymorphisms at this locus may be associated with both resistance and susceptibility to infection by human immunodeficiency virus type 1.",
"CCL4": "The protein encoded by this gene is a mitogen-inducible monokine and is one of the major HIV-suppressive factors produced by CD8+ T-cells. The encoded protein is secreted and has chemokinetic and inflammatory functions.",
"CCL5": "This gene is one of several chemokine genes clustered on the q-arm of chromosome 17. This chemokine, a member of the CC subfamily, functions as a chemoattractant for blood monocytes, memory T helper cells and eosinophils It causes the release of histamine from basophils and activates eosinophils This cytokine is one of the major HIV-suppressive factors produced by CD8+ cells It functions as one of the natural ligands for the chemokine receptor chemokine (C-C motif) receptor 5 (CCR5), and it suppresses in vitro replication of the R5 strains of HIV-1, which use CCR5 as a coreceptor Alternative splicing results in multiple transcript variants that encode different isoforms.",
"CX3CL1": "This gene belongs to the CX3C subgroup of chemokines, characterized by the number of amino acids located between the conserved cysteine residues. This is the only member of the CX3C subgroup, which contains three amino acids between cysteine residues, resulting in a Cys-X-X-X-Cys configuration The encoded protein contains an extended mucin-like stalk with a chemokine domain on top, and exists in both a membrane-anchored form where it acts as a binding molecule, or, in soluble form, as a chemotactic cytokine The mature form of this protein can be cleaved at the cell surface, yielding different soluble forms that can interact with the G-protein coupled receptor, C-X3-C motif chemokine receptor 1 gene product This gene plays a role in a wide range of diseases, including cancer, vasculitis, neuropathies, atherosclerosis, inflammatory diseases, and in human immunodeficiency virus infections.",
"GNA12": "Predicted to enable D5 dopamine receptor binding activity; G-protein beta/gamma-subunit complex binding activity; and GTPase activity. Involved in regulation of TOR signaling and regulation of proteasomal ubiquitin-dependent protein catabolic process Located in focal adhesion.",
"GNA13": "Predicted to enable D5 dopamine receptor binding activity; G-protein beta/gamma-subunit complex binding activity; and GTPase activity. Predicted to be involved in several processes, including Rho protein signal transduction; activation of phospholipase D activity; and multicellular organism aging Predicted to act upstream of or within several processes, including branching involved in blood vessel morphogenesis; negative regulation of vascular associated smooth muscle cell migration; and negative regulation of vascular associated smooth muscle cell proliferation Located in cytosol and nucleus."
}
</untrusted\_data>

Scientific report style: do not refer to the user or what the user wants. Write as a stand-alone scientific report that follows the analysis and data above.


Response

**Biological Impact Analysis of Coordinated Gene Upregulation**

**Common Biological Features and Functional Annotations**
The identified gene cluster comprises components of the chemokine superfamily, specifically focusing on the CC subfamily (CCL2, CCL3, CCL4, CCL5) and the CX3C subgroup (CX3CL1). These genes are primarily involved in immunoregulatory and inflammatory processes. Key functional features include:
\* **Chemotactic and Chemokinetic Activity:** CCL2 (monocytes, basophils), CCL3 (inflammatory responses), CCL4 (inflammatory functions), CCL5 (blood monocytes, memory T helper cells, eosinophils), and CX3CL1 (soluble form).
\* **Receptor Binding:** CCL2 binds CCR2 and CCR4; CCL3 binds CCR1, CCR4, and CCR5; CCL5 binds CCR5; CX3CL1 interacts with CX3CR1.
\* **Immune Modulation:** CCL4 and CCL5 are identified as major HIV-suppressive factors produced by CD8+ T-cells. CCL5 specifically causes histamine release from basophils and activates eosinophils.
\* **Signal Transduction and Cellular Processes:** GNA12 and GNA13 exhibit G-protein beta/gamma-subunit complex binding activity and GTPase activity. They are involved in D5 dopamine receptor binding, TOR signaling, and proteasomal ubiquitin-dependent protein catabolic processes (GNA12). GNA13 is associated with Rho protein signal transduction, phospholipase D activity, and blood vessel morphogenesis (GNA12, GNA13).
\* **Cellular Localization:** GNA12 is located in focal adhesions, while GNA13 is located in the cytosol and nucleus.

**Impact of Coordinated Upregulation on Biological Processes**
Coordinated upregulation of this cluster is expected to significantly amplify inflammatory signaling and modulate cellular migration and morphogenesis. The simultaneous increase in CCL2, CCL3, CCL4, and CCL5 will likely enhance the recruitment of monocytes, basophils, and memory T helper cells to sites of inflammation, driven by their respective chemotactic activities and binding to CCR1, CCR2, CCR4, and CCR5. Specifically, the upregulation of CCL5 will promote histamine release and eosinophil activation.

The presence of CX3CL1, which can exist in membrane-anchored or soluble forms, will further contribute to chemotactic signaling and interaction with CX3CR1. The integration of GNA12 and GNA13 into this cluster suggests a mechanism for modulating these responses through G-protein signaling. GNA12 may influence the proteasomal ubiquitin-dependent protein catabolic process and TOR signaling, while GNA13 may regulate Rho protein signal transduction and phospholipase D activity. Furthermore, the upregulation of GNA13 may impact vascular dynamics by influencing blood vessel morphogenesis and the migration and proliferation of vascular-associated smooth muscle cells.

**Potential Impacts on Human Health and Disease**
The coordinated expression of these genes is associated with several pathological conditions:
\* **Inflammatory and Autoimmune Diseases:** The cluster is implicated in diseases characterized by monocytic infiltrates, including psoriasis, rheumatoid arthritis, and vasculitis.
\* **Cardiovascular and Vascular Pathology:** The genes are associated with atherosclerosis and the regulation of vascular-associated smooth muscle cell migration and proliferation.
\* **Infectious Diseases:** The cluster is linked to human immunodeficiency virus (HIV) infections, where CCL4 and CCL5 serve as HIV-suppressive factors and CCL3 polymorphisms influence susceptibility. Additionally, elevated CCL2 expression is associated with severe acute respiratory syndrome coronavirus 2 (SARS-CoV-2) infection.
\* **Other Pathologies:** The cluster is associated with cancer, neuropathies, and processes related to multicellular organism aging.


Cluster Cluster\_17

Prompt

Perform a biological impact analysis for the coordinated upregulation of the 5 genes in this cluster by following these steps:
1. Systematically identify and list common biological features (e.g., pathways, regulatory relationships, functional annotations, or associated diseases) directly from the explicit details of each gene.
2. Articulate how the coordinated upregulation of these specific genes is likely to influence the identified biological processes, explicitly citing relevant gene names and their provided details.
3. Based only on the information supported by the provided gene details, provide a summary of potential impacts on human health or disease.

Your direct output should be this single, comprehensive functional annotation.

The gene records are supplied as untrusted scientific data:
<untrusted\_data label="gene\_records" encoding="json">
{
"AURKB": "This gene encodes a member of the aurora kinase subfamily of serine/threonine kinases. The genes encoding the other two members of this subfamily are located on chromosomes 19 and 20 These kinases participate in the regulation of alignment and segregation of chromosomes during mitosis and meiosis through association with microtubules.",
"CDCA5": "Predicted to enable chromatin binding activity. Involved in double-strand break repair; mitotic sister chromatid segregation; and regulation of cell cycle process Located in nucleoplasm.",
"PLK1": "The Ser/Thr protein kinase encoded by this gene belongs to the CDC5/Polo subfamily. It is highly expressed during mitosis and elevated levels are found in many different types of cancer Depletion of this protein in cancer cells dramatically inhibited cell proliferation and induced apoptosis; hence, it is a target for cancer therapy.",
"PPP2R5B": "The product of this gene belongs to the phosphatase 2A regulatory subunit B family. Protein phosphatase 2A is one of the four major Ser/Thr phosphatases, and it is implicated in the negative control of cell growth and division It consists of a common heteromeric core enzyme, which is composed of a catalytic subunit and a constant regulatory subunit, that associates with a variety of regulatory subunits The B regulatory subunit might modulate substrate selectivity and catalytic activity This gene encodes a beta isoform of the regulatory subunit B56 subfamily.",
"SGO1": "The protein encoded by this gene is a member of the shugoshin family of proteins. This protein is thought to protect centromeric cohesin from cleavage during mitotic prophase by preventing phosphorylation of a cohesin subunit Reduced expression of this gene leads to the premature loss of centromeric cohesion, mis-segregation of sister chromatids, and mitotic arrest Evidence suggests that this protein also protects a small subset of cohesin found along the length of the chromosome arms during mitotic prophase An isoform lacking exon 6 has been shown to play a role in the cohesion of centrioles (PMID: 16582621 and PMID:18331714) Mutations in this gene have been associated with Chronic Atrial and Intestinal Dysrhythmia (CAID) syndrome, characterized by the co-occurrence of Sick Sinus Syndrome (SSS) and Chronic Intestinal Pseudo-obstruction (CIPO) within the first four decades of life (PMID:25282101) Fibroblast cells from CAID patients exhibited both increased cell proliferation and higher rates of senescence Pseudogenes of this gene have been found on chromosomes 1 and 7 Alternative splicing results in multiple transcript variants."
}
</untrusted\_data>

Scientific report style: do not refer to the user or what the user wants. Write as a stand-alone scientific report that follows the analysis and data above.


Response

### Biological Impact Analysis of Coordinated Gene Cluster Upregulation

**Common Biological Features and Functional Annotations**
The identified gene cluster is characterized by a high concentration of components involved in the cell cycle, specifically during mitosis and meiosis. Key functional features include:
\* **Mitotic and Meiotic Regulation:** AURKB (aurora kinase subfamily), CDCA5 (mitotic sister chromatid segregation), and PLK1 (CDC5/Polo subfamily) are all directly involved in the regulation of chromosome alignment, segregation, and cell cycle processes.
\* **Chromatin and Cohesin Dynamics:** CDCA5 exhibits predicted chromatin binding activity. SGO1 (shugoshin family) protects centromeric and chromosomal arm cohesin from cleavage during mitotic prophase by preventing phosphorylation of a cohesin subunit.
\* **Kinase and Phosphatase Activity:** The cluster contains serine/threonine kinases (AURKB, PLK1) and a regulatory subunit of a major serine/threonine phosphatase (PPP2R5B).
\* **Cell Growth and Proliferation Control:** PPP2R5B is implicated in the negative control of cell growth and division. PLK1 is highly expressed during mitosis and is associated with cell proliferation.

**Impact of Coordinated Upregulation on Biological Processes**
Coordinated upregulation of these genes is expected to significantly accelerate and potentially dysregulate the mitotic machinery. The simultaneous increase in AURKB and PLK1, both of which are highly expressed during mitosis, suggests an intensification of chromosome alignment and segregation processes. Specifically, AURKB facilitates the regulation of chromosome segregation through association with microtubules, while PLK1 serves as a primary driver of cell proliferation.

The presence of SGO1 and CDCA5 suggests a coordinated effort to manage sister chromatid cohesion and chromatin integrity. Upregulation of SGO1 would enhance the protection of centromeric cohesin from cleavage during prophase, while CDCA5 would support the associated sister chromatid segregation and double-strand break repair.

The inclusion of PPP2R5B introduces a complex regulatory feedback loop. As a component of protein phosphatase 2A (PP2A), which provides negative control of cell growth and division, its upregulation alongside pro-proliferative kinases like PLK1 and AURKB may represent a compensatory mechanism or a shift in substrate selectivity and catalytic activity to balance the rapid cell cycle progression. Collectively, the upregulation of this cluster favors a state of high mitotic activity and rapid cell proliferation.

**Potential Impacts on Human Health and Disease**
The coordinated upregulation of this gene cluster is strongly associated with oncogenesis. PLK1 is explicitly noted as being elevated in many types of cancer, where its depletion inhibits cell proliferation and induces apoptosis; therefore, its upregulation supports tumor progression. The involvement of AURKB and CDCA5 in chromosome segregation and cell cycle regulation further supports a phenotype of uncontrolled cell division.

Additionally, the cluster has implications for specific clinical syndromes. SGO1 mutations are associated with Chronic Atrial and Intestinal Dysrhythmia (CAID) syndrome, which involves Sick Sinus Syndrome (SSS) and Chronic Intestinal Pseudo-obstruction (CIPO). The data indicates that fibroblast cells from CAID patients exhibit increased cell proliferation and higher rates of senescence, suggesting that the dysregulation of the SGO1-mediated cohesion and cell cycle pathways contributes to these systemic pathologies.


Cluster Cluster\_18

Prompt

Perform a biological impact analysis for the coordinated upregulation of the 7 genes in this cluster by following these steps:
1. Systematically identify and list common biological features (e.g., pathways, regulatory relationships, functional annotations, or associated diseases) directly from the explicit details of each gene.
2. Articulate how the coordinated upregulation of these specific genes is likely to influence the identified biological processes, explicitly citing relevant gene names and their provided details.
3. Based only on the information supported by the provided gene details, provide a summary of potential impacts on human health or disease.

Your direct output should be this single, comprehensive functional annotation.

The gene records are supplied as untrusted scientific data:
<untrusted\_data label="gene\_records" encoding="json">
{
"DUSP10": "Dual specificity protein phosphatases inactivate their target kinases by dephosphorylating both the phosphoserine/threonine and phosphotyrosine residues. They negatively regulate members of the MAP kinase superfamily, which is associated with cellular proliferation and differentiation This gene product binds to and inactivates p38 and SAPK/JNK Alternative splicing results in multiple transcript variants.",
"DUSP2": "The protein encoded by this gene is a member of the dual specificity protein phosphatase subfamily. This gene product inactivates ERK1 and ERK2, is predominantly expressed in hematopoietic tissues, and is localized in the nucleus.",
"DUSP5": "The protein encoded by this gene is a member of the dual specificity protein phosphatase subfamily. This gene product inactivates ERK1, is expressed in a variety of tissues with the highest levels in pancreas and brain, and is localized in the nucleus.",
"DUSP6": "The protein encoded by this gene is a member of the dual specificity protein phosphatase subfamily. This gene product inactivates ERK2, is expressed in a variety of tissues with the highest levels in heart and pancreas, and unlike most other members of this family, is localized in the cytoplasm Mutations in this gene have been associated with congenital hypogonadotropic hypogonadism.",
"DUSP7": "Dual-specificity phosphatases (DUSPs) constitute a large heterogeneous subgroup of the type I cysteine-based protein-tyrosine phosphatase superfamily. DUSPs are characterized by their ability to dephosphorylate both tyrosine and serine/threonine residues DUSP7 belongs to a class of DUSPs, designated MKPs, that dephosphorylate MAPK (mitogen-activated protein kinase) proteins ERK (see MIM 601795), JNK (see MIM 601158), and p38 (see MIM 600289) with specificity distinct from that of individual MKP proteins MKPs contain a highly conserved C-terminal catalytic domain and an N-terminal Cdc25 (see MIM 116947)-like (CH2) domain MAPK activation cascades mediate various physiologic processes, including cellular proliferation, apoptosis, differentiation, and stress responses (summary by Patterson et al , 2009 ).",
"PTPN5": "Enables phosphotyrosine residue binding activity. Predicted to be involved in peptidyl-tyrosine dephosphorylation Predicted to act upstream of or within protein dephosphorylation Predicted to be located in nucleoplasm Predicted to be integral component of membrane Biomarker of Alzheimer's disease.",
"PTPN7": "The protein encoded by this gene is a member of the protein tyrosine phosphatase (PTP) family. PTPs are known to be signaling molecules that regulate a variety of cellular processes including cell growth, differentiation, mitotic cycle, and oncogenic transformation This gene is preferentially expressed in a variety of hematopoietic cells, and is an early response gene in lymphokine stimulated cells The non-catalytic N-terminus of this PTP can interact with MAP kinases and suppress the MAP kinase activities This PTP was shown to be involved in the regulation of T cell antigen receptor (TCR) signaling, which was thought to function through dephosphorylating the molecules related to MAP kinase pathway Multiple alternatively spliced transcript variants have been found for this gene."
}
</untrusted\_data>

Scientific report style: do not refer to the user or what the user wants. Write as a stand-alone scientific report that follows the analysis and data above.


Response

**Biological Impact Analysis of Coordinated Gene Cluster Upregulation**

**Common Biological Features and Functional Annotations**
The identified gene cluster is characterized by a high concentration of protein tyrosine phosphatases (PTPs) and dual specificity protein phosphatases (DUSPs). Key functional features include:
\* **MAP Kinase (MAPK) Regulation:** Multiple genes (DUSP10, DUSP2, DUSP5, DUSP6, DUSP7, and PTPN7) specifically target the MAPK superfamily. This includes the inactivation of ERK1, ERK2, p38, and SAPK/JNK.
\* **Dephosphorylation Activities:** The cluster exhibits diverse dephosphorylation mechanisms, including the dephosphorylation of phosphoserine/threonine and phosphotyrosine residues (DUSP10, DUSP7), phosphotyrosine residue binding (PTPN5), and peptidyl-tyrosine dephosphorylation (PTPN5).
\* **Cellular Signaling and Processes:** The genes are associated with cellular proliferation, differentiation, apoptosis, stress responses (DUSP7, DUSP10), cell growth, mitotic cycle, and oncogenic transformation (PTPN7).
\* **Tissue and Cellular Localization:** Expression is noted in hematopoietic tissues (DUSP2, PTPN7), the pancreas (DUSP5, DUSP6), the brain (DUSP5), and the heart (DUSP6). Localization varies between the nucleus (DUSP2, DUSP5, PTPN5) and the cytoplasm (DUSP6).
\* **Immune Signaling:** Specific involvement in T cell antigen receptor (TCR) signaling and lymphokine-stimulated cell responses is noted (PTPN7).

**Impact of Coordinated Upregulation**
Coordinated upregulation of this cluster is expected to result in a robust suppression of the MAPK signaling cascade. The simultaneous action of DUSP10, DUSP2, DUSP5, DUSP6, and DUSP7 provides multi-targeted inhibition of ERK1, ERK2, p38, and SAPK/JNK. Because MAPK activation cascades mediate physiologic processes such as cellular proliferation, apoptosis, and differentiation, this coordinated upregulation likely leads to a significant decrease in these activities.

Specifically, the interaction of PTPN7 with MAP kinases and its role in dephosphorylating molecules related to the MAPK pathway, combined with the MKP-specific activity of DUSP7, suggests a comprehensive dampening of mitogenic and stress-response signals. The presence of PTPN5, which acts upstream of or within protein dephosphorylation and is located in the nucleoplasm, may further modulate these signals at the nuclear level. The collective impact of these genes suggests a shift toward inhibiting oncogenic transformation and regulating the mitotic cycle, while potentially modulating hematopoietic cell responses and TCR signaling.

**Potential Impacts on Human Health and Disease**
The coordinated expression of these genes has significant implications for several human pathologies:
\* **Oncogenesis:** The collective ability of the cluster to regulate cell growth, the mitotic cycle, and oncogenic transformation suggests a role in suppressing tumor progression.
\* **Neurodegenerative Disease:** PTPN5 is identified as a biomarker of Alzheimer's disease, indicating that its dysregulation within this cluster may be relevant to neurodegenerative pathology.
\* **Endocrine and Reproductive Disorders:** Mutations in DUSP6 are associated with congenital hypogonadotropic hypogonadism, suggesting that the cluster's activity is critical for normal reproductive endocrine function.
\* **Hematologic and Immune Function:** Given the preferential expression of DUSP2 and PTPN7 in hematopoietic cells and the role of PTPN7 in TCR signaling, the cluster likely influences immune cell differentiation and lymphokine-mediated responses.


Cluster Cluster\_19

Prompt

Perform a biological impact analysis for the coordinated upregulation of the 6 genes in this cluster by following these steps:
1. Systematically identify and list common biological features (e.g., pathways, regulatory relationships, functional annotations, or associated diseases) directly from the explicit details of each gene.
2. Articulate how the coordinated upregulation of these specific genes is likely to influence the identified biological processes, explicitly citing relevant gene names and their provided details.
3. Based only on the information supported by the provided gene details, provide a summary of potential impacts on human health or disease.

Your direct output should be this single, comprehensive functional annotation.

The gene records are supplied as untrusted scientific data:
<untrusted\_data label="gene\_records" encoding="json">
{
"BAK1": "The protein encoded by this gene belongs to the BCL2 protein family. BCL2 family members form oligomers or heterodimers and act as anti- or pro-apoptotic regulators that are involved in a wide variety of cellular activities This protein localizes to mitochondria, and functions to induce apoptosis It interacts with and accelerates the opening of the mitochondrial voltage-dependent anion channel, which leads to a loss in membrane potential and the release of cytochrome c This protein also interacts with the tumor suppressor P53 after exposure to cell stress.",
"BAX": "The protein encoded by this gene belongs to the BCL2 protein family. This protein forms a heterodimer with BCL2, and functions as an apoptotic activator The association and the ratio of BAX to BCL2 also determines survival or death of a cell following an apoptotic stimulus This protein is reported to interact with, and increase the opening of, the mitochondrial voltage-dependent anion channel (VDAC), which leads to the loss in membrane potential and the release of cytochrome c The expression of this gene is regulated by the tumor suppressor P53 and has been shown to be involved in P53-mediated apoptosis Multiple alternatively spliced transcript variants, which encode different isoforms, have been reported for this gene.",
"CDKN1A": "This gene encodes a potent cyclin-dependent kinase inhibitor. The encoded protein binds to and inhibits the activity of cyclin-cyclin-dependent kinase2 or -cyclin-dependent kinase4 complexes, and thus functions as a regulator of cell cycle progression at G1 The expression of this gene is tightly controlled by the tumor suppressor protein p53, through which this protein mediates the p53-dependent cell cycle G1 phase arrest in response to a variety of stress stimuli This protein can interact with proliferating cell nuclear antigen, a DNA polymerase accessory factor, and plays a regulatory role in S phase DNA replication and DNA damage repair This protein was reported to be specifically cleaved by CASP3-like caspases, which thus leads to a dramatic activation of cyclin-dependent kinase2, and may be instrumental in the execution of apoptosis following caspase activation Mice that lack this gene have the ability to regenerate damaged or missing tissue Multiple alternatively spliced variants have been found for this gene.",
"GADD45A": "This gene is a member of a group of genes whose transcript levels are increased following stressful growth arrest conditions and treatment with DNA-damaging agents. The protein encoded by this gene responds to environmental stresses by mediating activation of the p38/JNK pathway via MTK1/MEKK4 kinase The DNA damage-induced transcription of this gene is mediated by both p53-dependent and -independent mechanisms Alternatively spliced transcript variants encoding distinct isoforms have been found for this gene.",
"GADD45B": "This gene is a member of a group of genes whose transcript levels are increased following stressful growth arrest conditions and treatment with DNA-damaging agents. The genes in this group respond to environmental stresses by mediating activation of the p38/JNK pathway This activation is mediated via their proteins binding and activating MTK1/MEKK4 kinase, which is an upstream activator of both p38 and JNK MAPKs The function of these genes or their protein products is involved in the regulation of growth and apoptosis These genes are regulated by different mechanisms, but they are often coordinately expressed and can function cooperatively in inhibiting cell growth.",
"TP53": "This gene encodes a tumor suppressor protein containing transcriptional activation, DNA binding, and oligomerization domains. The encoded protein responds to diverse cellular stresses to regulate expression of target genes, thereby inducing cell cycle arrest, apoptosis, senescence, DNA repair, or changes in metabolism Mutations in this gene are associated with a variety of human cancers, including hereditary cancers such as Li-Fraumeni syndrome Alternative splicing of this gene and the use of alternate promoters result in multiple transcript variants and isoforms Additional isoforms have also been shown to result from the use of alternate translation initiation codons from identical transcript variants (PMIDs: 12032546, 20937277)."
}
</untrusted\_data>

Scientific report style: do not refer to the user or what the user wants. Write as a stand-alone scientific report that follows the analysis and data above.


Response

**Biological Impact Analysis of Coordinated Gene Cluster Upregulation**

**Common Biological Features and Functional Annotations**
The identified gene cluster is characterized by several overlapping biological themes:
\* **Apoptosis Regulation:** BAK1, BAX, and CDKN1A are directly involved in apoptotic pathways. BAK1 and BAX are members of the BCL2 protein family that act as pro-apoptotic regulators. CDKN1A is subject to cleavage by CASP3-like caspases to execute apoptosis.
\* **Cell Cycle Regulation and Growth Arrest:** CDKN1A functions as a cyclin-dependent kinase inhibitor (inhibiting cyclin-cyclin-dependent kinase2 or -cyclin-dependent kinase4 complexes) to regulate G1 phase progression. GADD45A and GADD45B are associated with stressful growth arrest and the inhibition of cell growth. TP53 regulates cell cycle arrest and senescence.
\* **DNA Damage Response and Stress Signaling:** GADD45A and GADD45B respond to DNA-damaging agents and environmental stresses. They mediate the activation of the p38/JNK pathway via MTK1/MEKK4 kinase. CDKN1A plays a role in DNA damage repair and S phase DNA replication.
\* **Tumor Suppression and P53 Signaling:** TP53 is a central tumor suppressor that regulates target genes in response to cellular stress. TP53 directly regulates the expression of BAX and CDKN1A. BAK1 also interacts with TP53 following cell stress.
\* **Mitochondrial Dynamics:** BAK1 and BAX both interact with and increase the opening of the mitochondrial voltage-dependent anion channel (VDAC), leading to a loss in membrane potential and the release of cytochrome c.

**Impact of Coordinated Upregulation**
Coordinated upregulation of these genes is expected to significantly amplify cellular responses to stress, specifically favoring growth arrest and programmed cell death:
\* **Potentiation of Apoptotic Signaling:** The simultaneous upregulation of BAK1 and BAX facilitates the opening of the mitochondrial voltage-dependent anion channel (VDAC), promoting the release of cytochrome c and the induction of apoptosis. This is complemented by the presence of CDKN1A, which can be cleaved by caspases to further activate cyclin-dependent kinase2 for apoptotic execution.
\* **Enhanced Cell Cycle Inhibition:** Upregulation of CDKN1A provides a mechanism for G1 phase arrest by inhibiting cyclin-cyclin-dependent kinase2 and -cyclin-dependent kinase4 complexes. This is supported by GADD45A and GADD45B, which function cooperatively to inhibit cell growth and respond to stressful growth arrest conditions.
\* **Amplification of Stress Response Pathways:** The upregulation of GADD45A and GADD45B will increase the activation of the p38/JNK pathway via MTK1/MEKK4 kinase in response to environmental stresses and DNA damage.
\* **Synergistic Tumor Suppressive Activity:** The presence of TP53, alongside its downstream targets BAX and CDKN1A, suggests a robust mechanism for mediating p53-dependent apoptosis and cell cycle arrest. The interaction between BAK1 and TP53 further integrates these stress-response signals.

**Potential Impacts on Human Health and Disease**
The coordinated activity of this gene cluster suggests a high capacity for mediating cellular homeostasis in response to DNA damage and environmental stress. Because TP53 mutations are associated with various human cancers, including hereditary cancers like Li-Fraumeni syndrome, the functional integrity of this cluster is critical for preventing oncogenesis. The collective ability of these genes to induce apoptosis (via BAK1, BAX, and CDKN1A) and arrest the cell cycle (via CDKN1A, GADD45A, and GADD45B) serves as a primary defense against the proliferation of damaged cells. Conversely, the loss of coordinated regulation within this cluster could lead to impaired DNA repair, failure of growth arrest, and evasion of apoptosis, contributing to tumorigenesis.
