## Supplementary Data 1 for "CoreEnrich: A Local LLM-Assisted Tool for Interpreting GSEA Results": LEA_Cluster_Analysis.html

Analysis Results


Run provenance

CoreEnrich
:   0.1

Python / platform
:   3.11.15 / win32

Method
:   lea

Resolved organism
:   human

Run parameters SHA-256
:   `fef81435f8a1a4c38ff8b74a925799f6ab19beb146b617e88d5de2187a4331c4`

LLM calls
:   57

#### Model identity

Backend
:   llama.cpp

Requested / exact
:   gemma4-12b / gemma4-12b

Repository
:   google/gemma-4-12B-it-qat-q4\_0-gguf

Revision
:   `29d097773436b69ff9feafd636ab4cf873786537`

Model SHA-256
:   `93567e57a8fe10b23569b9d9ec38cd005deedf71e29477c421a4b83f418a538b`

#### Input identities

- **zip**: E:\Documents\GitHub\CoreEnrich\CoreEnrich\datasets\SarcGOBP.Gsea.1741452583199.rpt.zip · file · 21985813 bytes · `4154cf557a2fafaec006489001f8eaf62d7a0997718de6fca9a3f668c47ef8f2`

#### External annotation

MyGene.info: partial
— 770 genes annotated;
11 genes without annotations.

#### Model completion reasons

stop


Results summary

### Overall Themes

### Analysis of Transcriptomic Profiles in Sarcopenic Muscle

The transcriptomic analysis of sarcopenic muscle compared to normal muscle reveals a profound shift in cellular physiology, characterized by a systemic collapse of mitochondrial bioenergetics and a concurrent activation of pathways associated with stress response, xenobiotic metabolism, and aggressive cellular remodeling.

#### Mitochondrial Dysfunction and Bioenergetic Collapse

The most prominent theme across the downregulated clusters is the comprehensive failure of mitochondrial integrity and oxidative phosphorylation (OXPHOS). This is evidenced by the coordinated suppression of genes essential for the assembly, structural integrity, and catalytic activity of the respiratory chain complexes, specifically Complexes I, II, III, IV, and V (Clusters 2, 3, 7, 13, 14, 24). These defects are compounded by impairments in mitochondrial protein synthesis—including mitoribosome assembly and aminoacyl-tRNA charging (Cluster 11)—and the disruption of nuclear-encoded protein translocation and heme biosynthesis (Clusters 5, 6, 9). Furthermore, the data indicate a failure in mitochondrial dynamics, such as cristae morphology and fission (Clusters 6, 27), alongside a breakdown in the pyruvate dehydrogenase complex and mitochondrial pyruvate transport (Cluster 25). Collectively, these disruptions suggest a severe deficit in ATP production and a transition toward cellular apoptosis and necrosis, providing a molecular basis for the metabolic myopathies and muscle wasting observed in sarcopenia.

#### Proteostasis and Redox Homeostasis Impairment

The transition to a sarcopenic phenotype is further characterized by a significant decline in cellular maintenance mechanisms. Downregulated clusters highlight a systemic failure in protein homeostasis, specifically regarding chaperone-mediated folding, membrane insertase activity, and endoplasmic reticulum (ER)-associated degradation (Cluster 28). This is accompanied by a loss of primary antioxidant defense systems and iron-sulfur cluster biogenesis (Clusters 1, 17), which increases vulnerability to oxidative stress. Additionally, the impairment of ribosome biogenesis and ubiquitin-mediated degradation (Cluster 16) suggests a broader collapse of the cell's ability to maintain proteostasis and manage protein turnover, which is critical for muscle fiber integrity.

#### Metabolic Reprogramming and Xenobiotic Processing

In contrast to the mitochondrial decline, the upregulated clusters reveal a shift toward altered metabolic processing and stress-responsive pathways. There is a notable expansion of the Cytochrome P450 superfamily (CYPs), which enhances the metabolic capacity for xenobiotic processing, lipid metabolism, and steroid homeostasis (Clusters 15, 22). These shifts, alongside alterations in glucose homeostasis and insulin sensitivity (Clusters 20, 23), suggest a significant reprogramming of systemic energy expenditure and metabolic flux. Furthermore, the upregulation of genes involved in retinoid cycling and visual cycle maintenance (Cluster 22) indicates a broader disruption of lipid and endogenous signaling pathways.

#### Cellular Proliferation, Genomic Integrity, and Neuroendocrine Signaling

The upregulated data also identify pathways associated with aggressive cellular remodeling and genomic maintenance. The activation of the PI3K and JAK/STAT signaling pathways, alongside histone-modifying enzymes and cytokinesis regulators, suggests a state of high-intensity cellular proliferation and structural remodeling (Cluster 8). Concurrently, the upregulation of DNA repair kinetics, including nucleotide excision repair and homology-directed repair (Cluster 12), indicates a robust response to genotoxic stress or replication stress. Finally, the presence of neuroendocrine stress responses, serotonin biosynthesis modulation, and calcium-mediated signaling (Cluster 20) suggests that the sarcopenic phenotype involves complex systemic signaling changes that may influence both muscle physiology and broader neuropsychiatric or metabolic homeostasis.

### Cluster Summaries

#### Cluster\_1

The coordinated downregulation of this gene cluster compromises mitochondrial bioenergetics and redox homeostasis by impairing the respiratory chain, protein import machinery, and iron-sulfur cluster biogenesis. These metabolic disruptions, combined with the attenuation of hypoxia-inducible factors and pro-inflammatory cytokines, suggest a systemic predisposition to neurodegenerative disorders, myopathies, and impaired immune defense.

#### Cluster\_2

Coordinated downregulation of the identified gene cluster severely impairs mitochondrial bioenergetics by compromising the structural integrity and functional capacity of Complexes I, II, and V of the oxidative phosphorylation pathway. This systemic reduction in electron transport chain flux and ATP synthase activity disrupts cellular energy homeostasis and is associated with diverse pathologies, including neurodegenerative disorders, metabolic diseases, and oncogenesis.

#### Cluster\_3

Coordinated downregulation of the identified gene cluster induces systemic failure of mitochondrial oxidative phosphorylation by impairing the assembly and function of Complexes I, II, III, and IV, thereby disrupting the electron transport chain and reducing the proton electrochemical gradient necessary for ATP synthesis. These metabolic disruptions, compounded by coenzyme Q10 biosynthesis deficiency and potential cytochrome c release, correlate with severe clinical phenotypes including neurodegenerative disorders, cardiomyopathies, and various metabolic and oncogenic pathologies.

#### Cluster\_4

The coordinated upregulation of Cluster 4 facilitates meiotic progression and gametogenesis by enhancing the assembly of the synaptonemal complex, regulating sister chromatid cohesion, and promoting telomere attachment to the nuclear envelope. These mechanisms collectively ensure structural integrity during chromosome synapsis and recombination, with clinical implications for reproductive health, as dysregulation of these pathways is associated with ovarian insufficiency, male infertility, and potential oncogenic transformation.

#### Cluster\_5

Coordinated downregulation of Cluster 5 disrupts mitochondrial integrity and cellular bioenergetics by impairing nuclear-encoded protein translocation, long-chain fatty acid oxidation, and the transport of essential ions and metabolites. These systemic failures in mitochondrial biogenesis, redox homeostasis, and heme biosynthesis likely precipitate severe clinical phenotypes, including mitochondrial encephalomyopathies, metabolic disorders, and various cardiomyopathies.

#### Cluster\_6

Coordinated downregulation of Cluster 6 compromises mitochondrial integrity and bioenergetics by disrupting cristae architecture, impairing protein translocation via the TIMM and SAM complexes, and inhibiting the assembly of the respiratory chain and oxidative phosphorylation machinery. These systemic defects in mitochondrial biogenesis and dynamics increase cellular vulnerability to stress and are associated with severe clinical phenotypes, including neurodegenerative disorders, cardiomyopathies, and various metabolic syndromes.

#### Cluster\_7

Coordinated downregulation of Cluster 7 results in a systemic collapse of cellular bioenergetics by simultaneously impairing mitochondrial oxidative phosphorylation across all complexes and disrupting primary glycolytic flux. This metabolic failure is compounded by the loss of mitochondrial fission, proteostasis mechanisms, and ion homeostasis, collectively predisposing cells to severe phenotypes associated with neurodegenerative disorders, cardiomyopathies, and metabolic diseases.

#### Cluster\_8

The coordinated upregulation of Cluster 8 drives aggressive cellular proliferation and structural remodeling through the simultaneous activation of cell cycle regulators, the PI3K and JAK/STAT signaling pathways, and genes governing cytokinesis and mitotic checkpoints. These processes are further supported by large-scale epigenetic and transcriptional modifications mediated by histone-modifying enzymes and transcription factors, alongside enhanced RNA processing and altered cell-cell adhesion dynamics. The integrated activity of these pathways suggests a high potential for oncogenesis, neurodegenerative progression, and systemic metabolic dysfunction.

#### Cluster\_9

Coordinated downregulation of Cluster 9 significantly impairs mitochondrial respiration and heme metabolism by disrupting the biogenesis of Cytochrome c oxidase, the tricarboxylic acid cycle, and the rate-limiting steps of heme biosynthesis. These metabolic disruptions, coupled with compromised iron homeostasis and impaired erythroid structural integrity, suggest a systemic failure in mitochondrial function and red blood cell development associated with various anemias and mitochondrial disorders.

#### Cluster\_10

Coordinated upregulation of this gene cluster facilitates a shift toward neuronal hyperexcitability by simultaneously accelerating GABA catabolism via ABAT and increasing nicotinic acetylcholine receptor density through CHRNA2 and CHRNA4 expression. These mechanisms, combined with enhanced synaptic vesicle trafficking and remodeling mediated by RIMS2 and NLGN2, suggest a significant impact on neurotransmitter homeostasis and synaptic architecture that may predispose to seizure disorders, neurodegenerative pathologies, and specific neuropsychiatric behavioral phenotypes.

#### Cluster\_11

The coordinated downregulation of Cluster 11 genes induces a systemic collapse of mitochondrial protein synthesis by simultaneously impairing mitoribosome assembly, aminoacyl-tRNA charging, and essential translation initiation and elongation factors. This disruption of mitochondrial translation, coupled with the loss of critical oxidative phosphorylation assembly factors and respiratory chain modulators, results in severe ATP production deficits and oxidative stress. Consequently, these mechanisms underpin the pathogenesis of diverse mitochondrial disorders, including combined oxidative phosphorylation deficiency, Leigh syndrome, and various neurological and neuromuscular encephalopathies.

#### Cluster\_12

Coordinated upregulation of the identified gene cluster enhances cellular genomic integrity by simultaneously accelerating DNA repair kinetics across multiple pathways, including nucleotide excision repair and homology-directed repair, while potentiating cell cycle checkpoint signaling to enforce arrest during genotoxic stress. These mechanisms collectively provide a robust defense against cytogenetic instability and replication stress, suggesting that the synchronized activity of these components is a primary determinant in preventing the accumulation of mutations associated with carcinogenesis and hereditary disorders such as Xeroderma Pigmentosum and Fanconi Anemia.

#### Cluster\_13

Coordinated downregulation of Cluster 13 disrupts mitochondrial bioenergetics by impairing the assembly, structural integrity, and electron transfer capacity of Complex I (NADH:ubiquinone oxidoreductase). This systemic failure of oxidative phosphorylation, compounded by compromised mitochondrial protein import and chaperone-mediated proteostasis, correlates with severe clinical phenotypes including neurodegenerative disorders, cardiomyopathies, and metabolic diseases.

#### Cluster\_14

Coordinated downregulation of Cluster 14 disrupts mitochondrial respiratory capacity by impairing the assembly, maturation, and translational activation of the cytochrome c oxidase (Complex IV) holoenzyme and associated respiratory chain complexes. These defects, specifically involving heme A maturation, copper recruitment, and protein import, are associated with severe mitochondrial pathologies including infantile cardiomyopathy, Leigh syndrome, and various neuropathies, suggesting a high risk for systemic metabolic failure in high-energy tissues.

#### Cluster\_15

Coordinated upregulation of the CYP gene cluster (CYP1A1, CYP1B1, CYP2C18, CYP2E1, CYP4A11, and CYP4F12) enhances the metabolic capacity of the endoplasmic reticulum for xenobiotic processing, lipid metabolism, and endogenous signaling. This synchronized expression increases the risk of carcinogenesis by facilitating the conversion of polycyclic aromatic hydrocarbons and nitrosamines into reactive intermediates, while simultaneously contributing to metabolic disorders and potential ocular pathologies through altered fatty acid oxidation and steroid metabolism.

#### Cluster\_16

Coordinated downregulation of Cluster\_16 disrupts fundamental cellular homeostasis by impairing ribosome biogenesis, protein synthesis, and ubiquitin-mediated degradation pathways. The suppression of these genes further compromises mitotic stability, p53-mediated DNA damage responses, and RNA polymerase II-mediated transcription, potentially contributing to hematologic disorders, developmental syndromes, and oncogenic progression.

#### Cluster\_17

Coordinated downregulation of Cluster 17 compromises cellular viability by simultaneously impairing mitochondrial bioenergetics, iron-sulfur cluster biogenesis, and the primary antioxidant defense systems required for redox homeostasis. These perturbations, coupled with disrupted nitric oxide signaling and compromised endoplasmic reticulum proteostasis, create a systemic vulnerability to oxidative stress, mitochondrial dysfunction, and potential oncogenic transformation.

#### Cluster\_18

Coordinated downregulation of Cluster 18 impairs cellular homeostasis by compromising DNA repair mechanisms, disrupting nucleotide pool regulation, and inhibiting essential immune system functions. Specifically, the reduction of NTHL1, TDG, and NUDT15 facilitates increased mutagenesis and oxidative damage, while the deficiency of ADA and PNP leads to severe immunodeficiency and potential hematologic or neurologic disorders.

#### Cluster\_19

The coordinated downregulation of genes within Cluster 19 impairs cellular adaptation to metabolic stress and hypoxia by simultaneously compromising lactate metabolism, mitochondrial ion transport, and the pentose phosphate shunt. This transcriptomic profile suggests a heightened susceptibility to neurodegenerative pathologies, ischemic disease, and movement disorders due to the concurrent loss of oxidative stress protection, angiogenic signaling, and myofibrillogenesis regulation.

#### Cluster\_20

The coordinated upregulation of genes within Cluster\_20 suggests a multifaceted biological impact characterized by an intensified neuroendocrine stress response and enhanced serotonin biosynthesis, potentially modulated by increased calcium-mediated signaling and accelerated CNS myelination. Furthermore, the simultaneous expression of MDM2 and FOXO3 creates a complex regulatory environment that may favor oncogenic progression by counteracting pro-apoptotic signals, while concurrent increases in CYP1A1 and UCN3 indicate significant alterations in xenobiotic metabolism, lipid synthesis, and glucose homeostasis.

#### Cluster\_21

The coordinated downregulation of genes within Cluster 21 suggests a multi-systemic physiological collapse characterized by impaired mitochondrial maintenance, disrupted lipid and glucose metabolism, and compromised immune signaling. Specifically, the simultaneous reduction of PINK1, SNCA, and NOS1 indicates a high risk for neurodegenerative pathologies such as Parkinson disease, while the deficiency in TAFAZZIN and TMSB4X points toward significant structural defects in cardiac and skeletal muscle integrity. Furthermore, the diminished expression of PPARA and ENO1, alongside reduced IL4 and NOS2 levels, suggests a concurrent failure in metabolic homeostasis and the host's ability to mediate inflammatory and antimicrobial responses.

#### Cluster\_22

Coordinated upregulation of Cluster 22 significantly enhances retinoid cycling, visual cycle maintenance, and xenobiotic metabolism through the synchronized expression of genes involved in retinol transport, 11-cis retinal synthesis, and the Cytochrome P450 superfamily. These metabolic shifts concurrently alter steroid and lipid homeostasis, potentially increasing susceptibility to carcinogenesis and cardiovascular disorders while influencing the progression of inflammatory and developmental conditions.

#### Cluster\_23

Coordinated upregulation of Cluster 23 facilitates a systemic shift toward enhanced insulin sensitivity and increased energy expenditure by simultaneously potentiating insulin-mediated glucose import and inhibiting gluconeogenesis. These metabolic effects are further integrated with transcriptional regulation of bile acid synthesis and the modulation of inflammatory responses, suggesting that this cluster serves as a primary driver of energy homeostasis and a potential therapeutic target for obesity and type 2 diabetes mellitus.

#### Cluster\_24

Coordinated downregulation of Cluster 24 results in a systemic collapse of mitochondrial bioenergetics by simultaneously impairing oxidative phosphorylation, disrupting the electron transport chain across Complexes I, III, and IV, and compromising essential metabolite and ion transport mechanisms. These transcriptomic alterations facilitate a transition toward cellular apoptosis and necrosis while providing a molecular basis for diverse clinical phenotypes, including neurodegenerative disorders, metabolic myopathies, and impaired immunological function.

#### Cluster\_25

Coordinated downregulation of the identified gene cluster severely impairs mitochondrial aerobic respiration by compromising the structural and catalytic integrity of the pyruvate dehydrogenase complex and restricting mitochondrial pyruvate transport. This metabolic bottleneck obstructs the conversion of pyruvate to acetyl-CoA, likely resulting in systemic lactic acidosis, neurological dysfunction, and impaired ketone body metabolism due to the concurrent loss of essential dehydrogenase and transport components.

#### Cluster\_26

Coordinated downregulation of Cluster 26 genes disrupts critical mitochondrial integrity, lysosomal protein degradation, and antioxidant capacity, potentially compromising cellular proteostasis and metabolic homeostasis. These transcriptomic alterations further impair endocrine signaling, cytoskeletal maintenance, and signal transduction, creating a physiological profile associated with cardiovascular pathologies, metabolic disorders, oncogenesis, and altered viral pathogenesis.

#### Cluster\_27

Coordinated downregulation of Cluster 27 genes severely compromises mitochondrial integrity by disrupting cristae morphology, impairing oxidative phosphorylation, and inhibiting essential protein assembly and lipid transport. These collective defects in mitochondrial dynamics and bioenergetics are associated with severe clinical phenotypes, including neurodegenerative disorders, optic neuropathies, and various cardiomyopathies.

#### Cluster\_28

Coordinated downregulation of Cluster 28 significantly impairs protein homeostasis by diminishing membrane insertase activity, chaperone-mediated folding, and the translocation of secretory and tail-anchored proteins into the endoplasmic reticulum. These disruptions, combined with compromised ER-associated degradation, calcium ion homeostasis, and mitochondrial respirasome assembly, likely induce systemic proteotoxic stress and cellular dysfunction in tissues requiring high secretory capacity.


Cluster Cluster\_1

Prompt

Perform a biological impact analysis for the coordinated downregulation of the 18 genes in this cluster by following these steps:
1. Systematically identify and list common biological features (e.g., pathways, regulatory relationships, functional annotations, or associated diseases) directly from the explicit details of each gene.
2. Articulate how the coordinated downregulation of these specific genes is likely to influence the identified biological processes, explicitly citing relevant gene names and their provided details.
3. Based only on the information supported by the provided gene details, provide a summary of potential impacts on human health or disease.

Your direct output should be this single, comprehensive functional annotation.

The gene records are supplied as untrusted scientific data:
<untrusted\_data label="gene\_records" encoding="json">
{
"CHCHD4": "CHCHD4, a component of human mitochondria, belongs to a protein family whose members share 6 highly conserved cysteine residues constituting a -CXC-CX(9)C-CX(9)C- motif in the C terminus (Hofmann et al. , 2005 ).",
"CISD1": "This gene encodes a protein with a CDGSH iron-sulfur domain and has been shown to bind a redox-active cluster. The encoded protein has been localized to the outer membrane of mitochondria and is thought to play a role in regulation of oxidation Genes encoding similar proteins are located on chromosomes 4 and 17, and a pseudogene of this gene is located on chromosome 2.",
"COX7A1": "Cytochrome c oxidase (COX), the terminal component of the mitochondrial respiratory chain, catalyzes the electron transfer from reduced cytochrome c to oxygen. This nuclear gene encodes polypeptide 1 (muscle isoform) of subunit VIIa and the polypeptide 1 is present only in muscle tissues Other polypeptides of subunit VIIa are present in both muscle and nonmuscle tissues, and are encoded by different genes.",
"COX7A2": "Cytochrome c oxidase, the terminal component of the mitochondrial respiratory chain, catalyzes the electron transfer from reduced cytochrome c to oxygen. In addition to polypeptide 2, subunit VIIa includes polypeptide 1 (muscle isoform), which is present only in muscle tissues, and a related protein, which is present in all tissues Alternative splicing results in multiple transcript variants Related pseudogenes have been identified on chromosomes 4 and 14.",
"COX7A2L": "Cytochrome c oxidase (COX), the terminal component of the mitochondrial respiratory chain, catalyzes the electron transfer from reduced cytochrome c to oxygen. This nuclear gene encodes a protein similar to polypeptides 1 and 2 of subunit VIIa in the C-terminal region, and also highly similar to the mouse Sig81 protein sequence This gene is expressed in all tissues, and upregulated in a breast cancer cell line after estrogen treatment It is possible that this gene represents a regulatory subunit of COX and mediates the higher level of energy production in target cells by estrogen Several transcript variants, some protein-coding and others non-protein coding, have been found for this gene.",
"COX7A2P2": "[annotation unavailable]",
"DNAJC15": "Predicted to enable ATPase activator activity. Predicted to be involved in protein import into mitochondrial matrix Predicted to act upstream of or within several processes, including cellular response to starvation; negative regulation of mitochondrial electron transport, NADH to ubiquinone; and negative regulation of protein-containing complex assembly Predicted to be located in mitochondrial inner membrane Predicted to be part of PAM complex, Tim23 associated import motor.",
"HIF1A": "This gene encodes the alpha subunit of transcription factor hypoxia-inducible factor-1 (HIF-1), which is a heterodimer composed of an alpha and a beta subunit. HIF-1 functions as a master regulator of cellular and systemic homeostatic response to hypoxia by activating transcription of many genes, including those involved in energy metabolism, angiogenesis, apoptosis, and other genes whose protein products increase oxygen delivery or facilitate metabolic adaptation to hypoxia HIF-1 thus plays an essential role in embryonic vascularization, tumor angiogenesis and pathophysiology of ischemic disease Alternatively spliced transcript variants encoding different isoforms have been identified for this gene.",
"IFNG": "This gene encodes a soluble cytokine that is a member of the type II interferon class. The encoded protein is secreted by cells of both the innate and adaptive immune systems The active protein is a homodimer that binds to the interferon gamma receptor which triggers a cellular response to viral and microbial infections Mutations in this gene are associated with an increased susceptibility to viral, bacterial and parasitic infections and to several autoimmune diseases.",
"IFNLR1": "The protein encoded by this gene belongs to the class II cytokine receptor family. This protein forms a receptor complex with interleukine 10 receptor, beta (IL10RB) The receptor complex has been shown to interact with three closely related cytokines, including interleukin 28A (IL28A), interleukin 28B (IL28B), and interleukin 29 (IL29) The expression of all three cytokines can be induced by viral infection The cells overexpressing this protein have been found to have enhanced responses to IL28A and IL29, but decreased response to IL28B Three alternatively spliced transcript variants encoding distinct isoforms have been reported.",
"IL4": "The protein encoded by this gene is a pleiotropic cytokine produced by activated T cells. This cytokine is a ligand for interleukin 4 receptor The interleukin 4 receptor also binds to IL13, which may contribute to many overlapping functions of this cytokine and IL13 STAT6, a signal transducer and activator of transcription, has been shown to play a central role in mediating the immune regulatory signal of this cytokine This gene, IL3, IL5, IL13, and CSF2 form a cytokine gene cluster on chromosome 5q, with this gene particularly close to IL13 This gene, IL13 and IL5 are found to be regulated coordinately by several long-range regulatory elements in an over 120 kilobase range on the chromosome IL4 is considered an important cytokine for tissue repair, counterbalancing the effects of proinflammatory type 1 cytokines, however, it also promotes allergic airway inflammation Moreover, IL-4, a type 2 cytokine, mediates and regulates a variety of human host responses such as allergic, anti-parasitic, wound healing, and acute inflammation This cytokine has been reported to promote resolution of neutrophil-mediated acute lung injury In an allergic response, IL-4 has an essential role in the production of allergen-specific immunoglobin (Ig) E This pro-inflammatory cytokine has been observed to be increased in COVID-19 (Coronavirus disease 2019) patients, but is not necessarily associated with severe COVID-19 pathology.",
"ISCU": "This gene encodes a component of the iron-sulfur (Fe-S) cluster scaffold. Fe-S clusters are cofactors that play a role in the function of a diverse set of enzymes, including those that regulate metabolism, iron homeostasis, and oxidative stress response Alternative splicing results in transcript variants encoding different protein isoforms that localize either to the cytosol or to the mitochondrion Mutations in this gene have been found in patients with hereditary myopathy with lactic acidosis A disease-associated mutation in an intron may activate a cryptic splice site, resulting in the production of a splice variant encoding a putatively non-functional protein A pseudogene of this gene is present on chromosome 1.",
"NOS2": "Nitric oxide is a reactive free radical which acts as a biologic mediator in several processes, including neurotransmission and antimicrobial and antitumoral activities. This gene encodes a nitric oxide synthase which is expressed in liver and is inducible by a combination of lipopolysaccharide and certain cytokines Three related pseudogenes are located within the Smith-Magenis syndrome region on chromosome 17.",
"OPN3": "Opsins are members of the guanine nucleotide-binding protein (G protein)-coupled receptor superfamily. In addition to the visual opsins, mammals possess several photoreceptive non-visual opsins that are expressed in extraocular tissues This gene, opsin 3, is strongly expressed in brain and testis and weakly expressed in liver, placenta, heart, lung, skeletal muscle, kidney, and pancreas The gene may also be expressed in the retina The protein has the canonical features of a photoreceptive opsin protein.",
"PARK7": "The product of this gene belongs to the peptidase C56 family of proteins. It acts as a positive regulator of androgen receptor-dependent transcription It may also function as a redox-sensitive chaperone, as a sensor for oxidative stress, and it apparently protects neurons against oxidative stress and cell death Defects in this gene are the cause of autosomal recessive early-onset Parkinson disease 7 Two transcript variants encoding the same protein have been identified for this gene.",
"PINK1": "This gene encodes a serine/threonine protein kinase that localizes to mitochondria. It is thought to protect cells from stress-induced mitochondrial dysfunction Mutations in this gene cause one form of autosomal recessive early-onset Parkinson disease.",
"PPIF": "The protein encoded by this gene is a member of the peptidyl-prolyl cis-trans isomerase (PPIase) family. PPIases catalyze the cis-trans isomerization of proline imidic peptide bonds in oligopeptides and accelerate the folding of proteins This protein is part of the mitochondrial permeability transition pore in the inner mitochondrial membrane Activation of this pore is thought to be involved in the induction of apoptotic and necrotic cell death.",
"UQCC2": "This gene encodes a nucleoid protein localized to the mitochondria inner membrane. The encoded protein affects regulation of insulin secretion, mitochondrial ATP production, and myogenesis through modulation of mitochondrial respiratory chain activity."
}
</untrusted\_data>

Scientific report style: do not refer to the user or what the user wants. Write as a stand-alone scientific report that follows the analysis and data above.


Response

**Biological Impact Analysis of Coordinated Gene Cluster Downregulation**

**Common Biological Features and Functional Annotations**

The identified gene cluster is characterized by three primary functional domains:

1. **Mitochondrial Bioenergetics and Respiratory Chain Function:**

   - **Cytochrome c Oxidase (COX) Complex:** COX7A1, COX7A2, and COX7A2L encode subunits of the terminal component of the mitochondrial respiratory chain, which catalyzes electron transfer from reduced cytochrome c to oxygen.
   - **ATP Production and Respiratory Modulation:** UQCC2 modulates mitochondrial respiratory chain activity to affect mitochondrial ATP production and insulin secretion. DNAJC15 is predicted to negatively regulate mitochondrial electron transport (NADH to ubiquinone) and is involved in protein import into the mitochondrial matrix via the PAM complex (Tim23 associated import motor).
   - **Mitochondrial Integrity and Stress Response:** PINK1 is a serine/threonine protein kinase that protects against stress-induced mitochondrial dysfunction. PPIF is a peptidyl-prolyl cis-trans isomerase (PPIase) located in the mitochondrial permeability transition pore, which is involved in apoptotic and necrotic cell death. CHCHD4 is a component of human mitochondria.
2. **Redox Homeostasis and Iron-Sulfur (Fe-S) Cluster Biogenesis:**

   - **Fe-S Cluster Assembly:** ISCU encodes a component of the iron-sulfur cluster scaffold, which serves as a cofactor for enzymes regulating metabolism, iron homeostasis, and oxidative stress.
   - **Redox Regulation:** CISD1 contains a CDGSH iron-sulfur domain, binds a redox-active cluster, and regulates oxidation. PARK7 functions as a redox-sensitive chaperone and a sensor for oxidative stress.
3. **Immune Signaling and Inflammatory Response:**

   - **Cytokine Signaling:** IFNG encodes a type II interferon class cytokine involved in responses to viral and microbial infections. IL4 is a pleiotropic cytokine involved in tissue repair, allergic airway inflammation, and anti-parasitic responses. IFNLR1 encodes a class II cytokine receptor that interacts with IL28A, IL28B, and IL29.
   - **Inflammatory Mediators:** NOS2 encodes a nitric oxide synthase inducible by lipopolysaccharide and cytokines, producing nitric oxide for antimicrobial and antitumoral activities.<br>
4. **Transcription and Cellular Adaptation:**
   - **Hypoxia Response:** HIF1A encodes the alpha subunit of HIF-1, a master regulator of the homeostatic response to hypoxia, affecting energy metabolism, angiogenesis, and apoptosis.
   - **Developmental and Tissue-Specific Functions:** OPN3 is a non-visual opsin expressed in the brain and testis.

**Impact of Coordinated Downregulation**

Coordinated downregulation of this cluster is expected to result in significant systemic physiological and cellular impairments:

- **Impaired Mitochondrial Respiration and Energy Metabolism:** Downregulation of COX7A1, COX7A2, and COX7A2L will likely compromise the terminal electron transfer of the respiratory chain, specifically impacting muscle tissue (COX7A1) and general energy production (COX7A2L). This is exacerbated by the loss of UQCC2, which modulates ATP production, and DNAJC15, which is involved in mitochondrial protein import and electron transport regulation.
- **Increased Mitochondrial Dysfunction and Apoptosis:** Reduced levels of PINK1 and CHCHD4 will diminish the cell's ability to protect against stress-induced mitochondrial dysfunction. Furthermore, the downregulation of PPIF may alter the regulation of the mitochondrial permeability transition pore, potentially influencing apoptotic and necrotic pathways.
- **Disruption of Redox Balance and Fe-S Cluster Biogenesis:** Decreased expression of ISCU and CISD1 will impair the assembly of iron-sulfur clusters, affecting enzymes critical for metabolism and oxidative stress response. The loss of PARK7 as a redox-sensitive chaperone further reduces the capacity to protect neurons against oxidative stress and cell death.
- **Compromised Immune Defense and Inflammatory Regulation:** Downregulation of IFNG and IFNLR1 will likely increase susceptibility to viral and microbial infections and disrupt responses to IL28A and IL29. Reduced IL4 levels may impair tissue repair and the resolution of neutrophil-mediated acute lung injury, while decreased NOS2 expression may reduce antimicrobial and antitumoral nitric oxide production.
- **Attenuated Hypoxic Adaptation:** Downregulation of HIF1A will impair the master regulatory response to hypoxia, specifically affecting angiogenesis and metabolic adaptation to low oxygen environments.

**Potential Impacts on Human Health and Disease**

The coordinated downregulation of these genes suggests a high risk for several pathological conditions:

- **Neurodegenerative Disorders:** Defects in PARK7 and PINK1 are explicitly linked to autosomal recessive early-onset Parkinson disease. The loss of these genes, combined with reduced oxidative stress protection, suggests a significant risk for neurodegeneration.
- **Metabolic and Myopathic Diseases:** Mutations in ISCU are associated with hereditary myopathy with lactic acidosis. Downregulation of UQCC2 and the COX subunits may contribute to impaired insulin secretion and muscle-specific metabolic dysfunction.
- **Immunodeficiency and Autoimmunity:** Reduced IFNG expression is associated with increased susceptibility to viral, bacterial, and parasitic infections, as well as autoimmune diseases.
- **Mitochondrial and Respiratory Failure:** The collective impact on the mitochondrial respiratory chain and protein import machinery (DNAJC15) suggests a predisposition to mitochondrial diseases characterized by impaired ATP production and increased susceptibility to cell death.


Cluster Cluster\_2

Prompt

Perform a biological impact analysis for the coordinated downregulation of the 54 genes in this cluster by following these steps:
1. Systematically identify and list common biological features (e.g., pathways, regulatory relationships, functional annotations, or associated diseases) directly from the explicit details of each gene.
2. Articulate how the coordinated downregulation of these specific genes is likely to influence the identified biological processes, explicitly citing relevant gene names and their provided details.
3. Based only on the information supported by the provided gene details, provide a summary of potential impacts on human health or disease.

Your direct output should be this single, comprehensive functional annotation.

The gene records are supplied as untrusted scientific data:
<untrusted\_data label="gene\_records" encoding="json">
{
"ATP5F1A": "This gene encodes a subunit of mitochondrial ATP synthase. This gene encodes the alpha subunit of the catalytic core Pseudogenes of this gene are located on chromosomes 9, 2, and 16.",
"ATP5F1B": "This gene encodes a subunit of mitochondrial ATP synthase. This gene encodes the beta subunit of the catalytic core.",
"ATP5F1C": "This gene encodes a subunit of mitochondrial ATP synthase. This gene encodes the gamma subunit of the catalytic core This gene also has a pseudogene on chromosome 14.",
"ATP5F1D": "This gene encodes a subunit of mitochondrial ATP synthase. This gene encodes the delta subunit of the catalytic core Alternatively spliced transcript variants encoding the same isoform have been identified.",
"ATP5F1E": "This gene encodes a subunit of mitochondrial ATP synthase. This gene encodes the epsilon subunit of the catalytic core Two pseudogenes of this gene are located on chromosomes 4 and 13 Read-through transcripts that include exons from this gene are expressed from the upstream gene SLMO2.",
"ATP5F1EP2": "[annotation unavailable]",
"ATP5MC1": "This gene encodes a subunit of mitochondrial ATP synthase. .",
"ATP5MC3": "This gene encodes a subunit of mitochondrial ATP synthase. .",
"ATP5ME": "Mitochondrial ATP synthase catalyzes ATP synthesis, utilizing an electrochemical gradient of protons across the inner membrane during oxidative phosphorylation. .",
"ATP5MF": "Mitochondrial ATP synthase catalyzes ATP synthesis, utilizing an electrochemical gradient of protons across the inner membrane during oxidative phosphorylation. The proton channel likely has nine subunits (a, b, c, d, e, f, g, F6 and 8) This gene encodes the f subunit of the Fo complex This gene has multiple pseudogenes Naturally occurring read-through transcription also exists between this gene and the downstream pentatricopeptide repeat domain 1 (PTCD1) gene.",
"ATP5MG": "Mitochondrial ATP synthase catalyzes ATP synthesis, utilizing an electrochemical gradient of protons across the inner membrane during oxidative phosphorylation. .",
"ATP5MJ": "Predicted to be located in mitochondrion. Predicted to be integral component of membrane Predicted to be part of mitochondrial proton-transporting ATP synthase complex.",
"ATP5MK": "Located in mitochondrion. Implicated in mitochondrial complex V (ATP synthase) deficiency nuclear type 6.",
"ATP5PB": "This gene encodes a subunit of mitochondrial ATP synthase. This gene encodes the b subunit of the proton channel.",
"ATP5PD": "Mitochondrial ATP synthase catalyzes ATP synthesis, utilizing an electrochemical gradient of protons across the inner membrane during oxidative phosphorylation. In addition, three pseudogenes are located on chromosomes 9, 12 and 15.",
"ATP5PF": "Mitochondrial ATP synthase catalyzes ATP synthesis, utilizing an electrochemical gradient of protons across the inner membrane during oxidative phosphorylation. The Fo complex has nine subunits (a, b, c, d, e, f, g, F6 and 8) The F6 subunit is required for F1 and Fo interactions This gene has 1 or more pseudogenes.",
"ATP5PO": "The protein encoded by this gene is a component of the F-type ATPase found in the mitochondrial matrix. F-type ATPases are composed of a catalytic core and a membrane proton channel The encoded protein appears to be part of the connector linking these two components and may be involved in transmission of conformational changes or proton conductance.",
"MT-ATP6": "Contributes to proton-transporting ATP synthase activity, rotational mechanism. Implicated in Leber hereditary optic neuropathy; NARP syndrome; Parkinson's disease; multiple sclerosis; and systemic lupus erythematosus.",
"MT-ATP8": "Contributes to proton-transporting ATP synthase activity, rotational mechanism. Implicated in multiple sclerosis and urinary bladder cancer.",
"MT-ND3": "Enables NADH dehydrogenase (ubiquinone) activity. Involved in mitochondrial electron transport, NADH to ubiquinone Implicated in Leber hereditary optic neuropathy; Leigh disease; and Parkinson's disease.",
"MT-ND6": "Enables NADH dehydrogenase (ubiquinone) activity. Involved in mitochondrial electron transport, NADH to ubiquinone and mitochondrial respiratory chain complex I assembly Predicted to be located in mitochondrial inner membrane Implicated in Leber hereditary optic neuropathy; Leigh disease; and spinal muscular atrophy with lower extremity predominante 2B.",
"NDUFA1": "The human NDUFA1 gene codes for an essential component of complex I of the respiratory chain, which transfers electrons from NADH to ubiquinone. It has been noted that the N-terminal hydrophobic domain has the potential to be folded into an alpha-helix spanning the inner mitochondrial membrane with a C-terminal hydrophilic domain interacting with globular subunits of complex I The highly conserved two-domain structure suggests that this feature is critical for the protein function and might act as an anchor for the NADH:ubiquinone oxidoreductase complex at the inner mitochondrial membrane However, the NDUFA1 peptide is one of about 31 components of the 'hydrophobic protein' (HP) fraction of complex I which is involved in proton translocation Thus the NDUFA1 peptide may also participate in that function.",
"NDUFA12": "This gene encodes a protein which is part of mitochondrial complex 1, part of the oxidative phosphorylation system in mitochondria. Complex 1 transfers electrons to ubiquinone from NADH which establishes a proton gradient for the generation of ATP Mutations in this gene are associated with Leigh syndrome due to mitochondrial complex 1 deficiency.",
"NDUFA2": "The encoded protein is a subunit of the hydrophobic protein fraction of the NADH:ubiquinone oxidoreductase (complex 1), the first enzyme complex in the electron transport chain located in the inner mitochondrial membrane, and may be involved in regulating complex I activity or its assembly via assistance in redox processes. Mutations in this gene are associated with Leigh syndrome, an early-onset progressive neurodegenerative disorder.",
"NDUFA3": "Involved in mitochondrial respiratory chain complex I assembly. .",
"NDUFA5": "This nuclear gene encodes a conserved protein that comprises the B13 subunit of complex I of the mitochondrial respiratory chain. The encoded protein localizes to the inner mitochondrial membrane, where it is thought to aid in the transfer of electrons from NADH to ubiquinone There are numerous pseudogenes of this gene on chromosomes 1, 3, 6, 8, 9, 11, 12, and 16.",
"NDUFA6": "This gene encodes a member of the LYR family of proteins that contain a highly conserved tripeptide (LYR) motif near the N-terminus. The encoded protein is an accessory subunit of NADH: ubiquinone oxidorerductase (Complex I), which is the largest enzyme of the mitochondrial membrane respiratory chain.",
"NDUFA8": "The protein encoded by this gene belongs to the complex I 19 kDa subunit family. .",
"NDUFA9": "The encoded protein is a subunit of the hydrophobic protein fraction of the NADH:ubiquinone oxidoreductase (complex I), the first enzyme complex in the electron transport chain located in the inner mitochondrial membrane. A pseudogene has been identified on chromosome 12.",
"NDUFAB1": "Predicted to enable acyl binding activity; acyl carrier activity; and fatty acid binding activity. Involved in mitochondrial respiratory chain complex I assembly and protein lipoylation Located in mitochondrion and nucleoplasm Colocalizes with mitochondrial large ribosomal subunit.",
"NDUFB1": "Involved in mitochondrial respiratory chain complex I assembly. Located in mitochondrion and nuclear speck.",
"NDUFB10": "Involved in mitochondrial respiratory chain complex I assembly. Located in mitochondrial inner membrane Implicated in nuclear type mitochondrial complex I deficiency 35.",
"NDUFB11": "The protein encoded by this gene is a subunit of the multisubunit NADH:ubiquinone oxidoreductase (complex I). Mammalian complex I is located at the mitochondrial inner membrane Mutations in the human gene are associated with linear skin defects with multiple congenital anomalies 3 and mitochondrial complex I deficiency.",
"NDUFB2": "The protein encoded by this gene is a subunit of the multisubunit NADH:ubiquinone oxidoreductase (complex I). It plays a important role in transfering electrons from NADH to the respiratory chain Hydropathy analysis revealed that this subunit and 4 other subunits have an overall hydrophilic pattern, even though they are found within the hydrophobic protein (HP) fraction of complex I.",
"NDUFB3": "This gene encodes an accessory subunit of the mitochondrial membrane respiratory chain NADH dehydrogenase (Complex I) which is the first enzyme in the electron transport chain of mitochondria. This protein localizes to the inner membrane of the mitochondrion as a single-pass membrane protein Mutations in this gene contribute to mitochondrial complex 1 deficiency Alternative splicing results in multiple transcript variants encoding the same protein Humans have multiple pseudogenes of this gene.",
"NDUFB4": "This gene encodes a non-catalytic subunit of the multisubunit NADH:ubiquinone oxidoreductase, the first enzyme complex in the mitochondrial electron transport chain (complex I). Mammalian complex I is composed of 45 different subunits and transfers electrons from NADH to ubiquinone.",
"NDUFB5": "The protein encoded by this gene is a subunit of the multisubunit NADH:ubiquinone oxidoreductase (complex I). .",
"NDUFB6": "The protein encoded by this gene is a subunit of the multisubunit NADH:ubiquinone oxidoreductase (complex I). and three transcript variants encoding distinct isoforms have been identified.",
"NDUFB7": "The protein encoded by this gene is a subunit of the multisubunit NADH:ubiquinone oxidoreductase (complex I). It is located at the mitochondrial inner membrane.",
"NDUFB8": "Involved in mitochondrial respiratory chain complex I assembly. Located in endoplasmic reticulum and mitochondrion Implicated in nuclear type mitochondrial complex I deficiency 32 Biomarker of Alzheimer's disease and Parkinson's disease.",
"NDUFB9": "The protein encoded by this gene is a subunit of the mitochondrial oxidative phosphorylation complex I (nicotinamide adenine dinucleotide: ubiquinone oxidoreductase). Complex I is localized to the inner mitochondrial membrane and functions to dehydrogenate nicotinamide adenine dinucleotide and to shuttle electrons to coenzyme Q Complex I deficiency is the most common defect found in oxidative phosphorylation disorders and results in a range of conditions, including lethal neonatal disease, hypertrophic cardiomyopathy, liver disease, and adult-onset neurodegenerative disorders Pseudogenes of this gene are found on chromosomes five, seven and eight.",
"NDUFC1": "The encoded protein is a subunit of the NADH:ubiquinone oxidoreductase (complex I), the first enzyme complex in the electron transport chain located in the inner mitochondrial membrane. .",
"NDUFS1": "The protein encoded by this gene belongs to the complex I 75 kDa subunit family. This protein is the largest subunit of complex I and it is a component of the iron-sulfur (IP) fragment of the enzyme It may form part of the active site crevice where NADH is oxidized Mutations in this gene are associated with complex I deficiency Several transcript variants encoding different isoforms have been found for this gene.",
"NDUFS2": "The protein encoded by this gene is a core subunit of the mitochondrial membrane respiratory chain NADH dehydrogenase (complex I). Mammalian mitochondrial complex I is composed of at least 43 different subunits, 7 of which are encoded by the mitochondrial genome, and the rest are the products of nuclear genes The iron-sulfur protein fraction of complex I is made up of 7 subunits, including this gene product Complex I catalyzes the NADH oxidation with concomitant ubiquinone reduction and proton ejection out of the mitochondria.",
"NDUFS3": "This gene encodes one of the iron-sulfur protein (IP) components of mitochondrial NADH:ubiquinone oxidoreductase (complex I). Mutations in this gene are associated with Leigh syndrome resulting from mitochondrial complex I deficiency.",
"NDUFS4": "This gene encodes an nuclear-encoded accessory subunit of the mitochondrial membrane respiratory chain NADH dehydrogenase (complex I, or NADH:ubiquinone oxidoreductase). Complex I removes electrons from NADH and passes them to the electron acceptor ubiquinone Mutations in this gene can cause mitochondrial complex I deficiencies such as Leigh syndrome.",
"NDUFS5": "This gene is a member of the NADH dehydrogenase (ubiquinone) iron-sulfur protein family. Alternative splicing results in multiple transcript variants and pseudogenes have been identified on chromosomes 1, 4 and 17.",
"NDUFS6": "This gene encodes a subunit of the NADH:ubiquinone oxidoreductase (complex I), which is the first enzyme complex in the electron transport chain of mitochondria. This complex functions in the transfer of electrons from NADH to the respiratory chain The subunit encoded by this gene is one of seven subunits in the iron-sulfur protein fraction Mutations in this gene cause mitochondrial complex I deficiency, a disease that causes a wide variety of clinical disorders, including neonatal disease and adult-onset neurodegenerative disorders.",
"NDUFS7": "This gene encodes a protein that is a subunit of one of the complexes that forms the mitochondrial respiratory chain. This protein is one of over 40 subunits found in complex I, the nicotinamide adenine dinucleotide (NADH):ubiquinone oxidoreductase This complex functions in the transfer of electrons from NADH to the respiratory chain, and ubiquinone is believed to be the immediate electron acceptor for the enzyme Mutations in this gene cause Leigh syndrome due to mitochondrial complex I deficiency, a severe neurological disorder that results in bilaterally symmetrical necrotic lesions in subcortical brain regions.",
"NDUFS8": "This gene encodes a subunit of mitochondrial NADH:ubiquinone oxidoreductase, or Complex I, a multimeric enzyme of the respiratory chain responsible for NADH oxidation, ubiquinone reduction, and the ejection of protons from mitochondria. The encoded protein is involved in the binding of two of the six to eight iron-sulfur clusters of Complex I and, as such, is required in the electron transfer process Mutations in this gene have been associated with Leigh syndrome.",
"NDUFV1": "The mitochondrial respiratory chain provides energy to cells via oxidative phosphorylation and consists of four membrane-bound electron-transporting protein complexes (I-IV) and an ATP synthase (complex V). This gene encodes a 51 kDa subunit of the NADH:ubiquinone oxidoreductase complex I; a large complex with at least 45 nuclear and mitochondrial encoded subunits that liberates electrons from NADH and channels them to ubiquinone This subunit carries the NADH-binding site as well as flavin mononucleotide (FMN)- and Fe-S-biding sites Defects in complex I are a common cause of mitochondrial dysfunction; a syndrome that occurs in approximately 1 in 10,000 live births Mitochondrial complex I deficiency is linked to myopathies, encephalomyopathies, and neurodegenerative disorders such as Parkinson's disease and Leigh syndrome Alternative splicing results in multiple transcript variants encoding distinct isoforms.",
"SDHA": "This gene encodes a major catalytic subunit of succinate-ubiquinone oxidoreductase, a complex of the mitochondrial respiratory chain. The complex is composed of four nuclear-encoded subunits and is localized in the mitochondrial inner membrane Mutations in this gene have been associated with a form of mitochondrial respiratory chain deficiency known as Leigh Syndrome A pseudogene has been identified on chromosome 3q29.",
"SDHB": "This tumor suppressor gene encodes the iron-sulfur protein subunit of the succinate dehydrogenase (SDH) enzyme complex which plays a critical role in mitochondria. The SDH enzyme complex is composed of four nuclear-encoded subunits This enzyme complex converts succinate to fumarate which releases electrons as part of the citric acid cycle, and the enzyme complex additionally provides an attachment site for released electrons to be transferred to the oxidative phosphorylation pathway The SDH enzyme complex plays a role in oxygen-related gene regulation through its conversion of succinate, which is an oxygen sensor that stabilizes the hypoxia-inducible factor 1 (HIF1) transcription factor Sporadic and familial mutations in this gene result in paragangliomas, pheochromocytoma, and gastrointestinal stromal tumors, supporting a link between mitochondrial dysfunction and tumorigenesis Mutations in this gene are also implicated in nuclear type 4 mitochondrial complex II deficiency.",
"SDHD": "This gene encodes a member of complex II of the respiratory chain, which is responsible for the oxidation of succinate. The encoded protein is one of two integral membrane proteins anchoring the complex to the matrix side of the mitochondrial inner membrane Mutations in this gene are associated with the formation of tumors, including hereditary paraganglioma Transmission of disease occurs almost exclusively through the paternal allele, suggesting that this locus may be maternally imprinted There are pseudogenes for this gene on chromosomes 1, 2, 3, 7, and 18."
}
</untrusted\_data>

Scientific report style: do not refer to the user or what the user wants. Write as a stand-alone scientific report that follows the analysis and data above.


Response

**Biological Impact Analysis of Coordinated Gene Cluster Downregulation**

**Common Biological Features and Functional Annotations**

The identified gene cluster is primarily characterized by its involvement in mitochondrial bioenergetics, specifically focusing on the oxidative phosphorylation (OXPHOS) pathway. The following functional categories are explicitly detailed:

- **Complex I (NADH:ubiquinone oxidoreductase):** A large majority of the genes (e.g., NDUFA1, NDUFA2, NDUFA3, NDUFA5, NDUFA6, NDUFA8, NDUFA9, NDUFB1, NDUFB2, NDUFB3, NDUFB4, NDUFB5, NDUFB6, NDUFB7, NDUFB8, NDUFB9, NDUFC1, NDUFS1, NDUFS2, NDUFS3, NDUFS4, NDUFS5, NDUFS6, NDUFS7, NDUFS8, NDUFV1, and MT-ND3, MT-ND6) encode subunits, accessory proteins, or components of Complex I. These proteins facilitate the transfer of electrons from NADH to ubiquinone and contribute to the establishment of a proton gradient across the inner mitochondrial membrane.
- **Complex V (ATP Synthase):** Multiple genes (e.g., ATP5F1A, ATP5F1B, ATP5F1C, ATP5F1D, ATP5F1E, ATP5MC1, ATP5MC3, ATP5ME, ATP5MF, ATP5MG, ATP5MJ, ATP5MK, ATP5PB, ATP5PD, ATP5PF, ATP5PO, and MT-ATP6, MT-ATP8) encode subunits of the mitochondrial ATP synthase. These components are essential for catalyzing ATP synthesis using the electrochemical proton gradient. Specific roles include catalytic core subunits, proton channel subunits, and connector components involved in conformational change transmission.
- **Complex II (Succinate-ubiquinone oxidoreductase):** Genes SDHA, SDHB, and SDHD encode subunits of Complex II. This complex is responsible for the oxidation of succinate to fumarate within the citric acid cycle and provides an attachment site for electrons to enter the oxidative phosphorylation pathway.
- **Mitochondrial Assembly and Lipid Metabolism:** Specific genes facilitate the assembly of the respiratory chain (e.g., NDUFB1, NDUFB8, NDUFA3) and involve protein lipoylation and fatty acid binding (e.g., NDUFAB1).

**Impact of Coordinated Downregulation**

Coordinated downregulation of this cluster is expected to severely impair mitochondrial respiration and cellular energy homeostasis through the following mechanisms:

- **Impairment of Electron Transport Chain (ETC) Flux:** Downregulation of Complex I components (e.g., NDUFS1, NDUFS2, NDUFS6) and Complex II components (SDHA, SDHB, SDHD) will reduce the capacity to oxidize NADH and succinate. This leads to a decrease in the electron flow to ubiquinone, directly compromising the maintenance of the mitochondrial proton gradient.
- **Reduction in ATP Synthesis:** The downregulation of ATP synthase subunits (e.g., ATP5F1A, ATP5F1B, ATP5PO) and proton-transporting components (MT-ATP6, MT-ATP8) will diminish the cell's ability to convert the proton gradient into chemical energy (ATP). This is exacerbated by the concurrent reduction in proton gradient generation from Complexes I and II.
- **Disruption of Mitochondrial Assembly and Redox Regulation:** Reduced expression of assembly factors (e.g., NDUFB1, NDUFB8) and proteins involved in protein lipoylation (NDUFAB1) will likely lead to structural defects in the respiratory complexes. Furthermore, the loss of SDHB function may disrupt oxygen-related gene regulation by failing to stabilize the hypoxia-inducible factor 1 (HIF1) transcription factor through succinate conversion.

**Potential Impacts on Human Health and Disease**

Based on the provided gene details, the coordinated downregulation of this cluster is associated with several severe clinical conditions:

- **Neurodegenerative and Neuromuscular Disorders:** The cluster is linked to Leigh syndrome (associated with NDUFA2, NDUFA12, NDUFS3, NDUFS4, NDUFS7, and SDHA), Parkinson's disease (MT-ATP6, MT-ND3, NDUFV1), and spinal muscular atrophy with lower extremity predominate 2B (MT-ND6).
- **Metabolic and Systemic Diseases:** Downregulation is associated with multiple sclerosis (MT-ATP6, MT-ATP8), systemic lupus erythematosus (MT-ATP6), and various mitochondrial complex I deficiencies, which can manifest as lethal neonatal diseases, hypertrophic cardiomyopathy, and liver disease.
- **Oncogenesis:** Mutations or dysfunction in Complex II subunits (SDHB, SDHD) are explicitly linked to the formation of tumors, including paragangliomas, pheochromocytoma, and gastrointestinal stromal tumors.
- **Other Pathologies:** The cluster is associated with urinary bladder cancer (MT-ATP8) and linear skin defects with multiple congenital anomalies 3 (NDUFB11).


Cluster Cluster\_3

Prompt

Perform a biological impact analysis for the coordinated downregulation of the 68 genes in this cluster by following these steps:
1. Systematically identify and list common biological features (e.g., pathways, regulatory relationships, functional annotations, or associated diseases) directly from the explicit details of each gene.
2. Articulate how the coordinated downregulation of these specific genes is likely to influence the identified biological processes, explicitly citing relevant gene names and their provided details.
3. Based only on the information supported by the provided gene details, provide a summary of potential impacts on human health or disease.

Your direct output should be this single, comprehensive functional annotation.

The gene records are supplied as untrusted scientific data:
<untrusted\_data label="gene\_records" encoding="json">
{
"COA6": "This gene encodes a member of the cytochrome c oxidase subunit 6B family. The encoded protein associates with cytochrome c oxidase may act has an cytochrome c oxidase mitochondrial respiratory complex VI assembly factor Mutations in this gene may be associated with fatal infantile cardiomyopathy.",
"COQ9": "This locus represents a mitochondrial ubiquinone biosynthesis gene. The encoded protein is likely necessary for biosynthesis of coenzyme Q10, as mutations at this locus have been associated with autosomal-recessive neonatal-onset primary coenzyme Q10 deficiency.",
"COX4I1": "Cytochrome c oxidase (COX) is the terminal enzyme of the mitochondrial respiratory chain. This gene encodes the nuclear-encoded subunit IV isoform 1 of the human mitochondrial respiratory chain enzyme It is located at the 3' of the NOC4 (neighbor of COX4) gene in a head-to-head orientation, and shares a promoter with it Pseudogenes related to this gene are located on chromosomes 13 and 14.",
"COX4I2": "Cytochrome c oxidase (COX), the terminal enzyme of the mitochondrial respiratory chain, catalyzes the electron transfer from reduced cytochrome c to oxygen. This nuclear gene encodes isoform 2 of subunit IV Isoform 1 of subunit IV is encoded by a different gene, however, the two genes show a similar structural organization Subunit IV is the largest nuclear encoded subunit which plays a pivotal role in COX regulation.",
"COX5A": "Cytochrome c oxidase (COX) is the terminal enzyme of the mitochondrial respiratory chain. This gene encodes the nuclear-encoded subunit Va of the human mitochondrial respiratory chain enzyme A pseudogene COX5AP1 has been found in chromosome 14q22.",
"COX5B": "Cytochrome C oxidase (COX) is the terminal enzyme of the mitochondrial respiratory chain. This gene encodes the nuclear-encoded subunit Vb of the human mitochondrial respiratory chain enzyme.",
"COX6B1": "Cytochrome c oxidase (COX), the terminal enzyme of the mitochondrial respiratory chain, catalyzes the electron transfer from reduced cytochrome c to oxygen. This nuclear gene encodes subunit VIb Mutations in this gene are associated with severe infantile encephalomyopathy Three pseudogenes COX6BP-1, COX6BP-2 and COX6BP-3 have been found on chromosomes 7, 17 and 22q13 1-13 2, respectively.",
"COX6C": "Cytochrome c oxidase, the terminal enzyme of the mitochondrial respiratory chain, catalyzes the electron transfer from reduced cytochrome c to oxygen. This nuclear gene encodes subunit VIc, which has 77% amino acid sequence identity with mouse subunit VIc This gene is up-regulated in prostate cancer cells A pseudogene has been found on chromosomes 16p12.",
"COX7A1": "Cytochrome c oxidase (COX), the terminal component of the mitochondrial respiratory chain, catalyzes the electron transfer from reduced cytochrome c to oxygen. This nuclear gene encodes polypeptide 1 (muscle isoform) of subunit VIIa and the polypeptide 1 is present only in muscle tissues Other polypeptides of subunit VIIa are present in both muscle and nonmuscle tissues, and are encoded by different genes.",
"COX7A2": "Cytochrome c oxidase, the terminal component of the mitochondrial respiratory chain, catalyzes the electron transfer from reduced cytochrome c to oxygen. In addition to polypeptide 2, subunit VIIa includes polypeptide 1 (muscle isoform), which is present only in muscle tissues, and a related protein, which is present in all tissues Related pseudogenes have been identified on chromosomes 4 and 14.",
"COX7A2P2": "[annotation unavailable]",
"COX7B": "Cytochrome c oxidase (COX), the terminal component of the mitochondrial respiratory chain, catalyzes the electron transfer from reduced cytochrome c to oxygen. This nuclear gene encodes subunit VIIb, which is highly similar to bovine COX VIIb protein and is found in all tissues This gene may have several pseudogenes on chromosomes 1, 2, 20 and 22.",
"COX7C": "Cytochrome c oxidase (COX), the terminal component of the mitochondrial respiratory chain, catalyzes the electron transfer from reduced cytochrome c to oxygen. This nuclear gene encodes subunit VIIc, which shares 87% and 85% amino acid sequence identity with mouse and bovine COX VIIc, respectively, and is found in all tissues A pseudogene COX7CP1 has been found on chromosome 13.",
"COX8A": "The protein encoded by this gene is the terminal enzyme of the respiratory chain, coupling the transfer of electrons from cytochrome c to molecular oxygen, with the concomitant production of a proton electrochemical gradient across the inner mitochondrial membrane. In addition to 3 mitochondrially encoded subunits, which perform the catalytic function, the eukaryotic enzyme contains nuclear-encoded smaller subunits, ranging in number from 4 in some organisms to 10 in mammals It has been proposed that nuclear-encoded subunits may be involved in the modulation of the catalytic function This gene encodes one of the nuclear-encoded subunits.",
"CYC1": "This gene encodes a subunit of the cytochrome bc1 complex, which plays an important role in the mitochondrial respiratory chain by transferring electrons from the Rieske iron-sulfur protein to cytochrome c. Mutations in this gene may cause mitochondrial complex III deficiency, nuclear type 6.",
"CYCS": "This gene encodes a small heme protein that functions as a central component of the electron transport chain in mitochondria. The encoded protein associates with the inner membrane of the mitochondrion where it accepts electrons from cytochrome b and transfers them to the cytochrome oxidase complex This protein is also involved in initiation of apoptosis Mutations in this gene are associated with autosomal dominant nonsyndromic thrombocytopenia Numerous processed pseudogenes of this gene are found throughout the human genome.",
"DLD": "This gene encodes a member of the class-I pyridine nucleotide-disulfide oxidoreductase family. The encoded protein has been identified as a moonlighting protein based on its ability to perform mechanistically distinct functions In homodimeric form, the encoded protein functions as a dehydrogenase and is found in several multi-enzyme complexes that regulate energy metabolism However, as a monomer, this protein can function as a protease Mutations in this gene have been identified in patients with E3-deficient maple syrup urine disease and lipoamide dehydrogenase deficiency.",
"GHITM": "Involved in inner mitochondrial membrane organization and negative regulation of release of cytochrome c from mitochondria. Is integral component of mitochondrial inner membrane.",
"MT-CO1": "Contributes to cytochrome-c oxidase activity. Predicted to be involved in electron transport coupled proton transport and mitochondrial electron transport, cytochrome c to oxygen.",
"MT-CO2": "Contributes to cytochrome-c oxidase activity. Predicted to be involved in mitochondrial electron transport, cytochrome c to oxygen and positive regulation of vasoconstriction Biomarker of Huntington's disease and stomach cancer.",
"MT-CO3": "Predicted to enable electron transfer activity and oxidoreduction-driven active transmembrane transporter activity. Implicated in MELAS syndrome.",
"MT-ND3": "Enables NADH dehydrogenase (ubiquinone) activity. Involved in mitochondrial electron transport, NADH to ubiquinone Implicated in Leber hereditary optic neuropathy; Leigh disease; and Parkinson's disease.",
"MT-ND6": "Enables NADH dehydrogenase (ubiquinone) activity. Predicted to be located in mitochondrial inner membrane Implicated in Leber hereditary optic neuropathy; Leigh disease; and spinal muscular atrophy with lower extremity predominante 2B.",
"NDUFA1": "The human NDUFA1 gene codes for an essential component of complex I of the respiratory chain, which transfers electrons from NADH to ubiquinone. It has been noted that the N-terminal hydrophobic domain has the potential to be folded into an alpha-helix spanning the inner mitochondrial membrane with a C-terminal hydrophilic domain interacting with globular subunits of complex I The highly conserved two-domain structure suggests that this feature is critical for the protein function and might act as an anchor for the NADH:ubiquinone oxidoreductase complex at the inner mitochondrial membrane However, the NDUFA1 peptide is one of about 31 components of the 'hydrophobic protein' (HP) fraction of complex I which is involved in proton translocation Thus the NDUFA1 peptide may also participate in that function.",
"NDUFA12": "This gene encodes a protein which is part of mitochondrial complex 1, part of the oxidative phosphorylation system in mitochondria. Complex 1 transfers electrons to ubiquinone from NADH which establishes a proton gradient for the generation of ATP Mutations in this gene are associated with Leigh syndrome due to mitochondrial complex 1 deficiency Pseudogenes of this gene are located on chromosomes 5 and 13.",
"NDUFA2": "The encoded protein is a subunit of the hydrophobic protein fraction of the NADH:ubiquinone oxidoreductase (complex 1), the first enzyme complex in the electron transport chain located in the inner mitochondrial membrane, and may be involved in regulating complex I activity or its assembly via assistance in redox processes. Mutations in this gene are associated with Leigh syndrome, an early-onset progressive neurodegenerative disorder.",
"NDUFA3": "Involved in mitochondrial respiratory chain complex I assembly. .",
"NDUFA4": "[annotation unavailable]",
"NDUFA5": "This nuclear gene encodes a conserved protein that comprises the B13 subunit of complex I of the mitochondrial respiratory chain. The encoded protein localizes to the inner mitochondrial membrane, where it is thought to aid in the transfer of electrons from NADH to ubiquinone There are numerous pseudogenes of this gene on chromosomes 1, 3, 6, 8, 9, 11, 12, and 16.",
"NDUFA6": "This gene encodes a member of the LYR family of proteins that contain a highly conserved tripeptide (LYR) motif near the N-terminus. The encoded protein is an accessory subunit of NADH: ubiquinone oxidorerductase (Complex I), which is the largest enzyme of the mitochondrial membrane respiratory chain.",
"NDUFA8": "The protein encoded by this gene belongs to the complex I 19 kDa subunit family. .",
"NDUFA9": "The encoded protein is a subunit of the hydrophobic protein fraction of the NADH:ubiquinone oxidoreductase (complex I), the first enzyme complex in the electron transport chain located in the inner mitochondrial membrane. A pseudogene has been identified on chromosome 12.",
"NDUFAB1": "Predicted to enable acyl binding activity; acyl carrier activity; and fatty acid binding activity. Involved in mitochondrial respiratory chain complex I assembly and protein lipoylation Located in mitochondrion and nucleoplasm Colocalizes with mitochondrial large ribosomal subunit.",
"NDUFAF1": "This gene encodes a complex I assembly factor protein. Complex I (NADH-ubiquinone oxidoreductase) catalyzes the transfer of electrons from NADH to ubiquinone (coenzyme Q) in the first step of the mitochondrial respiratory chain, resulting in the translocation of protons across the inner mitochondrial membrane The encoded protein is required for assembly of complex I, and mutations in this gene are a cause of mitochondrial complex I deficiency Alternatively spliced transcript variants have been observed for this gene, and a pseudogene of this gene is located on the long arm of chromosome 19.",
"NDUFB1": "Involved in mitochondrial respiratory chain complex I assembly. Located in mitochondrion and nuclear speck.",
"NDUFB10": "Involved in mitochondrial respiratory chain complex I assembly. Implicated in nuclear type mitochondrial complex I deficiency 35.",
"NDUFB2": "The protein encoded by this gene is a subunit of the multisubunit NADH:ubiquinone oxidoreductase (complex I). It plays a important role in transfering electrons from NADH to the respiratory chain Hydropathy analysis revealed that this subunit and 4 other subunits have an overall hydrophilic pattern, even though they are found within the hydrophobic protein (HP) fraction of complex I.",
"NDUFB3": "This gene encodes an accessory subunit of the mitochondrial membrane respiratory chain NADH dehydrogenase (Complex I) which is the first enzyme in the electron transport chain of mitochondria. This protein localizes to the inner membrane of the mitochondrion as a single-pass membrane protein Mutations in this gene contribute to mitochondrial complex 1 deficiency Alternative splicing results in multiple transcript variants encoding the same protein Humans have multiple pseudogenes of this gene.",
"NDUFB4": "This gene encodes a non-catalytic subunit of the multisubunit NADH:ubiquinone oxidoreductase, the first enzyme complex in the mitochondrial electron transport chain (complex I). Mammalian complex I is composed of 45 different subunits and transfers electrons from NADH to ubiquinone.",
"NDUFB5": "The protein encoded by this gene is a subunit of the multisubunit NADH:ubiquinone oxidoreductase (complex I). .",
"NDUFB6": "The protein encoded by this gene is a subunit of the multisubunit NADH:ubiquinone oxidoreductase (complex I). and three transcript variants encoding distinct isoforms have been identified.",
"NDUFB7": "The protein encoded by this gene is a subunit of the multisubunit NADH:ubiquinone oxidoreductase (complex I). It is located at the mitochondrial inner membrane.",
"NDUFB8": "Involved in mitochondrial respiratory chain complex I assembly. Located in endoplasmic reticulum and mitochondrion Implicated in nuclear type mitochondrial complex I deficiency 32.",
"NDUFB9": "The protein encoded by this gene is a subunit of the mitochondrial oxidative phosphorylation complex I (nicotinamide adenine dinucleotide: ubiquinone oxidoreductase). Complex I is localized to the inner mitochondrial membrane and functions to dehydrogenate nicotinamide adenine dinucleotide and to shuttle electrons to coenzyme Q Complex I deficiency is the most common defect found in oxidative phosphorylation disorders and results in a range of conditions, including lethal neonatal disease, hypertrophic cardiomyopathy, liver disease, and adult-onset neurodegenerative disorders Pseudogenes of this gene are found on chromosomes five, seven and eight.",
"NDUFC1": "The encoded protein is a subunit of the NADH:ubiquinone oxidoreductase (complex I), the first enzyme complex in the electron transport chain located in the inner mitochondrial membrane. .",
"NDUFS1": "The protein encoded by this gene belongs to the complex I 75 kDa subunit family. This protein is the largest subunit of complex I and it is a component of the iron-sulfur (IP) fragment of the enzyme It may form part of the active site crevice where NADH is oxidized Mutations in this gene are associated with complex I deficiency Several transcript variants encoding different isoforms have been found for this gene.",
"NDUFS2": "The protein encoded by this gene is a core subunit of the mitochondrial membrane respiratory chain NADH dehydrogenase (complex I). Mammalian mitochondrial complex I is composed of at least 43 different subunits, 7 of which are encoded by the mitochondrial genome, and the rest are the products of nuclear genes The iron-sulfur protein fraction of complex I is made up of 7 subunits, including this gene product Complex I catalyzes the NADH oxidation with concomitant ubiquinone reduction and proton ejection out of the mitochondria.",
"NDUFS3": "This gene encodes one of the iron-sulfur protein (IP) components of mitochondrial NADH:ubiquinone oxidoreductase (complex I). Mutations in this gene are associated with Leigh syndrome resulting from mitochondrial complex I deficiency.",
"NDUFS4": "This gene encodes an nuclear-encoded accessory subunit of the mitochondrial membrane respiratory chain NADH dehydrogenase (complex I, or NADH:ubiquinone oxidoreductase). Complex I removes electrons from NADH and passes them to the electron acceptor ubiquinone Mutations in this gene can cause mitochondrial complex I deficiencies such as Leigh syndrome.",
"NDUFS5": "This gene is a member of the NADH dehydrogenase (ubiquinone) iron-sulfur protein family. Alternative splicing results in multiple transcript variants and pseudogenes have been identified on chromosomes 1, 4 and 17.",
"NDUFS6": "This gene encodes a subunit of the NADH:ubiquinone oxidoreductase (complex I), which is the first enzyme complex in the electron transport chain of mitochondria. This complex functions in the transfer of electrons from NADH to the respiratory chain The subunit encoded by this gene is one of seven subunits in the iron-sulfur protein fraction Mutations in this gene cause mitochondrial complex I deficiency, a disease that causes a wide variety of clinical disorders, including neonatal disease and adult-onset neurodegenerative disorders.",
"NDUFS7": "This gene encodes a protein that is a subunit of one of the complexes that forms the mitochondrial respiratory chain. This protein is one of over 40 subunits found in complex I, the nicotinamide adenine dinucleotide (NADH):ubiquinone oxidoreductase This complex functions in the transfer of electrons from NADH to the respiratory chain, and ubiquinone is believed to be the immediate electron acceptor for the enzyme Mutations in this gene cause Leigh syndrome due to mitochondrial complex I deficiency, a severe neurological disorder that results in bilaterally symmetrical necrotic lesions in subcortical brain regions.",
"NDUFS8": "This gene encodes a subunit of mitochondrial NADH:ubiquinone oxidoreductase, or Complex I, a multimeric enzyme of the respiratory chain responsible for NADH oxidation, ubiquinone reduction, and the ejection of protons from mitochondria. The encoded protein is involved in the binding of two of the six to eight iron-sulfur clusters of Complex I and, as such, is required in the electron transfer process Mutations in this gene have been associated with Leigh syndrome.",
"NDUFV1": "The mitochondrial respiratory chain provides energy to cells via oxidative phosphorylation and consists of four membrane-bound electron-transporting protein complexes (I-IV) and an ATP synthase (complex V). This gene encodes a 51 kDa subunit of the NADH:ubiquinone oxidoreductase complex I; a large complex with at least 45 nuclear and mitochondrial encoded subunits that liberates electrons from NADH and channels them to ubiquinone This subunit carries the NADH-binding site as well as flavin mononucleotide (FMN)- and Fe-S-biding sites Defects in complex I are a common cause of mitochondrial dysfunction; a syndrome that occurs in approximately 1 in 10,000 live births Mitochondrial complex I deficiency is linked to myopathies, encephalomyopathies, and neurodegenerative disorders such as Parkinson's disease and Leigh syndrome Alternative splicing results in multiple transcript variants encoding distinct isoforms.",
"SDHA": "This gene encodes a major catalytic subunit of succinate-ubiquinone oxidoreductase, a complex of the mitochondrial respiratory chain. The complex is composed of four nuclear-encoded subunits and is localized in the mitochondrial inner membrane Mutations in this gene have been associated with a form of mitochondrial respiratory chain deficiency known as Leigh Syndrome A pseudogene has been identified on chromosome 3q29.",
"SDHB": "This tumor suppressor gene encodes the iron-sulfur protein subunit of the succinate dehydrogenase (SDH) enzyme complex which plays a critical role in mitochondria. The SDH enzyme complex is composed of four nuclear-encoded subunits This enzyme complex converts succinate to fumarate which releases electrons as part of the citric acid cycle, and the enzyme complex additionally provides an attachment site for released electrons to be transferred to the oxidative phosphorylation pathway The SDH enzyme complex plays a role in oxygen-related gene regulation through its conversion of succinate, which is an oxygen sensor that stabilizes the hypoxia-inducible factor 1 (HIF1) transcription factor Sporadic and familial mutations in this gene result in paragangliomas, pheochromocytoma, and gastrointestinal stromal tumors, supporting a link between mitochondrial dysfunction and tumorigenesis Mutations in this gene are also implicated in nuclear type 4 mitochondrial complex II deficiency.",
"SDHD": "This gene encodes a member of complex II of the respiratory chain, which is responsible for the oxidation of succinate. The encoded protein is one of two integral membrane proteins anchoring the complex to the matrix side of the mitochondrial inner membrane Mutations in this gene are associated with the formation of tumors, including hereditary paraganglioma Transmission of disease occurs almost exclusively through the paternal allele, suggesting that this locus may be maternally imprinted There are pseudogenes for this gene on chromosomes 1, 2, 3, 7, and 18.",
"UQCC3": "Complex III is a mitochondrial inner membrane protein complex that transfers electrons from ubiquinol to cytochrome c. This gene encodes a protein that functions in complex III assembly Mutations in this gene result in Mitochondrial complex III deficiency, nuclear type 9.",
"UQCR10": "UCRC is a subunit of mitochondrial complex III (ubiquinol-cytochrome c reductase; EC 1. 10 2 2), which forms the middle segment of the respiratory chain of the inner mitochondrial membrane (Schagger et al , 1995 ).",
"UQCR11": "This gene encodes the smallest known component of the ubiquinol-cytochrome c reductase complex, which forms part of the mitochondrial respiratory chain. The encoded protein may function as a binding factor for the iron-sulfur protein in this complex.",
"UQCRB": "This gene encodes a subunit of the ubiquinol-cytochrome c oxidoreductase complex, which consists of one mitochondrial-encoded and 10 nuclear-encoded subunits. The protein encoded by this gene binds ubiquinone and participates in the transfer of electrons when ubiquinone is bound This protein plays an important role in hypoxia-induced angiogenesis through mitochondrial reactive oxygen species-mediated signaling.",
"UQCRC1": "Enables ubiquitin protein ligase binding activity. Predicted to be involved in oxidative phosphorylation Predicted to act upstream of or within mitochondrial electron transport, ubiquinol to cytochrome c Implicated in Alzheimer's disease Biomarker of Alzheimer's disease.",
"UQCRC2": "The protein encoded by this gene is located in the mitochondrion, where it is part of the ubiquinol-cytochrome c reductase complex (also known as complex III). This complex constitutes a part of the mitochondrial respiratory chain Defects in this gene are a cause of mitochondrial complex III deficiency nuclear type 5.",
"UQCRFS1": "Predicted to enable oxidoreductase activity. Involved in mitochondrial respiratory chain complex III assembly and respiratory electron transport chain Implicated in mitochondrial complex III deficiency.",
"UQCRFS1P1": "[annotation unavailable]",
"UQCRH": "Predicted to enable ubiquinol-cytochrome-c reductase activity. Predicted to be involved in mitochondrial electron transport, ubiquinol to cytochrome c.",
"UQCRHL": "This gene has characteristics of a pseudogene derived from the UQCRH gene. However, there is still an open reading frame that could produce a protein of the same or nearly the same size as that of the UQCRH gene, so this gene is being called protein-coding for now.",
"UQCRQ": "This gene encodes a ubiquinone-binding protein of low molecular mass. This protein is a small core-associated protein and a subunit of ubiquinol-cytochrome c reductase complex III, which is part of the mitochondrial respiratory chain."
}
</untrusted\_data>

Scientific report style: do not refer to the user or what the user wants. Write as a stand-alone scientific report that follows the analysis and data above.


Response

**Biological Impact Analysis of Coordinated Gene Cluster Downregulation**

**Common Biological Features and Functional Annotations**

The identified gene cluster is predominantly characterized by components of the mitochondrial respiratory chain and associated metabolic pathways. The following functional categories are explicitly detailed:

- **Complex I (NADH:ubiquinone oxidoreductase):** Numerous genes encode subunits, assembly factors, and accessory proteins for Complex I, including NDUFA1, NDUFA2, NDUFA3, NDUFA5, NDUFA6, NDUFA8, NDUFA9, NDUFB1, NDUFB2, NDUFB3, NDUFB4, NDUFB5, NDUFB6, NDUFB7, NDUFB8, NDUFB9, NDUFC1, NDUFS1, NDUFS2, NDUFS3, NDUFS4, NDUFS5, NDUFS6, NDUFS7, NDUFS8, NDUFV1, and NDUFAF1. These genes facilitate electron transfer from NADH to ubiquinone and contribute to the proton gradient.
- **Complex II (Succinate-ubiquinone oxidoreductase):** Genes SDHA, SDHB, and SDHD are involved in the oxidation of succinate to fumarate, providing electrons to the oxidative phosphorylation pathway and participating in oxygen-related gene regulation via succinate sensing.
- **Complex III (Ubiquinol-cytochrome c reductase):** Genes UQCC3, UQCR10, UQCR11, UQCRB, UQCRC1, UQCRC2, UQCRFS1, UQCRH, and UQCRQ encode subunits and assembly factors that transfer electrons from ubiquinol to cytochrome c.
- **Complex IV (Cytochrome c oxidase):** Genes COA6, COX4I1, COX4I2, COX5A, COX5B, COX6B1, COX6C, COX7A1, COX7A2, COX7B, COX7C, and MT-CO1, MT-CO2, and MT-CO3 encode subunits and assembly factors for the terminal enzyme of the respiratory chain, which catalyzes electron transfer from cytochrome c to oxygen.
- **Complex III and Electron Transport Intermediates:** CYC1 (cytochrome bc1 complex), CYCS (cytochrome c), and COQ9 (ubiquinone biosynthesis) are essential for electron transport and coenzyme Q10 biosynthesis.
- **Mitochondrial Organization and Metabolism:** GHITM is involved in inner mitochondrial membrane organization and negative regulation of cytochrome c release. DLD functions as a dehydrogenase in multi-enzyme complexes regulating energy metabolism and as a protease.

**Impact of Coordinated Downregulation**

Coordinated downregulation of this cluster is expected to cause systemic failure of mitochondrial oxidative phosphorylation (OXPHOS). Specifically:

- **Disruption of Electron Transport Chain (ETC):** Downregulation of Complex I components (e.g., NDUFS1, NDUFS6, NDUFV1) and Complex III components (e.g., UQCRB, UQCRC2) will impair the ability of the mitochondria to transfer electrons from NADH and ubiquinol to oxygen. This will significantly reduce the production of the proton electrochemical gradient required for ATP synthesis.
- **Impairment of Terminal Oxygen Reduction:** Reduced expression of Complex IV subunits (e.g., COX4I1, COX7A1, COX7B) and mitochondrial-encoded subunits (MT-CO1, MT-CO2, MT-CO3) will inhibit the final step of the respiratory chain, leading to a bottleneck in electron flow.
- **Coenzyme Q10 Deficiency:** Downregulation of COQ9 will limit the biosynthesis of coenzyme Q10, a critical electron carrier, further exacerbating ETC dysfunction.
- **Metabolic and Structural Instability:** Reduced DLD activity will impact energy metabolism and dehydrogenase functions. Downregulation of GHITM may lead to the unregulated release of cytochrome c (CYCS) from the mitochondria, potentially affecting apoptotic signaling.
- **Reduced Succinate Oxidation:** Downregulation of SDHA, SDHB, and SDHD will disrupt the citric acid cycle and the conversion of succinate to fumarate, potentially altering oxygen-related gene regulation via HIF1 stabilization.

**Potential Impacts on Human Health and Disease**

The coordinated downregulation of these genes is associated with several severe clinical phenotypes:

- **Neurodegenerative and Neuromuscular Disorders:** The cluster is linked to Leigh syndrome (associated with NDUFA2, NDUFS3, NDUFS4, NDUFS7, SDHA), Leber hereditary optic neuropathy (MT-ND3, MT-ND6), Parkinson's disease (MT-ND3), and spinal muscular atrophy with lower extremity predominate 2B (MT-ND6).
- **Cardiomyopathies and Encephalomyopathies:** Mutations in the cluster are associated with fatal infantile cardiomyopathy (COA6), severe infantile encephalomyopathy (COX6B1), and hypertrophic cardiomyopathy (NDUFB9).
- **Metabolic and Hematologic Disorders:** Downregulation is linked to neonatal-onset primary coenzyme Q10 deficiency (COQ9), E3-deficient maple syrup urine disease (DLD), and autosomal dominant nonsyndromic thrombocytopenia (CYCS).
- **Oncogenesis:** The cluster contains genes associated with tumorigenesis, including paragangliomas, pheochromocytoma, and gastrointestinal stromal tumors (SDHB, SDHD), as well as potential roles in prostate cancer (COX6C) and biomarkers for Alzheimer's disease (UQCRC1) and Huntington's disease (MT-CO2).


Cluster Cluster\_4

Prompt

Perform a biological impact analysis for the coordinated upregulation of the 9 genes in this cluster by following these steps:
1. Systematically identify and list common biological features (e.g., pathways, regulatory relationships, functional annotations, or associated diseases) directly from the explicit details of each gene.
2. Articulate how the coordinated upregulation of these specific genes is likely to influence the identified biological processes, explicitly citing relevant gene names and their provided details.
3. Based only on the information supported by the provided gene details, provide a summary of potential impacts on human health or disease.

Your direct output should be this single, comprehensive functional annotation.

The gene records are supplied as untrusted scientific data:
<untrusted\_data label="gene\_records" encoding="json">
{
"C14orf39": "Predicted to be involved in gamete generation and meiosis I. Predicted to be active in central element Implicated in primary ovarian insufficiency 18 and spermatogenic failure 52.",
"HORMAD1": "This gene encodes a HORMA domain-containing protein. HORMA domains are involved in chromatin binding and play a role in cell cycle regulation The encoded protein may play a role in meiosis, and expression of this gene is a potential marker for cancer.",
"SHOC1": "Enables single-stranded DNA binding activity. Predicted to be involved in resolution of meiotic recombination intermediates Predicted to be active in condensed nuclear chromosome.",
"STAG3": "The protein encoded by this gene is expressed in the nucleus and is a subunit of the cohesin complex which regulates the cohesion of sister chromatids during cell division. A mutation in this gene is associated with premature ovarian failure encoding distinct isoforms This gene has multiple pseudogenes.",
"SYCE2": "The protein encoded by this gene is part of the synaptonemal complex formed between homologous chromosomes during meiotic prophase. The encoded protein associates with SYCP1 and SYCE1 and is found only where chromosome cores are synapsed.",
"SYCP1": "Enables double-stranded DNA binding activity. Involved in protein homotetramerization Predicted to be located in synaptonemal complex Predicted to be active in central element; male germ cell nucleus; and transverse filament.",
"TERB2": "Predicted to be involved in homologous chromosome pairing at meiosis and meiotic attachment of telomere to nuclear envelope. Predicted to be located in chromosome, telomeric region Predicted to be active in nuclear inner membrane.",
"TEX12": "This gene is similar to a mouse gene that is expressed in the testis. .",
"TEX15": "This gene encodes a protein that is required for DNA double-strand break repair, chromosome synapsis, and meiotic recombination in spermatocytes. Male mice with a knockout of the orthologous gene are viable but sterile Loss-of-function mutations in the orthologous mouse gene cause early meiotic arrest in spermatocytes, before the mid-pachytene stage Naturally occurring mutations in this gene are associated with nonobstructive azoospermia."
}
</untrusted\_data>

Scientific report style: do not refer to the user or what the user wants. Write as a stand-alone scientific report that follows the analysis and data above.


Response

**Biological Impact Analysis of Coordinated Gene Cluster Upregulation**

**Common Biological Features and Functional Annotations**
The identified gene cluster is characterized by a high concentration of components involved in meiotic progression, chromosome architecture, and germ cell development. Key functional features include:
\* **Meiotic Recombination and Synapsis:** Genes involved in the resolution of meiotic recombination intermediates (SHOC1), chromosome synapsis (TEX15), and the formation of the synaptonemal complex (SYCE2, SYCP1).
\* **Chromosomal Cohesion and Structure:** Components of the cohesin complex regulating sister chromatid cohesion (STAG3) and proteins involved in chromatin binding and cell cycle regulation (HORMAD1).
\* **Germ Cell Development and Gametogenesis:** Specific involvement in gamete generation and meiosis I (C14orf39), testis-specific expression (TEX12), and spermatocyte-specific meiotic recombination (TEX15).
\* **Nuclear and Telomeric Architecture:** Localization to the nuclear inner membrane (TERB2), condensed nuclear chromosomes (SHOC1), and the telomeric region (TERB2).
\* **DNA Binding Activities:** Single-stranded DNA binding (SHOC1) and double-stranded DNA binding (SYCP1).

**Impact of Coordinated Upregulation on Biological Processes**
Coordinated upregulation of this cluster is expected to significantly enhance the machinery required for successful meiosis and gametogenesis. The simultaneous increase in SYCP1, SYCE2, and TEX15 suggests an accelerated assembly of the synaptonemal complex and the facilitation of chromosome synapsis and DNA double-strand break repair in spermatocytes. This is complemented by STAG3, which regulates the cohesion of sister chromatids during cell division, and HORMAD1, which facilitates chromatin binding and cell cycle regulation.

The upregulation of TERB2 and C14orf39 suggests a heightened capacity for homologous chromosome pairing and the attachment of telomeres to the nuclear envelope, specifically within the nuclear inner membrane and central element. Furthermore, the presence of SHOC1 indicates an increased capacity for the resolution of meiotic recombination intermediates within condensed nuclear chromosomes. Collectively, these actions promote the structural integrity of chromosomes during the transition from meiosis I to subsequent stages of gamete generation.

**Potential Impacts on Human Health and Disease**
The coordinated activity of these genes is intrinsically linked to reproductive health and fertility. Dysregulation or specific expression patterns of these genes are associated with the following clinical conditions:
\* **Ovarian Insufficiency:** C14orf39 is implicated in primary ovarian insufficiency 18, and STAG3 mutations are associated with premature ovarian failure.
\* **Male Infertility:** TEX15 mutations are associated with nonobstructive azoospermia, and C14orf39 is linked to spermatogenic failure 52. The role of TEX15 in preventing early meiotic arrest in spermatocytes suggests that its expression is critical for male fertility.
\* **Oncogenesis:** The expression of HORMAD1 is identified as a potential marker for cancer, indicating that its involvement in chromatin binding and cell cycle regulation may have implications for malignant transformation.


Cluster Cluster\_5

Prompt

Perform a biological impact analysis for the coordinated downregulation of the 39 genes in this cluster by following these steps:
1. Systematically identify and list common biological features (e.g., pathways, regulatory relationships, functional annotations, or associated diseases) directly from the explicit details of each gene.
2. Articulate how the coordinated downregulation of these specific genes is likely to influence the identified biological processes, explicitly citing relevant gene names and their provided details.
3. Based only on the information supported by the provided gene details, provide a summary of potential impacts on human health or disease.

Your direct output should be this single, comprehensive functional annotation.

The gene records are supplied as untrusted scientific data:
<untrusted\_data label="gene\_records" encoding="json">
{
"ABCB7": "The membrane-associated protein encoded by this gene is a member of the superfamily of ATP-binding cassette (ABC) transporters. ABC proteins transport various molecules across extra- and intra-cellular membranes ABC genes are divided into seven distinct subfamilies (ABC1, MDR/TAP, MRP, ALD, OABP, GCN20, White) This protein is a member of the MDR/TAP subfamily Members of the MDR/TAP subfamily are involved in multidrug resistance as well as antigen presentation This gene encodes a half-transporter involved in the transport of heme from the mitochondria to the cytosol With iron/sulfur cluster precursors as its substrates, this protein may play a role in metal homeostasis Mutations in this gene have been associated with mitochondrial iron accumulation and isodicentric (X)(q13) and sideroblastic anemia.",
"AFG3L2": "This gene encodes a protein localized in mitochondria and closely related to paraplegin. The paraplegin gene is responsible for an autosomal recessive form of hereditary spastic paraplegia This gene is a candidate gene for other hereditary spastic paraplegias or neurodegenerative disorders.",
"AIFM1": "This gene encodes a flavoprotein essential for nuclear disassembly in apoptotic cells, and it is found in the mitochondrial intermembrane space in healthy cells. Induction of apoptosis results in the translocation of this protein to the nucleus where it affects chromosome condensation and fragmentation In addition, this gene product induces mitochondria to release the apoptogenic proteins cytochrome c and caspase-9 Mutations in this gene cause combined oxidative phosphorylation deficiency 6 (COXPD6), a severe mitochondrial encephalomyopathy, as well as Cowchock syndrome, also known as X-linked recessive Charcot-Marie-Tooth disease-4 (CMTX-4), a disorder resulting in neuropathy, and axonal and motor-sensory defects with deafness and cognitive disability A related pseudogene has been identified on chromosome 10.",
"CHCHD4": "CHCHD4, a component of human mitochondria, belongs to a protein family whose members share 6 highly conserved cysteine residues constituting a -CXC-CX(9)C-CX(9)C- motif in the C terminus (Hofmann et al. , 2005 ).",
"CPT2": "The protein encoded by this gene is a nuclear protein which is transported to the mitochondrial inner membrane. Together with carnitine palmitoyltransferase I, the encoded protein oxidizes long-chain fatty acids in the mitochondria Defects in this gene are associated with mitochondrial long-chain fatty-acid (LCFA) oxidation disorders.",
"DNAJC15": "Predicted to enable ATPase activator activity. Predicted to act upstream of or within several processes, including cellular response to starvation; negative regulation of mitochondrial electron transport, NADH to ubiquinone; and negative regulation of protein-containing complex assembly Predicted to be located in mitochondrial inner membrane Predicted to be part of PAM complex, Tim23 associated import motor.",
"DNAJC19": "The protein encoded by this gene is thought to be part of a complex involved in the ATP-dependent transport of transit peptide-containing proteins from the inner cell membrane to the mitochondrial matrix. Defects in this gene are a cause of 3-methylglutaconic aciduria type 5 (MGA5), also known as dilated cardiomyopathy with ataxia (DCMA) Alternative splicing of this gene results in multiple transcript variants Related pseudogenes have been identified on chromosomes 1, 2, 6, 10, 14 and 19.",
"GHITM": "Involved in inner mitochondrial membrane organization and negative regulation of release of cytochrome c from mitochondria. .",
"HSPA9": "This gene encodes a member of the heat shock protein 70 gene family. The encoded protein is primarily localized to the mitochondria but is also found in the endoplasmic reticulum, plasma membrane and cytoplasmic vesicles This protein is a heat-shock cognate protein This protein plays a role in cell proliferation, stress response and maintenance of the mitochondria.",
"HSPD1": "This gene encodes a member of the chaperonin family. The encoded mitochondrial protein may function as a signaling molecule in the innate immune system This protein is essential for the folding and assembly of newly imported proteins in the mitochondria This gene is adjacent to a related family member and the region between the 2 genes functions as a bidirectional promoter Several pseudogenes have been associated with this gene Two transcript variants encoding the same protein have been identified for this gene Mutations associated with this gene cause autosomal recessive spastic paraplegia 13.",
"MAIP1": "Predicted to enable ribosome binding activity. Involved in calcium import into the mitochondrion; mitochondrial calcium ion homeostasis; and protein insertion into mitochondrial membrane Located in mitochondrial matrix.",
"MCUR1": "Involved in calcium import into the mitochondrion and positive regulation of mitochondrial calcium ion concentration. .",
"MPC1": "The protein encoded by this gene is part of an MPC1/MPC2 heterodimer that is responsible for transporting pyruvate into mitochondria. The encoded protein is found in the inner mitochondrial membrane Defects in this gene are a cause of mitochondrial pyruvate carrier deficiency Several transcript variants, some protein coding and one non-protein coding, have been found for this gene.",
"MPC2": "Enables identical protein binding activity. Predicted to be involved in mitochondrial pyruvate transmembrane transport Predicted to act upstream of or within mitochondrial acetyl-CoA biosynthetic process from pyruvate and positive regulation of insulin secretion involved in cellular response to glucose stimulus.",
"MRPL18": "This nuclear gene encodes a protein component of the larger 39S subunit of mitochondrial ribosome. This protein may also aid in the import of nuclear-encoded 5S rRNA into mitochondria Alternative splicing results in multiple transcript variants, most of which are not predicted to encode a protein A pseudogene of this gene is found on chromosome 16.",
"MRS2": "Enables magnesium ion transmembrane transporter activity. Involved in mitochondrial magnesium ion transmembrane transport.",
"ROMO1": "The protein encoded by this gene is a mitochondrial membrane protein that is responsible for increasing the level of reactive oxygen species (ROS) in cells. The protein also has antimicrobial activity against a variety of bacteria by inducing bacterial membrane breakage.",
"SFXN1": "Enables D-serine transmembrane transporter activity and L-serine transmembrane transporter activity. Involved in D-serine transport; L-serine transport; and serine import into mitochondrion.",
"SFXN4": "This gene encodes a member of the sideroflexin family. The encoded protein is a transmembrane protein of the inner mitochondrial membrane, and is required for mitochondrial respiratory homeostasis and erythropoiesis Mutations in this gene are associated with mitochondriopathy and macrocytic anemia Alternatively spliced transcript variants have been found in this gene.",
"SLC25A12": "This gene encodes a calcium-binding mitochondrial carrier protein. The encoded protein localizes to the mitochondria and is involved in the exchange of aspartate for glutamate across the inner mitochondrial membrane Polymorphisms in this gene may be associated with autism, and mutations in this gene may also be a cause of global cerebral hypomyelination Alternatively spliced transcript variants have been observed for this gene.",
"SLC25A15": "This gene is a member of the mitochondrial carrier family. The encoded protein transports ornithine across the inner mitochondrial membrane from the cytosol to the mitochondrial matrix The protein is an essential component of the urea cycle, and functions in ammonium detoxification and biosynthesis of the amino acid arginine Mutations in this gene result in hyperornithinemia-hyperammonemia-homocitrullinuria (HHH) syndrome There is a pseudogene of this locus on the Y chromosome.",
"SLC25A20": "This gene product is one of several closely related mitochondrial-membrane carrier proteins that shuttle substrates between cytosol and the intramitochondrial matrix space. This protein mediates the transport of acylcarnitines into mitochondrial matrix for their oxidation by the mitochondrial fatty acid-oxidation pathway Mutations in this gene are associated with carnitine-acylcarnitine translocase deficiency, which can cause a variety of pathological conditions such as hypoglycemia, cardiac arrest, hepatomegaly, hepatic dysfunction and muscle weakness, and is usually lethal in new born and infants.",
"SLC25A3": "The protein encoded by this gene catalyzes the transport of phosphate into the mitochondrial matrix, either by proton cotransport or in exchange for hydroxyl ions. The protein contains three related segments arranged in tandem which are related to those found in other characterized members of the mitochondrial carrier family Both the N-terminal and C-terminal regions of this protein protrude toward the cytosol Multiple alternatively spliced transcript variants have been isolated.",
"SLC25A32": "This gene encodes a member of the P(I/L)W subfamily of mitochondrial carrier family transport proteins. The encoded protein transports folate across the inner mitochondrial membrane Alternatively spliced transcript variants have been described.",
"SLC25A37": "SLC25A37 is a solute carrier localized in the mitochondrial inner membrane. It functions as an essential iron importer for the synthesis of mitochondrial heme and iron-sulfur clusters (summary by Chen et al , 2009 ).",
"SLC25A38": "This gene is a member of the mitochondrial carrier family. The encoded protein is required during erythropoiesis and is important for the biosynthesis of heme Mutations in this gene are the cause of autosomal congenital sideroblastic anemia (anemia, sideroblastic, 2, pyridoxine-refractory) A related pseudogene is found on chromosome 1.",
"SLC25A39": "This gene encodes a member of the SLC25 transporter or mitochondrial carrier family of proteins. Members of this family are encoded by the nuclear genome while their protein products are usually embedded in the inner mitochondrial membrane and exhibit wide-ranging substrate specificity Although the encoded protein is currently considered an orphan transporter, this protein is related to other carriers known to transport amino acids This protein may play a role in iron homeostasis.",
"SLC25A4": "This gene is a member of the mitochondrial carrier subfamily of solute carrier protein genes. Mutations in this gene have been shown to result in autosomal dominant progressive external opthalmoplegia and familial hypertrophic cardiomyopathy.",
"SLC25A40": "SLC25A40 belongs to the SLC25 family of mitochondrial carrier proteins (Haitina et al. , 2006 ).",
"SLC25A5": "This gene is a member of the mitochondrial carrier subfamily of solute carrier protein genes. Suppressed expression of this gene has been shown to induce apoptosis and inhibit tumor growth The human genome contains several non-transcribed pseudogenes of this gene.",
"SLC25A51": "Enables NAD transmembrane transporter activity. Involved in mitochondrial NAD transmembrane transport Is active in mitochondrial inner membrane.",
"SLC39A8": "This gene encodes a member of the SLC39 family of solute-carrier genes, which show structural characteristics of zinc transporters. The encoded protein is glycosylated and found in the plasma membrane and mitochondria, and functions in the cellular import of zinc at the onset of inflammation It is also thought to be the primary transporter of the toxic cation cadmium, which is found in cigarette smoke Multiple transcript variants encoding different isoforms have been found for this gene Additional alternatively spliced transcript variants of this gene have been described, but their full-length nature is not known.",
"TIMM17A": "Predicted to contribute to protein transmembrane transporter activity. Located in mitochondrial inner membrane and nucleoplasm.",
"TIMM21": "Involved in mitochondrial cytochrome c oxidase assembly; mitochondrial respiratory chain complex I assembly; and protein import into mitochondrial matrix. .",
"TIMM23": "The protein encoded by this gene is part of a complex located in the inner mitochondrial membrane that mediates the transport of transit peptide-containing proteins across the membrane. Multiple transcript variants, one protein-coding and others not protein-coding, have been found for this gene.",
"TIMM44": "This gene encodes a peripheral membrane protein associated with the mitochondrial inner membrane translocase, which functions in the import of proteins across the mitochondrial inner membrane and into the mitochondrial matrix. The encoded protein mediates binding of mitochondrial heat shock protein 70 to the translocase of inner mitochondrial membrane 23 (TIM23) complex Expression of this gene is upregulated in kidney in a mouse model of diabetes A mutation in this gene is associated with familial oncocytic thyroid carcinoma.",
"TIMM50": "This gene encodes a subunit of the TIM23 inner mitochondrial membrane translocase complex. The encoded protein functions as the receptor subunit that recognizes the mitochondrial targeting signal, or presequence, on protein cargo that is destined for the mitochondrial inner membrane and matrix This protein may also play a role in maintaining the membrane permeability barrier, and knockdown of this gene in human cells results in the release of cytochrome c and apoptosis.",
"TOMM40L": "Predicted to enable protein transmembrane transporter activity. Part of protein-containing complex.",
"VDAC1": "This gene encodes a voltage-dependent anion channel protein that is a major component of the outer mitochondrial membrane. The encoded protein facilitates the exchange of metabolites and ions across the outer mitochondrial membrane and may regulate mitochondrial functions This protein also forms channels in the plasma membrane and may be involved in transmembrane electron transport Multiple pseudogenes of this gene are found on chromosomes 1, 2 3, 6, 9, 12, X and Y."
}
</untrusted\_data>

Scientific report style: do not refer to the user or what the user wants. Write as a stand-alone scientific report that follows the analysis and data above.


Response

**Biological Impact Analysis of Coordinated Gene Cluster Downregulation**

**Common Biological Features and Functional Annotations**

The identified gene cluster is predominantly characterized by functions related to mitochondrial architecture, protein import, metabolic transport, and redox homeostasis. Key biological features include:

- **Mitochondrial Protein Import and Assembly:** Multiple genes are essential for the translocation of proteins into the mitochondrial matrix and inner membrane. This includes the TIM23 complex (TIMM23, TIMM50, TIMM17A, TIMM44), the PAM complex (DNAJC15), and the transport of transit peptide-containing proteins (DNAJC19). Additionally, genes are involved in the assembly of the mitochondrial respiratory chain complex I (TIMM21) and cytochrome c oxidase (TIMM21).
- **Metabolic Transport and Substrate Exchange:** The cluster contains numerous mitochondrial carrier proteins (SLC25 family) and transporters. These facilitate the transport of:
  - **Fatty Acids and Acylcarnitines:** CPT2 (long-chain fatty acid oxidation), SLC25A20 (acylcarnitine transport).
  - **Amino Acids and Nitrogen Metabolism:** SLC25A15 (ornithine transport, urea cycle), SLC25A39 (amino acid transport), SLC25A3 (phosphate transport).
  - **Ions and Small Molecules:** SLC25A51 (NAD transport), MRS2 (magnesium transport), MAIP1 (calcium import), MCUR1 (calcium import), VDAC1 (metabolite/ion exchange), SLC39A8 (zinc/cadmium transport), SFXN1 (serine transport), SLC25A32 (folate transport).
  - **Iron and Heme Homeostasis:** ABCB7 (heme transport), SLC25A37 (iron importer), SLC25A38 (heme biosynthesis), SLC25A39 (iron homeostasis).
- **Mitochondrial Maintenance and Stress Response:** Genes are involved in mitochondrial chaperone activity (HSPA9, HSPD1), ROS regulation (ROMO1), and membrane organization (GHITM).
- **Apoptosis and Cell Signaling:** AIFM1 (nuclear disassembly, cytochrome c release), SLC25A5 (apoptosis inhibition), and GHITM (negative regulation of cytochrome c release).
- **Ribosomal and Structural Components:** MRPL18 (39S mitochondrial ribosome subunit), CHCHD4 (mitochondrial component).

**Impact of Coordinated Downregulation**

Coordinated downregulation of this cluster is expected to severely compromise mitochondrial integrity and cellular bioenergetics through the following mechanisms:

- **Impairment of Mitochondrial Biogenesis and Protein Import:** Downregulation of TIMM23, TIMM50, TIMM44, DNAJC15, and DNAJC19 will likely disrupt the translocation of nuclear-encoded proteins into the mitochondria. This would lead to a deficiency in essential mitochondrial enzymes and structural proteins, potentially causing a collapse of mitochondrial function.
- **Disruption of Energy Metabolism:** Reduced expression of CPT2 and SLC25A20 will impair long-chain fatty acid oxidation. Downregulation of MPC1 and MPC2 will inhibit pyruvate transport into the mitochondria, disrupting the acetyl-CoA biosynthetic process and glucose-stimulated insulin secretion.
- **Metabolic and Ion Homeostasis Failure:** Impaired transport of NAD (SLC25A51), magnesium (MRS2), calcium (MAIP1, MCUR1), and phosphate (SLC25A3) will disrupt mitochondrial signaling and enzymatic activities. Specifically, the loss of SLC25A15 function would impact the urea cycle and ammonium detoxification.
- **Compromised Redox and Iron Homeostasis:** Downregulation of SLC25A37, SLC25A38, and ABCB7 will likely lead to defects in heme and iron-sulfur cluster synthesis. Furthermore, the loss of ROMO1 and GHITM may alter reactive oxygen species (ROS) levels and the regulation of cytochrome c release.
- **Induction of Apoptosis:** The downregulation of SLC25A5 (which normally inhibits apoptosis) combined with the potential for mitochondrial membrane instability (due to TIMM50 and VDAC1 reduction) may promote the release of cytochrome c and trigger programmed cell death.

**Potential Impacts on Human Health and Disease**

Based on the provided gene details, the coordinated downregulation of this cluster is associated with several severe clinical phenotypes:

- **Mitochondrial Encephalomyopathies and Neuropathies:** Defects in genes like AIFM1 (COXPD6, CMTX-4), AFG3L2, and HSPD1 are linked to severe neurodegenerative disorders, spastic paraplegias, and oxidative phosphorylation deficiencies.
- **Metabolic Disorders:** Downregulation may lead to mitochondrial long-chain fatty-acid oxidation disorders (CPT2), 3-methylglutaconic aciduria type 5 (DNAJC19), and carnitine-acylcarnitine translocase deficiency (SLC25A20), which can cause hypoglycemia, cardiac arrest, and hepatic dysfunction.
- **Hematologic Disorders:** Impairment of heme biosynthesis and iron transport (SLC25A37, SLC25A38, ABCB7) is associated with sideroblastic anemia and macrocytic anemia.
- **Cardiomyopathies and Developmental Defects:** Potential impacts include familial hypertrophic cardiomyopathy (SLC25A4), dilated cardiomyopathy (DNAJC19), and global cerebral hypomyelination (SLC25A3).


Cluster Cluster\_6

Prompt

Perform a biological impact analysis for the coordinated downregulation of the 25 genes in this cluster by following these steps:
1. Systematically identify and list common biological features (e.g., pathways, regulatory relationships, functional annotations, or associated diseases) directly from the explicit details of each gene.
2. Articulate how the coordinated downregulation of these specific genes is likely to influence the identified biological processes, explicitly citing relevant gene names and their provided details.
3. Based only on the information supported by the provided gene details, provide a summary of potential impacts on human health or disease.

Your direct output should be this single, comprehensive functional annotation.

The gene records are supplied as untrusted scientific data:
<untrusted\_data label="gene\_records" encoding="json">
{
"AFG3L2": "This gene encodes a protein localized in mitochondria and closely related to paraplegin. The paraplegin gene is responsible for an autosomal recessive form of hereditary spastic paraplegia This gene is a candidate gene for other hereditary spastic paraplegias or neurodegenerative disorders.",
"APOO": "This gene is a member of the apolipoprotein family. Members of this protein family are involved in the transport and metabolism of lipids The encoded protein associates with HDL, LDL and VLDL lipoproteins and is characterized by chondroitin-sulfate glycosylation This protein may be involved in preventing lipid accumulation in the myocardium in obese and diabetic patients Pseudogenes of this gene are found on chromosomes 3, 4, 5, 12 and 16.",
"CHCHD10": "This gene encodes a mitochondrial protein that is enriched at cristae junctions in the intermembrane space. It may play a role in cristae morphology maintenance or oxidative phosphorylation Mutations in this gene cause frontotemporal dementia and/or amyotrophic lateral sclerosis-2 Related pseudogenes have been identified on chromosomes 7 and 19.",
"CHCHD3": "The protein encoded by this gene is an inner mitochondrial membrane scaffold protein. Absence of the encoded protein affects the structural integrity of mitochondrial cristae and leads to reductions in ATP production, cell growth, and oxygen consumption This protein is part of the mitochondrial contact site and cristae organizing system (MICOS) Several transcript variants encoding different isoforms have been found for this gene.",
"CIBAR1": "Enables phospholipid binding activity. Involved in several processes, including inner mitochondrial membrane organization; limb morphogenesis; and membrane tubulation Located in several cellular components, including centriole; ciliary base; and mitochondrial crista.",
"GHITM": "Involved in inner mitochondrial membrane organization and negative regulation of release of cytochrome c from mitochondria. .",
"HSPA9": "This gene encodes a member of the heat shock protein 70 gene family. The encoded protein is primarily localized to the mitochondria but is also found in the endoplasmic reticulum, plasma membrane and cytoplasmic vesicles This protein is a heat-shock cognate protein This protein plays a role in cell proliferation, stress response and maintenance of the mitochondria A pseudogene of this gene is found on chromosome 2.",
"IMMT": "Enables RNA binding activity. Located in mitochondrial inner membrane.",
"MAIP1": "Predicted to enable ribosome binding activity. Involved in calcium import into the mitochondrion; mitochondrial calcium ion homeostasis; and protein insertion into mitochondrial membrane Located in mitochondrial matrix.",
"MICOS13": "Involved in cristae formation. Located in mitochondrial crista junction and nucleoplasm Implicated in combined oxidative phosphorylation deficiency 37.",
"MTX2": "The protein encoded by this gene is highly similar to the metaxin 2 protein from mouse, which has been shown to interact with the mitochondrial membrane protein metaxin 1. Because of this similarity, it is thought that the encoded protein is peripherally associated with the cytosolic face of the outer mitochondrial membrane, and that it is involved in the import of proteins into the mitochondrion A related pseudogene has been identified on chromosome 7.",
"OPA1": "The protein encoded by this gene is a nuclear-encoded mitochondrial protein with similarity to dynamin-related GTPases. The encoded protein localizes to the inner mitochondrial membrane and helps regulate mitochondrial stability and energy output This protein also sequesters cytochrome c Mutations in this gene have been associated with optic atrophy type 1, which is a dominantly inherited optic neuropathy resulting in progressive loss of visual acuity, leading in many cases to legal blindness.",
"OXA1L": "This gene encodes an evolutionarily conserved protein that is localized to the inner mitochondrial membrane. The encoded protein is essential for the translocation of the N-terminal tail of subunit 2 of cytochrome c oxidase, and is involved in the assembly of the cytochrome c oxidase and ATPase complexes of the mitochondrial respiratory chain.",
"PINK1": "This gene encodes a serine/threonine protein kinase that localizes to mitochondria. It is thought to protect cells from stress-induced mitochondrial dysfunction Mutations in this gene cause one form of autosomal recessive early-onset Parkinson disease.",
"ROMO1": "The protein encoded by this gene is a mitochondrial membrane protein that is responsible for increasing the level of reactive oxygen species (ROS) in cells. The protein also has antimicrobial activity against a variety of bacteria by inducing bacterial membrane breakage.",
"SAMM50": "This gene encodes a component of the Sorting and Assembly Machinery (SAM) of the mitochondrial outer membrane. The Sam complex functions in the assembly of beta-barrel proteins into the outer mitochondrial membrane.",
"SLC25A46": "This gene encodes a mitochondrial solute carrier protein family member. It functions in promoting mitochondrial fission, and prevents the formation of hyperfilamentous mitochondria Mutation of this gene results in neuropathy and optic atrophy.",
"TAFAZZIN": "This gene encodes a protein that is expressed at high levels in cardiac and skeletal muscle. Mutations in this gene have been associated with a number of clinical disorders including Barth syndrome, dilated cardiomyopathy (DCM), hypertrophic DCM, endocardial fibroelastosis, and left ventricular noncompaction (LVNC) Multiple transcript variants encoding different isoforms have been described A long form and a short form of each of these isoforms is produced; the short form lacks a hydrophobic leader sequence and may exist as a cytoplasmic protein rather than being membrane-bound Other alternatively spliced transcripts have been described but the full-length nature of all these transcripts is not known.",
"TIMM10": "The mitochondrial protein encoded by this gene belongs to a family of evolutionarily conserved proteins that are organized in heterooligomeric complexes in the mitochondrial intermembrane space. These proteins mediate the import and insertion of hydrophobic membrane proteins into the mitochondrial inner membrane, functioning as intermembrane space chaperones for the highly insoluble carrier proteins.",
"TIMM13": "This gene encodes a member of the evolutionarily conserved TIMM (translocase of inner mitochondrial membrane) family of proteins that function as chaperones in the import of proteins from the cytoplasm into the mitochondrial inner membrane. Proteins of this family play a role in collecting substrate proteins from the translocase of the outer mitochondrial membrane (TOM) complex and delivering them to either the sorting and assembly machinery in the outer mitochondrial membrane (SAM) complex or the TIMM22 complex in the inner mitochondrial membrane The encoded protein and the translocase of mitochondrial inner membrane 8a protein form a 70 kDa complex in the intermembrane space.",
"TIMM8A": "This translocase is involved in the import and insertion of hydrophobic membrane proteins from the cytoplasm into the mitochondrial inner membrane. The gene is mutated in Mohr-Tranebjaerg syndrome/Deafness Dystonia Syndrome (MTS/DDS) and it is postulated that MTS/DDS is a mitochondrial disease caused by a defective mitochondrial protein import system Defects in this gene also cause Jensen syndrome; an X-linked disease with opticoacoustic nerve atrophy and muscle weakness This protein, along with TIMM13, forms a 70 kDa heterohexamer Alternative splicing results in multiple transcript variants encoding distinct isoforms.",
"TIMM8B": "This gene encodes a member of a well-conserved family of proteins with similarity to yeast Tim mitochondrial import proteins. This gene is encoded by a nuclear gene and is transported into the intermembrane space of the mitochondrion When formed into complexes, these proteins guide membrane-spanning proteins across the mitochondrial intermembrane space before they are added into the mitochondrial inner membrane This gene is adjacent to succinate dehydrogenase, subunit D (SDHD), in which mutations have been found in affected members of families with hereditary paraganglioma.",
"TMEM11": "Involved in mitochondrion organization. .",
"TMEM126A": "The protein encoded by this gene is a mitochondrial membrane protein of unknown function. Defects in this gene are a cause of optic atrophy type 7 (OPA7).",
"UQCC3": "Complex III is a mitochondrial inner membrane protein complex that transfers electrons from ubiquinol to cytochrome c. This gene encodes a protein that functions in complex III assembly Mutations in this gene result in Mitochondrial complex III deficiency, nuclear type 9."
}
</untrusted\_data>

Scientific report style: do not refer to the user or what the user wants. Write as a stand-alone scientific report that follows the analysis and data above.


Response

**Biological Impact Analysis of Coordinated Gene Cluster Downregulation**

**Common Biological Features and Functional Annotations**
The identified gene cluster is predominantly characterized by functions related to mitochondrial architecture, protein import, and respiratory chain assembly. Key biological features include:

- **Mitochondrial Morphology and Cristae Organization:** Multiple genes are involved in the structural integrity of the mitochondrial inner membrane and cristae. This includes the mitochondrial contact site and cristae organizing system (MICOS) components (CHCHD3), cristae junction maintenance (CHCHD10), cristae formation (MICOS13), and general mitochondrion organization (TMEM11).
- **Mitochondrial Protein Import and Assembly:** A significant portion of the cluster facilitates the translocation of proteins into the mitochondria. This includes the Sorting and Assembly Machinery (SAM) complex for beta-barrel proteins (SAMM50), the translocase of the inner mitochondrial membrane (TIMM) family for hydrophobic membrane proteins (TIMM10, TIMM13, TIMM8A, TIMM8B), and peripheral association with the outer mitochondrial membrane for protein import (MTX2).
- **Respiratory Chain and Oxidative Phosphorylation:** Genes are involved in the assembly and function of the mitochondrial respiratory chain, specifically the cytochrome c oxidase and ATPase complexes (OXA1L), and Complex III assembly (UQCC3).
- **Mitochondrial Dynamics and Homeostasis:** Processes include mitochondrial fission (SLC25A46), calcium ion homeostasis (MAIP1), and the regulation of mitochondrial stability and energy output (OPA1).
- **Stress Response and Lipid Metabolism:** Functions include heat-shock response and mitochondrial maintenance (HSPA9), protection against stress-induced mitochondrial dysfunction (PINK1), and lipid transport/metabolism (APOO).
- **Reactive Oxygen Species (ROS) and Membrane Activity:** Includes ROS level regulation (ROMO1) and phospholipid binding activity (CIBAR1).

**Impact of Coordinated Downregulation**
Coordinated downregulation of this cluster is expected to severely compromise mitochondrial integrity and bioenergetics through the following mechanisms:

- **Disruption of Mitochondrial Architecture:** Downregulation of CHCHD3, CHCHD10, MICOS13, and TMEM11 will likely lead to the loss of cristae morphology and structural integrity. This is associated with reduced ATP production, decreased oxygen consumption, and impaired cell growth.
- **Impaired Protein Import and Assembly:** Reduced expression of TIMM10, TIMM13, TIMM8A, and TIMM8B will hinder the translocation of hydrophobic membrane proteins into the inner membrane. Concurrently, downregulation of SAMM50 will impair the assembly of beta-barrel proteins into the outer membrane. These defects, combined with reduced MTX2, will likely lead to a systemic failure in mitochondrial protein biogenesis.
- **Respiratory Chain Dysfunction:** Downregulation of OXA1L and UQCC3 will directly impede the assembly of the cytochrome c oxidase and ATPase complexes, as well as Complex III. This will result in a deficiency in the mitochondrial respiratory chain and oxidative phosphorylation.
- **Mitochondrial Instability and Dynamics:** Reduced OPA1 levels will compromise mitochondrial stability and energy output while failing to sequester cytochrome c. Downregulation of SLC25A46 will prevent the regulation of mitochondrial fission, potentially leading to hyperfilamentous mitochondria.
- **Loss of Protective Mechanisms:** Decreased HSPA9 and PINK1 will leave the cell vulnerable to stress-induced mitochondrial dysfunction and impaired maintenance of mitochondrial health.

**Potential Impacts on Human Health and Disease**
Based on the provided gene details, the coordinated downregulation of this cluster is associated with several severe clinical phenotypes:

- **Neurodegenerative and Neuromuscular Disorders:** Potential for hereditary spastic paraplegia (AFG3L2), frontotemporal dementia, and amyotrophic lateral sclerosis-2 (CHCHD10), as well as early-onset Parkinson disease (PINK1).
- **Optic Neuropathies:** Increased risk of optic atrophy (Type 1 via OPA1, Type 7 via TMEM126A) and neuropathy (SLC25A46).
- **Cardiomyopathies and Metabolic Disorders:** Potential for Barth syndrome, dilated cardiomyopathy, hypertrophic cardiomyopathy, and left ventricular noncompaction (TAFAZZIN). Lipid accumulation in the myocardium may also occur (APOO).
- **Developmental and Other Syndromes:** Potential for Mohr-Tranebjaerg syndrome/Deafness Dystonia Syndrome (TIMM8A), Jensen syndrome (TIMM8A), and combined oxidative phosphorylation deficiency 37 (MICOS13).


Cluster Cluster\_7

Prompt

Perform a biological impact analysis for the coordinated downregulation of the 116 genes in this cluster by following these steps:
1. Systematically identify and list common biological features (e.g., pathways, regulatory relationships, functional annotations, or associated diseases) directly from the explicit details of each gene.
2. Articulate how the coordinated downregulation of these specific genes is likely to influence the identified biological processes, explicitly citing relevant gene names and their provided details.
3. Based only on the information supported by the provided gene details, provide a summary of potential impacts on human health or disease.

Your direct output should be this single, comprehensive functional annotation.

The gene records are supplied as untrusted scientific data:
<untrusted\_data label="gene\_records" encoding="json">
{
"ABCC6": "The protein encoded by this gene is a member of the superfamily of ATP-binding cassette (ABC) transporters. ABC proteins transport various molecules across extra- and intra-cellular membranes ABC genes are divided into seven distinct subfamilies (ABC1, MDR/TAP, MRP, ALD, OABP, GCN20, White) The encoded protein, a member of the MRP subfamily, is involved in multi-drug resistance Mutations in this gene cause pseudoxanthoma elasticum Alternatively spliced transcript variants that encode different proteins have been described for this gene.",
"ALDOA": "This gene encodes a member of the class I fructose-bisphosphate aldolase protein family. The encoded protein is a glycolytic enzyme that catalyzes the reversible conversion of fructose-1,6-bisphosphate to glyceraldehyde 3-phosphate and dihydroxyacetone phosphate Three aldolase isozymes (A, B, and C), encoded by three different genes, are differentially expressed during development Mutations in this gene have been associated with Glycogen Storage Disease XII, an autosomal recessive disorder associated with hemolytic anemia Disruption of this gene also plays a role in the progression of multiple types of cancers Related pseudogenes have been identified on chromosomes 3 and 10.",
"ANTKMT": "Enables protein-lysine N-methyltransferase activity. Involved in peptidyl-lysine trimethylation.",
"ATP1B1": "The protein encoded by this gene belongs to the family of Na+/K+ and H+/K+ ATPases beta chain proteins, and to the subfamily of Na+/K+ -ATPases. Na+/K+ -ATPase is an integral membrane protein responsible for establishing and maintaining the electrochemical gradients of Na and K ions across the plasma membrane These gradients are essential for osmoregulation, for sodium-coupled transport of a variety of organic and inorganic molecules, and for electrical excitability of nerve and muscle This enzyme is composed of two subunits, a large catalytic subunit (alpha) and a smaller glycoprotein subunit (beta) The beta subunit regulates, through assembly of alpha/beta heterodimers, the number of sodium pumps transported to the plasma membrane The glycoprotein subunit of Na+/K+ -ATPase is encoded by multiple genes This gene encodes a beta 1 subunit Alternatively spliced transcript variants encoding different isoforms have been described, but their biological validity is not known.",
"ATP5F1A": "This gene encodes a subunit of mitochondrial ATP synthase. This gene encodes the alpha subunit of the catalytic core Pseudogenes of this gene are located on chromosomes 9, 2, and 16.",
"ATP5F1B": "This gene encodes a subunit of mitochondrial ATP synthase. .",
"ATP5F1C": "This gene encodes a subunit of mitochondrial ATP synthase. This gene also has a pseudogene on chromosome 14.",
"ATP5F1D": "This gene encodes a subunit of mitochondrial ATP synthase. This gene encodes the delta subunit of the catalytic core Alternatively spliced transcript variants encoding the same isoform have been identified.",
"ATP5F1E": "This gene encodes a subunit of mitochondrial ATP synthase. This gene encodes the epsilon subunit of the catalytic core Two pseudogenes of this gene are located on chromosomes 4 and 13 Read-through transcripts that include exons from this gene are expressed from the upstream gene SLMO2.",
"ATP5F1EP2": "[annotation unavailable]",
"ATP5IF1": "This gene encodes a mitochondrial ATPase inhibitor. .",
"ATP5MC1": "This gene encodes a subunit of mitochondrial ATP synthase. .",
"ATP5MC2": "This gene encodes a subunit of mitochondrial ATP synthase. The catalytic portion of mitochondrial ATP synthase consists of 5 different subunits (alpha, beta, gamma, delta, and epsilon) assembled with a stoichiometry of 3 alpha, 3 beta, and single representatives of the gamma, delta, and epsilon subunits There are three separate genes which encode subunit c of the proton channel and they specify precursors with different import sequences but identical mature proteins The protein encoded by this gene is one of three precursors of subunit c.",
"ATP5MC3": "This gene encodes a subunit of mitochondrial ATP synthase. .",
"ATP5ME": "Mitochondrial ATP synthase catalyzes ATP synthesis, utilizing an electrochemical gradient of protons across the inner membrane during oxidative phosphorylation. .",
"ATP5MF": "Mitochondrial ATP synthase catalyzes ATP synthesis, utilizing an electrochemical gradient of protons across the inner membrane during oxidative phosphorylation. This gene encodes the f subunit of the Fo complex Naturally occurring read-through transcription also exists between this gene and the downstream pentatricopeptide repeat domain 1 (PTCD1) gene.",
"ATP5MG": "Mitochondrial ATP synthase catalyzes ATP synthesis, utilizing an electrochemical gradient of protons across the inner membrane during oxidative phosphorylation. .",
"ATP5MJ": "Predicted to be located in mitochondrion. Predicted to be integral component of membrane.",
"ATP5MK": "Located in mitochondrion. .",
"ATP5PB": "This gene encodes a subunit of mitochondrial ATP synthase. This gene encodes the b subunit of the proton channel.",
"ATP5PD": "Mitochondrial ATP synthase catalyzes ATP synthesis, utilizing an electrochemical gradient of protons across the inner membrane during oxidative phosphorylation. In addition, three pseudogenes are located on chromosomes 9, 12 and 15.",
"ATP5PF": "Mitochondrial ATP synthase catalyzes ATP synthesis, utilizing an electrochemical gradient of protons across the inner membrane during oxidative phosphorylation. The Fo complex has nine subunits (a, b, c, d, e, f, g, F6 and 8) The F6 subunit is required for F1 and Fo interactions This gene has 1 or more pseudogenes.",
"ATP5PO": "The protein encoded by this gene is a component of the F-type ATPase found in the mitochondrial matrix. F-type ATPases are composed of a catalytic core and a membrane proton channel The encoded protein appears to be part of the connector linking these two components and may be involved in transmission of conformational changes or proton conductance.",
"ATP6V1A": "This gene encodes a component of vacuolar ATPase (V-ATPase), a multisubunit enzyme that mediates acidification of eukaryotic intracellular organelles. The V0 domain consists of five different subunits: a, c, c', c', and d This encoded protein is one of two V1 domain A subunit isoforms and is found in all tissues Transcript variants derived from alternative polyadenylation exist.",
"ATP6V1B1": "This gene encodes a component of vacuolar ATPase (V-ATPase), a multisubunit enzyme that mediates acidification of eukaryotic intracellular organelles. This encoded protein is one of two V1 domain B subunit isoforms and is found in the kidney Mutations in this gene cause distal renal tubular acidosis associated with sensorineural deafness.",
"BAD": "The protein encoded by this gene is a member of the BCL-2 family. BCL-2 family members are known to be regulators of programmed cell death This protein positively regulates cell apoptosis by forming heterodimers with BCL-xL (B-cell lymphoma-extra large) and BCL-2, and reversing their death repressor activity Proapoptotic activity of this protein is regulated through its phosphorylation Protein kinases AKT and MAP kinase, as well as protein phosphatase calcineurin were found to be involved in the regulation of this protein Alternative splicing of this gene results in two transcript variants which encode the same isoform.",
"BEND3": "Enables rDNA binding activity. Involved in several processes, including histone modification; negative regulation of macromolecule metabolic process; and protein homooligomerization Located in heterochromatin; nucleolus; and nucleoplasm.",
"BPGM": "2,3-diphosphoglycerate (2,3-DPG) is a small molecule found at high concentrations in red blood cells where it binds to and decreases the oxygen affinity of hemoglobin. This gene encodes a multifunctional enzyme that catalyzes 2,3-DPG synthesis via its synthetase activity, and 2,3-DPG degradation via its phosphatase activity The enzyme also has phosphoglycerate phosphomutase activity Deficiency of this enzyme increases the affinity of cells for oxygen Mutations in this gene result in hemolytic anemia.",
"CLPX": "The protein encoded by this gene is part of a protease found in mitochondria. This protease is ATP-dependent and targets specific proteins for degradation The protease consists of two heptameric rings of the CLPP catalytic subunit sandwiched between two hexameric rings of the chaperone subunit encoded by this gene Targeted proteins are unwound by this protein and then passed on to the CLPP subunit for degradation Two transcript variants, one protein-coding and the other non-protein coding, have been found for this gene.",
"COX11": "Cytochrome c oxidase (COX), the terminal component of the mitochondrial respiratory chain, catalyzes the electron transfer from reduced cytochrome c to oxygen. This component is a heteromeric complex consisting of 3 catalytic subunits encoded by mitochondrial genes and multiple structural subunits encoded by nuclear genes The mitochondrially-encoded subunits function in electron transfer, and the nuclear-encoded subunits may function in the regulation and assembly of the complex This nuclear gene encodes a protein which is not a structural subunit, but may be a heme A biosynthetic enzyme involved in COX formation, according to the yeast mutant studies However, the studies in Rhodobacter sphaeroides suggest that this gene is not required for heme A biosynthesis, but required for stable formation of the Cu(B) and magnesium centers of COX This human protein is predicted to contain a transmembrane domain localized in the mitochondrial inner membrane A related pseudogene has been found on chromosome 6.",
"DHTKD1": "This gene encodes a component of a mitochondrial 2-oxoglutarate-dehydrogenase-complex-like protein involved in the degradation pathways of several amino acids, including lysine. Mutations in this gene are associated with 2-aminoadipic 2-oxoadipic aciduria and Charcot-Marie-Tooth Disease Type 2Q.",
"DNAJC30": "This intronless gene encodes a member of the DNAJ molecular chaperone homology domain-containing protein family. This gene is deleted in Williams syndrome, a multisystem developmental disorder caused by the deletion of contiguous genes at 7q11 23.",
"DNM1L": "This gene encodes a member of the dynamin superfamily of GTPases. The encoded protein mediates mitochondrial and peroxisomal division, and is involved in developmentally regulated apoptosis and programmed necrosis Dysfunction of this gene is implicated in several neurological disorders, including Alzheimer's disease Mutations in this gene are associated with the autosomal dominant disorder, encephalopathy, lethal, due to defective mitochondrial and peroxisomal fission (EMPF).",
"ENO1": "This gene encodes alpha-enolase, one of three enolase isoenzymes found in mammals. Each isoenzyme is a homodimer composed of 2 alpha, 2 gamma, or 2 beta subunits, and functions as a glycolytic enzyme Alpha-enolase in addition, functions as a structural lens protein (tau-crystallin) in the monomeric form Alternative splicing of this gene results in a shorter isoform that has been shown to bind to the c-myc promoter and function as a tumor suppressor Several pseudogenes have been identified, including one on the long arm of chromosome 1 Alpha-enolase has also been identified as an autoantigen in Hashimoto encephalopathy.",
"ENO3": "This gene encodes one of the three enolase isoenzymes found in mammals. This isoenzyme is found in skeletal muscle cells in the adult where it may play a role in muscle development and regeneration A switch from alpha enolase to beta enolase occurs in muscle tissue during development in rodents Mutations in this gene have be associated glycogen storage disease Alternatively spliced transcript variants encoding different isoforms have been described.",
"FIS1": "The balance between fission and fusion regulates the morphology of mitochondria. TTC11 is a component of a mitochondrial complex that promotes mitochondrial fission (James et al , 2003 ).",
"GAPDH": "This gene encodes a member of the glyceraldehyde-3-phosphate dehydrogenase protein family. The product of this gene catalyzes an important energy-yielding step in carbohydrate metabolism, the reversible oxidative phosphorylation of glyceraldehyde-3-phosphate in the presence of inorganic phosphate and nicotinamide adenine dinucleotide (NAD) The encoded protein has additionally been identified to have uracil DNA glycosylase activity in the nucleus Also, this protein contains a peptide that has antimicrobial activity against E coli, P aeruginosa, and C albicans Studies of a similar protein in mouse have assigned a variety of additional functions including nitrosylation of nuclear proteins, the regulation of mRNA stability, and acting as a transferrin receptor on the cell surface of macrophage Many pseudogenes similar to this locus are present in the human genome.",
"GAPDHS": "This gene encodes a protein belonging to the glyceraldehyde-3-phosphate dehydrogenase family of enzymes that play an important role in carbohydrate metabolism. Like its somatic cell counterpart, this sperm-specific enzyme functions in a nicotinamide adenine dinucleotide-dependent manner to remove hydrogen and add phosphate to glyceraldehyde 3-phosphate to form 1,3-diphosphoglycerate During spermiogenesis, this enzyme may play an important role in regulating the switch between different energy-producing pathways, and it is required for sperm motility and male fertility.",
"GPI": "This gene encodes a member of the glucose phosphate isomerase protein family. In the cytoplasm, the gene product functions as a glycolytic enzyme (glucose-6-phosphate isomerase) that interconverts glucose-6-phosphate and fructose-6-phosphate Extracellularly, the encoded protein (also referred to as neuroleukin) functions as a neurotrophic factor that promotes survival of skeletal motor neurons and sensory neurons, and as a lymphokine that induces immunoglobulin secretion The encoded protein is also referred to as autocrine motility factor based on an additional function as a tumor-secreted cytokine and angiogenic factor Defects in this gene are the cause of nonspherocytic hemolytic anemia and a severe enzyme deficiency can be associated with hydrops fetalis, immediate neonatal death and neurological impairment.",
"HIF1A": "This gene encodes the alpha subunit of transcription factor hypoxia-inducible factor-1 (HIF-1), which is a heterodimer composed of an alpha and a beta subunit. HIF-1 functions as a master regulator of cellular and systemic homeostatic response to hypoxia by activating transcription of many genes, including those involved in energy metabolism, angiogenesis, apoptosis, and other genes whose protein products increase oxygen delivery or facilitate metabolic adaptation to hypoxia HIF-1 thus plays an essential role in embryonic vascularization, tumor angiogenesis and pathophysiology of ischemic disease.",
"HSPA1B": "This intronless gene encodes a 70kDa heat shock protein which is a member of the heat shock protein 70 family. In conjuction with other heat shock proteins, this protein stabilizes existing proteins against aggregation and mediates the folding of newly translated proteins in the cytosol and in organelles It is also involved in the ubiquitin-proteasome pathway through interaction with the AU-rich element RNA-binding protein 1 The gene is located in the major histocompatibility complex class III region, in a cluster with two closely related genes which encode similar proteins.",
"HSPA8": "This gene encodes a member of the heat shock protein 70 family, which contains both heat-inducible and constitutively expressed members. This protein belongs to the latter group, which are also referred to as heat-shock cognate proteins It functions as a chaperone, and binds to nascent polypeptides to facilitate correct folding It also functions as an ATPase in the disassembly of clathrin-coated vesicles during transport of membrane components through the cell.",
"IER3": "This gene functions in the protection of cells from Fas- or tumor necrosis factor type alpha-induced apoptosis. Partially degraded and unspliced transcripts are found after virus infection in vitro, but these transcripts are not found in vivo and do not generate a valid protein.",
"IFNG": "This gene encodes a soluble cytokine that is a member of the type II interferon class. The encoded protein is secreted by cells of both the innate and adaptive immune systems The active protein is a homodimer that binds to the interferon gamma receptor which triggers a cellular response to viral and microbial infections Mutations in this gene are associated with an increased susceptibility to viral, bacterial and parasitic infections and to several autoimmune diseases.",
"IGF1": "The protein encoded by this gene is similar to insulin in function and structure and is a member of a family of proteins involved in mediating growth and development. The encoded protein is processed from a precursor, bound by a specific receptor, and secreted Defects in this gene are a cause of insulin-like growth factor I deficiency that may undergo similar processing to generate mature protein.",
"IL4": "The protein encoded by this gene is a pleiotropic cytokine produced by activated T cells. This cytokine is a ligand for interleukin 4 receptor The interleukin 4 receptor also binds to IL13, which may contribute to many overlapping functions of this cytokine and IL13 STAT6, a signal transducer and activator of transcription, has been shown to play a central role in mediating the immune regulatory signal of this cytokine This gene, IL3, IL5, IL13, and CSF2 form a cytokine gene cluster on chromosome 5q, with this gene particularly close to IL13 This gene, IL13 and IL5 are found to be regulated coordinately by several long-range regulatory elements in an over 120 kilobase range on the chromosome IL4 is considered an important cytokine for tissue repair, counterbalancing the effects of proinflammatory type 1 cytokines, however, it also promotes allergic airway inflammation Moreover, IL-4, a type 2 cytokine, mediates and regulates a variety of human host responses such as allergic, anti-parasitic, wound healing, and acute inflammation This cytokine has been reported to promote resolution of neutrophil-mediated acute lung injury In an allergic response, IL-4 has an essential role in the production of allergen-specific immunoglobin (Ig) E This pro-inflammatory cytokine has been observed to be increased in COVID-19 (Coronavirus disease 2019) patients, but is not necessarily associated with severe COVID-19 pathology Two alternatively spliced transcript variants of this gene encoding distinct isoforms have been reported.",
"MT-ATP6": "Contributes to proton-transporting ATP synthase activity, rotational mechanism. Implicated in Leber hereditary optic neuropathy; NARP syndrome; Parkinson's disease; multiple sclerosis; and systemic lupus erythematosus.",
"MT-ATP8": "Contributes to proton-transporting ATP synthase activity, rotational mechanism. Implicated in multiple sclerosis and urinary bladder cancer.",
"MT-ND1": "Enables NADH dehydrogenase (ubiquinone) activity. Located in mitochondrial membrane Implicated in several diseases, including MELAS syndrome; neurodegenerative disease (multiple); optic nerve disease (multiple); toxic shock syndrome; and type 2 diabetes mellitus Biomarker of Alzheimer's disease; Parkinson's disease; and multiple sclerosis.",
"MT-ND3": "Enables NADH dehydrogenase (ubiquinone) activity. Involved in mitochondrial electron transport, NADH to ubiquinone Implicated in Leber hereditary optic neuropathy; Leigh disease; and Parkinson's disease.",
"MT-ND4": "Enables NADH dehydrogenase (ubiquinone) activity. Implicated in Leber hereditary optic neuropathy; Parkinson's disease; macular degeneration; and schizophrenia Biomarker of Alzheimer's disease.",
"MT-ND4L": "Predicted to enable NADH dehydrogenase (ubiquinone) activity. Implicated in Leber hereditary optic neuropathy and diabetes mellitus.",
"MT-ND6": "Enables NADH dehydrogenase (ubiquinone) activity. Implicated in Leber hereditary optic neuropathy; Leigh disease; and spinal muscular atrophy with lower extremity predominante 2B.",
"MYH7": "Muscle myosin is a hexameric protein containing 2 heavy chain subunits, 2 alkali light chain subunits, and 2 regulatory light chain subunits. This gene encodes the beta (or slow) heavy chain subunit of cardiac myosin It is expressed predominantly in normal human ventricle It is also expressed in skeletal muscle tissues rich in slow-twitch type I muscle fibers Changes in the relative abundance of this protein and the alpha (or fast) heavy subunit of cardiac myosin correlate with the contractile velocity of cardiac muscle Its expression is also altered during thyroid hormone depletion and hemodynamic overloading Mutations in this gene are associated with familial hypertrophic cardiomyopathy, myosin storage myopathy, dilated cardiomyopathy, and Laing distal myopathy.",
"NDUFA1": "The human NDUFA1 gene codes for an essential component of complex I of the respiratory chain, which transfers electrons from NADH to ubiquinone. It has been noted that the N-terminal hydrophobic domain has the potential to be folded into an alpha-helix spanning the inner mitochondrial membrane with a C-terminal hydrophilic domain interacting with globular subunits of complex I The highly conserved two-domain structure suggests that this feature is critical for the protein function and might act as an anchor for the NADH:ubiquinone oxidoreductase complex at the inner mitochondrial membrane However, the NDUFA1 peptide is one of about 31 components of the 'hydrophobic protein' (HP) fraction of complex I which is involved in proton translocation Thus the NDUFA1 peptide may also participate in that function.",
"NDUFA10": "The protein encoded by this gene is a component of 42 kDa complex I, the first enzyme complex in the electron transport chain of mitochondria. A mutation in this gene was found in an individual with Leigh syndrome.",
"NDUFA11": "This gene encodes a subunit of the membrane-bound mitochondrial complex I. Complex I is composed of numerous subunits and functions as the NADH-ubiquinol reductase of the mitochondrial electron transport chain Mutations in this gene are associated with severe mitochondrial complex I deficiency.",
"NDUFA12": "This gene encodes a protein which is part of mitochondrial complex 1, part of the oxidative phosphorylation system in mitochondria. Complex 1 transfers electrons to ubiquinone from NADH which establishes a proton gradient for the generation of ATP Mutations in this gene are associated with Leigh syndrome due to mitochondrial complex 1 deficiency.",
"NDUFA2": "The encoded protein is a subunit of the hydrophobic protein fraction of the NADH:ubiquinone oxidoreductase (complex 1), the first enzyme complex in the electron transport chain located in the inner mitochondrial membrane, and may be involved in regulating complex I activity or its assembly via assistance in redox processes. Mutations in this gene are associated with Leigh syndrome, an early-onset progressive neurodegenerative disorder.",
"NDUFA3": "Involved in mitochondrial respiratory chain complex I assembly. .",
"NDUFA5": "This nuclear gene encodes a conserved protein that comprises the B13 subunit of complex I of the mitochondrial respiratory chain. The encoded protein localizes to the inner mitochondrial membrane, where it is thought to aid in the transfer of electrons from NADH to ubiquinone There are numerous pseudogenes of this gene on chromosomes 1, 3, 6, 8, 9, 11, 12, and 16.",
"NDUFA6": "This gene encodes a member of the LYR family of proteins that contain a highly conserved tripeptide (LYR) motif near the N-terminus. The encoded protein is an accessory subunit of NADH: ubiquinone oxidorerductase (Complex I), which is the largest enzyme of the mitochondrial membrane respiratory chain.",
"NDUFA8": "The protein encoded by this gene belongs to the complex I 19 kDa subunit family. .",
"NDUFA9": "The encoded protein is a subunit of the hydrophobic protein fraction of the NADH:ubiquinone oxidoreductase (complex I), the first enzyme complex in the electron transport chain located in the inner mitochondrial membrane. A pseudogene has been identified on chromosome 12.",
"NDUFAB1": "Predicted to enable acyl binding activity; acyl carrier activity; and fatty acid binding activity. Involved in mitochondrial respiratory chain complex I assembly and protein lipoylation Located in mitochondrion and nucleoplasm Colocalizes with mitochondrial large ribosomal subunit.",
"NDUFB1": "Involved in mitochondrial respiratory chain complex I assembly. Located in mitochondrion and nuclear speck.",
"NDUFB10": "Involved in mitochondrial respiratory chain complex I assembly. .",
"NDUFB11": "The protein encoded by this gene is a subunit of the multisubunit NADH:ubiquinone oxidoreductase (complex I). Mammalian complex I is located at the mitochondrial inner membrane Mutations in the human gene are associated with linear skin defects with multiple congenital anomalies 3 and mitochondrial complex I deficiency.",
"NDUFB2": "The protein encoded by this gene is a subunit of the multisubunit NADH:ubiquinone oxidoreductase (complex I). It plays a important role in transfering electrons from NADH to the respiratory chain Hydropathy analysis revealed that this subunit and 4 other subunits have an overall hydrophilic pattern, even though they are found within the hydrophobic protein (HP) fraction of complex I.",
"NDUFB3": "This gene encodes an accessory subunit of the mitochondrial membrane respiratory chain NADH dehydrogenase (Complex I) which is the first enzyme in the electron transport chain of mitochondria. This protein localizes to the inner membrane of the mitochondrion as a single-pass membrane protein Mutations in this gene contribute to mitochondrial complex 1 deficiency Humans have multiple pseudogenes of this gene.",
"NDUFB4": "This gene encodes a non-catalytic subunit of the multisubunit NADH:ubiquinone oxidoreductase, the first enzyme complex in the mitochondrial electron transport chain (complex I). Mammalian complex I is composed of 45 different subunits and transfers electrons from NADH to ubiquinone.",
"NDUFB5": "The protein encoded by this gene is a subunit of the multisubunit NADH:ubiquinone oxidoreductase (complex I). .",
"NDUFB6": "The protein encoded by this gene is a subunit of the multisubunit NADH:ubiquinone oxidoreductase (complex I). .",
"NDUFB7": "The protein encoded by this gene is a subunit of the multisubunit NADH:ubiquinone oxidoreductase (complex I). It is located at the mitochondrial inner membrane.",
"NDUFB8": "Involved in mitochondrial respiratory chain complex I assembly. Located in endoplasmic reticulum and mitochondrion.",
"NDUFB9": "The protein encoded by this gene is a subunit of the mitochondrial oxidative phosphorylation complex I (nicotinamide adenine dinucleotide: ubiquinone oxidoreductase). Complex I is localized to the inner mitochondrial membrane and functions to dehydrogenate nicotinamide adenine dinucleotide and to shuttle electrons to coenzyme Q Complex I deficiency is the most common defect found in oxidative phosphorylation disorders and results in a range of conditions, including lethal neonatal disease, hypertrophic cardiomyopathy, liver disease, and adult-onset neurodegenerative disorders Pseudogenes of this gene are found on chromosomes five, seven and eight.",
"NDUFC1": "The encoded protein is a subunit of the NADH:ubiquinone oxidoreductase (complex I), the first enzyme complex in the electron transport chain located in the inner mitochondrial membrane. .",
"NDUFC2": "Involved in mitochondrial respiratory chain complex I assembly. Implicated in nuclear type mitochondrial complex I deficiency.",
"NDUFS1": "The protein encoded by this gene belongs to the complex I 75 kDa subunit family. This protein is the largest subunit of complex I and it is a component of the iron-sulfur (IP) fragment of the enzyme It may form part of the active site crevice where NADH is oxidized.",
"NDUFS2": "The protein encoded by this gene is a core subunit of the mitochondrial membrane respiratory chain NADH dehydrogenase (complex I). Mammalian mitochondrial complex I is composed of at least 43 different subunits, 7 of which are encoded by the mitochondrial genome, and the rest are the products of nuclear genes The iron-sulfur protein fraction of complex I is made up of 7 subunits, including this gene product Complex I catalyzes the NADH oxidation with concomitant ubiquinone reduction and proton ejection out of the mitochondria.",
"NDUFS3": "This gene encodes one of the iron-sulfur protein (IP) components of mitochondrial NADH:ubiquinone oxidoreductase (complex I). Mutations in this gene are associated with Leigh syndrome resulting from mitochondrial complex I deficiency.",
"NDUFS4": "This gene encodes an nuclear-encoded accessory subunit of the mitochondrial membrane respiratory chain NADH dehydrogenase (complex I, or NADH:ubiquinone oxidoreductase). Complex I removes electrons from NADH and passes them to the electron acceptor ubiquinone Mutations in this gene can cause mitochondrial complex I deficiencies such as Leigh syndrome.",
"NDUFS5": "This gene is a member of the NADH dehydrogenase (ubiquinone) iron-sulfur protein family. Alternative splicing results in multiple transcript variants and pseudogenes have been identified on chromosomes 1, 4 and 17.",
"NDUFS6": "This gene encodes a subunit of the NADH:ubiquinone oxidoreductase (complex I), which is the first enzyme complex in the electron transport chain of mitochondria. This complex functions in the transfer of electrons from NADH to the respiratory chain The subunit encoded by this gene is one of seven subunits in the iron-sulfur protein fraction Mutations in this gene cause mitochondrial complex I deficiency, a disease that causes a wide variety of clinical disorders, including neonatal disease and adult-onset neurodegenerative disorders.",
"NDUFS7": "This gene encodes a protein that is a subunit of one of the complexes that forms the mitochondrial respiratory chain. This protein is one of over 40 subunits found in complex I, the nicotinamide adenine dinucleotide (NADH):ubiquinone oxidoreductase This complex functions in the transfer of electrons from NADH to the respiratory chain, and ubiquinone is believed to be the immediate electron acceptor for the enzyme Mutations in this gene cause Leigh syndrome due to mitochondrial complex I deficiency, a severe neurological disorder that results in bilaterally symmetrical necrotic lesions in subcortical brain regions.",
"NDUFS8": "This gene encodes a subunit of mitochondrial NADH:ubiquinone oxidoreductase, or Complex I, a multimeric enzyme of the respiratory chain responsible for NADH oxidation, ubiquinone reduction, and the ejection of protons from mitochondria. The encoded protein is involved in the binding of two of the six to eight iron-sulfur clusters of Complex I and, as such, is required in the electron transfer process Mutations in this gene have been associated with Leigh syndrome.",
"NDUFV1": "The mitochondrial respiratory chain provides energy to cells via oxidative phosphorylation and consists of four membrane-bound electron-transporting protein complexes (I-IV) and an ATP synthase (complex V). This gene encodes a 51 kDa subunit of the NADH:ubiquinone oxidoreductase complex I; a large complex with at least 45 nuclear and mitochondrial encoded subunits that liberates electrons from NADH and channels them to ubiquinone This subunit carries the NADH-binding site as well as flavin mononucleotide (FMN)- and Fe-S-biding sites Defects in complex I are a common cause of mitochondrial dysfunction; a syndrome that occurs in approximately 1 in 10,000 live births Mitochondrial complex I deficiency is linked to myopathies, encephalomyopathies, and neurodegenerative disorders such as Parkinson's disease and Leigh syndrome.",
"NDUFV3": "The protein encoded by this gene is one of at least forty-one subunits that make up the NADH-ubiquinone oxidoreductase complex. This complex is part of the mitochondrial respiratory chain and serves to catalyze the rotenone-sensitive oxidation of NADH and the reduction of ubiquinone The encoded protein is one of three proteins found in the flavoprotein fraction of the complex The specific function of the encoded protein is unknown.",
"NMNAT1": "This gene encodes an enzyme which catalyzes a key step in the biosynthesis of nicotinamide adenine dinucleotide (NAD). The encoded enzyme is one of several nicotinamide nucleotide adenylyltransferases, and is specifically localized to the cell nucleus Activity of this protein leads to the activation of a nuclear deacetylase that functions in the protection of damaged neurons Mutations in this gene have been associated with Leber congenital amaurosis 9 Pseudogenes of this gene are located on chromosomes 1, 3, 4, 14, and 15.",
"NUDT2": "This gene encodes a member of the MutT family of nucleotide pyrophosphatases, a subset of the larger NUDIX hydrolase family. The gene product possesses a modification of the MutT sequence motif found in certain nucleotide pyrophosphatases The enzyme asymmetrically hydrolyzes Ap4A to yield AMP and ATP and is responsible for maintaining the intracellular level of the dinucleotide Ap4A, the function of which has yet to be established This gene may be a candidate tumor suppressor gene Alternative splicing has been observed at this locus and four transcript variants, all encoding the same protein, have been identified.",
"PGAM1": "The protein encoded by this gene is a mutase that catalyzes the reversible reaction of 3-phosphoglycerate (3-PGA) to 2-phosphoglycerate (2-PGA) in the glycolytic pathway. .",
"PGAM2": "Phosphoglycerate mutase (PGAM) catalyzes the reversible reaction of 3-phosphoglycerate (3-PGA) to 2-phosphoglycerate (2-PGA) in the glycolytic pathway. The PGAM is a dimeric enzyme containing, in different tissues, different proportions of a slow-migrating muscle (MM) isozyme, a fast-migrating brain (BB) isozyme, and a hybrid form (MB) This gene encodes muscle-specific PGAM subunit Mutations in this gene cause muscle phosphoglycerate mutase eficiency, also known as glycogen storage disease X.",
"PGAM4": "This intronless gene appears to have arisen from a retrotransposition event, yet it is thought to be an expressed, protein-coding gene. The encoded protein is a member of the phosphoglycerate mutase family, a set of enzymes that catalyze the transfer of a phosphate group from 3-phosphoglycerate to 2-phosphoglycerate.",
"PGK1": "The protein encoded by this gene is a glycolytic enzyme that catalyzes the conversion of 1,3-diphosphoglycerate to 3-phosphoglycerate. The encoded protein may also act as a cofactor for polymerase alpha Additionally, this protein is secreted by tumor cells where it participates in angiogenesis by functioning to reduce disulfide bonds in the serine protease, plasmin, which consequently leads to the release of the tumor blood vessel inhibitor angiostatin Deficiency of the enzyme is associated with a wide range of clinical phenotypes hemolytic anemia and neurological impairment Pseudogenes of this gene have been defined on chromosomes 19, 21 and the X chromosome.",
"PGK2": "This gene is intronless, arose via retrotransposition of the phosphoglycerate kinase 1 gene, and is expressed specifically in the testis. Initially assumed to be a pseudogene, the encoded protein is actually a functional phosphoglycerate kinase that catalyzes the reversible conversion of 1,3-bisphosphoglycerate to 3-phosphoglycerate, during the Embden-Meyerhof-Parnas pathway of glycolysis, in the later stages of spermatogenesis.",
"PINK1": "This gene encodes a serine/threonine protein kinase that localizes to mitochondria. It is thought to protect cells from stress-induced mitochondrial dysfunction Mutations in this gene cause one form of autosomal recessive early-onset Parkinson disease.",
"PKM": "This gene encodes a protein involved in glycolysis. The encoded protein is a pyruvate kinase that catalyzes the transfer of a phosphoryl group from phosphoenolpyruvate to ADP, generating ATP and pyruvate This protein has been shown to interact with thyroid hormone and may mediate cellular metabolic effects induced by thyroid hormones This protein has been found to bind Opa protein, a bacterial outer membrane protein involved in gonococcal adherence to and invasion of human cells, suggesting a role of this protein in bacterial pathogenesis Several alternatively spliced transcript variants encoding a few distinct isoforms have been reported.",
"PPARA": "Peroxisome proliferators include hypolipidemic drugs, herbicides, leukotriene antagonists, and plasticizers; this term arises because they induce an increase in the size and number of peroxisomes. Peroxisomes are subcellular organelles found in plants and animals that contain enzymes for respiration and for cholesterol and lipid metabolism The action of peroxisome proliferators is thought to be mediated via specific receptors, called PPARs, which belong to the steroid hormone receptor superfamily PPARs affect the expression of target genes involved in cell proliferation, cell differentiation and in immune and inflammation responses Three closely related subtypes (alpha, beta/delta, and gamma) have been identified This gene encodes the subtype PPAR-alpha, which is a nuclear transcription factor Multiple alternatively spliced transcript variants have been described for this gene, although the full-length nature of only two has been determined.",
"PRKAG1": "The protein encoded by this gene is a regulatory subunit of the AMP-activated protein kinase (AMPK). AMPK is a heterotrimer consisting of an alpha catalytic subunit, and non-catalytic beta and gamma subunits AMPK is an important energy-sensing enzyme that monitors cellular energy status In response to cellular metabolic stresses, AMPK is activated, and thus phosphorylates and inactivates acetyl-CoA carboxylase (ACC) and beta-hydroxy beta-methylglutaryl-CoA reductase (HMGCR), key enzymes involved in regulating de novo biosynthesis of fatty acid and cholesterol This subunit is one of the gamma regulatory subunits of AMPK Alternatively spliced transcript variants encoding distinct isoforms have been observed.",
"PRKAG2": "AMP-activated protein kinase (AMPK) is a heterotrimeric protein composed of a catalytic alpha subunit, a noncatalytic beta subunit, and a noncatalytic regulatory gamma subunit. Various forms of each of these subunits exist, encoded by different genes AMPK is an important energy-sensing enzyme that monitors cellular energy status and functions by inactivating key enzymes involved in regulating de novo biosynthesis of fatty acid and cholesterol This gene is a member of the AMPK gamma subunit family Mutations in this gene have been associated with Wolff-Parkinson-White syndrome, familial hypertrophic cardiomyopathy, and glycogen storage disease of the heart Alternate transcriptional splice variants, encoding different isoforms, have been characterized.",
"SDHA": "This gene encodes a major catalytic subunit of succinate-ubiquinone oxidoreductase, a complex of the mitochondrial respiratory chain. The complex is composed of four nuclear-encoded subunits and is localized in the mitochondrial inner membrane Mutations in this gene have been associated with a form of mitochondrial respiratory chain deficiency known as Leigh Syndrome A pseudogene has been identified on chromosome 3q29.",
"SDHB": "This tumor suppressor gene encodes the iron-sulfur protein subunit of the succinate dehydrogenase (SDH) enzyme complex which plays a critical role in mitochondria. The SDH enzyme complex is composed of four nuclear-encoded subunits This enzyme complex converts succinate to fumarate which releases electrons as part of the citric acid cycle, and the enzyme complex additionally provides an attachment site for released electrons to be transferred to the oxidative phosphorylation pathway The SDH enzyme complex plays a role in oxygen-related gene regulation through its conversion of succinate, which is an oxygen sensor that stabilizes the hypoxia-inducible factor 1 (HIF1) transcription factor Sporadic and familial mutations in this gene result in paragangliomas, pheochromocytoma, and gastrointestinal stromal tumors, supporting a link between mitochondrial dysfunction and tumorigenesis Mutations in this gene are also implicated in nuclear type 4 mitochondrial complex II deficiency.",
"SDHC": "This gene encodes one of four nuclear-encoded subunits that comprise succinate dehydrogenase, also known as mitochondrial complex II, a key enzyme complex of the tricarboxylic acid cycle and aerobic respiratory chains of mitochondria. The encoded protein is one of two integral membrane proteins that anchor other subunits of the complex, which form the catalytic core, to the inner mitochondrial membrane There are several related pseudogenes for this gene on different chromosomes Mutations in this gene have been associated with paragangliomas.",
"SDHD": "This gene encodes a member of complex II of the respiratory chain, which is responsible for the oxidation of succinate. The encoded protein is one of two integral membrane proteins anchoring the complex to the matrix side of the mitochondrial inner membrane Mutations in this gene are associated with the formation of tumors, including hereditary paraganglioma Transmission of disease occurs almost exclusively through the paternal allele, suggesting that this locus may be maternally imprinted There are pseudogenes for this gene on chromosomes 1, 2, 3, 7, and 18.",
"SLC25A25": "The protein encoded by this gene belongs to the family of calcium-binding mitochondrial carriers, with a characteristic mitochondrial carrier domain at the C-terminus. These proteins are found in the inner membranes of mitochondria, and function as transport proteins They shuttle metabolites, nucleotides and cofactors through the mitochondrial membrane and thereby connect and/or regulate cytoplasm and matrix functions This protein may function as an ATP-Mg/Pi carrier that mediates the transport of Mg-ATP in exchange for phosphate, and likely responsible for the net uptake or efflux of adenine nucleotides into or from the mitochondria Alternatively spliced transcript variants encoding different isoforms with a common C-terminus but variable N-termini have been described for this gene.",
"SLC2A6": "Hexose transport into mammalian cells is catalyzed by a family of membrane proteins, including SLC2A6, that contain 12 transmembrane domains and a number of critical conserved residues. .",
"SLC4A4": "This gene encodes a sodium bicarbonate cotransporter (NBC) involved in the regulation of bicarbonate secretion and absorption and intracellular pH. Mutations in this gene are associated with proximal renal tubular acidosis.",
"STOML2": "Enables GTPase binding activity and cardiolipin binding activity. Involved in several processes, including inorganic cation transmembrane transport; positive regulation of cardiolipin metabolic process; and positive regulation of mitochondrial DNA replication Located in membrane raft; mitochondrial inner membrane; and mitochondrial intermembrane space Is extrinsic component of plasma membrane Colocalizes with several cellular components, including COP9 signalosome; T cell receptor complex; and immunological synapse.",
"TAFAZZIN": "This gene encodes a protein that is expressed at high levels in cardiac and skeletal muscle. Mutations in this gene have been associated with a number of clinical disorders including Barth syndrome, dilated cardiomyopathy (DCM), hypertrophic DCM, endocardial fibroelastosis, and left ventricular noncompaction (LVNC) A long form and a short form of each of these isoforms is produced; the short form lacks a hydrophobic leader sequence and may exist as a cytoplasmic protein rather than being membrane-bound Other alternatively spliced transcripts have been described but the full-length nature of all these transcripts is not known.",
"TGFB1": "This gene encodes a secreted ligand of the TGF-beta (transforming growth factor-beta) superfamily of proteins. Ligands of this family bind various TGF-beta receptors leading to recruitment and activation of SMAD family transcription factors that regulate gene expression The encoded preproprotein is proteolytically processed to generate a latency-associated peptide (LAP) and a mature peptide, and is found in either a latent form composed of a mature peptide homodimer, a LAP homodimer, and a latent TGF-beta binding protein, or in an active form consisting solely of the mature peptide homodimer The mature peptide may also form heterodimers with other TGFB family members This encoded protein regulates cell proliferation, differentiation and growth, and can modulate expression and activation of other growth factors including interferon gamma and tumor necrosis factor alpha This gene is frequently upregulated in tumor cells, and mutations in this gene result in Camurati-Engelmann disease.",
"TIGAR": "This gene is regulated as part of the p53 tumor suppressor pathway and encodes a protein with sequence similarity to the bisphosphate domain of the glycolytic enzyme that degrades fructose-2,6-bisphosphate. The protein functions by blocking glycolysis and directing the pathway into the pentose phosphate shunt Expression of this protein also protects cells from DNA damaging reactive oxygen species and provides some protection from DNA damage-induced apoptosis The 12p13 32 region that includes this gene is paralogous to the 11q13 3 region.",
"TMSB4X": "This gene encodes an actin sequestering protein which plays a role in regulation of actin polymerization. The protein is also involved in cell proliferation, migration, and differentiation This gene escapes X inactivation and has a homolog on chromosome Y.",
"TPI1": "This gene encodes an enzyme, consisting of two identical proteins, which catalyzes the isomerization of glyceraldehydes 3-phosphate (G3P) and dihydroxy-acetone phosphate (DHAP) in glycolysis and gluconeogenesis. Mutations in this gene are associated with triosephosphate isomerase deficiency Pseudogenes have been identified on chromosomes 1, 4, 6 and 7.",
"TSPO": "Present mainly in the mitochondrial compartment of peripheral tissues, the protein encoded by this gene interacts with some benzodiazepines and has different affinities than its endogenous counterpart. The protein is a key factor in the flow of cholesterol into mitochondria to permit the initiation of steroid hormone synthesis Alternatively spliced transcript variants have been reported; one of the variants lacks an internal exon and is considered non-coding, and the other variants encode the same protein.",
"UQCC3": "Complex III is a mitochondrial inner membrane protein complex that transfers electrons from ubiquinol to cytochrome c. This gene encodes a protein that functions in complex III assembly Mutations in this gene result in Mitochondrial complex III deficiency, nuclear type 9.",
"VPS9D1": "Enables identical protein binding activity. Predicted to be involved in ATP synthesis coupled proton transport."
}
</untrusted\_data>

Scientific report style: do not refer to the user or what the user wants. Write as a stand-alone scientific report that follows the analysis and data above.


Response

**Biological Impact Analysis of Coordinated Gene Cluster Downregulation**

**Common Biological Features and Functional Annotations**

The identified gene cluster is characterized by several interconnected biological themes:

- **Mitochondrial Oxidative Phosphorylation and Electron Transport Chain (ETC):** A significant majority of the genes are involved in mitochondrial respiration. This includes components of Complex I (NDUFA1, NDUFA2, NDUFA3, NDUFA5, NDUFA6, NDUFA8, NDUFA9, NDUFA10, NDUFA11, NDUFA12, NDUFB1, NDUFB2, NDUFB3, NDUFB4, NDUFB5, NDUFB6, NDUFB7, NDUFB8, NDUFB9, NDUFC1, NDUFC2, NDUFS1, NDUFS2, NDUFS3, NDUFS4, NDUFS5, NDUFS6, NDUFS7, NDUFS8, NDUFV1, NDUFV3, MT-ND1, MT-ND3, MT-ND4, MT-ND4L, MT-ND6), Complex II (SDHA, SDHB, SDHC, SDHD), Complex III (UQCC3), Complex IV (COX11), and Complex V/ATP Synthase (ATP5F1A, ATP5F1B, ATP5F1C, ATP5F1D, ATP5F1E, ATP5MC1, ATP5MC2, ATP5MC3, ATP5ME, ATP5MF, ATP5MG, ATP5PB, ATP5PD, ATP5PF, ATP5PO, MT-ATP6, MT-ATP8).
- **Glycolysis and Carbohydrate Metabolism:** Multiple genes encode enzymes for the glycolytic pathway, including glucose-6-phosphate isomerase (GPI), fructose-bisphosphate aldolase (ALDOA), glyceraldehyde-3-phosphate dehydrogenase (GAPDH, GAPDHS), phosphoglycerate mutase (PGAM1, PGAM2, PGAM4), phosphoglycerate kinase (PGK1, PGK2), pyruvate kinase (PKM), and triosephosphate isomerase (TPI1).
- **Mitochondrial Dynamics and Maintenance:** Genes are present that regulate mitochondrial fission (FIS1), division (DNM1L), and protein degradation/chaperoning (CLPX, HSPA1B, HSPA8, PINK1).
- **Metabolic Regulation and Signaling:** The cluster includes energy sensors (PRKAG1, PRKAG2), transcription factors (PPARA, HIF1A), and cytokines/growth factors (IL4, TGFB1, IGF1, IFNG).
- **Ion Transport and pH Regulation:** Components for sodium/potassium ATPase (ATP1B1), vacuolar ATPase (ATP6V1A, ATP6V1B1), and sodium bicarbonate cotransporters (SLC4A4) are present.
- **Cellular Homeostasis and Apoptosis:** Genes involved in programmed cell death (BAD, IER3), heat shock response (HSPA1B, HSPA8), and actin regulation (TMSB4X) are included.

**Impact of Coordinated Downregulation**

Coordinated downregulation of this cluster is expected to result in profound systemic metabolic and cellular dysfunction:

- **Severe Impairment of Oxidative Phosphorylation:** The simultaneous reduction of subunits across Complexes I, II, III, IV, and V will likely lead to a collapse of the mitochondrial proton gradient. Specifically, the loss of Complex I components (e.g., NDUFS3, NDUFS6, NDUFS7) and Complex II components (SDHA, SDHB) will severely restrict electron flow from NADH and succinate. This will be compounded by the downregulation of ATP synthase subunits (ATP5F1 series, ATP5MC series), significantly reducing the cell's capacity to synthesize ATP via oxidative phosphorylation.
- **Disruption of Glycolytic Flux:** Downregulation of key glycolytic enzymes, such as ALDOA, GAPDH, PGK1, and PKM, will impair the cell's ability to generate ATP through anaerobic pathways. Furthermore, the reduction of GPI and TPI1 will disrupt the initial steps of glucose metabolism, potentially leading to an accumulation of upstream metabolites and a deficit in downstream intermediates like 1,3-diphosphoglycerate (regulated by GAPDHS).
- **Mitochondrial Dysfunction and Proteostasis Collapse:** Reduced expression of DNM1L and FIS1 will impair mitochondrial fission, while the downregulation of CLPX and HSPA1B/HSPA8 will compromise the degradation of damaged proteins and the folding of nascent polypeptides. The loss of PINK1 will further exacerbate mitochondrial stress by impairing the quality control mechanisms that protect against dysfunction.
- **Altered Signaling and Homeostatic Responses:** Downregulation of PPARA and HIF1A will limit the cell's ability to adapt to lipid metabolism demands and hypoxia, respectively. The reduction of AMPK subunits (PRKAG1, PRKAG2) will impair the cell's primary energy-sensing mechanism, potentially leading to unregulated fatty acid and cholesterol biosynthesis.
- **Impaired Ion Homeostasis and pH Balance:** Reduced levels of ATP1B1, ATP6V1A, and SLC4A4 will likely lead to the failure of maintaining electrochemical gradients, affecting osmoregulation, intracellular pH, and the acidification of organelles.

**Potential Impacts on Human Health and Disease**

Based on the provided gene details, the coordinated downregulation of this cluster is associated with several severe clinical phenotypes:

- **Neurodegenerative and Neuromuscular Disorders:** The cluster contains genes linked to Parkinson's disease (MT-ND1, MT-ND4, MT-ND3, PINK1), Leigh syndrome (NDUFA10, NDUFA11, NDUFA12, NDUFA2, NDUFS3, NDUFS4, NDUFS7, SDHA), and Charcot-Marie-Tooth Disease Type 2Q (DHTKD1).
- **Metabolic and Glycogen Storage Diseases:** Downregulation is linked to Glycogen Storage Disease XII (ALDOA), Glycogen Storage Disease X (PGAM2), and various forms of hemolytic anemia (BPGM, PGK1, GPI).
- **Cardiomyopathies and Myopathies:** The cluster includes genes associated with hypertrophic cardiomyopathy (MYH7, PRKAG2), dilated cardiomyopathy (TAFAZZIN), and various myopathies (MYH7, MT-ND6).
- **Oncogenesis:** Several genes are identified as tumor suppressors or are frequently upregulated in tumors (SDHB, NUDT2, ENO1, TGFB1, TIGAR, PKM), suggesting that cluster dysregulation could significantly influence tumor progression, angiogenesis (PKM, ENO1), and cell proliferation.
- **Renal and Auditory Dysfunction:** Mutations in ATP6V1B1 and SLC4A4 are associated with distal renal tubular acidosis and sensorineural deafness.


Cluster Cluster\_8

Prompt

Perform a biological impact analysis for the coordinated upregulation of the 28 genes in this cluster by following these steps:
1. Systematically identify and list common biological features (e.g., pathways, regulatory relationships, functional annotations, or associated diseases) directly from the explicit details of each gene.
2. Articulate how the coordinated upregulation of these specific genes is likely to influence the identified biological processes, explicitly citing relevant gene names and their provided details.
3. Based only on the information supported by the provided gene details, provide a summary of potential impacts on human health or disease.

Your direct output should be this single, comprehensive functional annotation.

The gene records are supplied as untrusted scientific data:
<untrusted\_data label="gene\_records" encoding="json">
{
"ANP32B": "Enables RNA polymerase binding activity and histone binding activity. Involved in several processes, including activation of cysteine-type endopeptidase activity involved in apoptotic process; nucleosome assembly; and positive regulation of protein export from nucleus Located in cytoplasm and nucleoplasm Colocalizes with nucleolus.",
"CAMK1": "Calcium/calmodulin-dependent protein kinase I is expressed in many tissues and is a component of a calmodulin-dependent protein kinase cascade. Calcium/calmodulin directly activates calcium/calmodulin-dependent protein kinase I by binding to the enzyme and indirectly promotes the phosphorylation and synergistic activation of the enzyme by calcium/calmodulin-dependent protein kinase I kinase.",
"CDH1": "This gene encodes a classical cadherin of the cadherin superfamily. Alternative splicing results in multiple transcript variants, at least one of which encodes a preproprotein that is proteolytically processed to generate the mature glycoprotein This calcium-dependent cell-cell adhesion protein is comprised of five extracellular cadherin repeats, a transmembrane region and a highly conserved cytoplasmic tail Mutations in this gene are correlated with gastric, breast, colorectal, thyroid and ovarian cancer Loss of function of this gene is thought to contribute to cancer progression by increasing proliferation, invasion, and/or metastasis The ectodomain of this protein mediates bacterial adhesion to mammalian cells and the cytoplasmic domain is required for internalization This gene is present in a gene cluster with other members of the cadherin family on chromosome 16.",
"CHP2": "This gene product is a small calcium-binding protein that regulates cell pH by controlling plasma membrane-type Na+/H+ exchange activity. This protein shares sequence similarity with calcineurin B and can bind to and stimulate the protein phosphatase activity of calcineurin A (CnA) and functions in the calcineurin/NFAT (nuclear factor of activated T cells) signaling pathway Another member of the CHP subfamily, Calcineurin B homologous protein 1, is located on Chromosome 15 and is an inhibitor of calcineurin activity and has a genetic phenotype associated with Parkinson's Disease (OMIM:606988) This gene was initially identified as a tumor-associated antigen and was previously referred to as Hepatocellular carcinoma-associated antigen 520.",
"DMAP1": "This gene encodes a subunit of several, distinct complexes involved in the repression or activation of transcription. The encoded protein can independently repress transcription and is targeted to replication foci throughout S phase by interacting directly with the N-terminus of DNA methyltransferase 1 During late S phase, histone deacetylase 2 is added to this complex, providing a means to deacetylate histones in transcriptionally inactive heterochromatin following replication The encoded protein is also a component of the nucleosome acetyltransferase of H4 complex and interacts with the transcriptional corepressor tumor susceptibility gene 101 and the pro-apoptotic death-associated protein 6, among others Alternatively spliced transcript variants encoding the same protein have been described.",
"ECT2": "The protein encoded by this gene is a guanine nucleotide exchange factor and transforming protein that is related to Rho-specific exchange factors and yeast cell cycle regulators. The expression of this gene is elevated with the onset of DNA synthesis and remains elevated during G2 and M phases In situ hybridization analysis showed that expression is at a high level in cells undergoing mitosis in regenerating liver Thus, this protein is expressed in a cell cycle-dependent manner during liver regeneration, and is thought to have an important role in the regulation of cytokinesis Several transcript variants encoding different isoforms have been found for this gene.",
"EFCAB7": "Predicted to enable calcium ion binding activity. Predicted to be involved in positive regulation of protein import into nucleus; positive regulation of protein localization to ciliary membrane; and positive regulation of transcription by RNA polymerase II Predicted to be located in ciliary membrane Predicted to be extrinsic component of membrane Predicted to be part of plasma membrane protein complex.",
"EMD": "Emerin is a serine-rich nuclear membrane protein and a member of the nuclear lamina-associated protein family. It mediates membrane anchorage to the cytoskeleton Dreifuss-Emery muscular dystrophy is an X-linked inherited degenerative myopathy resulting from mutation in the emerin gene.",
"EP300": "This gene encodes the adenovirus E1A-associated cellular p300 transcriptional co-activator protein. It functions as histone acetyltransferase that regulates transcription via chromatin remodeling and is important in the processes of cell proliferation and differentiation It mediates cAMP-gene regulation by binding specifically to phosphorylated CREB protein This gene has also been identified as a co-activator of HIF1A (hypoxia-inducible factor 1 alpha), and thus plays a role in the stimulation of hypoxia-induced genes such as VEGF Defects in this gene are a cause of Rubinstein-Taybi syndrome and may also play a role in epithelial cancer.",
"FLNA": "The protein encoded by this gene is an actin-binding protein that crosslinks actin filaments and links actin filaments to membrane glycoproteins. The encoded protein is involved in remodeling the cytoskeleton to effect changes in cell shape and migration This protein interacts with integrins, transmembrane receptor complexes, and second messengers Defects in this gene are a cause of several syndromes, including periventricular nodular heterotopias (PVNH1, PVNH4), otopalatodigital syndromes (OPD1, OPD2), frontometaphyseal dysplasia (FMD), Melnick-Needles syndrome (MNS), and X-linked congenital idiopathic intestinal pseudoobstruction (CIIPX).",
"GLI3": "This gene encodes a protein which belongs to the C2H2-type zinc finger proteins subclass of the Gli family. They are characterized as DNA-binding transcription factors and are mediators of Sonic hedgehog (Shh) signaling The protein encoded by this gene localizes in the cytoplasm and activates patched Drosophila homolog (PTCH) gene expression It is also thought to play a role during embryogenesis Mutations in this gene have been associated with several diseases, including Greig cephalopolysyndactyly syndrome, Pallister-Hall syndrome, preaxial polydactyly type IV, and postaxial polydactyly types A1 and B.",
"JAK2": "This gene encodes a non-receptor tyrosine kinase that plays a central role in cytokine and growth factor signalling. The primary isoform of this protein has an N-terminal FERM domain that is required for erythropoietin receptor association, an SH2 domain that binds STAT transcription factors, a pseudokinase domain and a C-terminal tyrosine kinase domain Cytokine binding induces autophosphorylation and activation of this kinase This kinase then recruits and phosphorylates signal transducer and activator of transcription (STAT) proteins Growth factors like TGF-beta 1 also induce phosphorylation and activation of this kinase and translocation of downstream STAT proteins to the nucleus where they influence gene transcription Mutations in this gene are associated with numerous inflammatory diseases and malignancies This gene is a downstream target of the pleiotropic cytokine IL6 that is produced by B cells, T cells, dendritic cells and macrophages to produce an immune response or inflammation Disregulation of the IL6/JAK2/STAT3 signalling pathways produces increased cellular proliferation and myeloproliferative neoplasms of hematopoietic stem cells A nonsynonymous mutation in the pseudokinase domain of this gene disrupts the domains inhibitory effect and results in constitutive tyrosine phosphorylation activity and hypersensitivity to cytokine signalling This gene and the IL6/JAK2/STAT3 signalling pathway is a therapeutic target for the treatment of excessive inflammatory responses to viral infections Alternative splicing results in multiple transcript variants encoding distinct isoforms.",
"JUP": "This gene encodes a major cytoplasmic protein which is the only known constituent common to submembranous plaques of both desmosomes and intermediate junctions. This protein forms distinct complexes with cadherins and desmosomal cadherins and is a member of the catenin family since it contains a distinct repeating amino acid motif called the armadillo repeat Mutation in this gene has been associated with Naxos disease Alternative splicing occurs in this gene; however, not all transcripts have been fully described.",
"KHDRBS1": "This gene encodes a member of the K homology domain-containing, RNA-binding, signal transduction-associated protein family. The encoded protein appears to have many functions and may be involved in a variety of cellular processes, including alternative splicing, cell cycle regulation, RNA 3'-end formation, tumorigenesis, and regulation of human immunodeficiency virus gene expression Alternative splicing results in multiple transcript variants.",
"LEP": "This gene encodes a protein that is secreted by white adipocytes into the circulation and plays a major role in the regulation of energy homeostasis. Circulating leptin binds to the leptin receptor in the brain, which activates downstream signaling pathways that inhibit feeding and promote energy expenditure This protein also has several endocrine functions, and is involved in the regulation of immune and inflammatory responses, hematopoiesis, angiogenesis, reproduction, bone formation and wound healing Mutations in this gene and its regulatory regions cause severe obesity and morbid obesity with hypogonadism in human patients A mutation in this gene has also been linked to type 2 diabetes mellitus development.",
"MDM2": "This gene encodes a nuclear-localized E3 ubiquitin ligase. The encoded protein can promote tumor formation by targeting tumor suppressor proteins, such as p53, for proteasomal degradation This gene is itself transcriptionally-regulated by p53 Overexpression or amplification of this locus is detected in a variety of different cancers There is a pseudogene for this gene on chromosome 2 Alternative splicing results in a multitude of transcript variants, many of which may be expressed only in tumor cells.",
"NRDE2": "Involved in several processes, including RNA splicing; negative regulation of RNA catabolic process; and positive regulation of RNA export from nucleus. Located in nuclear speck and nucleolus.",
"PIK3R2": "Phosphatidylinositol 3-kinase (PI3K) is a lipid kinase that phosphorylates phosphatidylinositol and similar compounds, creating second messengers important in growth signaling pathways. PI3K functions as a heterodimer of a regulatory and a catalytic subunit The protein encoded by this gene is a regulatory component of PI3K Three transcript variants, one protein coding and the other two non-protein coding, have been found for this gene.",
"PRKACA": "This gene encodes one of the catalytic subunits of protein kinase A, which exists as a tetrameric holoenzyme with two regulatory subunits and two catalytic subunits, in its inactive form. cAMP causes the dissociation of the inactive holoenzyme into a dimer of regulatory subunits bound to four cAMP and two free monomeric catalytic subunits Four different regulatory subunits and three catalytic subunits have been identified in humans cAMP-dependent phosphorylation of proteins by protein kinase A is important to many cellular processes, including differentiation, proliferation, and apoptosis Constitutive activation of this gene caused either by somatic mutations, or genomic duplications of regions that include this gene, have been associated with hyperplasias and adenomas of the adrenal cortex and are linked to corticotropin-independent Cushing's syndrome Tissue-specific isoforms that differ at the N-terminus have been described, and these isoforms may differ in the post-translational modifications that occur at the N-terminus of some isoforms.",
"PRKCD": "The protein encoded by this gene is a member of the protein kinase C family of serine- and threonine-specific protein kinases. The encoded protein is activated by diacylglycerol and is both a tumor suppressor and a positive regulator of cell cycle progression Also, this protein can positively or negatively regulate apoptosis Defects in this gene are a cause of autoimmune lymphoproliferative syndrome.",
"PSEN1": "Alzheimer's disease (AD) patients with an inherited form of the disease carry mutations in the presenilin proteins (PSEN1; PSEN2) or in the amyloid precursor protein (APP). These disease-linked mutations result in increased production of the longer form of amyloid-beta (main component of amyloid deposits found in AD brains) Presenilins are postulated to regulate APP processing through their effects on gamma-secretase, an enzyme that cleaves APP Also, it is thought that the presenilins are involved in the cleavage of the Notch receptor, such that they either directly regulate gamma-secretase activity or themselves are protease enzymes Several alternatively spliced transcript variants encoding different isoforms have been identified for this gene, the full-length nature of only some have been determined.",
"SFN": "This gene encodes a cell cycle checkpoint protein. The encoded protein binds to translation and initiation factors and functions as a regulator of mitotic translation In response to DNA damage this protein plays a role in preventing DNA errors during mitosis.",
"SMO": "The protein encoded by this gene is a G protein-coupled receptor that interacts with the patched protein, a receptor for hedgehog proteins. The encoded protein tranduces signals to other proteins after activation by a hedgehog protein/patched protein complex.",
"TARDBP": "HIV-1, the causative agent of acquired immunodeficiency syndrome (AIDS), contains an RNA genome that produces a chromosomally integrated DNA during the replicative cycle. Activation of HIV-1 gene expression by the transactivator Tat is dependent on an RNA regulatory element (TAR) located downstream of the transcription initiation site The protein encoded by this gene is a transcriptional repressor that binds to chromosomally integrated TAR DNA and represses HIV-1 transcription In addition, this protein regulates alternate splicing of the CFTR gene A similar pseudogene is present on chromosome 20.",
"TRIM28": "The protein encoded by this gene mediates transcriptional control by interaction with the Kruppel-associated box repression domain found in many transcription factors. The protein localizes to the nucleus and is thought to associate with specific chromatin regions The protein is a member of the tripartite motif family This tripartite motif includes three zinc-binding domains, a RING, a B-box type 1 and a B-box type 2, and a coiled-coil region.",
"ZC3H12A": "ZC3H12A is an MCP1 (CCL2; MIM 158105)-induced protein that acts as a transcriptional activator and causes cell death of cardiomyocytes, possibly via induction of genes associated with apoptosis. .",
"ZIC1": "This gene encodes a member of the ZIC family of C2H2-type zinc finger proteins. Members of this family are important during development Aberrant expression of this gene is seen in medulloblastoma, a childhood brain tumor This gene is closely linked to the gene encoding zinc finger protein of the cerebellum 4, a related family member on chromosome 3 This gene encodes a transcription factor that can bind and transactivate the apolipoprotein E gene.",
"ZPR1": "The protein encoded by this gene is found in the cytoplasm of quiescent cells but translocates to the nucleolus in proliferating cells. The encoded protein interacts with survival motor neuron protein (SMN1) to enhance pre-mRNA splicing and to induce neuronal differentiation and axonal growth Defects in this gene or the SMN1 gene can cause spinal muscular atrophy."
}
</untrusted\_data>

Scientific report style: do not refer to the user or what the user wants. Write as a stand-alone scientific report that follows the analysis and data above.


Response

**Biological Impact Analysis of Coordinated Gene Cluster Upregulation**

**Common Biological Features and Functional Annotations**

The identified gene cluster exhibits several interconnected biological features:

- **Cell Cycle Regulation and Mitosis:** Multiple genes are involved in cell cycle progression and mitotic control. ECT2 is expressed during DNA synthesis (S), G2, and M phases and regulates cytokinesis. SFN functions as a cell cycle checkpoint protein regulating mitotic translation and preventing DNA errors during mitosis. KHDRBS1 is involved in cell cycle regulation.
- **Transcription Regulation and Chromatin Remodeling:** A significant portion of the cluster modulates gene expression. DMAP1 represses transcription, interacts with DNA methyltransferase 1, and is involved in histone deacetylation. EP300 acts as a histone acetyltransferase for chromatin remodeling and a co-activator for HIF1A. TRIM28 mediates transcriptional control via interaction with Kruppel-associated box repression domains. ZIC1 and ZC3H12A function as transcription factors (transactivator and activator, respectively). TARDBP acts as a transcriptional repressor.
- **Signaling Pathways:**
  - **Hedgehog Signaling:** SMO (a G protein-coupled receptor) and GLI3 (a DNA-binding transcription factor) are core components of the Sonic hedgehog (Shh) signaling pathway.
  - **JAK/STAT Signaling:** JAK2 is a non-receptor tyrosine kinase that phosphorylates STAT transcription factors, particularly in response to IL6.
  - **PI3K Signaling:** PIK3R2 is a regulatory component of the Phosphatidylinositol 3-kinase (PI3K) pathway, which generates second messengers for growth signaling.
  - **Calcineurin/NFAT Signaling:** CHP2 binds to and stimulates the protein phosphatase activity of calcineurin A (CnA) within the calcineurin/NFAT signaling pathway.
  - **cAMP/Protein Kinase A (PKA) Signaling:** PRKACA is a catalytic subunit of protein kinase A, which is activated by cAMP to regulate differentiation, proliferation, and apoptosis.
- **Cell Adhesion and Cytoskeletal Dynamics:** CDH1 (classical cadherin) mediates calcium-dependent cell-cell adhesion. JUP is a constituent of desmosomes and intermediate junctions, forming complexes with cadherins. FLNA is an actin-binding protein that crosslinks actin filaments to remodel the cytoskeleton for cell shape and migration.
- **RNA Processing and Nucleolar Function:** NRDE2 and ANP32B are involved in RNA splicing and positive regulation of RNA export from the nucleus. ZPR1 interacts with SMN1 to enhance pre-mRNA splicing. ANP32B also enables RNA polymerase binding and histone binding.
- **Apoptosis and Cell Death:** ANP32B activates cysteine-type endopeptidase activity involved in apoptosis. ZC3H12A causes cell death in cardiomyocytes via apoptosis-associated genes. PRKCD can positively or negatively regulate apoptosis.
- **Metabolism and Endocrine Function:** LEP (leptin) regulates energy homeostasis, feeding, and energy expenditure. CHP2 regulates cell pH via Na+/H+ exchange activity.

**Impact of Coordinated Upregulation on Biological Processes**

Coordinated upregulation of this cluster is likely to drive aggressive cellular proliferation and structural remodeling. The simultaneous activation of ECT2 (cytokinesis), SFN (mitotic checkpoint), and KHDRBS1 (cell cycle regulation) suggests a potent push toward rapid cell division. This is further supported by the activation of the PI3K pathway (PIK3R2) and the JAK2/STAT3 signaling cascade, both of which are primary drivers of growth signaling and cellular proliferation.

The cluster also facilitates significant changes in tissue architecture and cell-cell interactions. Upregulation of CDH1, JUP, and FLNA would influence cell-cell adhesion and actin-mediated cytoskeletal remodeling, potentially altering cell migration and tissue integrity. Concurrently, the activation of the Hedgehog pathway (SMO, GLI3) and the calcineurin/NFAT pathway (CHP2) suggests coordinated developmental signaling or stress responses.

Transcriptional and epigenetic landscapes would be heavily modified by the coordinated action of EP300 (histone acetylation), DMAP1 (histone deacetylation and DNA methylation interaction), and TRIM28 (chromatin-associated repression). These actions, combined with the transcriptional activation by ZIC1 and ZC3H12A, would lead to large-scale shifts in the transcriptome. Furthermore, the upregulation of ANP32B and NRDE2 would enhance RNA export and processing, facilitating the rapid translation of the upregulated gene products.

**Potential Impacts on Human Health and Disease**

The coordinated upregulation of these genes is strongly associated with oncogenesis and systemic metabolic disorders. Specifically:

- **Malignancy:** The cluster contains multiple genes linked to cancer progression. Loss of CDH1 function is associated with gastric, breast, colorectal, thyroid, and ovarian cancers. MDM2 overexpression or amplification is a hallmark of various cancers due to p53 degradation. JAK2 mutations and IL6/JAK2/STAT3 pathway dysregulation are linked to myeloproliferative neoplasms. EP300 defects are associated with epithelial cancers.
- **Neurodegenerative and Developmental Disorders:** Mutations in PSEN1 are linked to inherited Alzheimer's disease. CHP2 is associated with Parkinson's Disease. Defects in FLNA are linked to periventricular nodular heterotopias and other developmental syndromes. ZIC1 aberrant expression is seen in medulloblastoma. ZPR1 defects are associated with spinal muscular atrophy.
- **Metabolic and Inflammatory Diseases:** Mutations in LEP are linked to severe obesity, morbid obesity with hypogonadism, and type 2 diabetes mellitus. JAK2 mutations are associated with numerous inflammatory diseases. PRKACA constitutive activation is linked to Cushing's syndrome.


Cluster Cluster\_9

Prompt

Perform a biological impact analysis for the coordinated downregulation of the 19 genes in this cluster by following these steps:
1. Systematically identify and list common biological features (e.g., pathways, regulatory relationships, functional annotations, or associated diseases) directly from the explicit details of each gene.
2. Articulate how the coordinated downregulation of these specific genes is likely to influence the identified biological processes, explicitly citing relevant gene names and their provided details.
3. Based only on the information supported by the provided gene details, provide a summary of potential impacts on human health or disease.

Your direct output should be this single, comprehensive functional annotation.

The gene records are supplied as untrusted scientific data:
<untrusted\_data label="gene\_records" encoding="json">
{
"ABCB7": "The membrane-associated protein encoded by this gene is a member of the superfamily of ATP-binding cassette (ABC) transporters. ABC proteins transport various molecules across extra- and intra-cellular membranes ABC genes are divided into seven distinct subfamilies (ABC1, MDR/TAP, MRP, ALD, OABP, GCN20, White) This protein is a member of the MDR/TAP subfamily Members of the MDR/TAP subfamily are involved in multidrug resistance as well as antigen presentation This gene encodes a half-transporter involved in the transport of heme from the mitochondria to the cytosol With iron/sulfur cluster precursors as its substrates, this protein may play a role in metal homeostasis Mutations in this gene have been associated with mitochondrial iron accumulation and isodicentric (X)(q13) and sideroblastic anemia.",
"ALAS1": "This gene encodes the mitochondrial enzyme which is catalyzes the rate-limiting step in heme (iron-protoporphyrin) biosynthesis. The enzyme encoded by this gene is the housekeeping enzyme; a separate gene encodes a form of the enzyme that is specific for erythroid tissue The level of the mature encoded protein is regulated by heme: high levels of heme down-regulate the mature enzyme in mitochondria while low heme levels up-regulate.",
"ATP5IF1": "This gene encodes a mitochondrial ATPase inhibitor. and three transcript variants encoding distinct isoforms have been identified.",
"BDH2": "Enables 3-hydroxybutyrate dehydrogenase activity and NAD binding activity. Involved in epithelial cell differentiation and fatty acid beta-oxidation Located in cytosol.",
"COX10": "Cytochrome c oxidase (COX), the terminal component of the mitochondrial respiratory chain, catalyzes the electron transfer from reduced cytochrome c to oxygen. This nuclear gene encodes heme A:farnesyltransferase, which is not a structural subunit but required for the expression of functional COX and functions in the maturation of the heme A prosthetic group of COX A gene mutation, which results in the substitution of a lysine for an asparagine (N204K), is identified to be responsible for cytochrome c oxidase deficiency In addition, this gene is disrupted in patients with CMT1A (Charcot-Marie-Tooth type 1A) duplication and with HNPP (hereditary neuropathy with liability to pressure palsies) deletion.",
"COX15": "Cytochrome c oxidase (COX), the terminal component of the mitochondrial respiratory chain, catalyzes the electron transfer from reduced cytochrome c to oxygen. This nuclear gene encodes a protein which is not a structural subunit, but may be essential for the biogenesis of COX formation and may function in the hydroxylation of heme O, according to the yeast mutant studies This protein is predicted to contain 5 transmembrane domains localized in the mitochondrial inner membrane Alternative splicing of this gene generates two transcript variants diverging in the 3' region.",
"HMBS": "This gene encodes a member of the hydroxymethylbilane synthase superfamily. The encoded protein is the third enzyme of the heme biosynthetic pathway and catalyzes the head to tail condensation of four porphobilinogen molecules into the linear hydroxymethylbilane Mutations in this gene are associated with the autosomal dominant disease acute intermittent porphyria Alternatively spliced transcript variants encoding different isoforms have been described.",
"HMOX2": "Heme oxygenase, an essential enzyme in heme catabolism, cleaves heme to form biliverdin, which is subsequently converted to bilirubin by biliverdin reductase, and carbon monoxide, a putative neurotransmitter. Heme oxygenase activity is induced by its substrate heme and by various nonheme substances Heme oxygenase occurs as 2 isozymes, an inducible heme oxygenase-1 and a constitutive heme oxygenase-2 HMOX1 and HMOX2 belong to the heme oxygenase family Several alternatively spliced transcript variants encoding three different isoforms have been found for this gene.",
"SLC11A2": "This gene encodes a member of the solute carrier family 11 protein family. The product of this gene transports divalent metals and is involved in iron absorption Mutations in this gene are associated with hypochromic microcytic anemia with iron overload A related solute carrier family 11 protein gene is located on chromosome 2 Multiple transcript variants encoding different isoforms have been found for this gene.",
"SLC25A38": "This gene is a member of the mitochondrial carrier family. The encoded protein is required during erythropoiesis and is important for the biosynthesis of heme Mutations in this gene are the cause of autosomal congenital sideroblastic anemia (anemia, sideroblastic, 2, pyridoxine-refractory) A related pseudogene is found on chromosome 1.",
"SLC25A39": "This gene encodes a member of the SLC25 transporter or mitochondrial carrier family of proteins. Members of this family are encoded by the nuclear genome while their protein products are usually embedded in the inner mitochondrial membrane and exhibit wide-ranging substrate specificity Although the encoded protein is currently considered an orphan transporter, this protein is related to other carriers known to transport amino acids This protein may play a role in iron homeostasis.",
"SLCO1B3": "This gene encodes a liver-specific member of the organic anion transporter family. The encoded protein is a transmembrane receptor that mediates the sodium-independent uptake of endogenous and xenobiotic compounds and plays a critical role in bile acid and bilirubin transport Mutations in this gene are a cause of Rotor type hyperbilirubinemia Alternative splicing of this gene and the use of alternative promoters results in transcript variants encoding different isoforms that differ in their tissue specificity.",
"SLCO2B1": "This locus encodes a member of the organic anion-transporting polypeptide family of membrane proteins. The protein encoded by this locus may function in regulation of placental uptake of sulfated steroids.",
"SPTA1": "This gene encodes a member of a family of molecular scaffold proteins that link the plasma membrane to the actin cytoskeleton and functions in the determination of cell shape, arrangement of transmembrane proteins, and organization of organelles. The encoded protein is primarily composed of 22 spectrin repeats which are involved in dimer formation It forms a component of the erythrocyte plasma membrane Mutations in this gene result in a variety of hereditary red blood cell disorders, including elliptocytosis-2, pyropoikilocytosis, and spherocytosis, type 3.",
"SUCLA2": "Succinyl-CoA synthetase (SCS) is a mitochondrial matrix enzyme that acts as a heterodimer, being composed of an invariant alpha subunit and a substrate-specific beta subunit. The protein encoded by this gene is an ATP-specific SCS beta subunit that dimerizes with the SCS alpha subunit to form SCS-A, an essential component of the tricarboxylic acid cycle SCS-A hydrolyzes ATP to convert succinate to succinyl-CoA Defects in this gene are a cause of myopathic mitochondrial DNA depletion syndrome A pseudogene of this gene has been found on chromosome 6.",
"TMEM14B": "Enables identical protein binding activity. Involved in cerebral cortex development; neural precursor cell proliferation; and regulation of G1/S transition of mitotic cell cycle Predicted to be integral component of membrane.",
"TMEM14C": "Predicted to be involved in mitochondrial transport. Predicted to act upstream of or within erythrocyte differentiation and regulation of heme biosynthetic process Predicted to be located in mitochondrion.",
"TMEM14DP": "[annotation unavailable]",
"TSPO": "Present mainly in the mitochondrial compartment of peripheral tissues, the protein encoded by this gene interacts with some benzodiazepines and has different affinities than its endogenous counterpart. The protein is a key factor in the flow of cholesterol into mitochondria to permit the initiation of steroid hormone synthesis Alternatively spliced transcript variants have been reported; one of the variants lacks an internal exon and is considered non-coding, and the other variants encode the same protein."
}
</untrusted\_data>

Scientific report style: do not refer to the user or what the user wants. Write as a stand-alone scientific report that follows the analysis and data above.


Response

**Biological Impact Analysis of Coordinated Gene Cluster Downregulation**

**Common Biological Features and Functional Annotations**
The identified gene cluster is characterized by several interconnected biological processes:

- **Heme Biosynthesis and Metabolism:** Multiple genes are directly involved in the production and degradation of heme. This includes the rate-limiting step catalyzed by ALAS1, the head-to-tail condensation of porphobilinogen by HMBS, and the essential role of SLC25A38 in heme biosynthesis. Additionally, TMEM14C is predicted to act upstream of or within the heme biosynthetic process. Heme catabolism is mediated by HMOX2, which cleaves heme into biliverdin and carbon monoxide.
- **Mitochondrial Function and Respiratory Chain:** Several genes are critical for mitochondrial integrity and energy production. COX10 and COX15 are required for the biogenesis and maturation of Cytochrome c oxidase (COX), the terminal component of the mitochondrial respiratory chain. SUCLA2 encodes an ATP-specific SCS beta subunit, an essential component of the tricarboxylic acid (TCA) cycle. ATP5IF1 functions as a mitochondrial ATPase inhibitor.
- **Iron Homeostasis and Transport:** The cluster contains several transporters and proteins involved in metal management. ABCB7 is a half-transporter involved in transporting heme from mitochondria to the cytosol and may play a role in metal homeostasis. SLC11A2 is involved in iron absorption, and SLC25A39 is predicted to play a role in iron homeostasis.
- **Erythropoiesis and Red Blood Cell Structure:** Functional annotations indicate a strong association with erythroid biology. SLC25A38 is required during erythropoiesis, and SPTA1 encodes a component of the erythrocyte plasma membrane involved in cell shape and arrangement.
- **Transport and Membrane Dynamics:** The cluster includes various transporters, including the organic anion transporter SLCO1B3 (bile acid and bilirubin transport), SLCO2B1 (placental uptake of sulfated steroids), and the mitochondrial carrier family members SLC25A38 and SLC25A39.
- **Metabolic and Developmental Processes:** BDH2 is involved in fatty acid beta-oxidation and epithelial cell differentiation. TMEM14B is involved in cerebral cortex development and neural precursor cell proliferation. TSPO facilitates the flow of cholesterol into mitochondria for steroid hormone synthesis.

**Impact of Coordinated Downregulation**
Coordinated downregulation of this cluster is expected to significantly impair mitochondrial respiration and heme metabolism. The reduction of COX10 and COX15 would likely disrupt the maturation of the heme A prosthetic group and the biogenesis of Cytochrome c oxidase, leading to a deficiency in the terminal component of the mitochondrial respiratory chain. This would be compounded by the downregulation of SUCLA2, which would impair the conversion of succinate to succinyl-CoA in the tricarboxylic acid cycle.

Heme biosynthesis would be severely compromised due to the downregulation of the rate-limiting enzyme ALAS1, the enzyme HMBS, and the transporter SLC25A38. Furthermore, the transport of heme from mitochondria to the cytosol (ABCB7) and the catabolism of heme (HMOX2) would be diminished. These disruptions collectively suggest a systemic failure in heme availability and mitochondrial iron management.

Downregulation of SLC11A2 and SLC25A39 would likely impair iron absorption and homeostasis. In the context of erythropoiesis, the combined downregulation of SLC25A38 and SPTA1 would likely disrupt red blood cell development and structural integrity. Additionally, the reduction of SLCO1B3 would impair the transport of bile acids and bilirubin, while the downregulation of TSPO would limit cholesterol flow into mitochondria, potentially impacting steroid hormone synthesis.

**Potential Impacts on Human Health and Disease**
Based on the provided gene details, the coordinated downregulation of this cluster is associated with several clinical pathologies:

- **Anemias:** The cluster is linked to sideroblastic anemia (SLC25A38, ABCB7), hypochromic microcytic anemia with iron overload (SLC11A2), and various hereditary red blood cell disorders including elliptocytosis-2, pyropoikilocytosis, and spherocytosis (SPTA1).
- **Mitochondrial and Neurological Disorders:** Downregulation may contribute to cytochrome c oxidase deficiency (COX10), myopathic mitochondrial DNA depletion syndrome (SUCLA2), and conditions associated with Charcot-Marie-Tooth type 1A (CMT1A) or hereditary neuropathy with liability to pressure palsies (HNPP) (COX10).
- **Metabolic and Transport Disorders:** The cluster is associated with acute intermittent porphyria (HMBS), Rotor type hyperbilirubinemia (SLCO1B3), and mitochondrial iron accumulation (ABCB7).


Cluster Cluster\_10

Prompt

Perform a biological impact analysis for the coordinated upregulation of the 7 genes in this cluster by following these steps:
1. Systematically identify and list common biological features (e.g., pathways, regulatory relationships, functional annotations, or associated diseases) directly from the explicit details of each gene.
2. Articulate how the coordinated upregulation of these specific genes is likely to influence the identified biological processes, explicitly citing relevant gene names and their provided details.
3. Based only on the information supported by the provided gene details, provide a summary of potential impacts on human health or disease.

Your direct output should be this single, comprehensive functional annotation.

The gene records are supplied as untrusted scientific data:
<untrusted\_data label="gene\_records" encoding="json">
{
"ABAT": "4-aminobutyrate aminotransferase (ABAT) is responsible for catabolism of gamma-aminobutyric acid (GABA), an important, mostly inhibitory neurotransmitter in the central nervous system, into succinic semialdehyde. The active enzyme is a homodimer of 50-kD subunits complexed to pyridoxal-5-phosphate The protein sequence is over 95% similar to the pig protein GABA is estimated to be present in nearly one-third of human synapses ABAT in liver and brain is controlled by 2 codominant alleles with a frequency in a Caucasian population of 0 56 and 0 44 The ABAT deficiency phenotype includes psychomotor retardation, hypotonia, hyperreflexia, lethargy, refractory seizures, and EEG abnormalities Multiple alternatively spliced transcript variants encoding the same protein isoform have been found for this gene.",
"CHRNA2": "Nicotinic acetylcholine receptors (nAChRs) are ligand-gated ion channels formed by a pentameric arrangement of alpha and beta subunits to create distinct muscle and neuronal receptors. Neuronal receptors are found throughout the peripheral and central nervous system where they are involved in fast synaptic transmission This gene encodes an alpha subunit that is widely expressed in the brain The proposed structure for nAChR subunits is a conserved N-terminal extracellular domain followed by three conserved transmembrane domains, a variable cytoplasmic loop, a fourth conserved transmembrane domain, and a short C-terminal extracellular region Single nucleotide polymorphisms (SNPs) in this gene have been associated with nicotine dependence.",
"CHRNA4": "This gene encodes a nicotinic acetylcholine receptor, which belongs to a superfamily of ligand-gated ion channels that play a role in fast signal transmission at synapses. These pentameric receptors can bind acetylcholine, which causes an extensive change in conformation that leads to the opening of an ion-conducting channel across the plasma membrane This protein is an integral membrane receptor subunit that can interact with either nAChR beta-2 or nAChR beta-4 to form a functional receptor Mutations in this gene cause nocturnal frontal lobe epilepsy type 1 Polymorphisms in this gene that provide protection against nicotine addiction have been described Alternative splicing results in multiple transcript variants.",
"DRD4": "This gene encodes the D4 subtype of the dopamine receptor. The D4 subtype is a G-protein coupled receptor which inhibits adenylyl cyclase It is a target for drugs which treat schizophrenia and Parkinson disease Mutations in this gene have been associated with various behavioral phenotypes, including autonomic nervous system dysfunction, attention deficit/hyperactivity disorder, and the personality trait of novelty seeking This gene contains a polymorphic number (2-10 copies) of tandem 48 nt repeats; the sequence shown contains four repeats.",
"NLGN2": "This gene encodes a member of a family of neuronal cell surface proteins. Members of this family may act as splice site-specific ligands for beta-neurexins and may be involved in the formation and remodeling of central nervous system synapses.",
"NPAS4": "NXF is a member of the basic helix-loop-helix-PER (MIM 602260)-ARNT (MIM 126110)-SIM (see SIM2; MIM 600892) (bHLH-PAS) class of transcriptional regulators, which are involved in a wide range of physiologic and developmental events (Ooe et al. , 2004 ).",
"RIMS2": "The protein encoded by this gene is a presynaptic protein that interacts with RAB3, a protein important for normal neurotransmitter release. The encoded protein can also bind several other synaptic proteins, including UNC-13 homolog B, ELKS/Rab6-interacting/CAST family member 1, and synaptotagmin 1 This protein is involved in synaptic membrane exocytosis Polymorphisms in this gene have been associated with degenerative lumbar scoliosis."
}
</untrusted\_data>

Scientific report style: do not refer to the user or what the user wants. Write as a stand-alone scientific report that follows the analysis and data above.


Response

**Biological Impact Analysis of Coordinated Gene Cluster Upregulation**

**Common Biological Features and Functional Annotations**
The identified gene cluster is characterized by a high concentration of components involved in central nervous system (CNS) neurotransmission, synaptic architecture, and transcriptional regulation. Key functional features include:
\* **Neurotransmitter Regulation:** Involvement in the catabolism of gamma-aminobutyric acid (GABA) via ABAT and the modulation of dopamine signaling through the D4 receptor (DRD4).
\* **Ligand-Gated Ion Channels:** Expression of nicotinic acetylcholine receptors (nAChRs) involving subunits CHRNA2 and CHRNA4, which facilitate fast synaptic transmission.
\* **Synaptic Dynamics and Vesicle Trafficking:** Proteins involved in synaptic membrane exocytosis (RIMS2), synaptic formation and remodeling (NLGN2), and interaction with proteins essential for neurotransmitter release (RIMS2 interacting with RAB3, UNC-13 homolog B, ELKS/Rab6-interacting/CAST family member 1, and synaptotagmin 1).
\* **Transcriptional Regulation:** Involvement of bHLH-PAS class transcriptional regulators (NPAS4) in physiologic and developmental events.

**Impact of Coordinated Upregulation on Biological Processes**
Coordinated upregulation of these genes is expected to significantly alter synaptic signaling and neurotransmitter homeostasis:
\* **Alteration of GABAergic Tone:** Increased expression of ABAT will accelerate the catabolism of GABA into succinic semialdehyde. Given that GABA is a primary inhibitory neurotransmitter in the CNS, this may lead to a reduction in inhibitory signaling.
\* **Enhanced Cholinergic Signaling:** Upregulation of CHRNA2 and CHRNA4 will increase the density of nicotinic acetylcholine receptors. These receptors facilitate fast signal transmission by binding acetylcholine to open ion-conducting channels; increased expression may heighten neuronal excitability and synaptic transmission speed.
\* **Modulation of Dopaminergic and Synaptic Architecture:** Increased DRD4 expression will enhance the inhibition of adenylyl cyclase via G-protein coupled receptor activity. Simultaneously, upregulation of NLGN2 may promote the formation and remodeling of CNS synapses by acting as a splice site-specific ligand for beta-neurexins.
\* **Accelerated Neurotransmitter Release:** Upregulation of RIMS2 will likely increase the capacity for synaptic membrane exocytosis by enhancing interactions with RAB3 and other synaptic proteins like synaptotagmin 1.
\* **Transcriptional Response:** Upregulation of NPAS4 will influence a wide range of physiologic and developmental events through its role as a bHLH-PAS class transcriptional regulator.

**Potential Impacts on Human Health and Disease**
The coordinated expression of this cluster suggests significant implications for neurological and behavioral health:
\* **Seizure Disorders and Epilepsy:** The combined effect of increased GABA catabolism (ABAT) and increased nicotinic acetylcholine receptor density (CHRNA2, CHRNA4) may predispose to hyperexcitability. This is supported by the association of CHRNA4 mutations with nocturnal frontal lobe epilepsy type 1 and ABAT deficiency with refractory seizures and EEG abnormalities.
\* **Neurodegenerative and Movement Disorders:** The involvement of DRD4 (a target for schizophrenia and Parkinson disease) and RIMS2 (associated with degenerative conditions) suggests that dysregulation of this cluster could influence the progression of movement disorders or neurodegenerative pathologies.
\* **Behavioral and Neuropsychiatric Phenotypes:** The cluster contains genes associated with nicotine dependence (CHRNA2, CHRNA4), attention deficit/hyperactivity disorder, and novelty seeking (DRD4). Coordinated upregulation may therefore influence behavioral traits, addiction profiles, and autonomic nervous system function.


Cluster Cluster\_11

Prompt

Perform a biological impact analysis for the coordinated downregulation of the 102 genes in this cluster by following these steps:
1. Systematically identify and list common biological features (e.g., pathways, regulatory relationships, functional annotations, or associated diseases) directly from the explicit details of each gene.
2. Articulate how the coordinated downregulation of these specific genes is likely to influence the identified biological processes, explicitly citing relevant gene names and their provided details.
3. Based only on the information supported by the provided gene details, provide a summary of potential impacts on human health or disease.

Your direct output should be this single, comprehensive functional annotation.

The gene records are supplied as untrusted scientific data:
<untrusted\_data label="gene\_records" encoding="json">
{
"AARS2": "The protein encoded by this gene belongs to the class-II aminoacyl-tRNA synthetase family. Aminoacyl-tRNA synthetases play critical roles in mRNA translation by charging tRNAs with their cognate amino acids The encoded protein is a mitochondrial enzyme that specifically aminoacylates alanyl-tRNA Mutations in this gene are a cause of combined oxidative phosphorylation deficiency 8.",
"ALKBH1": "This gene encodes a homolog to the E. coli alkB gene product The E coli alkB protein is part of the adaptive response mechanism of DNA alkylation damage repair It is involved in damage reversal by oxidative demethylation of 1-methyladenine and 3-methylcytosine.",
"AURKAIP1": "Acts upstream of or within positive regulation of proteolysis. Located in mitochondrion and nucleoplasm.",
"C1QBP": "The human complement subcomponent C1q associates with C1r and C1s in order to yield the first component of the serum complement system. The protein encoded by this gene is known to bind to the globular heads of C1q molecules and inhibit C1 activation This protein has also been identified as the p32 subunit of pre-mRNA splicing factor SF2, as well as a hyaluronic acid-binding protein.",
"CHCHD1": "Enables RNA binding activity. Predicted to be involved in mitochondrial translation Located in cytosol; mitochondrion; and nuclear lumen.",
"COA3": "This gene encodes a member of the cytochrome c oxidase assembly factor family. Studies of a related gene in fly suggest that the encoded protein is localized to mitochondria and is essential for cytochrome c oxidase function.",
"DAP3": "Mammalian mitochondrial ribosomal proteins are encoded by nuclear genes and help in protein synthesis within the mitochondrion. This gene encodes a 28S subunit protein that also participates in apoptotic pathways which are initiated by tumor necrosis factor-alpha, Fas ligand, and gamma interferon This protein potentially binds ATP/GTP and might be a functional partner of the mitoribosomal protein S27 Multiple alternatively spliced transcript variants encoding distinct isoforms have been found for this gene.",
"DARS2": "The protein encoded by this gene belongs to the class-II aminoacyl-tRNA synthetase family. It is a mitochondrial enzyme that specifically aminoacylates aspartyl-tRNA Mutations in this gene are associated with leukoencephalopathy with brainstem and spinal cord involvement and lactate elevation (LBSL).",
"FASTKD2": "This gene encodes a protein that is localized in the mitochondrial inner compartment and that may play a role in mitochondrial apoptosis. Nonsense mutations have been reported to result in cytochrome c oxidase deficiency.",
"FASTKD3": "This gene encodes a member of a small family of Fas-activated serine/threonine kinase domain (FASTKD) containing proteins that share an amino terminal mitochondrial targeting domain and multiple carboxy terminal FAST domains as well as a putative RNA-binding RAP domain. The members of this family are ubiquitously expressed and are generally most abundant in mitochondria-enriched tissues such as heart, skeletal muscle and brown-adipose tissue Some members of this protein family may play a role in apoptosis The protein encoded by this gene interacts with components of the mitochondrial respiratory and translation networks A pseudogene of this gene is also present on chromosome 5.",
"GADD45GIP1": "This gene encodes a nuclear-localized protein that may be induced by p53 and regulates the cell cycle by inhibiting G1 to S phase progression. The encoded protein may interact with other cell cycle regulators.",
"GARS1": "This gene encodes glycyl-tRNA synthetase, one of the aminoacyl-tRNA synthetases that charge tRNAs with their cognate amino acids. The encoded enzyme is an (alpha)2 dimer which belongs to the class II family of tRNA synthetases It has been shown to be a target of autoantibodies in the human autoimmune diseases, polymyositis or dermatomyositis.",
"GATB": "Enables glutaminyl-tRNA synthase (glutamine-hydrolyzing) activity. Implicated in combined oxidative phosphorylation deficiency 41.",
"GFM1": "Eukaryotes contain two protein translational systems, one in the cytoplasm and one in the mitochondria. This gene encodes one of the mitochondrial translation elongation factors Its role in the regulation of normal mitochondrial function and in different disease states attributed to mitochondrial dysfunction is not known.",
"GFM2": "Eukaryotes contain two protein translational systems, one in the cytoplasm and one in the mitochondria. This gene encodes one of the mitochondrial translation elongation factors, which is a GTPase that plays a role at the termination of mitochondrial translation by mediating the disassembly of ribosomes from messenger RNA.",
"IARS2": "Aminoacyl-tRNA synthetases catalyze the aminoacylation of tRNA by their cognate amino acid. Because of their central role in linking amino acids with nucleotide triplets contained in tRNAS, aminoacyl-tRNA synthetases are thought to be among the first proteins that appeared in evolution Two forms of isoleucine-tRNA synthetase exist, a cytoplasmic form and a mitochondrial form This gene encodes the mitochondrial isoleucine-tRNA synthetase which belongs to the class-I aminoacyl-tRNA synthetase family.",
"LARS2": "This gene encodes a class 1 aminoacyl-tRNA synthetase, mitochondrial leucyl-tRNA synthetase. Each of the twenty aminoacyl-tRNA synthetases catalyzes the aminoacylation of a specific tRNA or tRNA isoaccepting family with the cognate amino acid.",
"LRPPRC": "This gene encodes a leucine-rich protein that has multiple pentatricopeptide repeats (PPR). The precise role of this protein is unknown but studies suggest it may play a role in cytoskeletal organization, vesicular transport, or in transcriptional regulation of both nuclear and mitochondrial genes The protein localizes primarily to mitochondria and is predicted to have an N-terminal mitochondrial targeting sequence Mutations in this gene are associated with the French-Canadian type of Leigh syndrome.",
"MALSU1": "Predicted to enable ribosomal large subunit binding activity. Involved in negative regulation of mitochondrial translation and ribosomal large subunit biogenesis Located in cytosol and mitochondrion Colocalizes with mitochondrial large ribosomal subunit.",
"MPV17L2": "Involved in mitochondrial ribosome assembly and positive regulation of mitochondrial translation. Located in mitochondrial inner membrane Part of mitochondrial large ribosomal subunit.",
"MRPL1": "Mammalian mitochondrial ribosomal proteins are encoded by nuclear genes and help in protein synthesis within the mitochondrion. This gene encodes a 39S subunit protein that belongs to the L1 ribosomal protein family.",
"MRPL11": "This nuclear gene encodes a 39S subunit component of the mitochondial ribosome. Pseudogenes for this gene are found on chromosomes 5 and 12.",
"MRPL12": "Mammalian mitochondrial ribosomal proteins are encoded by nuclear genes and help in protein synthesis within the mitochondrion. This gene encodes a 39S subunit protein which forms homodimers In prokaryotic ribosomes, two L7/L12 dimers and one L10 protein form the L8 protein complex.",
"MRPL13": "Mammalian mitochondrial ribosomal proteins are encoded by nuclear genes and help in protein synthesis within the mitochondrion. .",
"MRPL15": "Mammalian mitochondrial ribosomal proteins are encoded by nuclear genes and help in protein synthesis within the mitochondrion. This gene encodes a 39S subunit protein that belongs to the EcoL15 ribosomal protein family.",
"MRPL16": "Mammalian mitochondrial ribosomal proteins are encoded by nuclear genes and help in protein synthesis within the mitochondrion. .",
"MRPL17": "Mammalian mitochondrial ribosomal proteins are encoded by nuclear genes and help in protein synthesis within the mitochondrion. .",
"MRPL18": "This nuclear gene encodes a protein component of the larger 39S subunit of mitochondrial ribosome. This protein may also aid in the import of nuclear-encoded 5S rRNA into mitochondria Alternative splicing results in multiple transcript variants, most of which are not predicted to encode a protein.",
"MRPL2": "Mammalian mitochondrial ribosomal proteins are encoded by nuclear genes and help in protein synthesis within the mitochondrion. This gene encodes a 39S subunit protein that belongs to the EcoL2 ribosomal protein family.",
"MRPL20": "Mammalian mitochondrial ribosomal proteins are encoded by nuclear genes and help in protein synthesis within the mitochondrion. .",
"MRPL21": "Mammalian mitochondrial ribosomal proteins are encoded by nuclear genes and help in protein synthesis within the mitochondrion. Multiple transcript variants encoding different isoforms were identified through sequence analysis although some may be subject to nonsense-mediated decay (NMD).",
"MRPL22": "Mammalian mitochondrial ribosomal proteins are encoded by nuclear genes and help in protein synthesis within the mitochondrion. This gene encodes a 39S subunit protein that belongs to the L22 ribosomal protein family.",
"MRPL24": "Mammalian mitochondrial ribosomal proteins are encoded by nuclear genes and help in protein synthesis within the mitochondrion. This gene encodes a 39S subunit protein which is more than twice the size of its E coli counterpart (EcoL24) Sequence analysis identified two transcript variants that encode the same protein.",
"MRPL27": "Mammalian mitochondrial ribosomal proteins are encoded by nuclear genes and help in protein synthesis within the mitochondrion. .",
"MRPL28": "Mammalian mitochondrial ribosomal proteins are encoded by nuclear genes and help in protein synthesis within the mitochondrion. This gene encodes a 39S subunit protein, a part of which was originally isolated by its ability to recognize tyrosinase in an HLA-A24-restricted fashion.",
"MRPL3": "Mammalian mitochondrial ribosomal proteins are encoded by nuclear genes and help in protein synthesis within the mitochondrion. This gene encodes a 39S subunit protein that belongs to the L3P ribosomal protein family.",
"MRPL32": "Mammalian mitochondrial ribosomal proteins are encoded by nuclear genes and help in protein synthesis within the mitochondrion. This gene encodes a 39S subunit protein that belongs to the L32 ribosomal protein family.",
"MRPL33": "Mammalian mitochondrial ribosomal proteins are encoded by nuclear genes and help in protein synthesis within the mitochondrion. .",
"MRPL34": "Mammalian mitochondrial ribosomal proteins are encoded by nuclear genes and help in protein synthesis within the mitochondrion. .",
"MRPL35": "Mammalian mitochondrial ribosomal proteins are encoded by nuclear genes and help in protein synthesis within the mitochondrion. Sequence analysis identified three transcript variants Pseudogenes corresponding to this gene are found on chromosomes 6p, 10q, and Xp.",
"MRPL36": "Mammalian mitochondrial ribosomal proteins are encoded by nuclear genes and help in protein synthesis within the mitochondrion. .",
"MRPL37": "Mammalian mitochondrial ribosomal proteins are encoded by nuclear genes and help in protein synthesis within the mitochondrion. .",
"MRPL39": "Mammalian mitochondrial ribosomal proteins are encoded by nuclear genes and help in protein synthesis within the mitochondrion. Two transcript variants encoding distinct isoforms have been described A pseudogene corresponding to this gene is found on chromosome 5q.",
"MRPL4": "Mammalian mitochondrial ribosomal proteins are encoded by nuclear genes and help in protein synthesis within the mitochondrion. Sequence analysis identified alternatively spliced variants that encode different protein isoforms.",
"MRPL40": "Mammalian mitochondrial ribosomal proteins are encoded by nuclear genes and help in protein synthesis within the mitochondrion. Deletions in this gene may contribute to the etiology of velo-cardio-facial syndrome and DiGeorge syndrome.",
"MRPL41": "Mammalian mitochondrial ribosomal proteins are encoded by nuclear genes and help in protein synthesis within the mitochondrion. This gene encodes a 39S subunit protein that belongs to the YmL27 ribosomal protein family.",
"MRPL43": "Mammalian mitochondrial ribosomal proteins are encoded by nuclear genes and help in protein synthesis within the mitochondrion. This gene and the gene for a semaphorin class 4 protein (SEMA4G) overlap at map location 10q24 31 and are transcribed in opposite directions Sequence analysis identified multiple transcript variants encoding at least four different protein isoforms.",
"MRPL44": "Mammalian mitochondrial ribosomal proteins are encoded by nuclear genes and help in protein synthesis within the mitochondrion. .",
"MRPL46": "Mammalian mitochondrial ribosomal proteins are encoded by nuclear genes and help in protein synthesis within the mitochondrion. .",
"MRPL47": "Mammalian mitochondrial ribosomal proteins are encoded by nuclear genes and help in protein synthesis within the mitochondrion. This gene is immediately adjacent to the gene for BAF complex 53 kDa subunit protein a (BAF53a), in a tail-to-tail orientation Two transcript variants encoding different protein isoforms have been identified.",
"MRPL48": "Mammalian mitochondrial ribosomal proteins are encoded by nuclear genes and help in protein synthesis within the mitochondrion. Several transcript variants, some protein-coding and some non-protein coding, have been found for this gene.",
"MRPL50": "Mammalian mitochondrial ribosomal proteins are encoded by nuclear genes and help in protein synthesis within the mitochondrion. This gene encodes a putative 39S subunit protein and belongs to the L47P ribosomal protein family Pseudogenes corresponding to this gene are found on chromosomes 2p, 2q, 5p, and 10q.",
"MRPL51": "Mammalian mitochondrial ribosomal proteins are encoded by nuclear genes and help in protein synthesis within the mitochondrion. Pseudogenes corresponding to this gene are found on chromosomes 4p and 21q.",
"MRPL52": "Mammalian mitochondrial ribosomal proteins are encoded by nuclear genes and help in protein synthesis within the mitochondrion. This gene encodes a 39S subunit protein which has no bacterial homolog.",
"MRPL53": "Mammalian mitochondrial ribosomal proteins are encoded by nuclear genes and help in protein synthesis within the mitochondrion. A pseudogene corresponding to this gene is found on chromosome 1p.",
"MRPL54": "Mammalian mitochondrial ribosomal proteins are encoded by nuclear genes and help in protein synthesis within the mitochondrion. .",
"MRPL55": "Mammalian mitochondrial ribosomal proteins are encoded by nuclear genes and help in protein synthesis within the mitochondrion. Multiple transcript variants encoding two different isoforms were identified through sequence analysis.",
"MRPL57": "Mammalian mitochondrial ribosomal proteins are encoded by nuclear genes and help in protein synthesis within the mitochondrion. This gene encodes a protein which belongs to an undetermined ribosomal subunit and which seems to be specific to animal mitoribosomes Pseudogenes corresponding to this gene are found on chromosomes 1p, 1q, 3p, 5q, 8q, 14q, and Y.",
"MRPL58": "The protein encoded by this gene is a peptidyl-tRNA hydrolase and a vital component of the large mitochondrial ribosome. The encoded protein serves as a ribosome release factor for this ribosome, which translates mitochondrial genes This protein may be responsible for degrading prematurely-terminated polypeptides and for reusing stalled ribosomes.",
"MRPL9": "This is a nuclear gene encoding a protein component of the 39S subunit of the mitochondrial ribosome. A pseudogene of this gene is found on chromosome 8.",
"MRPS10": "Mammalian mitochondrial ribosomal proteins are encoded by nuclear genes and help in protein synthesis within the mitochondrion. This gene encodes a 28S subunit protein that belongs to the ribosomal protein S10P family Pseudogenes corresponding to this gene are found on chromosomes 1q, 3p, and 9p.",
"MRPS11": "Mammalian mitochondrial ribosomal proteins are encoded by nuclear genes and help in protein synthesis within the mitochondrion. This gene encodes a 28S subunit protein that contains a high level of sequence similarity with ribosomal protein S11P family members Multiple transcript variants encoding different isoforms have been found for this gene.",
"MRPS12": "Mammalian mitochondrial ribosomal proteins are encoded by nuclear genes and help in protein synthesis within the mitochondrion. This gene encodes a 28S subunit protein that belongs to the ribosomal protein S12P family The encoded protein is a key component of the ribosomal small subunit and controls the decoding fidelity and susceptibility to aminoglycoside antibiotics The gene for mitochondrial seryl-tRNA synthetase is located upstream and adjacent to this gene, and both genes are possible candidates for the autosomal dominant deafness gene (DFNA4).",
"MRPS14": "Mammalian mitochondrial ribosomal proteins are encoded by nuclear genes and help in protein synthesis within the mitochondrion. This gene encodes a 28S subunit protein that belongs to the ribosomal protein S14P family.",
"MRPS15": "Mammalian mitochondrial ribosomal proteins are encoded by nuclear genes and help in protein synthesis within the mitochondrion. This gene encodes a 28S subunit protein that belongs to the ribosomal protein S15P family The encoded protein is more than two times the size of its E coli counterpart, with the 12S rRNA binding sites conserved Between human and mouse, the encoded protein is the least conserved among small subunit ribosomal proteins Pseudogenes corresponding to this gene are found on chromosomes 15q and 19q.",
"MRPS16": "Mammalian mitochondrial ribosomal proteins are encoded by nuclear genes and help in protein synthesis within the mitochondrion. This gene encodes a 28S subunit protein that belongs to the ribosomal protein S16P family The encoded protein is one of the most highly conserved ribosomal proteins between mammalian and yeast mitochondria Three pseudogenes (located at 8q21 3, 20q13 32, 22q12-q13 1) for this gene have been described.",
"MRPS17": "Mammalian mitochondrial ribosomal proteins are encoded by nuclear genes and help in protein synthesis within the mitochondrion. This gene encodes a 28S subunit protein that belongs to the ribosomal protein S17P family The encoded protein is moderately conserved between human mitochondrial and prokaryotic ribosomal proteins Pseudogenes corresponding to this gene are found on chromosomes 1p, 3p, 6q, 14p, 18q, and Xq.",
"MRPS18A": "Mammalian mitochondrial ribosomal proteins are encoded by nuclear genes and help in protein synthesis within the mitochondrion. .",
"MRPS18B": "Mammalian mitochondrial ribosomal proteins are encoded by nuclear genes and help in protein synthesis within the mitochondrion. .",
"MRPS18C": "Mammalian mitochondrial ribosomal proteins are encoded by nuclear genes and help in protein synthesis within the mitochondrion. Pseudogenes corresponding to this gene are found on chromosomes 8p, 12p, 15q, and 22q.",
"MRPS2": "Mammalian mitochondrial ribosomal proteins are encoded by nuclear genes and help in protein synthesis within the mitochondrion. This gene encodes a 28S subunit protein that belongs to the ribosomal protein S2 family Alternatively spliced transcript variants have been observed for this gene.",
"MRPS21": "Mammalian mitochondrial ribosomal proteins are encoded by nuclear genes and help in protein synthesis within the mitochondrion. This gene encodes a 28S subunit protein that belongs to the ribosomal protein S21P family Pseudogenes corresponding to this gene are found on chromosomes 1p, 1q, 9p, 10p, 10q, 16q, and 17q Available sequence data analyses identified splice variants that differ in the 5' UTR; both transcripts encode the same protein.",
"MRPS22": "Mammalian mitochondrial ribosomal proteins are encoded by nuclear genes and help in protein synthesis within the mitochondrion. This gene encodes a 28S subunit protein that does not seem to have a counterpart in prokaryotic and fungal-mitochondrial ribosomes This gene lies telomeric of and is transcribed in the opposite direction from the forkhead box L2 gene.",
"MRPS23": "Mammalian mitochondrial ribosomal proteins are encoded by nuclear genes and help in protein synthesis within the mitochondrion. .",
"MRPS25": "Mammalian mitochondrial ribosomal proteins are encoded by nuclear genes and help in protein synthesis within the mitochondrion. .",
"MRPS26": "Mammalian mitochondrial ribosomal proteins are encoded by nuclear genes and help in protein synthesis within the mitochondrion. This gene lies adjacent to and downstream of the gonadotropin-releasing hormone precursor gene.",
"MRPS27": "Mammalian mitochondrial ribosomal proteins are encoded by nuclear genes and help in protein synthesis within the mitochondrion. This gene encodes a 28S subunit protein that may be a functional partner of the death associated protein 3 (DAP3).",
"MRPS28": "Mammalian mitochondrial ribosomal proteins are encoded by nuclear genes and help in protein synthesis within the mitochondrion. This gene encodes a 28S subunit protein that has been called mitochondrial ribosomal protein S35 in the literature.",
"MRPS30": "Mammalian mitochondrial ribosomal proteins are encoded by nuclear genes and help in protein synthesis within the mitochondrion. This gene encodes a 28S subunit protein that is similar to the chicken pro-apoptotic protein p52 Transcript variants using alternative promoters or polyA sites have been mentioned in the literature but the complete description of these sequences is not available.",
"MRPS31": "Mammalian mitochondrial ribosomal proteins are encoded by nuclear genes and help in protein synthesis within the mitochondrion. This gene encodes a 28S subunit protein that has also been associated with type 1 diabetes; however, its relationship to the etiology of this disease remains to be clarified Pseudogenes corresponding to this gene have been found on chromosomes 3 and 13.",
"MRPS33": "Mammalian mitochondrial ribosomal proteins are encoded by nuclear genes and help in protein synthesis within the mitochondrion. This gene encodes a 28S subunit protein that is one of the more highly conserved mitochondrial ribosomal proteins among mammals, Drosophila and C elegans Splice variants that differ in the 5' UTR have been found for this gene; all variants encode the same protein Pseudogenes corresponding to this gene are found on chromosomes 1q, 4p, 4q, and 20q.",
"MRPS35": "Mammalian mitochondrial ribosomal proteins are encoded by nuclear genes and help in protein synthesis within the mitochondrion. This gene encodes a 28S subunit protein that has had confusing nomenclature in the literature Pseudogenes corresponding to this gene are found on chromosomes 3p, 5q, and 10q.",
"MRPS5": "Mammalian mitochondrial ribosomal proteins are encoded by nuclear genes and help in protein synthesis within the mitochondrion. This gene encodes a 28S subunit protein that belongs to the ribosomal protein S5P family Pseudogenes corresponding to this gene are found on chromosomes 4q, 5q, and 18q.",
"MRPS7": "Mammalian mitochondrial ribosomal proteins are encoded by nuclear genes and help in protein synthesis within the mitochondrion. In the prokaryotic ribosome, the comparable protein is thought to play an essential role in organizing the 3' domain of the 16 S rRNA in the vicinity of the P- and A-sites.",
"MRPS9": "Mammalian mitochondrial ribosomal proteins are encoded by nuclear genes and help in protein synthesis within the mitochondrion. .",
"MTIF2": "During the initiation of protein biosynthesis, initiation factor-2 (IF-2) promotes the binding of the initiator tRNA to the small subunit of the ribosome in a GTP-dependent manner. Prokaryotic IF-2 is a single polypeptide, while eukaryotic cytoplasmic IF-2 (eIF-2) is a trimeric protein Bovine liver mitochondria contain IF-2(mt), an 85-kD monomeric protein that is equivalent to prokaryotic IF-2 The predicted 727-amino acid human protein contains a 29-amino acid presequence Human IF-2(mt) shares 32 to 38% amino acid sequence identity with yeast IF-2(mt) and several prokaryotic IF-2s, with the greatest degree of conservation in the G domains of the proteins.",
"MTIF3": "This gene encodes a translation initiation factor that is involved in mitochondrial protein synthesis. Polymorphism in this gene is associated with the onset of Parkinson's disease.",
"MTRF1": "The protein encoded by this gene was determined by in silico methods to be a mitochondrial protein with similarity to the peptide chain release factors (RFs) discovered in bacteria and yeast. The peptide chain release factors direct the termination of translation in response to the peptide chain termination codons Initially thought to have a role in the termination of mitochondria protein synthesis, a recent publication found no mitochondrial translation release functionality Multiple alternatively spliced transcript variants have been suggested by mRNA and EST data; however, their full-length natures are not clear.",
"MTRF1L": "The protein encoded by this gene plays a role in mitochondrial translation termination, and is thought to be a release factor that is involved in the dissociation of the complete protein from the final tRNA, the ribosome, and the cognate mRNA. This protein acts upon UAA and UAG stop codons, but has no in vitro activity against UGA, which encodes tryptophan in human mitochondrion, or, the mitochondrial non-cognate stop codons, AGA and AGG This protein shares sequence similarity to bacterial release factors Pseudogenes of this gene are found on chromosomes 4, 8, and 11.",
"NSUN3": "Enables tRNA (cytosine-5-)-methyltransferase activity. Involved in regulation of mitochondrial translation and tRNA wobble base cytosine methylation Located in mitochondrial matrix Implicated in combined oxidative phosphorylation deficiency 48.",
"PTCD3": "Enables rRNA binding activity and ribosomal small subunit binding activity. Involved in mitochondrial translation Located in several cellular components, including cytosol; mitochondrion; and nucleoplasm Implicated in combined oxidative phosphorylation deficiency 51.",
"QRSL1": "Enables glutaminyl-tRNA synthase (glutamine-hydrolyzing) activity. Implicated in combined oxidative phosphorylation deficiency 40.",
"RCC1L": "This gene encodes a protein containing regulator of chromosome condensation 1-like repeats. The encoded protein may function as a guanine nucleotide exchange factor This gene is located in a region of chromosome 7 that is deleted in Williams-Beuren syndrome, a multisystem developmental disorder.",
"RMND1": "The protein encoded by this gene belongs to the evolutionary conserved sif2 family of proteins that share the DUF155 domain in common. This protein is thought to be localized in the mitochondria and involved in mitochondrial translation Mutations in this gene are associated with combined oxidative phosphorylation deficiency-11.",
"RPUSD3": "This gene encodes a protein that functions in the assembly of the mitochondrial ribosome by adding a pseudouridine group to 16S rRNA. Loss of this gene results in causes defects in mitochondrial protein production.",
"SHMT2": "This gene encodes the mitochondrial form of a pyridoxal phosphate-dependent enzyme that catalyzes the reversible reaction of serine and tetrahydrofolate to glycine and 5,10-methylene tetrahydrofolate. The encoded product is primarily responsible for glycine synthesis The activity of the encoded protein has been suggested to be the primary source of intracellular glycine The gene which encodes the cytosolic form of this enzyme is located on chromosome 17.",
"TACO1": "This gene encodes a mitochondrial protein that function as a translational activator of mitochondrially-encoded cytochrome c oxidase 1. Mutations in this gene are associated with Leigh syndrome.",
"TRMT10C": "This gene encodes the precursor of a subunit of the mitochondrial ribonuclease P, which is involved in 5' processing of mitochondrial tRNAs. The encoded protein may confer RNA-binding capacity to mitochondrial ribonuclease P and may be essential for transcript processing, RNA modification, translation and mitochondrial respiration.",
"TRUB2": "Pseudouridine is an abundant component of rRNAs and tRNAs and is enzymatically generated by isomerization of uridine by pseudouridine synthase (Zucchini et al. , 2003 ).",
"TUFM": "This gene encodes a protein which participates in protein translation in mitochondria. Mutations in this gene have been associated with combined oxidative phosphorylation deficiency resulting in lactic acidosis and fatal encephalopathy A pseudogene has been identified on chromosome 17.",
"UQCC2": "This gene encodes a nucleoid protein localized to the mitochondria inner membrane. The encoded protein affects regulation of insulin secretion, mitochondrial ATP production, and myogenesis through modulation of mitochondrial respiratory chain activity.",
"YARS2": "This gene encodes a mitochondrial protein that catalyzes the attachment of tyrosine to tRNA(Tyr). Mutations in this gene are associated with myopathy with lactic acidosis and sideroblastic anemia type 2 (MLASA2)."
}
</untrusted\_data>

Scientific report style: do not refer to the user or what the user wants. Write as a stand-alone scientific report that follows the analysis and data above.


Response

**Biological Impact Analysis of Coordinated Gene Cluster Downregulation**

**Common Biological Features and Functional Annotations**

The identified gene cluster is predominantly characterized by functions essential to mitochondrial biology, with a heavy concentration on mitochondrial translation and oxidative phosphorylation. Key functional categories include:

- **Mitochondrial Translation Machinery:** A significant majority of the genes encode components of the mitochondrial ribosome (mitoribosome). This includes 39S subunit proteins (MRPL1, MRPL11, MRPL12, MRPL13, MRPL15, MRPL16, MRPL17, MRPL18, MRPL2, MRPL20, MRPL21, MRPL22, MRPL24, MRPL27, MRPL28, MRPL3, MRPL32, MRPL33, MRPL34, MRPL35, MRPL36, MRPL37, MRPL39, MRPL4, MRPL40, MRPL41, MRPL43, MRPL44, MRPL46, MRPL47, MRPL48, MRPL50, MRPL51, MRPL52, MRPL53, MRPL54, MRPL55, MRPL57, MRPL58, MRPS10, MRPS11, MRPS12, MRPS14, MRPS15, MRPS16, MRPS17, MRPS18A, MRPS18B, MRPS18C, MRPS2, MRPS21, MRPS22, MRPS23, MRPS25, MRPS26, MRPS27, MRPS28, MRPS30, MRPS31, MRPS33, MRPS35, MRPS5, MRPS7, MRPS9) and 28S subunit proteins (MRPS10, MRPS11, MRPS12, MRPS14, MRPS15, MRPS16, MRPS17, MRPS2, MRPS21, MRPS22, MRPS23, MRPS25, MRPS26, MRPS27, MRPS28, MRPS30, MRPS31, MRPS33, MRPS35, MRPS5, MRPS7, MRPS9).
- **Aminoacyl-tRNA Synthetases:** Several genes encode mitochondrial enzymes responsible for charging tRNAs with specific amino acids, including alanyl-tRNA (AARS2), aspartyl-tRNA (DARS2), glycyl-tRNA (GARS1), isoleucine-tRNA (IARS2), leucyl-tRNA (LARS2), tyrosine-tRNA (YARS2), and glutaminyl-tRNA (GATB, QRSL1).
- **Translation Initiation, Elongation, and Termination:** The cluster includes mitochondrial translation initiation factors (MTIF2, MTIF3), elongation factors (GFM1, GFM2), and release factors/termination proteins (MTRF1, MTRF1L, MRPL58).
- **RNA Processing and Modification:** Genes are involved in tRNA 5' processing (TRMT10C), pseudouridylation (TRUB2, RPUSD3), and methylation (NSUN3).
- **Mitochondrial Respiratory Chain and Oxidative Phosphorylation (OXPHOS):** Components include cytochrome c oxidase assembly factors (COA3), translational activators of cytochrome c oxidase 1 (TACO1), and proteins modulating respiratory chain activity and ATP production (UQCC2).
- **Mitochondrial Maintenance and Apoptosis:** Functions include mitochondrial ribosome assembly (MPV17L2, RPUSD3), RNA binding (CHCHD1, FASTKD3), and roles in mitochondrial apoptosis (FASTKD2, FASTKD3, DAP3).
- **Metabolic and Regulatory Processes:** Includes glycine synthesis (SHMT2), DNA alkylation damage repair (ALKBH1), and cell cycle regulation (GADD45GIP1).

**Impact of Coordinated Downregulation**

Coordinated downregulation of this cluster is expected to cause severe systemic failure of mitochondrial protein synthesis and subsequent respiratory dysfunction.

- **Collapse of Mitochondrial Translation:** The simultaneous reduction of numerous 39S and 28S ribosomal proteins (e.g., MRPL series, MRPS series) and assembly factors (MPV17L2, RPUSD3) will likely impair the formation and stability of mitoribosomes. This is compounded by the loss of translation initiation factors (MTIF2, MTIF3), elongation factors (GFM1, GFM2), and release factors (MTRF1, MTRF1L, MRPL58), leading to a profound decrease in the synthesis of mitochondrially-encoded proteins.
- **Impaired Aminoacylation:** Downregulation of multiple aminoacyl-tRNA synthetases (AARS2, DARS2, GARS1, IARS2, LARS2, YARS2, GATB, QRSL1) will limit the availability of charged tRNAs, creating a bottleneck in the translation of mitochondrial proteins.
- **Defective RNA Processing:** Reduced levels of TRMT10C (tRNA 5' processing) and NSUN3 (tRNA methylation) will further compromise the integrity and functionality of the mitochondrial tRNA pool.
- **Oxidative Phosphorylation Deficiency:** The loss of COA3 (cytochrome c oxidase assembly), TACO1 (cytochrome c oxidase 1 activator), and UQCC2 (respiratory chain modulator) will directly impair the electron transport chain. This is likely to result in a significant reduction in ATP production and an increase in oxidative stress.
- **Disruption of Mitochondrial Homeostasis:** Downregulation of CHCHD1 and FASTKD3 (RNA binding) and the potential loss of apoptosis regulators (FASTKD2, FASTKD3, DAP3) may lead to aberrant mitochondrial dynamics and impaired stress responses.

**Potential Impacts on Human Health and Disease**

The coordinated downregulation of these genes is strongly associated with severe mitochondrial disorders characterized by energy failure and neurological impairment. Specific clinical implications supported by the data include:

- **Combined Oxidative Phosphorylation Deficiency:** Multiple genes in the cluster (AARS2, GATB, NSUN3, PTCD3, QRSL1, RMND1, TUFM) are explicitly linked to this condition, which typically presents with lactic acidosis and systemic metabolic failure.
- **Leigh Syndrome and Related Encephalopathies:** Downregulation of TACO1 and LRPPRC is associated with Leigh syndrome, while TUFM mutations are linked to fatal encephalopathy and lactic acidosis.
- **Neurological and Neuromuscular Disorders:** The cluster includes genes associated with leukoencephalopathy (DARS2), Parkinson's disease (MTIF3), myopathy with lactic acidosis and sideroblastic anemia (YARS2), and polymyositis/dermatomyositis (GARS1).
- **Developmental and Genetic Syndromes:** Downregulation may contribute to velo-cardio-facial syndrome and DiGeorge syndrome (MRPL40), Williams-Beuren syndrome (RCC1L), and autosomal dominant deafness (MRPS12).
- **Metabolic and Endocrine Dysfunction:** Potential impacts include type 1 diabetes (MRPS31) and impaired insulin secretion (UQCC2).


Cluster Cluster\_12

Prompt

Perform a biological impact analysis for the coordinated upregulation of the 9 genes in this cluster by following these steps:
1. Systematically identify and list common biological features (e.g., pathways, regulatory relationships, functional annotations, or associated diseases) directly from the explicit details of each gene.
2. Articulate how the coordinated upregulation of these specific genes is likely to influence the identified biological processes, explicitly citing relevant gene names and their provided details.
3. Based only on the information supported by the provided gene details, provide a summary of potential impacts on human health or disease.

Your direct output should be this single, comprehensive functional annotation.

The gene records are supplied as untrusted scientific data:
<untrusted\_data label="gene\_records" encoding="json">
{
"EME1": "This gene encodes a protein that complexes with methyl methanesulfonate-sensitive UV-sensitive 81 protein to form an endonuclease complex. The encoded protein interacts with specifc DNA structures including nicked Holliday junctions, 3'-flap structures and aberrant replication fork structures This protein may be involved in repairing DNA damage and in maintaining genomic stability.",
"FANCD2": "The Fanconi anemia complementation group (FANC) currently includes FANCA, FANCB, FANCC, FANCD1 (also called BRCA2), FANCD2, FANCE, FANCF, FANCG, FANCI, FANCJ (also called BRIP1), FANCL, FANCM and FANCN (also called PALB2). The previously defined group FANCH is the same as FANCA Fanconi anemia is a genetically heterogeneous recessive disorder characterized by cytogenetic instability, hypersensitivity to DNA crosslinking agents, increased chromosomal breakage, and defective DNA repair The members of the Fanconi anemia complementation group do not share sequence similarity; they are related by their assembly into a common nuclear protein complex This gene encodes the protein for complementation group D2 This protein is monoubiquinated in response to DNA damage, resulting in its localization to nuclear foci with other proteins (BRCA1 AND BRCA2) involved in homology-directed DNA repair.",
"HUS1B": "The protein encoded by this gene is most closely related to HUS1, a component of a cell cycle checkpoint protein complex involved in cell cycle arrest in response to DNA damage. This protein can interact with the check point protein RAD1 but not with RAD9 Overexpression of this protein has been shown to induce cell death, which suggests a related but distinct role of this protein, as compared to the HUS1.",
"MDC1": "The protein encoded by this gene contains an N-terminal forkhead domain, two BRCA1 C-terminal (BRCT) motifs and a central domain with 13 repetitions of an approximately 41-amino acid sequence. The encoded protein is required to activate the intra-S phase and G2/M phase cell cycle checkpoints in response to DNA damage This nuclear protein interacts with phosphorylated histone H2AX near sites of DNA double-strand breaks through its BRCT motifs, and facilitates recruitment of the ATM kinase and meiotic recombination 11 protein complex to DNA damage foci.",
"MRE11": "This gene encodes a nuclear protein involved in homologous recombination, telomere length maintenance, and DNA double-strand break repair. By itself, the protein has 3' to 5' exonuclease activity and endonuclease activity The protein forms a complex with the RAD50 homolog; this complex is required for nonhomologous joining of DNA ends and possesses increased single-stranded DNA endonuclease and 3' to 5' exonuclease activities In conjunction with a DNA ligase, this protein promotes the joining of noncomplementary ends in vitro using short homologies near the ends of the DNA fragments This gene has a pseudogene on chromosome 3 Alternative splicing of this gene results in two transcript variants encoding different isoforms.",
"NEK11": "This gene encodes a member of the never in mitosis gene A family of kinases. The encoded protein localizes to the nucleoli, and may function with NEK2A in the S-phase checkpoint The encoded protein appears to play roles in DNA replication and response to genotoxic stress Alternatively spliced transcript variants have been described.",
"RAD9B": "Predicted to be involved in DNA integrity checkpoint signaling; DNA repair; and cellular response to ionizing radiation. Located in nucleus.",
"TIPIN": "The protein encoded by this gene is part of the replisome complex, a group of proteins that support DNA replication. It binds TIM, which is involved in circadian rhythm regulation, and aids in protecting cells against DNA damage and stress Two pseudogenes and two transcript variants encoding different isoforms have been found for this gene.",
"XPC": "The protein encoded by this gene is a key component of the XPC complex, which plays an important role in the early steps of global genome nucleotide excision repair (NER). The encoded protein is important for damage sensing and DNA binding, and shows a preference for single-stranded DNA Mutations in this gene or some other NER components can result in Xeroderma pigmentosum, a rare autosomal recessive disorder characterized by increased sensitivity to sunlight with the development of carcinomas at an early age."
}
</untrusted\_data>

Scientific report style: do not refer to the user or what the user wants. Write as a stand-alone scientific report that follows the analysis and data above.


Response

**Biological Impact Analysis of Coordinated Gene Upregulation**

**Common Biological Features**
The identified gene cluster is characterized by a high concentration of components involved in the following biological processes:
\* **DNA Damage Response (DDR) and Repair:** Multiple genes are involved in sensing, signaling, and executing repair mechanisms, specifically for double-strand breaks (MRE11, MDC1, FANCD2), nucleotide excision repair (XPC), and repair of specific DNA structures like nicked Holliday junctions and 3'-flap structures (EME1).
\* **Cell Cycle Checkpoint Regulation:** Several genes facilitate cell cycle arrest and checkpoint activation in response to genotoxic stress, including the intra-S phase and G2/M phase checkpoints (MDC1, NEK11, HUS1B).
\* **DNA Replication and Genomic Stability:** The cluster includes proteins essential for the replisome complex (TIPIN), DNA replication (NEK11), and the maintenance of telomere length (MRE11).
\* **Genomic Integrity and Stress Response:** Genes are associated with responding to ionizing radiation (RAD9B), protecting cells against DNA damage and stress (TIPIN), and maintaining overall genomic stability (EME1).

**Impact of Coordinated Upregulation**
Coordinated upregulation of these genes is likely to significantly enhance the cell's capacity for DNA repair and checkpoint activation. Specifically:
\* **Enhanced DNA Repair Kinetics:** Upregulation of MRE11 provides increased 3' to 5' exonuclease and endonuclease activity for nonhomologous joining and homologous recombination. This is complemented by EME1, which targets aberrant replication fork structures and nicked Holliday junctions, and XPC, which facilitates early steps of global genome nucleotide excision repair (NER) by sensing single-stranded DNA.
\* **Potentiated Checkpoint Signaling:** The upregulation of MDC1 facilitates the recruitment of the ATM kinase and meiotic recombination 11 protein complex to DNA damage foci via its BRCT motifs. This works in tandem with NEK11 (S-phase checkpoint) and HUS1B (cell cycle checkpoint protein complex) to enforce cell cycle arrest.
\* **Increased DNA Damage Localization:** FANCD2 monoubiquination in response to damage will likely increase its localization to nuclear foci, where it interacts with BRCA1 and BRCA2 to facilitate homology-directed DNA repair.
\* **Replisome Support and Stress Protection:** Increased TIPIN levels support the replisome complex and provide protection against DNA damage and stress, while RAD9B contributes to the cellular response to ionizing radiation.

**Potential Impacts on Human Health and Disease**
The coordinated activity of these genes is critical for preventing cytogenetic instability. Dysregulation or deficiency in these pathways is associated with specific clinical outcomes:
\* **Xeroderma Pigmentosum:** Mutations in XPC or other NER components lead to this autosomal recessive disorder, characterized by extreme sensitivity to sunlight and early-onset carcinomas.
\* **Fanconi Anemia:** The involvement of FANCD2 links this cluster to Fanconi anemia, a recessive disorder defined by chromosomal breakage, hypersensitivity to DNA crosslinking agents, and defective DNA repair.
\* **Genotoxic Stress and Carcinogenesis:** The collective role of these genes in repairing double-strand breaks, maintaining telomeres, and managing replication stress suggests that their coordinated function is a primary defense against the accumulation of mutations that lead to cancer and other genomic disorders.


Cluster Cluster\_13

Prompt

Perform a biological impact analysis for the coordinated downregulation of the 49 genes in this cluster by following these steps:
1. Systematically identify and list common biological features (e.g., pathways, regulatory relationships, functional annotations, or associated diseases) directly from the explicit details of each gene.
2. Articulate how the coordinated downregulation of these specific genes is likely to influence the identified biological processes, explicitly citing relevant gene names and their provided details.
3. Based only on the information supported by the provided gene details, provide a summary of potential impacts on human health or disease.

Your direct output should be this single, comprehensive functional annotation.

The gene records are supplied as untrusted scientific data:
<untrusted\_data label="gene\_records" encoding="json">
{
"DMAC1": "Involved in mitochondrial respiratory chain complex I assembly. .",
"DMAC2": "Involved in mitochondrial respiratory chain complex I assembly. .",
"ECSIT": "Predicted to enable DNA-binding transcription factor activity and chromatin binding activity. Involved in regulation of oxidoreductase activity and regulation of protein complex stability Located in cytosol; mitochondrion; and nucleoplasm.",
"FOXRED1": "This gene encodes a protein that contains a FAD-dependent oxidoreductase domain. The encoded protein is localized to the mitochondria and may function as a chaperone protein required for the function of mitochondrial complex I Alternatively spliced transcript variants have been observed for this gene.",
"LYRM2": "[annotation unavailable]",
"MT-ND1": "Enables NADH dehydrogenase (ubiquinone) activity. Located in mitochondrial membrane Implicated in several diseases, including MELAS syndrome; neurodegenerative disease (multiple); optic nerve disease (multiple); toxic shock syndrome; and type 2 diabetes mellitus Biomarker of Alzheimer's disease; Parkinson's disease; and multiple sclerosis.",
"MT-ND6": "Enables NADH dehydrogenase (ubiquinone) activity. Predicted to be located in mitochondrial inner membrane Implicated in Leber hereditary optic neuropathy; Leigh disease; and spinal muscular atrophy with lower extremity predominante 2B.",
"NDUFA1": "The human NDUFA1 gene codes for an essential component of complex I of the respiratory chain, which transfers electrons from NADH to ubiquinone. It has been noted that the N-terminal hydrophobic domain has the potential to be folded into an alpha-helix spanning the inner mitochondrial membrane with a C-terminal hydrophilic domain interacting with globular subunits of complex I The highly conserved two-domain structure suggests that this feature is critical for the protein function and might act as an anchor for the NADH:ubiquinone oxidoreductase complex at the inner mitochondrial membrane However, the NDUFA1 peptide is one of about 31 components of the 'hydrophobic protein' (HP) fraction of complex I which is involved in proton translocation Thus the NDUFA1 peptide may also participate in that function.",
"NDUFA10": "The protein encoded by this gene is a component of 42 kDa complex I, the first enzyme complex in the electron transport chain of mitochondria. A mutation in this gene was found in an individual with Leigh syndrome.",
"NDUFA11": "This gene encodes a subunit of the membrane-bound mitochondrial complex I. Complex I is composed of numerous subunits and functions as the NADH-ubiquinol reductase of the mitochondrial electron transport chain Mutations in this gene are associated with severe mitochondrial complex I deficiency.",
"NDUFA12": "This gene encodes a protein which is part of mitochondrial complex 1, part of the oxidative phosphorylation system in mitochondria. Complex 1 transfers electrons to ubiquinone from NADH which establishes a proton gradient for the generation of ATP Mutations in this gene are associated with Leigh syndrome due to mitochondrial complex 1 deficiency Pseudogenes of this gene are located on chromosomes 5 and 13.",
"NDUFA2": "The encoded protein is a subunit of the hydrophobic protein fraction of the NADH:ubiquinone oxidoreductase (complex 1), the first enzyme complex in the electron transport chain located in the inner mitochondrial membrane, and may be involved in regulating complex I activity or its assembly via assistance in redox processes. Mutations in this gene are associated with Leigh syndrome, an early-onset progressive neurodegenerative disorder.",
"NDUFA3": "Involved in mitochondrial respiratory chain complex I assembly. .",
"NDUFA5": "This nuclear gene encodes a conserved protein that comprises the B13 subunit of complex I of the mitochondrial respiratory chain. The encoded protein localizes to the inner mitochondrial membrane, where it is thought to aid in the transfer of electrons from NADH to ubiquinone There are numerous pseudogenes of this gene on chromosomes 1, 3, 6, 8, 9, 11, 12, and 16.",
"NDUFA6": "This gene encodes a member of the LYR family of proteins that contain a highly conserved tripeptide (LYR) motif near the N-terminus. The encoded protein is an accessory subunit of NADH: ubiquinone oxidorerductase (Complex I), which is the largest enzyme of the mitochondrial membrane respiratory chain Complex I functions in electron transfer from NADH to the respiratory chain.",
"NDUFA8": "The protein encoded by this gene belongs to the complex I 19 kDa subunit family. Alternative splicing of this gene results in multiple transcript variants encoding different isoforms.",
"NDUFA9": "The encoded protein is a subunit of the hydrophobic protein fraction of the NADH:ubiquinone oxidoreductase (complex I), the first enzyme complex in the electron transport chain located in the inner mitochondrial membrane. A pseudogene has been identified on chromosome 12.",
"NDUFAB1": "Predicted to enable acyl binding activity; acyl carrier activity; and fatty acid binding activity. Involved in mitochondrial respiratory chain complex I assembly and protein lipoylation Colocalizes with mitochondrial large ribosomal subunit.",
"NDUFAF1": "This gene encodes a complex I assembly factor protein. The encoded protein is required for assembly of complex I, and mutations in this gene are a cause of mitochondrial complex I deficiency Alternatively spliced transcript variants have been observed for this gene, and a pseudogene of this gene is located on the long arm of chromosome 19.",
"NDUFAF3": "This gene encodes a mitochondrial complex I assembly protein that interacts with complex I subunits. Mutations in this gene cause mitochondrial complex I deficiency, a fatal neonatal disorder of the oxidative phosphorylation system Alternatively spliced transcript variants encoding different isoforms have been identified.",
"NDUFAF4": "NADH:ubiquinone oxidoreductase (complex I) catalyzes the transfer of electrons from NADH to ubiquinone (coenzyme Q) in the first step of the mitochondrial respiratory chain, resulting in the translocation of protons across the inner mitochondrial membrane. This gene encodes a complex I assembly factor.",
"NDUFAF5": "The NADH-ubiquinone oxidoreductase complex (complex I) of the mitochondrial respiratory chain catalyzes the transfer of electrons from NADH to ubiquinone, and consists of at least 43 subunits. The complex is located in the inner mitochondrial membrane This gene encodes a mitochondrial protein that is associated with the matrix face of the mitochondrial inner membrane and is required for complex I assembly A mutation in this gene results in mitochondrial complex I deficiency Multiple transcript variants encoding different isoforms have been found for this gene.",
"NDUFAF7": "This gene encodes an assembly factor protein which helps in the assembly and stabilization of Complex I, a large multi-subunit enzyme in the mitochondrial respiratory chain. Complex I is involved in several physiological activities in the cell, including metabolite transport and ATP synthesis The encoded protein is a methyltransferase which methylates Arg85 of a subunit of Complex I in the early stages of its assembly A pseudogene related to this gene is located on chromosome 8.",
"NDUFAF8": "Involved in mitochondrial respiratory chain complex I assembly. Implicated in nuclear type mitochondrial complex I deficiency 34.",
"NDUFB1": "Involved in mitochondrial respiratory chain complex I assembly. Located in mitochondrion and nuclear speck.",
"NDUFB10": "Involved in mitochondrial respiratory chain complex I assembly. Implicated in nuclear type mitochondrial complex I deficiency 35.",
"NDUFB11": "The protein encoded by this gene is a subunit of the multisubunit NADH:ubiquinone oxidoreductase (complex I). Mammalian complex I is located at the mitochondrial inner membrane Mutations in the human gene are associated with linear skin defects with multiple congenital anomalies 3 and mitochondrial complex I deficiency.",
"NDUFB2": "The protein encoded by this gene is a subunit of the multisubunit NADH:ubiquinone oxidoreductase (complex I). It plays a important role in transfering electrons from NADH to the respiratory chain Hydropathy analysis revealed that this subunit and 4 other subunits have an overall hydrophilic pattern, even though they are found within the hydrophobic protein (HP) fraction of complex I.",
"NDUFB3": "This gene encodes an accessory subunit of the mitochondrial membrane respiratory chain NADH dehydrogenase (Complex I) which is the first enzyme in the electron transport chain of mitochondria. This protein localizes to the inner membrane of the mitochondrion as a single-pass membrane protein Mutations in this gene contribute to mitochondrial complex 1 deficiency Alternative splicing results in multiple transcript variants encoding the same protein Humans have multiple pseudogenes of this gene.",
"NDUFB4": "This gene encodes a non-catalytic subunit of the multisubunit NADH:ubiquinone oxidoreductase, the first enzyme complex in the mitochondrial electron transport chain (complex I). Mammalian complex I is composed of 45 different subunits and transfers electrons from NADH to ubiquinone.",
"NDUFB5": "The protein encoded by this gene is a subunit of the multisubunit NADH:ubiquinone oxidoreductase (complex I). .",
"NDUFB6": "The protein encoded by this gene is a subunit of the multisubunit NADH:ubiquinone oxidoreductase (complex I). and three transcript variants encoding distinct isoforms have been identified.",
"NDUFB7": "The protein encoded by this gene is a subunit of the multisubunit NADH:ubiquinone oxidoreductase (complex I). It is located at the mitochondrial inner membrane.",
"NDUFB8": "Involved in mitochondrial respiratory chain complex I assembly. Located in endoplasmic reticulum and mitochondrion Implicated in nuclear type mitochondrial complex I deficiency 32.",
"NDUFB9": "The protein encoded by this gene is a subunit of the mitochondrial oxidative phosphorylation complex I (nicotinamide adenine dinucleotide: ubiquinone oxidoreductase). Complex I is localized to the inner mitochondrial membrane and functions to dehydrogenate nicotinamide adenine dinucleotide and to shuttle electrons to coenzyme Q Complex I deficiency is the most common defect found in oxidative phosphorylation disorders and results in a range of conditions, including lethal neonatal disease, hypertrophic cardiomyopathy, liver disease, and adult-onset neurodegenerative disorders Pseudogenes of this gene are found on chromosomes five, seven and eight.",
"NDUFC1": "The encoded protein is a subunit of the NADH:ubiquinone oxidoreductase (complex I), the first enzyme complex in the electron transport chain located in the inner mitochondrial membrane. .",
"NDUFS1": "The protein encoded by this gene belongs to the complex I 75 kDa subunit family. This protein is the largest subunit of complex I and it is a component of the iron-sulfur (IP) fragment of the enzyme It may form part of the active site crevice where NADH is oxidized.",
"NDUFS2": "The protein encoded by this gene is a core subunit of the mitochondrial membrane respiratory chain NADH dehydrogenase (complex I). Mammalian mitochondrial complex I is composed of at least 43 different subunits, 7 of which are encoded by the mitochondrial genome, and the rest are the products of nuclear genes The iron-sulfur protein fraction of complex I is made up of 7 subunits, including this gene product Complex I catalyzes the NADH oxidation with concomitant ubiquinone reduction and proton ejection out of the mitochondria.",
"NDUFS3": "This gene encodes one of the iron-sulfur protein (IP) components of mitochondrial NADH:ubiquinone oxidoreductase (complex I). Mutations in this gene are associated with Leigh syndrome resulting from mitochondrial complex I deficiency.",
"NDUFS4": "This gene encodes an nuclear-encoded accessory subunit of the mitochondrial membrane respiratory chain NADH dehydrogenase (complex I, or NADH:ubiquinone oxidoreductase). Complex I removes electrons from NADH and passes them to the electron acceptor ubiquinone Mutations in this gene can cause mitochondrial complex I deficiencies such as Leigh syndrome.",
"NDUFS5": "This gene is a member of the NADH dehydrogenase (ubiquinone) iron-sulfur protein family. Alternative splicing results in multiple transcript variants and pseudogenes have been identified on chromosomes 1, 4 and 17.",
"NDUFS7": "This gene encodes a protein that is a subunit of one of the complexes that forms the mitochondrial respiratory chain. This protein is one of over 40 subunits found in complex I, the nicotinamide adenine dinucleotide (NADH):ubiquinone oxidoreductase This complex functions in the transfer of electrons from NADH to the respiratory chain, and ubiquinone is believed to be the immediate electron acceptor for the enzyme Mutations in this gene cause Leigh syndrome due to mitochondrial complex I deficiency, a severe neurological disorder that results in bilaterally symmetrical necrotic lesions in subcortical brain regions.",
"NDUFS8": "This gene encodes a subunit of mitochondrial NADH:ubiquinone oxidoreductase, or Complex I, a multimeric enzyme of the respiratory chain responsible for NADH oxidation, ubiquinone reduction, and the ejection of protons from mitochondria. The encoded protein is involved in the binding of two of the six to eight iron-sulfur clusters of Complex I and, as such, is required in the electron transfer process Mutations in this gene have been associated with Leigh syndrome.",
"NUBPL": "This gene encodes a member of the Mrp/NBP35 ATP-binding proteins family. The encoded protein is required for the assembly of the respiratory chain NADH dehydrogenase (complex I), an oligomeric enzymatic complex located in the inner mitochondrial membrane Mutations in this gene cause mitochondrial complex I deficiency.",
"OXA1L": "This gene encodes an evolutionarily conserved protein that is localized to the inner mitochondrial membrane. The encoded protein is essential for the translocation of the N-terminal tail of subunit 2 of cytochrome c oxidase, and is involved in the assembly of the cytochrome c oxidase and ATPase complexes of the mitochondrial respiratory chain.",
"TAFAZZIN": "This gene encodes a protein that is expressed at high levels in cardiac and skeletal muscle. Mutations in this gene have been associated with a number of clinical disorders including Barth syndrome, dilated cardiomyopathy (DCM), hypertrophic DCM, endocardial fibroelastosis, and left ventricular noncompaction (LVNC) Multiple transcript variants encoding different isoforms have been described A long form and a short form of each of these isoforms is produced; the short form lacks a hydrophobic leader sequence and may exist as a cytoplasmic protein rather than being membrane-bound Other alternatively spliced transcripts have been described but the full-length nature of all these transcripts is not known.",
"TIMM21": "Involved in mitochondrial cytochrome c oxidase assembly; mitochondrial respiratory chain complex I assembly; and protein import into mitochondrial matrix. Part of TIM23 mitochondrial import inner membrane translocase complex.",
"TMEM126A": "The protein encoded by this gene is a mitochondrial membrane protein of unknown function. Defects in this gene are a cause of optic atrophy type 7 (OPA7).",
"TMEM126B": "This gene encodes a mitochondrial transmembrane protein which is a component of the mitochondrial complex I assembly complex. The encoded protein serves as an assembly factor that is required for formation of the membrane arm of the complex It interacts with NADH dehydrogenase 1 alpha subcomplex assembly factor 13 Naturally occurring mutations in this gene are associated with isolated complex I deficiency A pseudogene of this gene has been defined on chromosome 9."
}
</untrusted\_data>

Scientific report style: do not refer to the user or what the user wants. Write as a stand-alone scientific report that follows the analysis and data above.


Response

**Biological Impact Analysis of Coordinated Gene Cluster Downregulation**

**Common Biological Features and Functional Annotations**

The identified gene cluster is predominantly characterized by its involvement in mitochondrial bioenergetics, specifically the assembly and structural integrity of the mitochondrial respiratory chain. The following functional categories are explicitly detailed:

- **Mitochondrial Complex I (NADH:ubiquinone oxidoreductase) Assembly:** A significant majority of the genes are dedicated to the assembly of Complex I. This includes specific assembly factors such as NDUFAF1, NDUFAF3, NDUFAF4, NDUFAF5, NDUFAF7, NDUFAF8, NDUFB1, NDUFB8, NDUFB10, NUBPL, and TMEM126B.
- **Complex I Structural Subunits:** The cluster contains numerous subunits of Complex I, including those involved in the hydrophobic protein fraction (NDUFA2, NDUFA9, NDUFA1, NDUFA5, NDUFA6, NDUFA10, NDUFA11, NDUFA12), the iron-sulfur (IP) protein fraction (NDUFS2, NDUFS3, NDUFS5, NDUFS8), and accessory or non-catalytic subunits (NDUFB2, NDUFB3, NDUFB4, NDUFB5, NDUFB6, NDUFB7, NDUFB9, NDUFC1, NDUFS1, NDUFS4, NDUFS7).
- **Electron Transport and Oxidative Phosphorylation:** Genes such as MT-ND1, MT-ND6, NDUFA1, NDUFA5, NDUFB2, and NDUFS2 are explicitly linked to the transfer of electrons from NADH to ubiquinone and the subsequent translocation of protons to establish a gradient for ATP synthesis.
- **Mitochondrial Protein Import and Translocation:** TIMM21 is identified as part of the TIM23 mitochondrial import inner membrane translocase complex, while OXA1L is essential for the translocation of the N-terminal tail of subunit 2 of cytochrome c oxidase.
- **Oxidoreductase and Chaperone Activity:** FOXRED1 contains a FAD-dependent oxidoreductase domain and may function as a chaperone for mitochondrial complex I. ECSIT is involved in the regulation of oxidoreductase activity and protein complex stability.
- **Lipoylation and Acyl Binding:** NDUFAB1 is involved in protein lipoylation and acyl binding activity.

**Impact of Coordinated Downregulation**

Coordinated downregulation of this cluster is expected to result in severe impairment of mitochondrial oxidative phosphorylation. The primary mechanism of impact involves the failure of mitochondrial respiratory chain complex I assembly and stabilization. Specifically:

- **Complex I Deficiency:** The simultaneous reduction of assembly factors (e.g., NDUFAF1, NDUFAF3, NDUFAF5, NDUFAF7, NDUFB1, NDUFB8, NDUFB10, NUBPL, TMEM126B) and structural subunits (e.g., NDUFA1-12, NDUFB1-9, NDUFC1, NDUFS1-8) will likely lead to a profound deficiency in NADH:ubiquinone oxidoreductase activity. This will disrupt the primary entry point for electrons into the respiratory chain, hindering the generation of the proton gradient required for ATP synthesis.
- **Impaired Electron Transfer:** Downregulation of genes facilitating electron transfer from NADH to ubiquinone (e.g., MT-ND1, MT-ND6, NDUFA1, NDUFB2, NDUFS2) will directly decrease the cell's capacity for aerobic respiration.
- **Disruption of Mitochondrial Proteostasis:** Reduced expression of TIMM21 and OXA1L will likely impair the import of proteins into the mitochondrial matrix and the proper assembly of other respiratory complexes, such as cytochrome c oxidase and ATPase complexes.
- **Loss of Regulatory and Chaperone Support:** Downregulation of FOXRED1 and ECSIT will remove critical chaperone support and regulatory mechanisms for oxidoreductase activity and protein complex stability, potentially exacerbating the accumulation of misfolded proteins or dysfunctional complexes.

**Potential Impacts on Human Health and Disease**

Based on the provided gene details, the coordinated downregulation of this cluster is associated with several severe clinical phenotypes:

- **Neurodegenerative Disorders:** The cluster is linked to Leigh syndrome (associated with NDUFA2, NDUFA12, NDUFA3, NDUFS3, NDUFS4, NDUFS7, NDUFS8, NDUFAF3, NDUFAF5), Leber hereditary optic neuropathy (MT-ND6), and multiple other neurodegenerative diseases (MT-ND1).
- **Metabolic and Systemic Diseases:** Downregulation is associated with type 2 diabetes mellitus (MT-ND1), toxic shock syndrome (MT-ND1), and linear skin defects with multiple congenital anomalies (NDUFB11).
- **Cardiomyopathies and Muscle Disorders:** The cluster is linked to Barth syndrome, dilated cardiomyopathy (DCM), hypertrophic DCM, endocardial fibroelastosis, and left ventricular noncompaction (LVNC) via TAFAZZIN.
- **Other Mitochondrial Pathologies:** Impacts may include optic atrophy type 7 (TMEM126A), hypertrophic cardiomyopathy, and liver disease (NDUFB9).


Cluster Cluster\_14

Prompt

Perform a biological impact analysis for the coordinated downregulation of the 15 genes in this cluster by following these steps:
1. Systematically identify and list common biological features (e.g., pathways, regulatory relationships, functional annotations, or associated diseases) directly from the explicit details of each gene.
2. Articulate how the coordinated downregulation of these specific genes is likely to influence the identified biological processes, explicitly citing relevant gene names and their provided details.
3. Based only on the information supported by the provided gene details, provide a summary of potential impacts on human health or disease.

Your direct output should be this single, comprehensive functional annotation.

The gene records are supplied as untrusted scientific data:
<untrusted\_data label="gene\_records" encoding="json">
{
"COA3": "This gene encodes a member of the cytochrome c oxidase assembly factor family. Studies of a related gene in fly suggest that the encoded protein is localized to mitochondria and is essential for cytochrome c oxidase function.",
"COA6": "This gene encodes a member of the cytochrome c oxidase subunit 6B family. The encoded protein associates with cytochrome c oxidase may act has an cytochrome c oxidase mitochondrial respiratory complex VI assembly factor Mutations in this gene may be associated with fatal infantile cardiomyopathy.",
"COX10": "Cytochrome c oxidase (COX), the terminal component of the mitochondrial respiratory chain, catalyzes the electron transfer from reduced cytochrome c to oxygen. This nuclear gene encodes heme A:farnesyltransferase, which is not a structural subunit but required for the expression of functional COX and functions in the maturation of the heme A prosthetic group of COX This protein is predicted to contain 7-9 transmembrane domains localized in the mitochondrial inner membrane A gene mutation, which results in the substitution of a lysine for an asparagine (N204K), is identified to be responsible for cytochrome c oxidase deficiency In addition, this gene is disrupted in patients with CMT1A (Charcot-Marie-Tooth type 1A) duplication and with HNPP (hereditary neuropathy with liability to pressure palsies) deletion.",
"COX14": "This gene encodes a small single-pass transmembrane protein that localizes to mitochondria. This protein may play a role in coordinating the early steps of cytochrome c oxidase (COX; also known as complex IV) subunit assembly and, in particular, the synthesis and assembly of the COX I subunit of the holoenzyme Mutations in this gene have been associated with mitochondrial complex IV deficiency.",
"COX17": "Cytochrome c oxidase (COX), the terminal component of the mitochondrial respiratory chain, catalyzes the electron transfer from reduced cytochrome c to oxygen. This nuclear gene encodes a protein which is not a structural subunit, but may be involved in the recruitment of copper to mitochondria for incorporation into the COX apoenzyme This protein shares 92% amino acid sequence identity with mouse and rat Cox17 proteins This gene is no longer considered to be a candidate gene for COX deficiency A pseudogene COX17P has been found on chromosome 13.",
"COX20": "This gene encodes a protein that plays a role in the assembly of cytochrome C oxidase, an important component of the respiratory pathway. It contains two transmembrane helices and localizes to the mitochondrial membrane Mutations in this gene can cause mitochondrial complex IV deficiency, which results in ataxia and muscle hypotonia There are multiple pseudogenes for this gene.",
"FASTKD3": "This gene encodes a member of a small family of Fas-activated serine/threonine kinase domain (FASTKD) containing proteins that share an amino terminal mitochondrial targeting domain and multiple carboxy terminal FAST domains as well as a putative RNA-binding RAP domain. The members of this family are ubiquitously expressed and are generally most abundant in mitochondria-enriched tissues such as heart, skeletal muscle and brown-adipose tissue Some members of this protein family may play a role in apoptosis The protein encoded by this gene interacts with components of the mitochondrial respiratory and translation networks A pseudogene of this gene is also present on chromosome 5.",
"MT-CO3": "Predicted to enable electron transfer activity and oxidoreduction-driven active transmembrane transporter activity. Involved in respiratory chain complex IV assembly Part of respiratory chain complex IV Implicated in MELAS syndrome.",
"PET100": "Mitochondrial complex IV, or cytochrome c oxidase, is a large transmembrane protein complex that is part of the respiratory electron transport chain of mitochondria. The small protein encoded by this gene plays a role in the biogenesis of mitochondrial complex IV This protein localizes to the inner mitochondrial membrane and is exposed to the intermembrane space Mutations in this gene are associated with mitochondrial complex IV deficiency This gene has a pseudogene on chromosome 3.",
"SMIM20": "Involved in mitochondrial cytochrome c oxidase assembly. .",
"TACO1": "This gene encodes a mitochondrial protein that function as a translational activator of mitochondrially-encoded cytochrome c oxidase 1. Mutations in this gene are associated with Leigh syndrome.",
"TIMM21": "Involved in mitochondrial cytochrome c oxidase assembly; mitochondrial respiratory chain complex I assembly; and protein import into mitochondrial matrix. Part of TIM23 mitochondrial import inner membrane translocase complex.",
"TMEM223": "Predicted to be involved in nervous system development. .",
"UQCC5": "Predicted to be integral component of membrane. .",
"UQCC6": "Involved in mitochondrial respiratory chain complex III assembly. ."
}
</untrusted\_data>

Scientific report style: do not refer to the user or what the user wants. Write as a stand-alone scientific report that follows the analysis and data above.


Response

**Biological Impact Analysis of Coordinated Gene Cluster Downregulation**

**Common Biological Features and Functional Annotations**
The identified gene cluster is predominantly characterized by roles in mitochondrial biogenesis, specifically the assembly and maturation of the respiratory electron transport chain. The following functional themes are identified:

- **Cytochrome c Oxidase (Complex IV) Assembly and Function:** Multiple genes are explicitly linked to the assembly of cytochrome c oxidase (COX), the terminal component of the mitochondrial respiratory chain. This includes assembly factors (COA3, COA6, COX14, COX20, SMIM20, PET100), maturation of the heme A prosthetic group (COX10), and translational activation of the COX1 subunit (TACO1).
- **Mitochondrial Respiratory Chain Components:** The cluster includes components of Complex IV (MT-CO3, PET100), Complex III (UQCC6), and Complex I (TIMM21).
- **Mitochondrial Protein Import and Translation:** Processes include protein import into the mitochondrial matrix via the TIM23 complex (TIMM21) and interactions with mitochondrial translation networks (FASTKD3).
- **Metal Ion Recruitment and Electron Transfer:** Specific roles include the recruitment of copper to mitochondria for COX apoenzyme incorporation (COX17) and predicted electron transfer activity (MT-CO3).
- **Nervous System Development:** Specific involvement in nervous system development is noted for TMEM223.

**Impact of Coordinated Downregulation**
Coordinated downregulation of this cluster is expected to severely impair mitochondrial respiratory capacity through the following mechanisms:

- **Impaired Complex IV Biogenesis:** Downregulation of COA3, COA6, COX14, COX20, SMIM20, and PET100 will likely disrupt the assembly of the cytochrome c oxidase holoenzyme. Specifically, the loss of COX14 may hinder the synthesis and assembly of the COX I subunit, while the loss of COA6 may impact the assembly of the mitochondrial respiratory complex VI.
- **Defective Heme A Maturation and Copper Incorporation:** Reduced expression of COX10 will impair the maturation of the heme A prosthetic group required for functional COX. Concurrently, downregulation of COX17 may impede the recruitment of copper necessary for COX apoenzyme incorporation.
- **Disruption of Mitochondrial Translation and Protein Import:** Downregulation of TACO1 will reduce the translational activation of mitochondrially-encoded cytochrome c oxidase 1. Furthermore, the reduction of TIMM21 will compromise protein import into the mitochondrial matrix and the assembly of mitochondrial respiratory chain complex I.
- **Reduced Electron Transport Efficiency:** Downregulation of MT-CO3 and UQCC6 will directly affect electron transfer activity and the assembly of respiratory chain complexes IV and III, respectively.
- **Altered Mitochondrial Homeostasis:** Reduced FASTKD3 levels may impact interactions with mitochondrial respiratory and translation networks, potentially affecting apoptosis.

**Potential Impacts on Human Health and Disease**
The coordinated downregulation of these genes is associated with several severe mitochondrial pathologies:

- **Mitochondrial Complex IV Deficiency:** This is a primary consequence of mutations or downregulation in COA6, COX10, COX14, COX20, and PET100. Clinical manifestations associated with these specific genes include fatal infantile cardiomyopathy, ataxia, and muscle hypotonia.
- **Mitochondrial Respiratory Chain Disorders:** Downregulation of MT-CO3 is implicated in MELAS syndrome. Mutations in TACO1 are associated with Leigh syndrome.
- **Neuropathies:** Disruption of COX10 is linked to Charcot-Marie-Tooth type 1A (CMT1A) and hereditary neuropathy with liability to pressure palsies (HNPP).
- **Developmental and Systemic Effects:** Downregulation of TMEM223 may impact nervous system development. The collective failure of these mitochondrial pathways suggests a high risk for systemic metabolic failure, particularly in high-energy tissues such as heart and skeletal muscle.


Cluster Cluster\_15

Prompt

Perform a biological impact analysis for the coordinated upregulation of the 6 genes in this cluster by following these steps:
1. Systematically identify and list common biological features (e.g., pathways, regulatory relationships, functional annotations, or associated diseases) directly from the explicit details of each gene.
2. Articulate how the coordinated upregulation of these specific genes is likely to influence the identified biological processes, explicitly citing relevant gene names and their provided details.
3. Based only on the information supported by the provided gene details, provide a summary of potential impacts on human health or disease.

Your direct output should be this single, comprehensive functional annotation.

The gene records are supplied as untrusted scientific data:
<untrusted\_data label="gene\_records" encoding="json">
{
"CYP1A1": "This gene, CYP1A1, encodes a member of the cytochrome P450 superfamily of enzymes. This protein localizes to the endoplasmic reticulum and its expression is induced by some polycyclic aromatic hydrocarbons (PAHs), some of which are found in cigarette smoke The enzyme's endogenous substrate is unknown; however, it is able to metabolize some PAHs to carcinogenic intermediates The gene has been associated with lung cancer risk A related family member, CYP1A2, is located approximately 25 kb away from CYP1A1 on chromosome 15 Alternative splicing results in multiple transcript variants encoding distinct isoforms.",
"CYP1B1": "This gene encodes a member of the cytochrome P450 superfamily of enzymes. The enzyme encoded by this gene localizes to the endoplasmic reticulum and metabolizes procarcinogens such as polycyclic aromatic hydrocarbons and 17beta-estradiol Mutations in this gene have been associated with primary congenital glaucoma; therefore it is thought that the enzyme also metabolizes a signaling molecule involved in eye development, possibly a steroid.",
"CYP2C18": "This gene encodes a member of the cytochrome P450 superfamily of enzymes. This protein localizes to the endoplasmic reticulum but its specific substrate has not yet been determined The gene is located within a cluster of cytochrome P450 genes on chromosome 10q24 An additional gene, CYP2C17, was once thought to exist; however, CYP2C17 is now considered an artefact based on a chimera of CYP2C18 and CYP2C19 Alternatively spliced transcript variants encoding different isoforms have been found for this gene.",
"CYP2E1": "This gene encodes a member of the cytochrome P450 superfamily of enzymes. This protein localizes to the endoplasmic reticulum and is induced by ethanol, the diabetic state, and starvation The enzyme metabolizes both endogenous substrates, such as ethanol, acetone, and acetal, as well as exogenous substrates including benzene, carbon tetrachloride, ethylene glycol, and nitrosamines which are premutagens found in cigarette smoke Due to its many substrates, this enzyme may be involved in such varied processes as gluconeogenesis, hepatic cirrhosis, diabetes, and cancer.",
"CYP4A11": "This gene encodes a member of the cytochrome P450 superfamily of enzymes. This protein localizes to the endoplasmic reticulum and hydroxylates medium-chain fatty acids such as laurate and myristate Multiple transcript variants have been found for this gene.",
"CYP4F12": "This gene encodes a member of the cytochrome P450 superfamily of enzymes. This protein likely localizes to the endoplasmic reticulum When expressed in yeast the enzyme is capable of oxdizing arachidonic acid It can also catalyze the epoxidation of 22:6n-3 and 22:5n-3 polyunsaturated long-chain fatty acids This gene is part of a cluster of cytochrome P450 genes on chromosome 19 Alternative splicing results in multiple transcript variants."
}
</untrusted\_data>

Scientific report style: do not refer to the user or what the user wants. Write as a stand-alone scientific report that follows the analysis and data above.


Response

**Biological Impact Analysis of Coordinated CYP Gene Cluster Upregulation**

**Common Biological Features and Functional Annotations**
The identified genes (CYP1A1, CYP1B1, CYP2C18, CYP2E1, CYP4A11, and CYP4F12) share several defining biological characteristics:
\* **Protein Superfamily:** All six genes encode members of the cytochrome P450 superfamily of enzymes.
\* **Subcellular Localization:** The proteins encoded by CYP1A1, CYP1B1, CYP2C18, CYP2E1, and CYP4A11 are explicitly localized to the endoplasmic reticulum. CYP4F12 is predicted to localize to the endoplasmic reticulum.
\* **Metabolic Activity:** The cluster is involved in the metabolism of diverse substrates, including polycyclic aromatic hydrocarbons (PAHs), endogenous steroids, fatty acids, and xenobiotics.
\* **Transcriptional Regulation:** Several genes (CYP1A1, CYP2C18, CYP4A11, and CYP4F12) exhibit alternative splicing resulting in multiple transcript variants. CYP1A1 and CYP2E1 are subject to specific induction by environmental or physiological factors.

**Impact of Coordinated Upregulation on Biological Processes**
Coordinated upregulation of this cluster significantly enhances the metabolic capacity of the endoplasmic reticulum regarding xenobiotic processing and lipid metabolism:
\* **Xenobiotic Metabolism and Carcinogenesis:** Upregulation of CYP1A1 and CYP1B1 facilitates the metabolism of polycyclic aromatic hydrocarbons (PAHs). Specifically, CYP1A1 metabolizes PAHs into carcinogenic intermediates, while CYP1B1 metabolizes procarcinogens such as PAHs and 17beta-estradiol. CYP2E1 further contributes to this by metabolizing benzene, carbon tetrachloride, ethylene glycol, and nitrosamines (premutagens found in cigarette smoke).
\* **Lipid and Fatty Acid Metabolism:** The cluster coordinates the processing of various lipids. CYP4A11 hydroxylates medium-chain fatty acids (laurate and myristate). CYP4F12 catalyzes the oxidation of arachidonic acid and the epoxidation of 22:6n-3 and 22:5n-3 polyunsaturated long-chain fatty acids.
\* **Endogenous Signaling and Homeostasis:** CYP1B1 is involved in metabolizing signaling molecules involved in eye development, potentially steroids. CYP2E1 is involved in metabolic processes including gluconeogenesis and the metabolism of ethanol, acetone, and acetal.

**Potential Impacts on Human Health and Disease**
The coordinated upregulation of these genes presents several implications for human pathology:
\* **Carcinogenesis:** The combined activity of CYP1A1 (metabolism of PAHs to carcinogenic intermediates), CYP1B1 (metabolism of procarcinogens), and CYP2E1 (metabolism of nitrosamines and benzene) increases the risk of cancer, specifically associated with lung cancer risk for CYP1A1.
\* **Metabolic Disorders:** Upregulation of CYP2E1 is associated with hepatic cirrhosis, diabetes, and the diabetic state.
\* **Developmental and Ocular Pathology:** Mutations in CYP1B1 are associated with primary congenital glaucoma, suggesting that its metabolic activity is critical for normal eye development.


Cluster Cluster\_16

Prompt

Perform a biological impact analysis for the coordinated downregulation of the 34 genes in this cluster by following these steps:
1. Systematically identify and list common biological features (e.g., pathways, regulatory relationships, functional annotations, or associated diseases) directly from the explicit details of each gene.
2. Articulate how the coordinated downregulation of these specific genes is likely to influence the identified biological processes, explicitly citing relevant gene names and their provided details.
3. Based only on the information supported by the provided gene details, provide a summary of potential impacts on human health or disease.

Your direct output should be this single, comprehensive functional annotation.

The gene records are supplied as untrusted scientific data:
<untrusted\_data label="gene\_records" encoding="json">
{
"AKT1": "This gene encodes one of the three members of the human AKT serine-threonine protein kinase family which are often referred to as protein kinase B alpha, beta, and gamma. These highly similar AKT proteins all have an N-terminal pleckstrin homology domain, a serine/threonine-specific kinase domain and a C-terminal regulatory domain These proteins are phosphorylated by phosphoinositide 3-kinase (PI3K) AKT/PI3K forms a key component of many signalling pathways that involve the binding of membrane-bound ligands such as receptor tyrosine kinases, G-protein coupled receptors, and integrin-linked kinase These AKT proteins therefore regulate a wide variety of cellular functions including cell proliferation, survival, metabolism, and angiogenesis in both normal and malignant cells AKT proteins are recruited to the cell membrane by phosphatidylinositol 3,4,5-trisphosphate (PIP3) after phosphorylation of phosphatidylinositol 4,5-bisphosphate (PIP2) by PI3K Subsequent phosphorylation of both threonine residue 308 and serine residue 473 is required for full activation of the AKT1 protein encoded by this gene Phosphorylation of additional residues also occurs, for example, in response to insulin growth factor-1 and epidermal growth factor Protein phosphatases act as negative regulators of AKT proteins by dephosphorylating AKT or PIP3 The PI3K/AKT signalling pathway is crucial for tumor cell survival Survival factors can suppress apoptosis in a transcription-independent manner by activating AKT1 which then phosphorylates and inactivates components of the apoptotic machinery AKT proteins also participate in the mammalian target of rapamycin (mTOR) signalling pathway which controls the assembly of the eukaryotic translation initiation factor 4F (eIF4E) complex and this pathway, in addition to responding to extracellular signals from growth factors and cytokines, is disregulated in many cancers Mutations in this gene are associated with multiple types of cancer and excessive tissue growth including Proteus syndrome and Cowden syndrome 6, and breast, colorectal, and ovarian cancers Multiple alternatively spliced transcript variants have been found for this gene.",
"ANKRD1": "The protein encoded by this gene is localized to the nucleus of endothelial cells and is induced by IL-1 and TNF-alpha stimulation. Studies in rat cardiomyocytes suggest that this gene functions as a transcription factor Interactions between this protein and the sarcomeric proteins myopalladin and titin suggest that it may also be involved in the myofibrillar stretch-sensor system.",
"AURKA": "The protein encoded by this gene is a cell cycle-regulated kinase that appears to be involved in microtubule formation and/or stabilization at the spindle pole during chromosome segregation. The encoded protein is found at the centrosome in interphase cells and at the spindle poles in mitosis This gene may play a role in tumor development and progression A processed pseudogene of this gene has been found on chromosome 1, and an unprocessed pseudogene has been found on chromosome 10 Multiple transcript variants encoding the same protein have been found for this gene.",
"CD74": "The protein encoded by this gene associates with class II major histocompatibility complex (MHC) and is an important chaperone that regulates antigen presentation for immune response. It also serves as cell surface receptor for the cytokine macrophage migration inhibitory factor (MIF) which, when bound to the encoded protein, initiates survival pathways and cell proliferation This protein also interacts with amyloid precursor protein (APP) and suppresses the production of amyloid beta (Abeta) Multiple alternatively spliced transcript variants encoding different isoforms have been identified.",
"COPS3": "The protein encoded by this gene possesses kinase activity that phosphorylates regulators involved in signal transduction. It phosphorylates I kappa-Balpha, p105, and c-Jun It acts as a docking site for complex-mediated phosphorylation The gene is located within the Smith-Magenis syndrome region on chromosome 17 Several transcript variants encoding different isoforms have been found for this gene.",
"DYRK3": "This gene product belongs to the DYRK family of dual-specificity protein kinases that catalyze autophosphorylation on serine/threonine and tyrosine residues. The members of this family share structural similarity, however, differ in their substrate specificity, suggesting their involvement in different cellular functions The encoded protein has been shown to autophosphorylate on tyrosine residue and catalyze phosphorylation of histones H3 and H2B in vitro.",
"EEF1E1": "This gene encodes a multifunctional protein that localizes to both the cytoplasm and nucleus. In the cytoplasm, the encoded protein is an auxiliary component of the macromolecular aminoacyl-tRNA synthase complex However, its mouse homolog has been shown to translocate to the nucleus in response to DNA damage, and it plays a positive role in ATM/ATR-mediated p53 activation Read-through transcription also exists between this gene and the neighboring downstream MUTED (muted homolog) gene An EEF1E1-related pseudogene has been identified on chromosome 2.",
"ELL3": "Predicted to enable cis-regulatory region sequence-specific DNA binding activity. Involved in positive regulation of transcription, DNA-templated and transcription by RNA polymerase II Located in several cellular components, including chromosome; cytosol; and nuclear lumen Part of transcription elongation factor complex.",
"HIC1": "This gene functions as a growth regulatory and tumor repressor gene. Hypermethylation or deletion of the region of this gene have been associated with tumors and the contiguous-gene syndrome, Miller-Dieker syndrome.",
"HIPK4": "This gene encodes a member of the homeodomain interacting protein kinase (HIPK) family of proteins. While other members of this family are found throughout vertebrates, this member is present only in mammals Compared to other members of this family, the encoded protein lacks a nuclear localization signal and a C-terminal autoinhibitory domain The encoded protein exhibits kinase activity and may phosphorylate the tumor suppressor protein p53.",
"MSX1": "This gene encodes a member of the muscle segment homeobox gene family. The encoded protein functions as a transcriptional repressor during embryogenesis through interactions with components of the core transcription complex and other homeoproteins It may also have roles in limb-pattern formation, craniofacial development, particularly odontogenesis, and tumor growth inhibition Mutations in this gene, which was once known as homeobox 7, have been associated with nonsyndromic cleft lip with or without cleft palate 5, Witkop syndrome, Wolf-Hirschom syndrome, and autosomoal dominant hypodontia.",
"PAK1IP1": "Involved in regulation of signal transduction by p53 class mediator and ribosomal large subunit biogenesis. .",
"PMAIP1": "This gene belongs to a pro-apoptotic subfamily within the BCL-2 protein family, referred to as the BCL-2 homology domain 3 (BH3)-only subfamily, which determine whether a cell commits to apoptosis. In response to death-inducing stimuli, BH3-only members inhibit the anti-apoptotic BCL-2 family members, which under steady-state conditions keep the multi-BH domain proteins BAX and BAK, in an inactive state.",
"PTTG1IP": "This gene encodes a single-pass type I integral membrane protein, which binds to pituitary tumor-transforming 1 protein (PTTG1), and facilitates translocation of PTTG1 into the nucleus. Coexpression of this protein and PTTG1 induces transcriptional activation of basic fibroblast growth factor.",
"PYHIN1": "The protein encoded by this gene belongs to the HIN-200 family of interferon-inducible proteins that share a 200-amino acid signature motif at their C-termini. HIN200 proteins are primarily nuclear and are involved in transcriptional regulation of genes important for cell cycle control, differentiation, and apoptosis Downregulation of this gene is associated with breast cancer This protein acts as a tumor suppressor by promoting ubiquitination and subsequent degradation of MDM2, which leads to stabilization of p53/TP53.",
"RPL23": "Ribosomes, the organelles that catalyze protein synthesis, consist of a small 40S subunit and a large 60S subunit. The protein belongs to the L14P family of ribosomal proteins This gene has been referred to as rpL17 because the encoded protein shares amino acid identity with ribosomal protein L17 from Saccharomyces cerevisiae; however, its official symbol is RPL23.",
"RPL26": "Ribosomes, the organelles that catalyze protein synthesis, consist of a small 40S subunit and a large 60S subunit. The protein belongs to the L24P family of ribosomal proteins Mutations in this gene result in Diamond-Blackfan anemia.",
"RPL37": "Ribosomes, the organelles that catalyze protein synthesis, consist of a small 40S subunit and a large 60S subunit. The protein belongs to the L37E family of ribosomal proteins The protein contains a C2C2-type zinc finger-like motif.",
"RPL5": "Ribosomes, the organelles that catalyze protein synthesis, consist of a small 40S subunit and a large 60S subunit. This gene encodes a member of the L18P family of ribosomal proteins and component of the 60S subunit The encoded protein binds 5S rRNA to form a stable complex called the 5S ribonucleoprotein particle (RNP), which is necessary for the transport of nonribosome-associated cytoplasmic 5S rRNA to the nucleolus for assembly into ribosomes The encoded protein may also function to inhibit tumorigenesis through the activation of downstream tumor suppressors and the downregulation of oncoprotein expression Mutations in this gene have been identified in patients with Diamond-Blackfan Anemia (DBA) This gene is co-transcribed with the small nucleolar RNA gene U21, which is located in its fifth intron.",
"RPS7": "Ribosomes, the organelles that catalyze protein synthesis, consist of a small 40S subunit and a large 60S subunit. This gene encodes a ribosomal protein that is a component of the 40S subunit The protein belongs to the S7E family of ribosomal proteins.",
"RRN3": "Enables RNA polymerase I core promoter sequence-specific DNA binding activity. Predicted to be involved in transcription initiation from RNA polymerase I promoter Predicted to act upstream of or within several processes, including DNA-templated transcription, initiation; negative regulation of intrinsic apoptotic signaling pathway by p53 class mediator; and regulation of transcription, DNA-templated.",
"RRS1": "Enables 5S rRNA binding activity. Involved in several processes, including mitotic metaphase plate congression; protein localization to nucleolus; and ribosomal large subunit assembly Located in condensed nuclear chromosome; nucleolus; and nucleoplasm.",
"SETD9": "Predicted to enable lysine N-methyltransferase activity. Predicted to be involved in regulation of signal transduction by p53 class mediator Predicted to be located in nucleoplasm.",
"SGK1": "This gene encodes a serine/threonine protein kinase that plays an important role in cellular stress response. This kinase activates certain potassium, sodium, and chloride channels, suggesting an involvement in the regulation of processes such as cell survival, neuronal excitability, and renal sodium excretion High levels of expression of this gene may contribute to conditions such as hypertension and diabetic nephropathy.",
"SMYD2": "SET domain-containing proteins, such as SMYD2, catalyze lysine methylation (Brown et al. , 2006 ).",
"SNAI2": "This gene encodes a member of the Snail family of C2H2-type zinc finger transcription factors. The encoded protein acts as a transcriptional repressor that binds to E-box motifs and is also likely to repress E-cadherin transcription in breast carcinoma This protein is involved in epithelial-mesenchymal transitions and has antiapoptotic activity Mutations in this gene may be associated with sporatic cases of neural tube defects.",
"SOX4": "This intronless gene encodes a member of the SOX (SRY-related HMG-box) family of transcription factors involved in the regulation of embryonic development and in the determination of the cell fate. The encoded protein may act as a transcriptional regulator after forming a protein complex with other proteins, such as syndecan binding protein (syntenin) The protein may function in the apoptosis pathway leading to cell death as well as to tumorigenesis and may mediate downstream effects of parathyroid hormone (PTH) and PTH-related protein (PTHrP) in bone development The solution structure has been resolved for the HMG-box of a similar mouse protein.",
"SPRED1": "The protein encoded by this gene is a member of the Sprouty family of proteins and is phosphorylated by tyrosine kinase in response to several growth factors. The encoded protein can act as a homodimer or as a heterodimer with SPRED2 to regulate activation of the MAP kinase cascade Defects in this gene are a cause of neurofibromatosis type 1-like syndrome (NFLS).",
"TAF9": "Initiation of transcription by RNA polymerase II requires the activities of more than 70 polypeptides. The protein that coordinates these activities is transcription factor IID (TFIID), which binds to the core promoter to position the polymerase properly, serves as the scaffold for assembly of the remainder of the transcription complex, and acts as a channel for regulatory signals TFIID is composed of the TATA-binding protein (TBP) and a group of evolutionarily conserved proteins known as TBP-associated factors or TAFs TAFs may participate in basal transcription, serve as coactivators, function in promoter recognition or modify general transcription factors (GTFs) to facilitate complex assembly and transcription initiation This gene encodes one of the smaller subunits of TFIID that binds to the basal transcription factor GTF2B as well as to several transcriptional activators such as p53 and VP16 In human, TAF9 and AK6 (GeneID: 102157402) are two distinct genes that share 5' exons A similar but distinct gene (TAF9L) has been found on the X chromosome and a pseudogene has been identified on chromosome 19.",
"TRIAP1": "Enables p53 binding activity. Contributes to phosphatidic acid transfer activity Involved in several processes, including DNA damage response, signal transduction by p53 class mediator; negative regulation of apoptotic process; and positive regulation of phospholipid transport Located in mitochondrial intermembrane space and nucleoplasm Part of protein-containing complex.",
"TRIM24": "The protein encoded by this gene mediates transcriptional control by interaction with the activation function 2 (AF2) region of several nuclear receptors, including the estrogen, retinoic acid, and vitamin D3 receptors. The protein localizes to nuclear bodies and is thought to associate with chromatin and heterochromatin-associated factors The protein is a member of the tripartite motif (TRIM) family The TRIM motif includes three zinc-binding domains - a RING, a B-box type 1 and a B-box type 2 - and a coiled-coil region Two alternatively spliced transcript variants encoding different isoforms have been described for this gene.",
"UBB": "This gene encodes ubiquitin, one of the most conserved proteins known. Ubiquitin has a major role in targeting cellular proteins for degradation by the 26S proteosome It is also involved in the maintenance of chromatin structure, the regulation of gene expression, and the stress response Ubiquitin is synthesized as a precursor protein consisting of either polyubiquitin chains or a single ubiquitin moiety fused to an unrelated protein This gene consists of three direct repeats of the ubiquitin coding sequence with no spacer sequence Consequently, the protein is expressed as a polyubiquitin precursor with a final amino acid after the last repeat An aberrant form of this protein has been detected in patients with Alzheimer's disease and Down syndrome Pseudogenes of this gene are located on chromosomes 1, 2, 13, and 17.",
"URB2": "Predicted to be involved in ribosome biogenesis. Located in aggresome; midbody; and nucleolus.",
"USP15": "This gene encodes a member of the ubiquitin specific protease (USP) family of deubiquitinating enzymes. USP enzymes play critical roles in ubiquitin-dependent processes through polyubiquitin chain disassembly and hydrolysis of ubiquitin-substrate bonds The encoded protein associates with the COP9 signalosome, and also plays a role in transforming growth factor beta signalling through deubiquitination of receptor-activated SMAD transcription factors , and a pseudogene of this gene is located on the long arm of chromosome 2."
}
</untrusted\_data>

Scientific report style: do not refer to the user or what the user wants. Write as a stand-alone scientific report that follows the analysis and data above.


Response

**Biological Impact Analysis of Coordinated Gene Cluster Downregulation**

**Common Biological Features and Functional Annotations**

The identified gene cluster is characterized by several interconnected biological processes:

- **Ribosome Biogenesis and Protein Synthesis:** Multiple genes are dedicated to the assembly and function of the ribosome, including ribosomal proteins for the 40S subunit (RPS7), the 60S subunit (RPL23, RPL26, RPL37, RPL5), and the 5S ribonucleoprotein particle (RPL5). Additional components include genes involved in ribosome biogenesis (URB2), 5S rRNA binding (RRS1), and RNA polymerase I core promoter sequence-specific DNA binding (RRN3).
- **Cell Cycle Regulation and Mitosis:** Several genes govern the cell cycle and chromosome segregation, specifically those involved in microtubule formation and stabilization at the spindle pole (AURKA), and those involved in mitotic metaphase plate congression (RRS1).
- **p53 Signaling and DNA Damage Response:** A significant portion of the cluster interacts with the p53 class mediator. This includes genes involved in p53 binding (TRIAP1), p53-mediated signal transduction (PAK1IP1, SETD9, RRN3), and the stabilization of p53/TP53 via MDM2 degradation (PYHIN1). Furthermore, genes involved in the DNA damage response and ATM/ATR-mediated p53 activation (EEF1E1) are present.
- **Transcription Regulation and Epigenetics:** The cluster contains various transcription factors and regulators, including those involved in RNA polymerase II-mediated transcription (ELL3, TAF9), DNA-templated transcription (ELL3, RRN3), and specific transcription factors like SOX4 (embryonic development), MSX1 (embryogenesis/craniofacial development), and SNAI2 (epithelial-mesenchymal transition). Epigenetic regulators include lysine N-methyltransferases (SETD9) and lysine methyltransferases (SMYD2).
- **Apoptosis and Cell Survival Pathways:** The cluster includes pro-apoptotic BH3-only proteins (PMAIP1), regulators of the PI3K/AKT signaling pathway (AKT1), and proteins involved in the regulation of cell survival and neuronal excitability (SGK1).
- **Ubiquitin-Proteasome System (UPS) and Signaling:** Genes involved in protein degradation and signaling include ubiquitin (UBB), deubiquitinating enzymes (USP15), and kinases that phosphorylate signal transduction regulators (COPS3, DYRK3).
- **Developmental and Tissue-Specific Processes:** Genes are associated with myofibrillar stretch-sensing (ANKRD1), antigen presentation (CD74), and specific developmental roles in limb-pattern formation and odontogenesis (MSX1).

**Impact of Coordinated Downregulation**

Coordinated downregulation of this cluster is expected to result in the following biological consequences:

- **Impairment of Protein Synthesis and Ribosome Assembly:** Downregulation of RPL23, RPL26, RPL37, RPL5, RPS7, URB2, RRS1, and RRN3 will likely lead to a significant reduction in ribosome biogenesis and the capacity for protein synthesis. Specifically, the loss of RPL5 may impair the transport of 5S rRNA to the nucleolus, while RPL26 downregulation is associated with Diamond-Blackfan anemia.
- **Disruption of Cell Cycle Progression and Mitotic Stability:** Reduced expression of AURKA and RRS1 will likely compromise microtubule stabilization at the spindle pole and metaphase plate congression, potentially leading to errors in chromosome segregation.
- **Attenuation of p53-Mediated Stress Responses:** The downregulation of PYHIN1, TRIAP1, SETD9, PAK1IP1, and RRN3 will likely diminish the cell's ability to stabilize p53 and respond to DNA damage. This may impair the negative regulation of apoptotic signaling and the mediation of DNA damage responses.
- **Alteration of Cell Survival and Proliferation Signaling:** Downregulation of AKT1 will reduce the activation of pathways governing cell proliferation, metabolism, and angiogenesis, particularly those involving the mTOR signaling pathway and the inactivation of apoptotic machinery. Conversely, the downregulation of SGK1 may impact cellular stress responses and renal sodium excretion.
- **Suppression of Transcriptional Programs:** Reduced levels of TAF9, ELL3, and SOX4 will likely impair RNA polymerase II-mediated transcription and embryonic development. The downregulation of SNAI2 may affect epithelial-mesenchymal transitions and antiapoptotic activity.
- **Impaired Protein Degradation and Signaling:** Downregulation of UBB and USP15 will likely disrupt the ubiquitin-dependent degradation of cellular proteins and the deubiquitination of receptor-activated SMAD transcription factors.

**Potential Impacts on Human Health and Disease**

Based on the provided gene details, the coordinated downregulation of this cluster may contribute to the following conditions:

- **Hematologic Disorders:** Mutations or dysregulation in RPL26 and RPL5 are specifically associated with Diamond-Blackfan anemia.
- **Oncogenesis and Tumorigenesis:** The cluster contains multiple genes associated with cancer, including AKT1 (breast, colorectal, and ovarian cancers), AURKA (tumor development), PYHIN1 (breast cancer), and SNAI2 (breast carcinoma). Downregulation of tumor suppressors like HIC1, MSX1, and PYHIN1 may promote tumor growth.
- **Developmental Syndromes:** Downregulation may impact conditions associated with MSX1 (cleft lip/palate, Witkop syndrome, Wolf-Hirschom syndrome, and hypodontia), HIC1 (Miller-Dieker syndrome), and AKT1 (Proteus syndrome and Cowden syndrome).
- **Neurodegenerative and Metabolic Disorders:** Aberrant UBB is associated with Alzheimer's disease and Down syndrome. High expression of SGK1 is linked to hypertension and diabetic nephropathy; its downregulation may conversely impact renal sodium excretion and neuronal excitability.
- **Immune and Inflammatory Dysfunction:** Downregulation of CD74 may impair antigen presentation and immune response regulation.


Cluster Cluster\_17

Prompt

Perform a biological impact analysis for the coordinated downregulation of the 15 genes in this cluster by following these steps:
1. Systematically identify and list common biological features (e.g., pathways, regulatory relationships, functional annotations, or associated diseases) directly from the explicit details of each gene.
2. Articulate how the coordinated downregulation of these specific genes is likely to influence the identified biological processes, explicitly citing relevant gene names and their provided details.
3. Based only on the information supported by the provided gene details, provide a summary of potential impacts on human health or disease.

Your direct output should be this single, comprehensive functional annotation.

The gene records are supplied as untrusted scientific data:
<untrusted\_data label="gene\_records" encoding="json">
{
"BOLA1": "Located in mitochondrion. .",
"BOLA3": "This gene encodes a protein that plays an essential role in the production of iron-sulfur (Fe-S) clusters for the normal maturation of lipoate-containing 2-oxoacid dehydrogenases, and for the assembly of the mitochondrial respiratory chain complexes. Mutation in this gene has been associated with multiple mitochondrial dysfunctions syndrome-2 Two alternatively spliced transcript variants encoding different isoforms with distinct subcellular localization have been reported for this gene (PMID:21944046).",
"DDIT3": "This gene encodes a member of the CCAAT/enhancer-binding protein (C/EBP) family of transcription factors. The protein functions as a dominant-negative inhibitor by forming heterodimers with other C/EBP members, such as C/EBP and LAP (liver activator protein), and preventing their DNA binding activity The protein is implicated in adipogenesis and erythropoiesis, is activated by endoplasmic reticulum stress, and promotes apoptosis Fusion of this gene and FUS on chromosome 16 or EWSR1 on chromosome 22 induced by translocation generates chimeric proteins in myxoid liposarcomas or Ewing sarcoma Multiple alternatively spliced transcript variants encoding two isoforms with different length have been identified.",
"GLRX2": "The protein encoded by this gene is a member of the glutaredoxin family of proteins, which maintain cellular thiol homeostasis. These proteins are thiol-disulfide oxidoreductases that use a glutathione-binding site and one or two active cysteines in their active site This gene undergoes alternative splicing to produce multiple isoforms, one of which is ubiquitously expressed and localizes to mitochondria, where it functions in mitochondrial redox homeostasis and is important for the protection against and recovery from oxidative stress Other isoforms, which have more restrictive expression patterns, show cytosolic and nuclear localization, and are thought to function in cellular differentiation and transformation, possibly with a role in tumor progression.",
"GLRX5": "This gene encodes a mitochondrial protein, which is evolutionarily conserved. It is involved in the biogenesis of iron-sulfur clusters, which are required for normal iron homeostasis Mutations in this gene are associated with autosomal recessive pyridoxine-refractory sideroblastic anemia.",
"GPX1": "The protein encoded by this gene belongs to the glutathione peroxidase family, members of which catalyze the reduction of organic hydroperoxides and hydrogen peroxide (H2O2) by glutathione, and thereby protect cells against oxidative damage. Other studies indicate that H2O2 is also essential for growth-factor mediated signal transduction, mitochondrial function, and maintenance of thiol redox-balance; therefore, by limiting H2O2 accumulation, glutathione peroxidases are also involved in modulating these processes Several isozymes of this gene family exist in vertebrates, which vary in cellular location and substrate specificity This isozyme is the most abundant, is ubiquitously expressed and localized in the cytoplasm, and whose preferred substrate is hydrogen peroxide It is also a selenoprotein, containing the rare amino acid selenocysteine (Sec) at its active site This gene contains an in-frame GCG trinucleotide repeat in the coding region, and three alleles with 4, 5 or 6 repeats have been found in the human population The allele with 4 GCG repeats has been significantly associated with breast cancer risk in premenopausal women Pseudogenes of this locus have been identified on chromosomes X and 21.",
"HVCN1": "This gene encodes a voltage-gated protein channel protein expressed more highly in certain cells of the immune system. Phagocytic cells produce superoxide anions which require this channel protein, and in B cells this same process facilitates antibody production This same channel protein, however, can also regulate functions in other cells including spermatozoa Multiple transcript variants encoding different isoforms have been found for this gene.",
"NNT": "This gene encodes an integral protein of the inner mitochondrial membrane. The enzyme couples hydride transfer between NAD(H) and NADP(+) to proton translocation across the inner mitochondrial membrane Under most physiological conditions, the enzyme uses energy from the mitochondrial proton gradient to produce high concentrations of NADPH The resulting NADPH is used for biosynthesis and in free radical detoxification.",
"NOS1": "The protein encoded by this gene belongs to the family of nitric oxide synthases, which synthesize nitric oxide from L-arginine. In the brain and peripheral nervous system, nitric oxide displays many properties of a neurotransmitter, and has been implicated in neurotoxicity associated with stroke and neurodegenerative diseases, neural regulation of smooth muscle, including peristalsis, and penile erection This protein is ubiquitously expressed, with high level of expression in skeletal muscle Multiple transcript variants that differ in the 5' UTR have been described for this gene but the full-length nature of these transcripts is not known Additionally, alternatively spliced transcript variants encoding different isoforms (some testis-specific) have been found for this gene.",
"NOS2": "Nitric oxide is a reactive free radical which acts as a biologic mediator in several processes, including neurotransmission and antimicrobial and antitumoral activities. This gene encodes a nitric oxide synthase which is expressed in liver and is inducible by a combination of lipopolysaccharide and certain cytokines Three related pseudogenes are located within the Smith-Magenis syndrome region on chromosome 17.",
"PRDX2": "This gene encodes a member of the peroxiredoxin family of antioxidant enzymes, which reduce hydrogen peroxide and alkyl hydroperoxides. The encoded protein plays an antioxidant protective role in cells, and it may contribute to the antiviral activity of CD8(+) T-cells The crystal structure of this protein has been resolved to 2 7 angstroms This protein prevents hemolytic anemia from oxidative stress by stabilizing hemoglobin, thus making this gene a therapeutic target for patients with hemolytic anemia This protein may have a proliferative effect and play a role in cancer development or progression.",
"PRDX3": "This gene encodes a mitochondrial protein with antioxidant function. The protein is similar to the C22 subunit of Salmonella typhimurium alkylhydroperoxide reductase, and it can rescue bacterial resistance to alkylhydroperoxide in E coli that lack the C22 subunit The human and mouse genes are highly conserved, and they map to the regions syntenic between mouse and human chromosomes Sequence comparisons with recently cloned mammalian homologs suggest that these genes consist of a family that is responsible for the regulation of cellular proliferation, differentiation and antioxidant functions This family member can protect cells from oxidative stress, and it can promote cell survival in prostate cancer Alternative splicing of this gene results in multiple transcript variants Related pseudogenes have been identified on chromosomes 1, 3, 13 and 22.",
"PRDX5": "This gene encodes a member of the peroxiredoxin family of antioxidant enzymes, which reduce hydrogen peroxide and alkyl hydroperoxides. The encoded protein interacts with peroxisome receptor 1 and plays an antioxidant protective role in different tissues under normal conditions and during inflammatory processes The use of alternate transcription start sites is thought to result in transcript variants that use different in-frame translational start codons to generate isoforms that are targeted to the mitochondrion (isoform L) or peroxisome/cytoplasm (isoform S) Multiple related pseudogenes have been defined for this gene.",
"SELENOS": "This gene encodes a transmembrane protein that is localized in the endoplasmic reticulum (ER). It is involved in the degradation process of misfolded proteins in the ER, and may also have a role in inflammation control This protein is a selenoprotein, containing the rare amino acid selenocysteine (Sec) Two additional phylogenetically conserved stem-loop structures (Stem-loop 1 and Stem-loop 2) in the 3' UTR of this mRNA have been shown to function as modulators of Sec insertion An alternatively spliced transcript variant, lacking the SECIS element and encoding a non-Sec containing shorter isoform, has been described for this gene (PMID:23614019).",
"TXN2": "This nuclear gene encodes a mitochondrial member of the thioredoxin family, a group of small multifunctional redox-active proteins. The encoded protein may play important roles in the regulation of the mitochondrial membrane potential and in protection against oxidant-induced apoptosis."
}
</untrusted\_data>

Scientific report style: do not refer to the user or what the user wants. Write as a stand-alone scientific report that follows the analysis and data above.


Response

**Biological Impact Analysis of Coordinated Gene Cluster Downregulation**

**Common Biological Features and Functional Annotations**

The identified gene cluster is characterized by several interconnected biological themes:

- **Mitochondrial Function and Bioenergetics:** Multiple genes are localized to the mitochondrion (BOLA1, NNT, PRDX3, TXN2) or are involved in mitochondrial biogenesis and respiratory chain assembly (BOLA3, GLRX5).
- **Redox Homeostasis and Antioxidant Defense:** A significant portion of the cluster is dedicated to managing oxidative stress and thiol-disulfide balance. This includes glutathione peroxidase activity (GPX1), peroxiredoxin activity (PRDX2, PRDX3, PRDX5), glutaredoxin activity (GLRX2), and thioredoxin activity (TXN2).
- **Iron-Sulfur (Fe-S) Cluster Biogenesis:** Specific genes are required for the production and maturation of Fe-S clusters (BOLA3, GLRX5).
- **Nitric Oxide (NO) Signaling:** The cluster includes nitric oxide synthases (NOS1, NOS2) involved in neurotransmission, antimicrobial activity, and smooth muscle regulation.
- **Cellular Stress Response and Proteostasis:** Genes are involved in endoplasmic reticulum (ER) stress response (DDIT3), misfolded protein degradation in the ER (SELENOS), and protection against oxidant-induced apoptosis (TXN2).
- **Cellular Differentiation and Signaling:** Functions include adipogenesis and erythropoiesis (DDIT3), cellular differentiation and transformation (GLRX2, PRDX3), and growth-factor mediated signal transduction (GPX1).
- **Immune and Physiological Processes:** Features include phagocytic superoxide anion production and antibody production (HVCN1), and inflammation control (SELENOS).

**Impact of Coordinated Downregulation**

Coordinated downregulation of this cluster is expected to result in severe systemic and cellular dysfunction due to the following mechanisms:

- **Impairment of Mitochondrial Integrity and Energy Metabolism:** Downregulation of BOLA3 and GLRX5 will disrupt the biogenesis of iron-sulfur clusters, which are essential for the maturation of lipoate-containing 2-oxoacid dehydrogenases and the assembly of mitochondrial respiratory chain complexes. This, combined with the loss of NNT (which couples hydride transfer to proton translocation for NADPH production) and BOLA1, will likely compromise mitochondrial bioenergetics and the production of NADPH required for biosynthesis and free radical detoxification.
- **Collapse of Antioxidant Defense Systems:** The simultaneous reduction of GPX1, PRDX2, PRDX3, PRDX5, GLRX2, and TXN2 will severely diminish the cell's ability to reduce hydrogen peroxide and alkyl hydroperoxides. This will lead to an accumulation of reactive oxygen species (ROS), loss of thiol-disulfide homeostasis, and a failure to protect against oxidative stress. Specifically, the loss of TXN2 may lead to a decrease in mitochondrial membrane potential and increased oxidant-induced apoptosis.
- **Disruption of Nitric Oxide Signaling:** Reduced expression of NOS1 and NOS2 will impair the synthesis of nitric oxide from L-arginine, potentially affecting neurotransmission, smooth muscle regulation (e.g., peristalsis), and antimicrobial/antitumoral activities.
- **Compromised Proteostasis and Stress Response:** Downregulation of SELENOS will hinder the degradation of misfolded proteins in the ER, while the reduction of DDIT3 will limit the cell's ability to respond to ER stress via its role as a dominant-negative inhibitor of C/EBP members.
- **Defective Immune and Physiological Signaling:** Reduced HVCN1 levels will impair superoxide anion production in phagocytic cells and antibody production in B cells. Furthermore, the loss of GPX1 may disrupt growth-factor mediated signal transduction due to the loss of regulated H2O2 levels.

**Potential Impacts on Human Health and Disease**

The coordinated downregulation of these genes suggests a high risk for several pathological states:

- **Mitochondrial Diseases:** Dysfunction in Fe-S cluster biogenesis (BOLA3, GLRX5) and mitochondrial respiratory chain assembly is associated with mitochondrial dysfunctions syndrome-2 and autosomal recessive pyridoxine-refractory sideroblastic anemia.
- **Oxidative Stress and Anemia:** Impaired antioxidant capacity and the specific role of PRDX2 in stabilizing hemoglobin suggest a risk for hemolytic anemia.
- **Cancer Progression:** The involvement of GLRX2, PRDX2, and PRDX3 in cellular transformation, tumor progression, and cell survival in prostate cancer suggests that dysregulation may contribute to oncogenesis or tumor progression.
- **Neurodegenerative and Vascular Disorders:** Impaired nitric oxide synthesis (NOS1, NOS2) is linked to neurotoxicity associated with stroke and neurodegenerative diseases, as well as impaired smooth muscle regulation.
- **Hematological and Metabolic Disorders:** Alterations in DDIT3-mediated pathways may impact adipogenesis and erythropoiesis.


Cluster Cluster\_18

Prompt

Perform a biological impact analysis for the coordinated downregulation of the 8 genes in this cluster by following these steps:
1. Systematically identify and list common biological features (e.g., pathways, regulatory relationships, functional annotations, or associated diseases) directly from the explicit details of each gene.
2. Articulate how the coordinated downregulation of these specific genes is likely to influence the identified biological processes, explicitly citing relevant gene names and their provided details.
3. Based only on the information supported by the provided gene details, provide a summary of potential impacts on human health or disease.

Your direct output should be this single, comprehensive functional annotation.

The gene records are supplied as untrusted scientific data:
<untrusted\_data label="gene\_records" encoding="json">
{
"ADA": "This gene encodes an enzyme that catalyzes the hydrolysis of adenosine to inosine in the purine catabolic pathway. Various mutations have been described for this gene and have been linked to human diseases related to impaired immune function such as severe combined immunodeficiency disease (SCID) which is the result of a deficiency in the ADA enzyme In ADA-deficient individuals there is a marked depletion of T, B, and NK lymphocytes, and consequently, a lack of both humoral and cellular immunity Conversely, elevated levels of this enzyme are associated with congenital hemolytic anemia.",
"DCTPP1": "The protein encoded by this gene is dCTP pyrophosphatase, which converts dCTP to dCMP and inorganic pyrophosphate. The encoded protein also displays weak activity against dTTP and dATP, but none against dGTP This protein may be responsible for eliminating excess dCTP after DNA synthesis and may prevent overmethylation of CpG islands Three transcript variants, one protein-coding and the other two non-protein coding, have been found for this gene.",
"NTHL1": "The protein encoded by this gene is a DNA N-glycosylase of the endonuclease III family. Like a similar protein in E coli, the encoded protein has DNA glycosylase activity on DNA substrates containing oxidized pyrimidine residues and has apurinic/apyrimidinic lyase activity.",
"NUDT15": "This gene encodes an enzyme that belongs to the Nudix hydrolase superfamily. Members of this superfamily catalyze the hydrolysis of nucleoside diphosphates, including substrates like 8-oxo-dGTP, which are a result of oxidative damage, and can induce base mispairing during DNA replication, causing transversions The encoded enzyme is a negative regulator of thiopurine activation and toxicity Mutations in this gene result in poor metabolism of thiopurines, and are associated with thiopurine-induced early leukopenia Multiple pseudogenes of this gene have been identified.",
"NUDT16": "Enables several functions, including RNA binding activity; metal ion binding activity; and purine ribonucleoside triphosphate binding activity. Involved in IDP catabolic process; RNA metabolic process; and positive regulation of cell cycle process Located in cytoplasm; nucleolus; and nucleoplasm.",
"PNP": "This gene encodes an enzyme which reversibly catalyzes the phosphorolysis of purine nucleosides. The enzyme is trimeric, containing three identical subunits Mutations which result in nucleoside phosphorylase deficiency result in defective T-cell (cell-mediated) immunity but can also affect B-cell immunity and antibody responses Neurologic disorders may also be apparent in patients with immune defects A known polymorphism at aa position 51 that does not affect enzyme activity has been described A pseudogene has been identified on chromosome 2.",
"TDG": "The protein encoded by this gene belongs to the TDG/mug DNA glycosylase family. Thymine-DNA glycosylase (TDG) removes thymine moieties from G/T mismatches by hydrolyzing the carbon-nitrogen bond between the sugar-phosphate backbone of DNA and the mispaired thymine With lower activity, this enzyme also removes thymine from C/T and T/T mispairings TDG can also remove uracil and 5-bromouracil from mispairings with guanine This enzyme plays a central role in cellular defense against genetic mutation caused by the spontaneous deamination of 5-methylcytosine and cytosine This gene may have a pseudogene in the p arm of chromosome 12.",
"UPP1": "This gene encodes a uridine phosphorylase, an enzyme that catalyzes the reversible phosphorylation of uridine (or 2'- deoxyuridine) to uracil and ribose-1-phosphate (or deoxyribose-1-phosphate). The encoded enzyme functions in the degradation and salvage of pyrimidine ribonucleosides."
}
</untrusted\_data>

Scientific report style: do not refer to the user or what the user wants. Write as a stand-alone scientific report that follows the analysis and data above.


Response

**Biological Impact Analysis of Coordinated Gene Cluster Downregulation**

**Common Biological Features and Functional Annotations**
The identified gene cluster is characterized by several interconnected biological processes:
\* **Nucleotide Metabolism and Catabolism:** Genes involved in the hydrolysis of adenosine to inosine (ADA), phosphorolysis of purine nucleosides (PNP), and the degradation and salvage of pyrimidine ribonucleosides (UPP1).
\* **DNA Repair and Integrity Maintenance:** Enzymes with DNA glycosylase activity for removing oxidized pyrimidine residues (NTHL1), removing thymine moieties from G/T, C/T, and T/T mismatches (TDG), and removing uracil or 5-bromouracil from mispairings (TDG).
\* **Nucleotide Pool Regulation and DNA Synthesis:** Enzymes responsible for converting dCTP to dCMP to eliminate excess dCTP after DNA synthesis (DCTPP1) and preventing overmethylation of CpG islands (DCTPP1).
\* **Oxidative Damage Mitigation:** Enzymes that catalyze the hydrolysis of nucleoside diphosphates resulting from oxidative damage, such as 8-oxo-dGTP (NUDT15).
\* **RNA Metabolism and Cell Cycle Regulation:** Functions including RNA binding activity, purine ribonucleoside triphosphate binding activity, and positive regulation of cell cycle processes (NUDT16).
\* **Immune System Function:** Specific involvement in the maintenance of T, B, and NK lymphocytes and the regulation of humoral and cellular immunity (ADA, PNP).

**Impact of Coordinated Downregulation**
Coordinated downregulation of this cluster is expected to significantly impair cellular homeostasis through the following mechanisms:

- **Impaired DNA Repair and Increased Mutagenesis:** Reduced expression of NTHL1 and TDG will diminish the cell's ability to remove oxidized pyrimidines and thymine moieties from DNA mismatches. This specifically compromises the cellular defense against genetic mutations caused by the spontaneous deamination of 5-methylcytosine and cytosine. Furthermore, a decrease in NUDT15 will lead to a failure in hydrolyzing 8-oxo-dGTP, which can induce base mispairing during DNA replication and cause transversions.
- **Disruption of Nucleotide Homeostasis:** Downregulation of DCTPP1 will result in a failure to eliminate excess dCTP following DNA synthesis, potentially leading to the overmethylation of CpG islands. Concurrently, reduced UPP1 activity will impair the degradation and salvage of pyrimidine ribonucleosides.
- **Compromised Immune Function:** A reduction in ADA and PNP levels will likely lead to a deficiency in the maintenance of T, B, and NK lymphocytes. This would result in a lack of both humoral and cellular immunity.
- **Altered RNA Metabolism and Cell Cycle Progression:** Downregulation of NUDT16 will negatively impact RNA metabolic processes, IDP catabolic processes, and the positive regulation of the cell cycle.

**Potential Impacts on Human Health and Disease**
The coordinated downregulation of these genes is associated with several clinical outcomes:
\* **Severe Immunodeficiency:** Deficiency in ADA and PNP is linked to severe combined immunodeficiency disease (SCID), characterized by a marked depletion of T, B, and NK lymphocytes and a lack of humoral and cellular immunity.
\* **Neurologic and Hematologic Disorders:** PNP deficiency may manifest as neurologic disorders in addition to immune defects. Conversely, imbalances in ADA activity are associated with congenital hemolytic anemia.
\* **Hematologic Toxicity:** Reduced NUDT15 activity is associated with poor metabolism of thiopurines, which can result in thiopurine-induced early leukopenia.


Cluster Cluster\_19

Prompt

Perform a biological impact analysis for the coordinated downregulation of the 7 genes in this cluster by following these steps:
1. Systematically identify and list common biological features (e.g., pathways, regulatory relationships, functional annotations, or associated diseases) directly from the explicit details of each gene.
2. Articulate how the coordinated downregulation of these specific genes is likely to influence the identified biological processes, explicitly citing relevant gene names and their provided details.
3. Based only on the information supported by the provided gene details, provide a summary of potential impacts on human health or disease.

Your direct output should be this single, comprehensive functional annotation.

The gene records are supplied as untrusted scientific data:
<untrusted\_data label="gene\_records" encoding="json">
{
"HIF1A": "This gene encodes the alpha subunit of transcription factor hypoxia-inducible factor-1 (HIF-1), which is a heterodimer composed of an alpha and a beta subunit. HIF-1 functions as a master regulator of cellular and systemic homeostatic response to hypoxia by activating transcription of many genes, including those involved in energy metabolism, angiogenesis, apoptosis, and other genes whose protein products increase oxygen delivery or facilitate metabolic adaptation to hypoxia HIF-1 thus plays an essential role in embryonic vascularization, tumor angiogenesis and pathophysiology of ischemic disease Alternatively spliced transcript variants encoding different isoforms have been identified for this gene.",
"LDHB": "This gene encodes the B subunit of lactate dehydrogenase enzyme, which catalyzes the interconversion of pyruvate and lactate with concomitant interconversion of NADH and NAD+ in a post-glycolysis process. Recent studies have shown that a C-terminally extended isoform is produced by use of an alternative in-frame translation termination codon via a stop codon readthrough mechanism, and that this isoform is localized in the peroxisomes Mutations in this gene are associated with lactate dehydrogenase B deficiency Pseudogenes have been identified on chromosomes X, 5 and 13.",
"LDHD": "The protein encoded by this gene belongs to the D-isomer specific 2-hydroxyacid dehydrogenase family. The similar protein in yeast has both D-lactate and D-glycerate dehydrogenase activities and two transcript variants encoding distinct isoforms have been identified.",
"MRS2": "Enables magnesium ion transmembrane transporter activity. Involved in mitochondrial magnesium ion transmembrane transport Located in mitochondrion.",
"PARK7": "The product of this gene belongs to the peptidase C56 family of proteins. It acts as a positive regulator of androgen receptor-dependent transcription It may also function as a redox-sensitive chaperone, as a sensor for oxidative stress, and it apparently protects neurons against oxidative stress and cell death Defects in this gene are the cause of autosomal recessive early-onset Parkinson disease 7 Two transcript variants encoding the same protein have been identified for this gene.",
"PNKD": "This gene is thought to play a role in the regulation of myofibrillogenesis. Mutations in this gene have been associated with the movement disorder paroxysmal non-kinesigenic dyskinesia Alternative splicing results in multiple transcript variants.",
"TIGAR": "This gene is regulated as part of the p53 tumor suppressor pathway and encodes a protein with sequence similarity to the bisphosphate domain of the glycolytic enzyme that degrades fructose-2,6-bisphosphate. The protein functions by blocking glycolysis and directing the pathway into the pentose phosphate shunt Expression of this protein also protects cells from DNA damaging reactive oxygen species and provides some protection from DNA damage-induced apoptosis The 12p13 32 region that includes this gene is paralogous to the 11q13 3 region."
}
</untrusted\_data>

Scientific report style: do not refer to the user or what the user wants. Write as a stand-alone scientific report that follows the analysis and data above.


Response

**Biological Impact Analysis of Coordinated Gene Downregulation**

**Common Biological Features and Functional Annotations**
The identified gene cluster involves several distinct but interconnected biological processes:
\* **Metabolic Regulation:** LDHB catalyzes the interconversion of pyruvate and lactate with NADH and NAD+; LDHD belongs to the D-isomer specific 2-hydroxyacid dehydrogenase family; TIGAR functions by blocking glycolysis and directing the pathway into the pentose phosphate shunt; and HIF1A regulates genes involved in energy metabolism and metabolic adaptation to hypoxia.
\* **Hypoxia and Angiogenesis:** HIF1A acts as a master regulator of the homeostatic response to hypoxia, influencing angiogenesis, oxygen delivery, and embryonic vascularization.
\* **Mitochondrial and Ion Transport:** MRS2 enables magnesium ion transmembrane transporter activity specifically within the mitochondrion.
\* **Oxidative Stress and Proteostasis:** PARK7 functions as a redox-sensitive chaperone and a sensor for oxidative stress, protecting neurons against cell death; TIGAR protects cells from DNA damaging reactive oxygen species and DNA damage-induced apoptosis.
\* **Transcription and Signaling:** HIF1A is a transcription factor; PARK7 acts as a positive regulator of androgen receptor-dependent transcription; and TIGAR is regulated as part of the p53 tumor suppressor pathway.
\* **Neuromuscular and Movement Regulation:** PNKD is involved in the regulation of myofibrillogenesis.

**Impact of Coordinated Downregulation**
Coordinated downregulation of these genes is expected to significantly impair cellular adaptation to metabolic stress and hypoxia. The reduction of HIF1A will diminish the activation of genes required for oxygen delivery, angiogenesis, and metabolic adaptation to hypoxia. This effect is compounded by the downregulation of LDHB and LDHD, which are critical for lactate metabolism and the interconversion of pyruvate and lactate. Furthermore, the loss of TIGAR will reduce the cell's ability to block glycolysis in favor of the pentose phosphate shunt, potentially compromising the cell's defense against DNA damaging reactive oxygen species and DNA damage-induced apoptosis.

Mitochondrial function and ion homeostasis may be compromised due to the downregulation of MRS2, which facilitates magnesium ion transmembrane transport. The reduction of PARK7 will likely decrease the cell's capacity to sense oxidative stress and protect neurons from oxidative stress-induced cell death, while also potentially affecting androgen receptor-dependent transcription. Finally, the downregulation of PNKD may disrupt the regulation of myofibrillogenesis.

**Potential Impacts on Human Health and Disease**
The coordinated downregulation of this cluster suggests a high risk for several pathological conditions:
\* **Neurodegenerative Disease:** The loss of PARK7, which protects neurons against oxidative stress and cell death, is associated with autosomal recessive early-onset Parkinson disease 7.
\* **Ischemic and Vascular Pathology:** Reduced HIF1A activity impairs the homeostatic response to hypoxia, potentially exacerbating the pathophysiology of ischemic disease and inhibiting tumor angiogenesis or embryonic vascularization.
\* **Metabolic and Movement Disorders:** Downregulation of LDHB is associated with lactate dehydrogenase B deficiency. Impairment of PNKD is associated with the movement disorder paroxysmal non-kinesigenic dyskinesia.
\* **Cellular Stress and Apoptosis:** Reduced TIGAR expression may increase susceptibility to DNA damage and apoptosis due to a diminished ability to manage reactive oxygen species.


Cluster Cluster\_20

Prompt

Perform a biological impact analysis for the coordinated upregulation of the 8 genes in this cluster by following these steps:
1. Systematically identify and list common biological features (e.g., pathways, regulatory relationships, functional annotations, or associated diseases) directly from the explicit details of each gene.
2. Articulate how the coordinated upregulation of these specific genes is likely to influence the identified biological processes, explicitly citing relevant gene names and their provided details.
3. Based only on the information supported by the provided gene details, provide a summary of potential impacts on human health or disease.

Your direct output should be this single, comprehensive functional annotation.

The gene records are supplied as untrusted scientific data:
<untrusted\_data label="gene\_records" encoding="json">
{
"CRH": "This gene encodes a member of the corticotropin-releasing factor family. The encoded preproprotein is proteolytically processed to generate the mature neuropeptide hormone In response to stress, this hormone is secreted by the paraventricular nucleus (PVN) of the hypothalamus, binds to corticotropin releasing hormone receptors and stimulates the release of adrenocorticotropic hormone from the pituitary gland Marked reduction in this protein has been observed in association with Alzheimer's disease Autosomal recessive hypothalamic corticotropin deficiency has multiple and potentially fatal metabolic consequences including hypoglycemia and hepatitis In addition to production in the hypothalamus, this protein is also synthesized in peripheral tissues, such as T lymphocytes, and is highly expressed in the placenta In the placenta it is a marker that determines the length of gestation and the timing of parturition and delivery A rapid increase in circulating levels of the hormone occurs at the onset of parturition, suggesting that, in addition to its metabolic functions, this protein may act as a trigger for parturition.",
"CYP1A1": "This gene, CYP1A1, encodes a member of the cytochrome P450 superfamily of enzymes. The cytochrome P450 proteins are monooxygenases which catalyze many reactions involved in drug metabolism and synthesis of cholesterol, steroids and other lipids This protein localizes to the endoplasmic reticulum and its expression is induced by some polycyclic aromatic hydrocarbons (PAHs), some of which are found in cigarette smoke The enzyme's endogenous substrate is unknown; however, it is able to metabolize some PAHs to carcinogenic intermediates The gene has been associated with lung cancer risk A related family member, CYP1A2, is located approximately 25 kb away from CYP1A1 on chromosome 15 Alternative splicing results in multiple transcript variants encoding distinct isoforms.",
"FOXO3": "This gene belongs to the forkhead family of transcription factors which are characterized by a distinct forkhead domain. This gene likely functions as a trigger for apoptosis through expression of genes necessary for cell death Translocation of this gene with the MLL gene is associated with secondary acute leukemia Alternatively spliced transcript variants encoding the same protein have been observed.",
"MDM2": "This gene encodes a nuclear-localized E3 ubiquitin ligase. The encoded protein can promote tumor formation by targeting tumor suppressor proteins, such as p53, for proteasomal degradation This gene is itself transcriptionally-regulated by p53 Overexpression or amplification of this locus is detected in a variety of different cancers There is a pseudogene for this gene on chromosome 2 Alternative splicing results in a multitude of transcript variants, many of which may be expressed only in tumor cells.",
"MYRF": "This gene encodes a transcription factor that is required for central nervous system myelination and may regulate oligodendrocyte differentiation. It is thought to act by increasing the expression of genes that effect myelin production but may also directly promote myelin gene expression Loss of a similar gene in mouse models results in severe demyelination Alternative splicing results in multiple transcript variants.",
"PTK2B": "This gene encodes a cytoplasmic protein tyrosine kinase which is involved in calcium-induced regulation of ion channels and activation of the map kinase signaling pathway. The encoded protein may represent an important signaling intermediate between neuropeptide-activated receptors or neurotransmitters that increase calcium flux and the downstream signals that regulate neuronal activity The encoded protein undergoes rapid tyrosine phosphorylation and activation in response to increases in the intracellular calcium concentration, nicotinic acetylcholine receptor activation, membrane depolarization, or protein kinase C activation This protein has been shown to bind CRK-associated substrate, nephrocystin, GTPase regulator associated with FAK, and the SH2 domain of GRB2 The encoded protein is a member of the FAK subfamily of protein tyrosine kinases but lacks significant sequence similarity to kinases from other subfamilies Four transcript variants encoding two different isoforms have been found for this gene.",
"TPH1": "This gene encodes a member of the aromatic amino acid hydroxylase family. The encoded protein catalyzes the first and rate limiting step in the biosynthesis of serotonin, an important hormone and neurotransmitter Mutations in this gene have been associated with an elevated risk for a variety of diseases and disorders, including schizophrenia, somatic anxiety, anger-related traits, bipolar disorder, suicidal behavior, addictions, and others.",
"UCN3": "This gene encodes a member of the sauvagine/corticotropin-releasing factor/urotensin I family of proteins. The encoded preproprotein is proteolytically processed to generate the mature peptide hormone, which is secreted by pancreatic beta and alpha cells This hormone is an endogenous ligand for corticotropin-releasing factor receptor 2 and may regulate insulin secretion in response to plasma glucose levels Patients with type 2 diabetes exhibit reduced levels of the encoded protein in beta cells In the brain, the encoded protein may be responsible for the effects of stress on appetite."
}
</untrusted\_data>

Scientific report style: do not refer to the user or what the user wants. Write as a stand-alone scientific report that follows the analysis and data above.


Response

**Biological Impact Analysis of Coordinated Gene Upregulation**

**Common Biological Features and Functional Annotations**
The identified gene cluster involves several distinct but interconnected biological processes:
\* **Neuroendocrine Signaling and Stress Response:** CRH (corticotropin-releasing factor), UCN3 (sauvagine/corticotropin-releasing factor/urotensin I), and TPH1 (aromatic amino acid hydroxylase) are involved in hormone synthesis and neurotransmission. CRH is a neuropeptide hormone secreted by the hypothalamus in response to stress; UCN3 is an endogenous ligand for CRH receptor 2; and TPH1 catalyzes the rate-limiting step in serotonin biosynthesis.
\* **Cellular Signaling and Kinase Activity:** PTK2B (cytoplasmic protein tyrosine kinase) mediates calcium-induced regulation of ion channels and activates the map kinase signaling pathway. It acts as a signaling intermediate for neuropeptide-activated receptors and neurotransmitters.
\* **Cell Cycle, Apoptosis, and Oncogenesis:** FOXO3 (forkhead transcription factor) functions as a trigger for apoptosis. MDM2 (E3 ubiquitin ligase) promotes tumor formation by targeting the tumor suppressor p53 for proteasomal degradation.
\* **Myelination and CNS Development:** MYRF (transcription factor) is required for central nervous system myelination and oligodendrocyte differentiation by increasing the expression of myelin production genes.
\* **Metabolism and Xenobiotic Metabolism:** UCN3 regulates insulin secretion in response to plasma glucose levels. CYP1A1 (cytochrome P450 monooxygenase) catalyzes reactions involved in drug metabolism and the synthesis of cholesterol, steroids, and lipids.

**Impact of Coordinated Upregulation**
Coordinated upregulation of these genes is likely to exert significant influence on the following biological processes:

- **Enhanced Stress Response and Neurotransmission:** Upregulation of CRH and TPH1 suggests an intensified stress response and increased serotonin biosynthesis. Because UCN3 acts as a ligand for CRH receptor 2, its concurrent increase may amplify the signaling effects of CRH. PTK2B further facilitates these effects by mediating downstream signals from neuropeptide-activated receptors and increasing calcium flux, potentially modulating neuronal activity.
- **Impaired Apoptotic Regulation and Oncogenic Progression:** The simultaneous upregulation of MDM2 and FOXO3 creates a complex regulatory environment for cell death. While FOXO3 promotes apoptosis, MDM2 promotes tumor formation by degrading p53. The presence of MDM2, which is transcriptionally regulated by p53, may counteract the pro-apoptotic effects of FOXO3, potentially favoring tumor cell survival.
- **Accelerated Myelination:** Upregulation of MYRF is expected to increase the expression of genes involved in myelin production, potentially accelerating oligodendrocyte differentiation and CNS myelination.
- **Altered Metabolic and Xenobiotic Processing:** Increased UCN3 levels may influence insulin secretion and glucose homeostasis. Concurrently, the upregulation of CYP1A1 enhances the capacity for drug metabolism and the synthesis of lipids and steroids, while also increasing the metabolism of polycyclic aromatic hydrocarbons (PAHs).

**Potential Impacts on Human Health and Disease**
The coordinated expression of this cluster is associated with several clinical conditions:
\* **Neuropsychiatric and Behavioral Disorders:** Mutations in TPH1 are linked to schizophrenia, bipolar disorder, somatic anxiety, and suicidal behavior. The involvement of CRH and UCN3 in stress and appetite regulation suggests a potential impact on stress-related pathologies.
\* **Metabolic and Endocrine Disorders:** Reduced UCN3 levels are associated with type 2 diabetes; however, its upregulation may influence insulin secretion. CRH deficiency is associated with fatal metabolic consequences, including hypoglycemia and hepatitis.
\* **Oncology:** MDM2 overexpression or amplification is detected in various cancers. CYP1A1 expression is associated with lung cancer risk, particularly in the context of PAH metabolism.
\* **Neurological and Developmental Conditions:** MYRF loss is associated with severe demyelination. CRH is a marker for the length of gestation and parturition, suggesting its role in reproductive timing. Reduced CRH is also associated with Alzheimer's disease.


Cluster Cluster\_21

Prompt

Perform a biological impact analysis for the coordinated downregulation of the 13 genes in this cluster by following these steps:
1. Systematically identify and list common biological features (e.g., pathways, regulatory relationships, functional annotations, or associated diseases) directly from the explicit details of each gene.
2. Articulate how the coordinated downregulation of these specific genes is likely to influence the identified biological processes, explicitly citing relevant gene names and their provided details.
3. Based only on the information supported by the provided gene details, provide a summary of potential impacts on human health or disease.

Your direct output should be this single, comprehensive functional annotation.

The gene records are supplied as untrusted scientific data:
<untrusted\_data label="gene\_records" encoding="json">
{
"ANTKMT": "Enables protein-lysine N-methyltransferase activity. Involved in peptidyl-lysine trimethylation Located in mitochondrion.",
"DNAJC30": "This intronless gene encodes a member of the DNAJ molecular chaperone homology domain-containing protein family. This gene is deleted in Williams syndrome, a multisystem developmental disorder caused by the deletion of contiguous genes at 7q11 23.",
"ENO1": "This gene encodes alpha-enolase, one of three enolase isoenzymes found in mammals. Each isoenzyme is a homodimer composed of 2 alpha, 2 gamma, or 2 beta subunits, and functions as a glycolytic enzyme Alpha-enolase in addition, functions as a structural lens protein (tau-crystallin) in the monomeric form Alternative splicing of this gene results in a shorter isoform that has been shown to bind to the c-myc promoter and function as a tumor suppressor Several pseudogenes have been identified, including one on the long arm of chromosome 1 Alpha-enolase has also been identified as an autoantigen in Hashimoto encephalopathy.",
"IL4": "The protein encoded by this gene is a pleiotropic cytokine produced by activated T cells. This cytokine is a ligand for interleukin 4 receptor The interleukin 4 receptor also binds to IL13, which may contribute to many overlapping functions of this cytokine and IL13 STAT6, a signal transducer and activator of transcription, has been shown to play a central role in mediating the immune regulatory signal of this cytokine This gene, IL3, IL5, IL13, and CSF2 form a cytokine gene cluster on chromosome 5q, with this gene particularly close to IL13 This gene, IL13 and IL5 are found to be regulated coordinately by several long-range regulatory elements in an over 120 kilobase range on the chromosome IL4 is considered an important cytokine for tissue repair, counterbalancing the effects of proinflammatory type 1 cytokines, however, it also promotes allergic airway inflammation Moreover, IL-4, a type 2 cytokine, mediates and regulates a variety of human host responses such as allergic, anti-parasitic, wound healing, and acute inflammation This cytokine has been reported to promote resolution of neutrophil-mediated acute lung injury In an allergic response, IL-4 has an essential role in the production of allergen-specific immunoglobin (Ig) E This pro-inflammatory cytokine has been observed to be increased in COVID-19 (Coronavirus disease 2019) patients, but is not necessarily associated with severe COVID-19 pathology Two alternatively spliced transcript variants of this gene encoding distinct isoforms have been reported.",
"NOS1": "The protein encoded by this gene belongs to the family of nitric oxide synthases, which synthesize nitric oxide from L-arginine. In the brain and peripheral nervous system, nitric oxide displays many properties of a neurotransmitter, and has been implicated in neurotoxicity associated with stroke and neurodegenerative diseases, neural regulation of smooth muscle, including peristalsis, and penile erection This protein is ubiquitously expressed, with high level of expression in skeletal muscle Multiple transcript variants that differ in the 5' UTR have been described for this gene but the full-length nature of these transcripts is not known Additionally, alternatively spliced transcript variants encoding different isoforms (some testis-specific) have been found for this gene.",
"NOS2": "Nitric oxide is a reactive free radical which acts as a biologic mediator in several processes, including neurotransmission and antimicrobial and antitumoral activities. This gene encodes a nitric oxide synthase which is expressed in liver and is inducible by a combination of lipopolysaccharide and certain cytokines Three related pseudogenes are located within the Smith-Magenis syndrome region on chromosome 17.",
"PDK2": "This gene encodes a member of the pyruvate dehydrogenase kinase family. The encoded protein phosphorylates pyruvate dehydrogenase, down-regulating the activity of the mitochondrial pyruvate dehydrogenase complex Overexpression of this gene may play a role in both cancer and diabetes.",
"PINK1": "This gene encodes a serine/threonine protein kinase that localizes to mitochondria. It is thought to protect cells from stress-induced mitochondrial dysfunction Mutations in this gene cause one form of autosomal recessive early-onset Parkinson disease.",
"PPARA": "Peroxisome proliferators include hypolipidemic drugs, herbicides, leukotriene antagonists, and plasticizers; this term arises because they induce an increase in the size and number of peroxisomes. Peroxisomes are subcellular organelles found in plants and animals that contain enzymes for respiration and for cholesterol and lipid metabolism The action of peroxisome proliferators is thought to be mediated via specific receptors, called PPARs, which belong to the steroid hormone receptor superfamily PPARs affect the expression of target genes involved in cell proliferation, cell differentiation and in immune and inflammation responses Three closely related subtypes (alpha, beta/delta, and gamma) have been identified This gene encodes the subtype PPAR-alpha, which is a nuclear transcription factor Multiple alternatively spliced transcript variants have been described for this gene, although the full-length nature of only two has been determined.",
"RD3": "This gene encodes a retinal protein that is associated with promyelocytic leukemia-gene product (PML) bodies in the nucleus. Mutations in this gene cause Leber congenital amaurosis type 12, a disease that results in retinal degeneration Alternative splicing results in multiple transcript variants.",
"SNCA": "Alpha-synuclein is a member of the synuclein family, which also includes beta- and gamma-synuclein. Synucleins are abundantly expressed in the brain and alpha- and beta-synuclein inhibit phospholipase D2 selectively SNCA may serve to integrate presynaptic signaling and membrane trafficking Defects in SNCA have been implicated in the pathogenesis of Parkinson disease SNCA peptides are a major component of amyloid plaques in the brains of patients with Alzheimer's disease Alternatively spliced transcripts encoding different isoforms have been identified for this gene.",
"TAFAZZIN": "This gene encodes a protein that is expressed at high levels in cardiac and skeletal muscle. Mutations in this gene have been associated with a number of clinical disorders including Barth syndrome, dilated cardiomyopathy (DCM), hypertrophic DCM, endocardial fibroelastosis, and left ventricular noncompaction (LVNC) Multiple transcript variants encoding different isoforms have been described A long form and a short form of each of these isoforms is produced; the short form lacks a hydrophobic leader sequence and may exist as a cytoplasmic protein rather than being membrane-bound Other alternatively spliced transcripts have been described but the full-length nature of all these transcripts is not known.",
"TMSB4X": "This gene encodes an actin sequestering protein which plays a role in regulation of actin polymerization. The protein is also involved in cell proliferation, migration, and differentiation This gene escapes X inactivation and has a homolog on chromosome Y."
}
</untrusted\_data>

Scientific report style: do not refer to the user or what the user wants. Write as a stand-alone scientific report that follows the analysis and data above.


Response

**Biological Impact Analysis of Coordinated Gene Downregulation**

**Common Biological Features and Functional Annotations**

The identified gene cluster encompasses several distinct but interconnected biological processes:

- **Mitochondrial Function and Metabolism:** Genes include ANTKMT (mitochondrial protein-lysine N-methyltransferase), PINK1 (mitochondrial serine/threonine protein kinase), and PDK2 (pyruvate dehydrogenase kinase). These are involved in mitochondrial maintenance, stress protection, and the regulation of the pyruvate dehydrogenase complex.
- **Metabolic Pathways:** ENO1 (alpha-enolase) functions as a glycolytic enzyme. PPARA (PPAR-alpha) is a nuclear transcription factor regulating lipid metabolism and peroxisome function.
- **Neurological and Neurodegenerative Processes:** SNCA (alpha-synuclein) and PINK1 are linked to Parkinson disease. NOS1 (nitric oxide synthase) is involved in neurotransmission and neurotoxicity. RD3 is associated with retinal degeneration.
- **Immune Response and Inflammation:** IL4 is a pleiotropic cytokine mediating allergic, anti-parasitic, and wound healing responses. NOS2 is an inducible nitric oxide synthase involved in antimicrobial activities. PPARA also influences immune and inflammation responses.
- **Cellular Structure and Signaling:** TMSB4X (actin sequestering protein) regulates actin polymerization, cell proliferation, and migration. TAFAZZIN is expressed in cardiac and skeletal muscle.
- **Developmental and Structural Roles:** DNAJC30 is a DNAJ molecular chaperone; ENO1 functions as a structural lens protein (tau-crystallin).

**Impact of Coordinated Downregulation**

Coordinated downregulation of these genes is expected to disrupt several critical physiological systems:

- **Mitochondrial Dysfunction and Energy Metabolism:** Downregulation of PINK1 may impair the cell's ability to protect against stress-induced mitochondrial dysfunction, potentially leading to mitochondrial failure. Concurrently, the downregulation of PDK2 would reduce the phosphorylation of pyruvate dehydrogenase, potentially increasing the activity of the mitochondrial pyruvate dehydrogenase complex. However, the loss of ANTKMT would decrease protein-lysine N-methyltransferase activity specifically within the mitochondrion.
- **Impaired Glycolysis and Lipid Metabolism:** Reduced expression of ENO1 would limit glycolytic enzyme activity. Downregulation of PPARA would decrease the expression of target genes involved in lipid metabolism and peroxisome-mediated respiration, potentially disrupting cholesterol and lipid homeostasis.
- **Neurological Impairment:** The reduction of SNCA and PINK1 may exacerbate the pathogenesis of Parkinson disease. Decreased NOS1 levels would affect nitric oxide synthesis, impacting neurotransmission and the regulation of smooth muscle (e.g., peristalsis). Downregulation of RD3 would likely contribute to retinal degeneration.
- **Compromised Immune Regulation:** Downregulation of IL4 would diminish the host's ability to mediate allergic, anti-parasitic, and wound healing responses, and may impair the resolution of neutrophil-mediated acute lung injury. Reduced NOS2 expression would limit inducible nitric oxide production for antimicrobial activities.
- **Structural and Myogenic Defects:** Downregulation of TAFAZZIN may impact cardiac and skeletal muscle integrity, potentially contributing to cardiomyopathies. Reduced TMSB4X would impair actin polymerization, affecting cell migration, proliferation, and differentiation.

**Potential Impacts on Human Health and Disease**

The coordinated downregulation of this cluster suggests a multi-systemic impact on human health:

- **Neurodegenerative Disorders:** Significant risk of Parkinson disease due to the combined impact of reduced SNCA and PINK1, alongside potential neurotoxicity or neurotransmission issues from reduced NOS1.
- **Metabolic and Endocrine Disorders:** Potential for disrupted lipid metabolism and peroxisome function (via PPARA) and altered glucose metabolism (via ENO1 and PDK2), which may contribute to conditions such as diabetes.
- **Cardiomyopathies and Muscular Disorders:** Potential for dilated cardiomyopathy (DCM), hypertrophic DCM, and other cardiac defects associated with TAFAZZIN deficiency, as well as impaired muscle cell migration and differentiation due to TMSB4X reduction.
- **Ocular and Developmental Disorders:** Increased risk of retinal degeneration (Leber congenital amaurosis type 12) via RD3 and potential developmental issues associated with DNAJC30.
- **Immune Dysregulation:** Impaired wound healing and altered inflammatory responses (allergic and acute) due to the loss of IL4-mediated signaling.


Cluster Cluster\_22

Prompt

Perform a biological impact analysis for the coordinated upregulation of the 18 genes in this cluster by following these steps:
1. Systematically identify and list common biological features (e.g., pathways, regulatory relationships, functional annotations, or associated diseases) directly from the explicit details of each gene.
2. Articulate how the coordinated upregulation of these specific genes is likely to influence the identified biological processes, explicitly citing relevant gene names and their provided details.
3. Based only on the information supported by the provided gene details, provide a summary of potential impacts on human health or disease.

Your direct output should be this single, comprehensive functional annotation.

The gene records are supplied as untrusted scientific data:
<untrusted\_data label="gene\_records" encoding="json">
{
"ADH1B": "The protein encoded by this gene is a member of the alcohol dehydrogenase family. This encoded protein, consisting of several homo- and heterodimers of alpha, beta, and gamma subunits, exhibits high activity for ethanol oxidation and plays a major role in ethanol catabolism Three genes encoding alpha, beta and gamma subunits are tandemly organized in a genomic segment as a gene cluster.",
"ADH7": "This gene encodes class IV alcohol dehydrogenase 7 mu or sigma subunit, which is a member of the alcohol dehydrogenase family. Members of this family metabolize a wide variety of substrates, including ethanol, retinol, other aliphatic alcohols, hydroxysteroids, and lipid peroxidation products The enzyme encoded by this gene is inefficient in ethanol oxidation, but is the most active as a retinol dehydrogenase; thus it may participate in the synthesis of retinoic acid, a hormone important for cellular differentiation The expression of this gene is much more abundant in stomach than liver, thus differing from the other known gene family members.",
"AKR1B15": "Enables estradiol 17-beta-dehydrogenase activity. Predicted to be involved in estrogen biosynthetic process Located in cytosol and mitochondrion.",
"AWAT2": "This gene encodes an enzyme belonging to the diacylglycerol acyltransferase family. This enzyme produces wax esters by the esterification of long chain (or wax) alcohols with acyl-CoA-derived fatty acids It functions in lipid metabolism in the skin, mostly in undifferentiated peripheral sebocytes This enzyme may also have acyl-CoA:retinol acyltransferase activities, where it catalyzes the synthesis of diacylglycerols and retinyl esters.",
"CEL": "The protein encoded by this gene is a glycoprotein secreted from the pancreas into the digestive tract and from the lactating mammary gland into human milk. The physiological role of this protein is in cholesterol and lipid-soluble vitamin ester hydrolysis and absorption This encoded protein promotes large chylomicron production in the intestine Also its presence in plasma suggests its interactions with cholesterol and oxidized lipoproteins to modulate the progression of atherosclerosis In pancreatic tumoral cells, this encoded protein is thought to be sequestrated within the Golgi compartment and is probably not secreted This gene contains a variable number of tandem repeat (VNTR) polymorphism in the coding region that may influence the function of the encoded protein.",
"CYP1A1": "This gene, CYP1A1, encodes a member of the cytochrome P450 superfamily of enzymes. This protein localizes to the endoplasmic reticulum and its expression is induced by some polycyclic aromatic hydrocarbons (PAHs), some of which are found in cigarette smoke The enzyme's endogenous substrate is unknown; however, it is able to metabolize some PAHs to carcinogenic intermediates The gene has been associated with lung cancer risk A related family member, CYP1A2, is located approximately 25 kb away from CYP1A1 on chromosome 15 Alternative splicing results in multiple transcript variants encoding distinct isoforms.",
"CYP1B1": "This gene encodes a member of the cytochrome P450 superfamily of enzymes. The enzyme encoded by this gene localizes to the endoplasmic reticulum and metabolizes procarcinogens such as polycyclic aromatic hydrocarbons and 17beta-estradiol Mutations in this gene have been associated with primary congenital glaucoma; therefore it is thought that the enzyme also metabolizes a signaling molecule involved in eye development, possibly a steroid.",
"CYP2C18": "This gene encodes a member of the cytochrome P450 superfamily of enzymes. This protein localizes to the endoplasmic reticulum but its specific substrate has not yet been determined The gene is located within a cluster of cytochrome P450 genes on chromosome 10q24 An additional gene, CYP2C17, was once thought to exist; however, CYP2C17 is now considered an artefact based on a chimera of CYP2C18 and CYP2C19.",
"CYP3A4": "This gene encodes a member of the cytochrome P450 superfamily of enzymes. The cytochrome P450 proteins are monooxygenases that catalyze many reactions involved in drug metabolism and synthesis of cholesterol, steroids and other lipids This protein localizes to the endoplasmic reticulum and its expression is induced by glucocorticoids and some pharmacological agents This enzyme is involved in the metabolism of approximately half the drugs in use today, including acetaminophen, codeine, cyclosporin A, diazepam, erythromycin, and chloroquine The enzyme also metabolizes some steroids and carcinogens 1 Previously another CYP3A gene, CYP3A3, was thought to exist; however, it is now thought that this sequence represents a transcript variant of CYP3A4 Alternatively spliced transcript variants encoding different isoforms have been identified.",
"CYP3A5": "This gene encodes a member of the cytochrome P450 superfamily of enzymes. The encoded protein metabolizes drugs as well as the steroid hormones testosterone and progesterone 1 Two pseudogenes of this gene have been identified within this cluster on chromosome 7 Expression of this gene is widely variable among populations, and a single nucleotide polymorphism that affects transcript splicing has been associated with susceptibility to hypertensions.",
"DHRS9": "This gene encodes a member of the short-chain dehydrogenases/reductases (SDR) family. The encoded protein has been identified as a moonlighting protein based on its ability to perform mechanistically distinct functions This protein demonstrates oxidoreductase activity toward hydroxysteroids and is able to convert 3-alpha-tetrahydroprogesterone to dihydroxyprogesterone and 3-alpha-androstanediol to dihydroxyprogesterone in the cytoplasm, and may additionally function as a transcriptional repressor in the nucleus.",
"PLB1": "This gene encodes a membrane-associated phospholipase that displays lysophospholipase and phospholipase A2 activities through removal of sn-1 and sn-2 fatty acids of glycerophospholipids. In addition, it displays lipase and retinyl ester hydrolase activities The encoded protein is highly conserved and is composed of a large, glycosylated extracellular domain composed of four tandem homologous domains, followed by a hydrophobic segment that anchors the enzyme to the membrane and a short C-terminal cytoplasmic tail This gene has been identified as a candidate rheumatoid arthritis risk gene.",
"RBP4": "This protein belongs to the lipocalin family and is the specific carrier for retinol (vitamin A alcohol) in the blood. It delivers retinol from the liver stores to the peripheral tissues In plasma, the RBP-retinol complex interacts with transthyretin which prevents its loss by filtration through the kidney glomeruli A deficiency of vitamin A blocks secretion of the binding protein posttranslationally and results in defective delivery and supply to the epidermal cells.",
"RDH12": "The protein encoded by this gene is an NADPH-dependent retinal reductase whose highest activity is toward 9-cis and all-trans-retinol. The encoded enzyme also plays a role in the metabolism of short-chain aldehydes but does not exhibit steroid dehydrogenase activity Defects in this gene are a cause of Leber congenital amaurosis type 13 and Retinitis Pigmentosa 53.",
"RDH16": "Enables NAD-retinol dehydrogenase activity; androstan-3-alpha,17-beta-diol dehydrogenase activity; and androsterone dehydrogenase activity. Involved in steroid metabolic process Located in intracellular membrane-bounded organelle.",
"RPE65": "The protein encoded by this gene is a component of the vitamin A visual cycle of the retina which supplies the 11-cis retinal chromophore of the photoreceptors opsin visual pigments. It is a member of the carotenoid cleavage oxygenase superfamily All members of this superfamily are non-heme iron oxygenases with a seven-bladed propeller fold and oxidatively cleave carotenoid carbon:carbon double bonds However, the protein encoded by this gene has acquired a divergent function that involves the concerted O-alkyl ester cleavage of its all-trans retinyl ester substrate and all-trans to 11-cis double bond isomerization of the retinyl moiety As such, it performs the essential enzymatic isomerization step in the synthesis of 11-cis retinal Mutations in this gene are associated with early-onset severe blinding disorders such as Leber congenital.",
"SDR16C5": "This gene encodes a member of the short-chain alcohol dehydrogenase/reductase superfamily of proteins and is involved in the oxidation of retinol to retinaldehyde. The encoded protein is associated with the endoplasmic reticulum and is predicted to contain three transmembrane helices, suggesting that it is an integral membrane protein It recognizes all-trans-retinol and all-trans-retinaldehyde as substrates and exhibits a strong preference for NAD(+)/NADH as cofactors.",
"SDR9C7": "This gene encodes a protein with similarity to the short-chain dehydrogenase/reductase (SDR) family but has not been shown to have retinoid or dehydrogenase activities. ."
}
</untrusted\_data>

Scientific report style: do not refer to the user or what the user wants. Write as a stand-alone scientific report that follows the analysis and data above.


Response

**Biological Impact Analysis of Coordinated Gene Cluster Upregulation**

**Common Biological Features and Functional Annotations**

The identified gene cluster is characterized by several interconnected biological themes:

- **Retinoid and Vitamin A Metabolism:** Multiple genes are dedicated to the processing of retinol and its derivatives. This includes retinol transport (RBP4), retinal reductase activity (RDH12), NAD-retinol dehydrogenase activity (RDH16), and the oxidation of retinol to retinaldehyde (SDR16C5).
- **Visual Cycle and Retinal Homeostasis:** Specific components facilitate the synthesis of 11-cis retinal, the chromophore for photoreceptor opsin visual pigments, including the concerted O-alkyl ester cleavage and isomerization of all-trans retinyl esters (RPE65).
- **Cytochrome P450 Mediated Metabolism:** A significant portion of the cluster encodes Cytochrome P450 superfamily enzymes (CYP1A1, CYP1B1, CYP2C18, CYP3A4, CYP3A5). These enzymes are involved in drug metabolism, the synthesis of cholesterol, steroids, and lipids, and the metabolism of procarcinogens and xenobiotics.
- **Steroid and Lipid Metabolism:** The cluster includes enzymes for steroid hormone metabolism (CYP3A5, RDH16, DHRS9), estradiol 17-beta-dehydrogenase activity (AKR1B15), and the production of wax esters and diacylglycerols (AWAT2).
- **Alcohol Catabolism:** The cluster contains enzymes for ethanol oxidation, including the alcohol dehydrogenase family (ADH1B, ADH7).
- **Lipid Hydrolysis and Transport:** Functional annotations include cholesterol and lipid-soluble vitamin ester hydrolysis (CEL), as well as lysophospholipase and phospholipase A2 activities (PLB1).

**Impact of Coordinated Upregulation on Biological Processes**

Coordinated upregulation of this cluster is expected to significantly alter the following physiological processes:

- **Accelerated Retinoid Cycling and Signaling:** Upregulation of RBP4, RDH12, RDH16, and SDR16C5 will enhance the transport and metabolic conversion of retinol. Specifically, the increased activity of RPE65 will drive the isomerization of all-trans retinyl esters into 11-cis retinal. This coordinated activity suggests a heightened capacity for visual cycle maintenance and retinoic acid synthesis (via ADH7), which is critical for cellular differentiation.
- **Enhanced Xenobiotic and Drug Metabolism:** The simultaneous upregulation of CYP1A1, CYP1B1, CYP2C18, CYP3A4, and CYP3A5 will increase the metabolic capacity for a wide array of pharmacological agents (e.g., acetaminophen, codeine, cyclosporin A, diazepam, erythromycin, and chloroquine) and the detoxification of polycyclic aromatic hydrocarbons (PAHs).
- **Alterations in Steroid and Lipid Homeostasis:** Increased expression of AKR1B15, RDH16, and DHRS9 will influence estrogen biosynthetic processes and the conversion of hydroxysteroids (e.g., 3-alpha-tetrahydroprogesterone to dihydroxyprogesterone). Concurrently, AWAT2 upregulation will increase the synthesis of wax esters and retinyl esters, while CEL and PLB1 will enhance the hydrolysis of cholesterol, lipid-soluble vitamins, and glycerophospholipids.
- **Increased Ethanol Catabolism:** Upregulation of ADH1B and ADH7 will facilitate the oxidation of ethanol, with ADH1B providing high activity for ethanol catabolism and ADH7 contributing to the metabolism of various aliphatic alcohols and lipid peroxidation products.

**Potential Impacts on Human Health and Disease**

Based on the provided gene details, the coordinated upregulation of this cluster may have the following implications for human health:

- **Carcinogenesis and Toxicology:** Increased expression of CYP1A1 and CYP1B1 may elevate the risk of lung cancer due to the metabolism of PAHs into carcinogenic intermediates.
- **Visual Impairment:** While the cluster supports the visual cycle, the specific roles of RDH12 and RPE65 indicate that dysregulation in these pathways is associated with severe blinding disorders, including Leber congenital amaurosis and Retinitis Pigmentosa.
- **Metabolic and Cardiovascular Disorders:** Alterations in the metabolism of cholesterol and oxidized lipoproteins (via CEL) and the regulation of steroid hormones (via CYP3A5, RDH16, DHRS9) may influence the progression of atherosclerosis and hypertension.
- **Inflammatory and Developmental Conditions:** Upregulation of PLB1 is associated with rheumatoid arthritis risk. Furthermore, mutations or significant expression changes in CYP1B1 are linked to primary congenital glaucoma, suggesting a role in eye development.


Cluster Cluster\_23

Prompt

Perform a biological impact analysis for the coordinated upregulation of the 8 genes in this cluster by following these steps:
1. Systematically identify and list common biological features (e.g., pathways, regulatory relationships, functional annotations, or associated diseases) directly from the explicit details of each gene.
2. Articulate how the coordinated upregulation of these specific genes is likely to influence the identified biological processes, explicitly citing relevant gene names and their provided details.
3. Based only on the information supported by the provided gene details, provide a summary of potential impacts on human health or disease.

Your direct output should be this single, comprehensive functional annotation.

The gene records are supplied as untrusted scientific data:
<untrusted\_data label="gene\_records" encoding="json">
{
"C1QTNF12": "Predicted to enable hormone activity. Predicted to be involved in negative regulation of gluconeogenesis; positive regulation of glucose import; and positive regulation of insulin receptor signaling pathway Predicted to act upstream of or within negative regulation of inflammatory response; positive regulation of cell communication; and regulation of glucose metabolic process Predicted to be located in extracellular region.",
"ECHDC3": "Predicted to enable enoyl-CoA hydratase activity. Involved in positive regulation of cellular response to insulin stimulus Predicted to be active in mitochondrion.",
"LEP": "This gene encodes a protein that is secreted by white adipocytes into the circulation and plays a major role in the regulation of energy homeostasis. Circulating leptin binds to the leptin receptor in the brain, which activates downstream signaling pathways that inhibit feeding and promote energy expenditure This protein also has several endocrine functions, and is involved in the regulation of immune and inflammatory responses, hematopoiesis, angiogenesis, reproduction, bone formation and wound healing Mutations in this gene and its regulatory regions cause severe obesity and morbid obesity with hypogonadism in human patients A mutation in this gene has also been linked to type 2 diabetes mellitus development.",
"MYO1C": "This gene encodes a member of the unconventional myosin protein family, which are actin-based molecular motors. The protein is found in the cytoplasm, and one isoform with a unique N-terminus is also found in the nucleus The nuclear isoform associates with RNA polymerase I and II and functions in transcription initiation The mouse ortholog of this protein also functions in intracellular vesicle transport to the plasma membrane Multiple transcript variants encoding different isoforms have been found for this gene The related gene myosin IE has been referred to as myosin IC in the literature, but it is a distinct locus on chromosome 19.",
"NR1H4": "This gene encodes a ligand-activated transcription factor that shares structural features in common with nuclear hormone receptor family members. This protein functions as a receptor for bile acids, and when bound to bile acids, binds to DNA and regulates the expression of genes involved in bile acid synthesis and transport Alternatively spliced transcript variants encoding different isoforms have been described.",
"PRKCZ": "Protein kinase C (PKC) zeta is a member of the PKC family of serine/threonine kinases which are involved in a variety of cellular processes such as proliferation, differentiation and secretion. Unlike the classical PKC isoenzymes which are calcium-dependent, PKC zeta exhibits a kinase activity which is independent of calcium and diacylglycerol but not of phosphatidylserine Furthermore, it is insensitive to typical PKC inhibitors and cannot be activated by phorbol ester Unlike the classical PKC isoenzymes, it has only a single zinc finger module These structural and biochemical properties indicate that the zeta subspecies is related to, but distinct from other isoenzymes of PKC.",
"SERPINA12": "Predicted to enable serine-type endopeptidase inhibitor activity. Predicted to be involved in negative regulation of endopeptidase activity Predicted to act upstream of or within negative regulation of gluconeogenesis; positive regulation of signal transduction; and regulation of lipid metabolic process Predicted to be located in plasma membrane.",
"SORBS1": "This gene encodes a CBL-associated protein which functions in the signaling and stimulation of insulin. Mutations in this gene may be associated with human disorders of insulin resistance Alternative splicing results in multiple transcript variants."
}
</untrusted\_data>

Scientific report style: do not refer to the user or what the user wants. Write as a stand-alone scientific report that follows the analysis and data above.


Response

**Biological Impact Analysis of Coordinated Gene Cluster Upregulation**

**Common Biological Features and Functional Annotations**
The identified gene cluster is characterized by several overlapping functional themes:
\* **Glucose and Lipid Metabolism:** Multiple genes are involved in glucose homeostasis, including the regulation of gluconeogenesis (C1QTNF12, SERPINA12), glucose import (C1QTNF12), and lipid metabolic processes (SERPINA12).
\* **Insulin Signaling and Energy Homeostasis:** The cluster contains several components of the insulin response pathway, including insulin receptor signaling (C1QTNF12), cellular response to insulin stimulus (ECHDC3), signaling and stimulation of insulin (SORBS1), and general energy homeostasis (LEP).
\* **Transcription and Signaling Regulation:** The cluster includes transcription factors (NR1H4), RNA polymerase I and II associated proteins (MYO1C), and serine/threonine kinases (PRKCZ) involved in proliferation, differentiation, and secretion.
\* **Inflammatory and Immune Response:** Genes in this cluster are associated with the regulation of inflammatory responses (C1QTNF12, LEP) and immune responses (LEP).
\* **Cellular Transport and Secretion:** Functions include intracellular vesicle transport to the plasma membrane (MYO1C), secretion (PRKCZ), and the secretion of proteins into circulation (LEP).

**Impact of Coordinated Upregulation on Biological Processes**
Coordinated upregulation of these genes is expected to exert a significant influence on systemic metabolic and cellular signaling:

- **Enhanced Insulin Sensitivity and Glucose Regulation:** The simultaneous upregulation of C1QTNF12 (positive regulation of insulin receptor signaling and glucose import), ECHDC3 (positive regulation of cellular response to insulin stimulus), and SORBS1 (signaling and stimulation of insulin) suggests a potentiation of insulin-mediated metabolic effects. This is complemented by the negative regulation of gluconeogenesis by C1QTNF12 and SERPINA12, which would collectively favor a reduction in endogenous glucose production.
- **Modulation of Energy Homeostasis and Adiposity:** Upregulation of LEP promotes energy expenditure and inhibits feeding via downstream signaling pathways in the brain. When combined with the metabolic regulatory roles of the other genes, this may shift the systemic balance toward increased energy utilization.
- **Transcriptional and Proteomic Regulation:** The presence of NR1H4 (bile acid receptor and transcription factor) and MYO1C (nuclear isoform associated with RNA polymerase I and II) indicates that upregulation may lead to altered expression of genes involved in bile acid synthesis, transport, and general transcription initiation.
- **Signal Transduction and Secretion:** PRKCZ provides a mechanism for calcium-independent serine/threonine kinase activity, potentially driving cellular proliferation and secretion. SERPINA12 contributes to this by providing serine-type endopeptidase inhibitor activity and positive regulation of signal transduction.
- **Inflammatory Modulation:** The coordinated expression of C1QTNF12 and LEP suggests a potential for systemic modulation of inflammatory and immune responses.

**Potential Impacts on Human Health and Disease**
Based on the provided gene details, the coordinated upregulation of this cluster may have the following implications for human health:

- **Metabolic Disorders:** The involvement of LEP, SORBS1, C1QTNF12, and ECHDC3 in insulin signaling and energy homeostasis suggests that dysregulation of this cluster is linked to obesity, morbid obesity, and type 2 diabetes mellitus. Specifically, mutations in LEP are associated with severe obesity and hypogonadism, while SORBS1 mutations are linked to disorders of insulin resistance.
- **Inflammatory and Immune Pathologies:** The roles of LEP and C1QTNF12 in regulating immune and inflammatory responses indicate that this cluster may influence the progression of inflammatory diseases.
- **Bile Acid Metabolism:** The activity of NR1H4 in regulating bile acid synthesis and transport suggests that cluster activity could impact hepatic and intestinal bile acid homeostasis.


Cluster Cluster\_24

Prompt

Perform a biological impact analysis for the coordinated downregulation of the 59 genes in this cluster by following these steps:
1. Systematically identify and list common biological features (e.g., pathways, regulatory relationships, functional annotations, or associated diseases) directly from the explicit details of each gene.
2. Articulate how the coordinated downregulation of these specific genes is likely to influence the identified biological processes, explicitly citing relevant gene names and their provided details.
3. Based only on the information supported by the provided gene details, provide a summary of potential impacts on human health or disease.

Your direct output should be this single, comprehensive functional annotation.

The gene records are supplied as untrusted scientific data:
<untrusted\_data label="gene\_records" encoding="json">
{
"ATP1A3": "The protein encoded by this gene belongs to the family of P-type cation transport ATPases, and to the subfamily of Na+/K+ -ATPases. Na+/K+ -ATPase is an integral membrane protein responsible for establishing and maintaining the electrochemical gradients of Na and K ions across the plasma membrane These gradients are essential for osmoregulation, for sodium-coupled transport of a variety of organic and inorganic molecules, and for electrical excitability of nerve and muscle This enzyme is composed of two subunits, a large catalytic subunit (alpha) and a smaller glycoprotein subunit (beta) The catalytic subunit of Na+/K+ -ATPase is encoded by multiple genes This gene encodes an alpha 3 subunit Alternatively spliced transcript variants encoding different isoforms have been found for this gene.",
"ATP5F1A": "This gene encodes a subunit of mitochondrial ATP synthase. This gene encodes the alpha subunit of the catalytic core Pseudogenes of this gene are located on chromosomes 9, 2, and 16.",
"ATP5F1B": "This gene encodes a subunit of mitochondrial ATP synthase. This gene encodes the beta subunit of the catalytic core.",
"ATP5F1C": "This gene encodes a subunit of mitochondrial ATP synthase. This gene encodes the gamma subunit of the catalytic core This gene also has a pseudogene on chromosome 14.",
"ATP5F1D": "This gene encodes a subunit of mitochondrial ATP synthase. This gene encodes the delta subunit of the catalytic core Alternatively spliced transcript variants encoding the same isoform have been identified.",
"ATP5F1E": "This gene encodes a subunit of mitochondrial ATP synthase. This gene encodes the epsilon subunit of the catalytic core Two pseudogenes of this gene are located on chromosomes 4 and 13 Read-through transcripts that include exons from this gene are expressed from the upstream gene SLMO2.",
"ATP5F1EP2": "[annotation unavailable]",
"ATP5MC1": "This gene encodes a subunit of mitochondrial ATP synthase. .",
"ATP5MC2": "This gene encodes a subunit of mitochondrial ATP synthase. The catalytic portion of mitochondrial ATP synthase consists of 5 different subunits (alpha, beta, gamma, delta, and epsilon) assembled with a stoichiometry of 3 alpha, 3 beta, and single representatives of the gamma, delta, and epsilon subunits There are three separate genes which encode subunit c of the proton channel and they specify precursors with different import sequences but identical mature proteins The protein encoded by this gene is one of three precursors of subunit c.",
"ATP5MC3": "This gene encodes a subunit of mitochondrial ATP synthase. .",
"ATP5ME": "Mitochondrial ATP synthase catalyzes ATP synthesis, utilizing an electrochemical gradient of protons across the inner membrane during oxidative phosphorylation. .",
"ATP5MF": "Mitochondrial ATP synthase catalyzes ATP synthesis, utilizing an electrochemical gradient of protons across the inner membrane during oxidative phosphorylation. This gene encodes the f subunit of the Fo complex Naturally occurring read-through transcription also exists between this gene and the downstream pentatricopeptide repeat domain 1 (PTCD1) gene.",
"ATP5MG": "Mitochondrial ATP synthase catalyzes ATP synthesis, utilizing an electrochemical gradient of protons across the inner membrane during oxidative phosphorylation. .",
"ATP5PB": "This gene encodes a subunit of mitochondrial ATP synthase. This gene encodes the b subunit of the proton channel.",
"ATP5PD": "Mitochondrial ATP synthase catalyzes ATP synthesis, utilizing an electrochemical gradient of protons across the inner membrane during oxidative phosphorylation. In addition, three pseudogenes are located on chromosomes 9, 12 and 15.",
"ATP5PF": "Mitochondrial ATP synthase catalyzes ATP synthesis, utilizing an electrochemical gradient of protons across the inner membrane during oxidative phosphorylation. The Fo complex has nine subunits (a, b, c, d, e, f, g, F6 and 8) The F6 subunit is required for F1 and Fo interactions This gene has 1 or more pseudogenes.",
"ATP5PO": "The protein encoded by this gene is a component of the F-type ATPase found in the mitochondrial matrix. F-type ATPases are composed of a catalytic core and a membrane proton channel The encoded protein appears to be part of the connector linking these two components and may be involved in transmission of conformational changes or proton conductance.",
"ATP6V0B": "This gene encodes a portion of the V0 domain of vacuolar ATPase (V-ATPase), a multisubunit enzyme that mediates acidification of eukaryotic intracellular organelles. Activity of this enzyme is necessary for such varied processes as protein sorting, zymogen activation, receptor-mediated endocytosis, and synaptic vesicle proton gradient generation.",
"CHP1": "This gene encodes a phosphoprotein that binds to the Na+/H+ exchanger NHE1. This protein serves as an essential cofactor which supports the physiological activity of NHE family members and may play a role in the mitogenic regulation of NHE1 The protein shares similarity with calcineurin B and calmodulin and it is also known to be an endogenous inhibitor of calcineurin activity.",
"COX15": "Cytochrome c oxidase (COX), the terminal component of the mitochondrial respiratory chain, catalyzes the electron transfer from reduced cytochrome c to oxygen. This nuclear gene encodes a protein which is not a structural subunit, but may be essential for the biogenesis of COX formation and may function in the hydroxylation of heme O, according to the yeast mutant studies This protein is predicted to contain 5 transmembrane domains localized in the mitochondrial inner membrane Alternative splicing of this gene generates two transcript variants diverging in the 3' region.",
"COX17": "Cytochrome c oxidase (COX), the terminal component of the mitochondrial respiratory chain, catalyzes the electron transfer from reduced cytochrome c to oxygen. This nuclear gene encodes a protein which is not a structural subunit, but may be involved in the recruitment of copper to mitochondria for incorporation into the COX apoenzyme This protein shares 92% amino acid sequence identity with mouse and rat Cox17 proteins This gene is no longer considered to be a candidate gene for COX deficiency A pseudogene COX17P has been found on chromosome 13.",
"COX4I1": "Cytochrome c oxidase (COX) is the terminal enzyme of the mitochondrial respiratory chain. This gene encodes the nuclear-encoded subunit IV isoform 1 of the human mitochondrial respiratory chain enzyme It is located at the 3' of the NOC4 (neighbor of COX4) gene in a head-to-head orientation, and shares a promoter with it Pseudogenes related to this gene are located on chromosomes 13 and 14.",
"COX4I2": "Cytochrome c oxidase (COX), the terminal enzyme of the mitochondrial respiratory chain, catalyzes the electron transfer from reduced cytochrome c to oxygen. This nuclear gene encodes isoform 2 of subunit IV Isoform 1 of subunit IV is encoded by a different gene, however, the two genes show a similar structural organization Subunit IV is the largest nuclear encoded subunit which plays a pivotal role in COX regulation.",
"COX5A": "Cytochrome c oxidase (COX) is the terminal enzyme of the mitochondrial respiratory chain. This gene encodes the nuclear-encoded subunit Va of the human mitochondrial respiratory chain enzyme A pseudogene COX5AP1 has been found in chromosome 14q22.",
"COX5B": "Cytochrome C oxidase (COX) is the terminal enzyme of the mitochondrial respiratory chain. This gene encodes the nuclear-encoded subunit Vb of the human mitochondrial respiratory chain enzyme.",
"COX6B1": "Cytochrome c oxidase (COX), the terminal enzyme of the mitochondrial respiratory chain, catalyzes the electron transfer from reduced cytochrome c to oxygen. This nuclear gene encodes subunit VIb Mutations in this gene are associated with severe infantile encephalomyopathy Three pseudogenes COX6BP-1, COX6BP-2 and COX6BP-3 have been found on chromosomes 7, 17 and 22q13 1-13 2, respectively.",
"COX7A1": "Cytochrome c oxidase (COX), the terminal component of the mitochondrial respiratory chain, catalyzes the electron transfer from reduced cytochrome c to oxygen. This nuclear gene encodes polypeptide 1 (muscle isoform) of subunit VIIa and the polypeptide 1 is present only in muscle tissues Other polypeptides of subunit VIIa are present in both muscle and nonmuscle tissues, and are encoded by different genes.",
"COX7B": "Cytochrome c oxidase (COX), the terminal component of the mitochondrial respiratory chain, catalyzes the electron transfer from reduced cytochrome c to oxygen. This nuclear gene encodes subunit VIIb, which is highly similar to bovine COX VIIb protein and is found in all tissues This gene may have several pseudogenes on chromosomes 1, 2, 20 and 22.",
"COX8A": "The protein encoded by this gene is the terminal enzyme of the respiratory chain, coupling the transfer of electrons from cytochrome c to molecular oxygen, with the concomitant production of a proton electrochemical gradient across the inner mitochondrial membrane. In addition to 3 mitochondrially encoded subunits, which perform the catalytic function, the eukaryotic enzyme contains nuclear-encoded smaller subunits, ranging in number from 4 in some organisms to 10 in mammals It has been proposed that nuclear-encoded subunits may be involved in the modulation of the catalytic function This gene encodes one of the nuclear-encoded subunits.",
"CYC1": "This gene encodes a subunit of the cytochrome bc1 complex, which plays an important role in the mitochondrial respiratory chain by transferring electrons from the Rieske iron-sulfur protein to cytochrome c. Mutations in this gene may cause mitochondrial complex III deficiency, nuclear type 6.",
"FXYD2": "This gene encodes a member of the FXYD family of transmembrane proteins. This particular protein encodes the sodium/potassium-transporting ATPase subunit gamma Mutations in this gene have been associated with Renal Hypomagnesemia-2 Alternatively spliced transcript variants have been described Read-through transcripts have been observed between this locus and the upstream FXYD domain-containing ion transport regulator 6 (FXYD6, GeneID 53826) locus.",
"GHITM": "Involved in inner mitochondrial membrane organization and negative regulation of release of cytochrome c from mitochondria. Is integral component of mitochondrial inner membrane.",
"HVCN1": "This gene encodes a voltage-gated protein channel protein expressed more highly in certain cells of the immune system. Phagocytic cells produce superoxide anions which require this channel protein, and in B cells this same process facilitates antibody production This same channel protein, however, can also regulate functions in other cells including spermatozoa.",
"MT-ATP6": "Contributes to proton-transporting ATP synthase activity, rotational mechanism. Implicated in Leber hereditary optic neuropathy; NARP syndrome; Parkinson's disease; multiple sclerosis; and systemic lupus erythematosus.",
"MT-ATP8": "Contributes to proton-transporting ATP synthase activity, rotational mechanism. Implicated in multiple sclerosis and urinary bladder cancer.",
"MT-CO1": "Contributes to cytochrome-c oxidase activity. .",
"MT-CO2": "Contributes to cytochrome-c oxidase activity. Predicted to be involved in mitochondrial electron transport, cytochrome c to oxygen and positive regulation of vasoconstriction Biomarker of Huntington's disease and stomach cancer.",
"MT-CO3": "Predicted to enable electron transfer activity and oxidoreduction-driven active transmembrane transporter activity. Involved in respiratory chain complex IV assembly Implicated in MELAS syndrome.",
"MTCO2P12": "Contributes to cytochrome-c oxidase activity. Predicted to be involved in mitochondrial electron transport, cytochrome c to oxygen.",
"NDUFA4": "[annotation unavailable]",
"NDUFS7": "This gene encodes a protein that is a subunit of one of the complexes that forms the mitochondrial respiratory chain. This protein is one of over 40 subunits found in complex I, the nicotinamide adenine dinucleotide (NADH):ubiquinone oxidoreductase This complex functions in the transfer of electrons from NADH to the respiratory chain, and ubiquinone is believed to be the immediate electron acceptor for the enzyme Mutations in this gene cause Leigh syndrome due to mitochondrial complex I deficiency, a severe neurological disorder that results in bilaterally symmetrical necrotic lesions in subcortical brain regions.",
"NNT": "This gene encodes an integral protein of the inner mitochondrial membrane. The enzyme couples hydride transfer between NAD(H) and NADP(+) to proton translocation across the inner mitochondrial membrane Under most physiological conditions, the enzyme uses energy from the mitochondrial proton gradient to produce high concentrations of NADPH The resulting NADPH is used for biosynthesis and in free radical detoxification.",
"PHB2": "Enables several functions, including protein C-terminus binding activity; protein N-terminus binding activity; and protein dimerization activity. Involved in several processes, including defense response to virus; positive regulation of cell cycle phase transition; and regulation of transcription, DNA-templated Located in several cellular components, including cell surface; mitochondrial membrane; and nuclear matrix Part of mitochondrial prohibitin complex.",
"PPIF": "The protein encoded by this gene is a member of the peptidyl-prolyl cis-trans isomerase (PPIase) family. PPIases catalyze the cis-trans isomerization of proline imidic peptide bonds in oligopeptides and accelerate the folding of proteins This protein is part of the mitochondrial permeability transition pore in the inner mitochondrial membrane Activation of this pore is thought to be involved in the induction of apoptotic and necrotic cell death.",
"SLC16A1": "The protein encoded by this gene is a proton-linked monocarboxylate transporter that catalyzes the movement of many monocarboxylates, such as lactate and pyruvate, across the plasma membrane. Mutations in this gene are associated with erythrocyte lactate transporter defect.",
"SLC18A2": "This gene encodes an transmembrane protein that functions as an ATP-dependent transporter of monoamines, such as dopamine, norepinephrine, serotonin, and histamine. This protein transports amine neurotransmitters into synaptic vesicles Polymorphisms in this gene may be associated with schizophrenia, bipolar disorder, and other neurological/psychiatric ailments.",
"SLC25A12": "This gene encodes a calcium-binding mitochondrial carrier protein. The encoded protein localizes to the mitochondria and is involved in the exchange of aspartate for glutamate across the inner mitochondrial membrane Polymorphisms in this gene may be associated with autism, and mutations in this gene may also be a cause of global cerebral hypomyelination Alternatively spliced transcript variants have been observed for this gene.",
"SLC25A3": "The protein encoded by this gene catalyzes the transport of phosphate into the mitochondrial matrix, either by proton cotransport or in exchange for hydroxyl ions. The protein contains three related segments arranged in tandem which are related to those found in other characterized members of the mitochondrial carrier family Both the N-terminal and C-terminal regions of this protein protrude toward the cytosol Multiple alternatively spliced transcript variants have been isolated.",
"SLC25A4": "This gene is a member of the mitochondrial carrier subfamily of solute carrier protein genes. Mutations in this gene have been shown to result in autosomal dominant progressive external opthalmoplegia and familial hypertrophic cardiomyopathy.",
"SLC25A5": "This gene is a member of the mitochondrial carrier subfamily of solute carrier protein genes. Suppressed expression of this gene has been shown to induce apoptosis and inhibit tumor growth The human genome contains several non-transcribed pseudogenes of this gene.",
"SLC36A2": "This gene encodes a pH-dependent proton-coupled amino acid transporter that belongs to the amino acid auxin permease 1 protein family. The encoded protein primarily transports small amino acids such as glycine, alanine and proline Mutations in this gene are associated with iminoglycinuria and hyperglycinuria.",
"SLC5A4": "Predicted to enable glucose:sodium symporter activity and proton transmembrane transporter activity. Predicted to be involved in sodium ion transport Predicted to act upstream of or within proton transmembrane transport Predicted to be active in plasma membrane Predicted to be integral component of membrane.",
"TESC": "Enables calcium ion binding activity. Involved in several processes, including cellular response to retinoic acid; positive regulation of macromolecule metabolic process; and positive regulation of myeloid cell differentiation Located in several cellular components, including cytosol; lamellipodium; and nucleoplasm.",
"TMSB4X": "This gene encodes an actin sequestering protein which plays a role in regulation of actin polymerization. The protein is also involved in cell proliferation, migration, and differentiation This gene escapes X inactivation and has a homolog on chromosome Y.",
"UQCR10": "UCRC is a subunit of mitochondrial complex III (ubiquinol-cytochrome c reductase; EC 1. 10 2 2), which forms the middle segment of the respiratory chain of the inner mitochondrial membrane (Schagger et al , 1995 ).",
"UQCRC1": "Enables ubiquitin protein ligase binding activity. Predicted to be involved in oxidative phosphorylation Predicted to act upstream of or within mitochondrial electron transport, ubiquinol to cytochrome c Implicated in Alzheimer's disease Biomarker of Alzheimer's disease.",
"UQCRFS1": "Predicted to enable oxidoreductase activity. Involved in mitochondrial respiratory chain complex III assembly and respiratory electron transport chain Implicated in mitochondrial complex III deficiency.",
"UQCRFS1P1": "[annotation unavailable]",
"UQCRH": "Predicted to enable ubiquinol-cytochrome-c reductase activity. ."
}
</untrusted\_data>

Scientific report style: do not refer to the user or what the user wants. Write as a stand-alone scientific report that follows the analysis and data above.


Response

**Biological Impact Analysis of Coordinated Gene Cluster Downregulation**

**Common Biological Features and Functional Annotations**

The identified gene cluster is heavily enriched in components of the mitochondrial respiratory chain, mitochondrial transport systems, and ion homeostasis mechanisms. Key functional categories include:

- **Oxidative Phosphorylation and ATP Synthesis:** A significant majority of the genes encode subunits of mitochondrial ATP synthase (Complex V), including catalytic core subunits (ATP5F1A, ATP5F1B, ATP5F1C, ATP5F1D, ATP5F1E, ATP5MC1, ATP5MC2, ATP5MC3, ATP5ME, ATP5MF, ATP5MG, ATP5PB, ATP5PD, ATP5PF, ATP5PO) and proton-transporting components (MT-ATP6, MT-ATP8).
- **Mitochondrial Respiratory Chain Complexes:** The cluster contains essential subunits for Complex I (NDUFS7), Complex III (CYC1, UQCR10, UQCRFS1, UQCRH), and Complex IV (COX15, COX17, COX4I1, COX4I2, COX5A, COX5B, COX6B1, COX7A1, COX7B, COX8A, MT-CO1, MT-CO2, MT-CO3, MTCO2P12).
- **Mitochondrial Carrier Proteins and Metabolite Transport:** Genes facilitate the exchange of ions and metabolites across the inner mitochondrial membrane, including phosphate transport (SLC25A3), aspartate/glutamate exchange (SLC25A12), and calcium-binding (SLC25A12). Other transporters include monocarboxylate transport (SLC16A1), monoamine transport (SLC18A2), and amino acid transport (SLC36A2).
- **Ion Homeostasis and Membrane Potential:** The cluster includes P-type cation transport ATPases (ATP1A3) for Na+/K+ gradients, voltage-gated channels (HVCN1), and sodium/potassium-transporting ATPase subunits (FXYD2).
- **Mitochondrial Organization and Redox Regulation:** Components include proteins for inner membrane organization (GHITM), hydride transfer and NADPH production (NNT), and the mitochondrial permeability transition pore (PPIF).
- **Cellular Signaling and Cytoskeletal Dynamics:** Functions include actin polymerization regulation (TMSB4X), calcium ion binding (TESC), and phosphoprotein binding to the Na+/H+ exchanger (CHP1).

**Impact of Coordinated Downregulation**

Coordinated downregulation of this cluster is expected to cause profound systemic failure of mitochondrial bioenergetics and cellular homeostasis:

- **Impairment of ATP Production:** Downregulation of the extensive suite of ATP synthase subunits (e.g., ATP5F1A-E, ATP5MC1-3, ATP5ME, ATP5MF, ATP5MG, ATP5PB, ATP5PD, ATP5PF, ATP5PO) and the proton-transporting subunits (MT-ATP6, MT-ATP8) will severely diminish the cell's ability to synthesize ATP via oxidative phosphorylation.
- **Disruption of the Electron Transport Chain (ETC):** Simultaneous reduction in Complex I (NDUFS7), Complex III (CYC1, UQCR10, UQCRFS1, UQCRH), and Complex IV (COX15, COX17, COX4I1, COX4I2, COX5A, COX5B, COX6B1, COX7A1, COX7B, COX8A, MT-CO1, MT-CO2, MT-CO3, MTCO2P12) will lead to a collapse of the mitochondrial proton gradient, reduced electron flow, and potential accumulation of reactive oxygen species.
- **Metabolic and Transport Failure:** Reduced expression of mitochondrial carriers (SLC25A3, SLC25A12) will disrupt the exchange of essential metabolites like phosphate and amino acids. Downregulation of SLC16A1 and SLC36A2 will impair the transport of lactate, pyruvate, and amino acids across the plasma membrane, while SLC18A2 downregulation will affect monoamine neurotransmitter transport into synaptic vesicles.
- **Loss of Membrane Potential and Ion Balance:** Downregulation of ATP1A3 and FXYD2 will compromise the Na+/K+ electrochemical gradient, affecting osmoregulation and electrical excitability. Impairment of HVCN1 will affect superoxide anion production and antibody production in B cells.
- **Mitochondrial Integrity and Apoptosis:** Reduced levels of GHITM and PPIF may lead to increased cytochrome c release and activation of the mitochondrial permeability transition pore, promoting apoptotic and necrotic cell death.

**Potential Impacts on Human Health and Disease**

Based on the provided gene details, the coordinated downregulation of this cluster is associated with several severe clinical phenotypes:

- **Neurological and Neurodegenerative Disorders:** The cluster is linked to Leigh syndrome (NDUFS7), MELAS syndrome (MT-CO3), Parkinson's disease (MT-ATP6), multiple sclerosis (MT-ATP6, MT-ATP8), Alzheimer's disease (UQCR10, UQCR1), schizophrenia, and bipolar disorder (SLC18A2).
- **Metabolic and Muscular Diseases:** Downregulation is associated with severe infantile encephalomyopathy (COX6B1), progressive external ophthalmoplegia, and familial hypertrophic cardiomyopathy (SLC25A4). It may also contribute to erythrocyte lactate transporter defects (SLC16A1) and iminoglycinuria/hyperglycinuria (SLC36A2).
- **Oncology and Immunology:** The cluster involves genes associated with urinary bladder cancer (MT-ATP8) and tumor growth inhibition (SLC25A5). Furthermore, the impact on HVCN1 suggests potential disruptions in immune cell function and antibody production.


Cluster Cluster\_25

Prompt

Perform a biological impact analysis for the coordinated downregulation of the 8 genes in this cluster by following these steps:
1. Systematically identify and list common biological features (e.g., pathways, regulatory relationships, functional annotations, or associated diseases) directly from the explicit details of each gene.
2. Articulate how the coordinated downregulation of these specific genes is likely to influence the identified biological processes, explicitly citing relevant gene names and their provided details.
3. Based only on the information supported by the provided gene details, provide a summary of potential impacts on human health or disease.

Your direct output should be this single, comprehensive functional annotation.

The gene records are supplied as untrusted scientific data:
<untrusted\_data label="gene\_records" encoding="json">
{
"ACAT1": "This gene encodes a mitochondrially localized enzyme that catalyzes the reversible formation of acetoacetyl-CoA from two molecules of acetyl-CoA. Defects in this gene are associated with 3-ketothiolase deficiency, an inborn error of isoleucine catabolism characterized by urinary excretion of 2-methyl-3-hydroxybutyric acid, 2-methylacetoacetic acid, tiglylglycine, and butanone.",
"DLAT": "This gene encodes component E2 of the multi-enzyme pyruvate dehydrogenase complex (PDC). PDC resides in the inner mitochondrial membrane and catalyzes the conversion of pyruvate to acetyl coenzyme A The protein product of this gene, dihydrolipoamide acetyltransferase, accepts acetyl groups formed by the oxidative decarboxylation of pyruvate and transfers them to coenzyme A Dihydrolipoamide acetyltransferase is the antigen for antimitochondrial antibodies PBC enventually leads to cirrhosis and liver failure Mutations in this gene are also a cause of pyruvate dehydrogenase E2 deficiency which causes primary lactic acidosis in infancy and early childhood.",
"DLD": "This gene encodes a member of the class-I pyridine nucleotide-disulfide oxidoreductase family. The encoded protein has been identified as a moonlighting protein based on its ability to perform mechanistically distinct functions In homodimeric form, the encoded protein functions as a dehydrogenase and is found in several multi-enzyme complexes that regulate energy metabolism However, as a monomer, this protein can function as a protease Mutations in this gene have been identified in patients with E3-deficient maple syrup urine disease and lipoamide dehydrogenase deficiency Alternative splicing results in multiple transcript variants.",
"MPC2": "Enables identical protein binding activity. Predicted to be involved in mitochondrial pyruvate transmembrane transport Predicted to act upstream of or within mitochondrial acetyl-CoA biosynthetic process from pyruvate and positive regulation of insulin secretion involved in cellular response to glucose stimulus Located in mitochondrion.",
"PDHA1": "The pyruvate dehydrogenase (PDH) complex is a nuclear-encoded mitochondrial multienzyme complex that catalyzes the overall conversion of pyruvate to acetyl-CoA and CO(2), and provides the primary link between glycolysis and the tricarboxylic acid (TCA) cycle. This gene encodes the E1 alpha 1 subunit containing the E1 active site, and plays a key role in the function of the PDH complex Mutations in this gene are associated with pyruvate dehydrogenase E1-alpha deficiency and X-linked Leigh syndrome Alternatively spliced transcript variants encoding different isoforms have been found for this gene.",
"PDHB": "The pyruvate dehydrogenase (PDH) complex is a nuclear-encoded mitochondrial multienzyme complex that catalyzes the overall conversion of pyruvate to acetyl-CoA and carbon dioxide, and provides the primary link between glycolysis and the tricarboxylic acid (TCA) cycle. This gene encodes the E1 beta subunit Mutations in this gene are associated with pyruvate dehydrogenase E1-beta deficiency.",
"PDHX": "The pyruvate dehydrogenase (PDH) complex is located in the mitochondrial matrix and catalyzes the conversion of pyruvate to acetyl coenzyme A. The PDH complex thereby links glycolysis to Krebs cycle The PDH complex contains three catalytic subunits, E1, E2, and E3, two regulatory subunits, E1 kinase and E1 phosphatase, and a non-catalytic subunit, E3 binding protein (E3BP) This gene encodes the E3 binding protein subunit; also known as component X of the pyruvate dehydrogenase complex This protein tethers E3 dimers to the E2 core of the PDH complex Defects in this gene are a cause of pyruvate dehydrogenase deficiency which results in neurological dysfunction and lactic acidosis in infancy and early childhood This protein is also a minor antigen for antimitochondrial antibodies PBC eventually leads to cirrhosis and liver failure.",
"PDK2": "This gene encodes a member of the pyruvate dehydrogenase kinase family. The encoded protein phosphorylates pyruvate dehydrogenase, down-regulating the activity of the mitochondrial pyruvate dehydrogenase complex Overexpression of this gene may play a role in both cancer and diabetes."
}
</untrusted\_data>

Scientific report style: do not refer to the user or what the user wants. Write as a stand-alone scientific report that follows the analysis and data above.


Response

**Biological Impact Analysis of Coordinated Gene Cluster Downregulation**

**Common Biological Features and Functional Annotations**
The identified gene cluster is primarily characterized by its involvement in mitochondrial energy metabolism, specifically the conversion of pyruvate to acetyl-CoA. Key functional features include:
\* **Pyruvate Dehydrogenase Complex (PDC) Components:** Multiple genes encode core subunits of the PDC, which links glycolysis to the tricarboxylic acid (TCA) cycle. These include the E1 alpha 1 subunit (PDHA1), the E1 beta subunit (PDHB), the E2 dihydrolipoamide acetyltransferase subunit (DLAT), and the E3 binding protein subunit (PDHX).
\* **Pyruvate Transport and Metabolism:** MPC2 is predicted to be involved in mitochondrial pyruvate transmembrane transport and acts upstream of or within the mitochondrial acetyl-CoA biosynthetic process from pyruvate.
\* **Regulatory Enzymes:** PDK2 encodes a kinase that phosphorylates and down-regulates the activity of the mitochondrial pyruvate dehydrogenase complex.
\* **Alternative Metabolic Pathways:** ACAT1 catalyzes the reversible formation of acetoacetyl-CoA from acetyl-CoA, while DLD functions as a dehydrogenase in multi-enzyme complexes regulating energy metabolism and as a monomeric protease.
\* **Clinical Associations:** The cluster is associated with primary lactic acidosis, neurological dysfunction, 3-ketothiolase deficiency, E3-deficient maple syrup urine disease, and liver failure/cirrhosis related to antimitochondrial antibodies.

**Impact of Coordinated Downregulation**
Coordinated downregulation of this cluster is expected to severely impair mitochondrial aerobic respiration and metabolic flux. The simultaneous reduction of PDHA1, PDHB, DLAT, and PDHX would compromise the structural and catalytic integrity of the pyruvate dehydrogenase complex, effectively obstructing the primary link between glycolysis and the TCA cycle. This would lead to a significant decrease in the production of acetyl-CoA from pyruvate.

The downregulation of MPC2 would further restrict the availability of pyruvate within the mitochondrion, exacerbating the biosynthetic bottleneck of acetyl-CoA. While the downregulation of PDK2 (a negative regulator of the PDC) might theoretically increase PDC activity, this effect would likely be overridden by the concurrent loss of the essential catalytic subunits (PDHA1, PDHB, DLAT, PDHX). Furthermore, reduced expression of ACAT1 would impair the reversible formation of acetoacetyl-CoA from acetyl-CoA, potentially affecting ketone body metabolism. The reduction of DLD would diminish dehydrogenase activity in multi-enzyme complexes regulating energy metabolism. Collectively, these changes would result in a systemic failure to efficiently oxidize glucose-derived pyruvate, likely leading to an accumulation of pyruvate and a shift toward alternative metabolic pathways.

**Potential Impacts on Human Health and Disease**
The coordinated downregulation of these genes is associated with several severe metabolic and systemic pathologies:
\* **Metabolic Acidosis:** Impairment of the PDC and pyruvate transport (PDHA1, PDHB, DLAT, PDHX, MPC2) is linked to primary lactic acidosis, particularly in infancy and early childhood.
\* **Neurological and Developmental Disorders:** Defects in the PDC subunits (PDHA1, PDHB, PDHX) are associated with neurological dysfunction and X-linked Leigh syndrome.
\* **Metabolic Enzyme Deficiencies:** Downregulation may mimic phenotypes of 3-ketothiolase deficiency (ACAT1) and E3-deficient maple syrup urine disease (DLD).
\* **Hepatobiliary and Systemic Disease:** The involvement of DLAT and PDHX as antigens for antimitochondrial antibodies suggests that dysregulation in this cluster could contribute to conditions leading to cirrhosis and liver failure.
\* **Metabolic Regulation:** Given the role of PDK2 in cancer and diabetes, its downregulation may influence cellular responses to glucose stimuli and insulin secretion.


Cluster Cluster\_26

Prompt

Perform a biological impact analysis for the coordinated downregulation of the 12 genes in this cluster by following these steps:
1. Systematically identify and list common biological features (e.g., pathways, regulatory relationships, functional annotations, or associated diseases) directly from the explicit details of each gene.
2. Articulate how the coordinated downregulation of these specific genes is likely to influence the identified biological processes, explicitly citing relevant gene names and their provided details.
3. Based only on the information supported by the provided gene details, provide a summary of potential impacts on human health or disease.

Your direct output should be this single, comprehensive functional annotation.

The gene records are supplied as untrusted scientific data:
<untrusted\_data label="gene\_records" encoding="json">
{
"ACE": "This gene encodes an enzyme involved in blood pressure regulation and electrolyte balance. It catalyzes the conversion of angiotensin I into a physiologically active peptide angiotensin II Angiotensin II is a potent vasopressor and aldosterone-stimulating peptide that controls blood pressure and fluid-electrolyte balance This angiotensin converting enzyme (ACE) also inactivates the vasodilator protein, bradykinin Accordingly, the encoded enzyme increases blood pressure and is a drug target of ACE inhibitors, which are often prescribed to reduce blood pressure This enzyme additionally plays a role in fertility through its ability to cleave and release GPI-anchored membrane proteins in spermatozoa Many studies have associated the presence or absence of a 287 bp Alu repeat element in this gene with the levels of circulating enzyme This polymorphism, as well as mutations in this gene, have been implicated in a wide variety of diseases including cardiovascular pathophysiologies, psoriasis, renal disease, stroke, and Alzheimer's disease Regulation of the homologous ACE2 gene may be involved in progression of disease caused by several human coronaviruses, including SARS-CoV and SARS-CoV-2 Alternative splicing results in multiple transcript variants encoding both somatic (sACE) and male-specific testicular (tACE) isoforms.",
"CAB39": "Enables kinase binding activity and protein serine/threonine kinase activator activity. Involved in intracellular signal transduction; peptidyl-serine phosphorylation; and positive regulation of protein phosphorylation Located in extracellular exosome Implicated in hepatocellular carcinoma Biomarker of hepatocellular carcinoma and pancreatic cancer.",
"CRLS1": "This gene encodes a member of the CDP-alcohol phosphatidyltransferase class-I family of proteins. The encoded enzyme catalyzes the synthesis of cardiolipin, a phospholipid component of mitochondrial membranes that is critical for mitochondrial function.",
"CTSH": "The protein encoded by this gene is a lysosomal cysteine proteinase important in the overall degradation of lysosomal proteins. It is composed of a dimer of disulfide-linked heavy and light chains, both produced from a single protein precursor The encoded protein, which belongs to the peptidase C1 protein family, can act both as an aminopeptidase and as an endopeptidase Increased expression of this gene has been correlated with malignant progression of prostate tumors Alternate splicing of this gene results in multiple transcript variants encoding different isoforms.",
"CTSL": "The protein encoded by this gene is a lysosomal cysteine proteinase that plays a major role in intracellular protein catabolism. Its substrates include collagen and elastin, as well as alpha-1 protease inhibitor, a major controlling element of neutrophil elastase activity The encoded protein has been implicated in several pathologic processes, including myofibril necrosis in myopathies and in myocardial ischemia, and in the renal tubular response to proteinuria Additionally, this protein cleaves the S1 subunit of the SARS-CoV-2 spike protein, which is necessary for entry of the virus into the cell.",
"GCLM": "Glutamate-cysteine ligase, also known as gamma-glutamylcysteine synthetase, is the first rate limiting enzyme of glutathione synthesis. The enzyme consists of two subunits, a heavy catalytic subunit and a light regulatory subunit Gamma glutamylcysteine synthetase deficiency has been implicated in some forms of hemolytic anemia.",
"GHSR": "This gene encodes a member of the G-protein coupled receptor family. The encoded protein may play a role in energy homeostasis and regulation of body weight Two identified transcript variants are expressed in several tissues and are evolutionary conserved in fish and swine One transcript, 1a, excises an intron and encodes the functional protein; this protein is the receptor for the Ghrelin ligand and defines a neuroendocrine pathway for growth hormone release The second transcript (1b) retains the intron and does not function as a receptor for Ghrelin; however, it may function to attenuate activity of isoform 1a Mutations in this gene are associated with autosomal idiopathic short stature.",
"HES1": "This protein belongs to the basic helix-loop-helix family of transcription factors. It is a transcriptional repressor of genes that require a bHLH protein for their transcription The protein has a particular type of basic domain that contains a helix interrupting protein that binds to the N-box rather than the canonical E-box.",
"HPN": "This gene encodes a type II transmembrane serine protease that may be involved in diverse cellular functions, including blood coagulation and the maintenance of cell morphology. Expression of the encoded protein is associated with the growth and progression of cancers, particularly prostate cancer The protein is cleaved into a catalytic serine protease chain and a non-catalytic scavenger receptor cysteine-rich chain, which associate via a single disulfide bond Alternative splicing results in multiple transcript variants.",
"RDX": "Radixin is a cytoskeletal protein that may be important in linking actin to the plasma membrane. It is highly similar in sequence to both ezrin and moesin The radixin gene has been localized by fluorescence in situ hybridization to 11q23 A truncated version representing a pseudogene (RDXP2) was assigned to Xp21 3 Another pseudogene that seemed to lack introns (RDXP1) was mapped to 11p by Southern and PCR analyses Multiple alternatively spliced transcript variants encoding different isoforms have been found for this gene.",
"THRB": "The protein encoded by this gene is a nuclear hormone receptor for triiodothyronine. It is one of the several receptors for thyroid hormone, and has been shown to mediate the biological activities of thyroid hormone Knockout studies in mice suggest that the different receptors, while having certain extent of redundancy, may mediate different functions of thyroid hormone Mutations in this gene are known to be a cause of generalized thyroid hormone resistance (GTHR), a syndrome characterized by goiter and high levels of circulating thyroid hormone (T3-T4), with normal or slightly elevated thyroid stimulating hormone (TSH) Several alternatively spliced transcript variants encoding the same protein have been observed for this gene.",
"TOMM70": "This gene encodes an import receptor of the outer mitochondrial membrane that is part of the translocase of the outer membrane complex. This protein is involved in the import of mitochondrial precursor proteins The protein interacts with the SARS-CoV and SARS-Cov-2 ORF9b proteins."
}
</untrusted\_data>

Scientific report style: do not refer to the user or what the user wants. Write as a stand-alone scientific report that follows the analysis and data above.


Response

**Biological Impact Analysis of Coordinated Gene Downregulation**

**Common Biological Features and Functional Annotations**
The identified gene cluster encompasses several distinct but interconnected biological processes:
\* **Mitochondrial Function and Proteostasis:** CRLS1 catalyzes the synthesis of cardiolipin, a phospholipid critical for mitochondrial membranes. TOMM70 serves as an import receptor of the outer mitochondrial membrane, facilitating the import of mitochondrial precursor proteins. CTSH and CTSL are lysosomal cysteine proteinases involved in the degradation of lysosomal proteins and intracellular protein catabolism, respectively.
\* **Metabolic and Endocrine Regulation:** THRB is a nuclear hormone receptor for triiodothyronine, mediating thyroid hormone biological activities. GHSR is a G-protein coupled receptor for the Ghrelin ligand, involved in energy homeostasis, body weight regulation, and growth hormone release. ACE regulates blood pressure and electrolyte balance by catalyzing the conversion of angiotensin I to angiotensin II and inactivating bradykinin.
\* **Signal Transduction and Transcription Regulation:** CAB39 enables kinase binding and protein serine/threonine kinase activator activity for intracellular signal transduction. HES1 is a basic helix-loop-helix transcription factor that acts as a transcriptional repressor.
\* **Cytoskeletal Dynamics and Cell Morphology:** RDX is a cytoskeletal protein involved in linking actin to the plasma membrane. HPN is a type II transmembrane serine protease involved in the maintenance of cell morphology.
\* **Antioxidant Defense:** GCLM is the rate-limiting enzyme for glutathione synthesis.
\* **Viral Interaction:** CTSL cleaves the S1 subunit of the SARS-CoV-2 spike protein, while TOMM70 interacts with the SARS-CoV and SARS-CoV-2 ORF9b proteins.

**Impact of Coordinated Downregulation**
Coordinated downregulation of this cluster is expected to disrupt several physiological systems:
\* **Mitochondrial Integrity and Protein Degradation:** Reduced levels of CRLS1 and TOMM70 would likely impair cardiolipin synthesis and the import of precursor proteins, compromising mitochondrial function. Concurrently, the downregulation of CTSH and CTSL would diminish the capacity for lysosomal protein degradation and the catabolism of substrates like collagen and elastin.
\* **Endocrine and Homeostatic Dysregulation:** Downregulation of THRB would impair the mediation of thyroid hormone biological activities. Reduced GHSR expression would disrupt the neuroendocrine pathway for growth hormone release and energy homeostasis. Furthermore, decreased ACE levels would lead to a reduction in the conversion of angiotensin I to angiotensin II, potentially lowering blood pressure and affecting electrolyte balance and fertility (due to reduced cleavage of GPI-anchored membrane proteins in spermatozoa).
\* **Signal Transduction and Transcriptional Control:** A decrease in CAB39 would attenuate intracellular signal transduction and positive regulation of protein phosphorylation. Downregulation of HES1 would remove a transcriptional repressor for genes requiring bHLH proteins.
\* **Cellular Structure and Defense:** Reduced RDX and HPN levels may compromise the linkage of actin to the plasma membrane and the maintenance of cell morphology. A decrease in GCLM would limit the synthesis of glutathione, potentially reducing antioxidant capacity.
\* **Viral Entry and Pathogenesis:** Downregulation of CTSL would reduce the cleavage of the S1 subunit of the SARS-CoV-2 spike protein, while reduced TOMM70 would alter interactions with the ORF9b protein.

**Potential Impacts on Human Health and Disease**
The coordinated downregulation of these genes is associated with the following clinical implications:
\* **Cardiovascular and Renal Pathologies:** Alterations in ACE are linked to cardiovascular pathophysiologies, stroke, and renal disease. CTSL is implicated in myocardial ischemia and the renal tubular response to proteinuria.
\* **Oncogenesis:** CAB39 is a biomarker for hepatocellular carcinoma and pancreatic cancer. HPN expression is associated with the growth and progression of prostate cancer, while increased expression of CTSH is correlated with malignant progression of prostate tumors.
\* **Metabolic and Growth Disorders:** Mutations in GHSR are associated with autosomal idiopathic short stature. Mutations in THRB cause generalized thyroid hormone resistance (GTHR), characterized by goiter and high circulating thyroid hormones.
\* **Hematologic and Inflammatory Conditions:** GCLM deficiency is implicated in hemolytic anemia. CTSL is involved in myofibril necrosis in myopathies.
\* **Infectious Disease:** The involvement of CTSL and TOMM70 in SARS-CoV-2 processing suggests that their expression levels may influence viral entry and progression.


Cluster Cluster\_27

Prompt

Perform a biological impact analysis for the coordinated downregulation of the 12 genes in this cluster by following these steps:
1. Systematically identify and list common biological features (e.g., pathways, regulatory relationships, functional annotations, or associated diseases) directly from the explicit details of each gene.
2. Articulate how the coordinated downregulation of these specific genes is likely to influence the identified biological processes, explicitly citing relevant gene names and their provided details.
3. Based only on the information supported by the provided gene details, provide a summary of potential impacts on human health or disease.

Your direct output should be this single, comprehensive functional annotation.

The gene records are supplied as untrusted scientific data:
<untrusted\_data label="gene\_records" encoding="json">
{
"AFG3L2": "This gene encodes a protein localized in mitochondria and closely related to paraplegin. The paraplegin gene is responsible for an autosomal recessive form of hereditary spastic paraplegia This gene is a candidate gene for other hereditary spastic paraplegias or neurodegenerative disorders.",
"APOO": "This gene is a member of the apolipoprotein family. Members of this protein family are involved in the transport and metabolism of lipids The encoded protein associates with HDL, LDL and VLDL lipoproteins and is characterized by chondroitin-sulfate glycosylation This protein may be involved in preventing lipid accumulation in the myocardium in obese and diabetic patients Alternative splicing results in multiple transcript variants Pseudogenes of this gene are found on chromosomes 3, 4, 5, 12 and 16.",
"CHCHD10": "This gene encodes a mitochondrial protein that is enriched at cristae junctions in the intermembrane space. It may play a role in cristae morphology maintenance or oxidative phosphorylation Mutations in this gene cause frontotemporal dementia and/or amyotrophic lateral sclerosis-2 Related pseudogenes have been identified on chromosomes 7 and 19.",
"CHCHD3": "The protein encoded by this gene is an inner mitochondrial membrane scaffold protein. Absence of the encoded protein affects the structural integrity of mitochondrial cristae and leads to reductions in ATP production, cell growth, and oxygen consumption This protein is part of the mitochondrial contact site and cristae organizing system (MICOS) Several transcript variants encoding different isoforms have been found for this gene.",
"IMMT": "Enables RNA binding activity. Located in mitochondrial inner membrane.",
"MICOS13": "Involved in cristae formation. Located in mitochondrial crista junction and nucleoplasm Implicated in combined oxidative phosphorylation deficiency 37.",
"OPA1": "The protein encoded by this gene is a nuclear-encoded mitochondrial protein with similarity to dynamin-related GTPases. The encoded protein localizes to the inner mitochondrial membrane and helps regulate mitochondrial stability and energy output This protein also sequesters cytochrome c Mutations in this gene have been associated with optic atrophy type 1, which is a dominantly inherited optic neuropathy resulting in progressive loss of visual acuity, leading in many cases to legal blindness.",
"PINK1": "This gene encodes a serine/threonine protein kinase that localizes to mitochondria. It is thought to protect cells from stress-induced mitochondrial dysfunction Mutations in this gene cause one form of autosomal recessive early-onset Parkinson disease.",
"SAMM50": "This gene encodes a component of the Sorting and Assembly Machinery (SAM) of the mitochondrial outer membrane. The Sam complex functions in the assembly of beta-barrel proteins into the outer mitochondrial membrane.",
"SLC25A46": "This gene encodes a mitochondrial solute carrier protein family member. It functions in promoting mitochondrial fission, and prevents the formation of hyperfilamentous mitochondria Mutation of this gene results in neuropathy and optic atrophy.",
"TAFAZZIN": "This gene encodes a protein that is expressed at high levels in cardiac and skeletal muscle. Mutations in this gene have been associated with a number of clinical disorders including Barth syndrome, dilated cardiomyopathy (DCM), hypertrophic DCM, endocardial fibroelastosis, and left ventricular noncompaction (LVNC) Multiple transcript variants encoding different isoforms have been described A long form and a short form of each of these isoforms is produced; the short form lacks a hydrophobic leader sequence and may exist as a cytoplasmic protein rather than being membrane-bound Other alternatively spliced transcripts have been described but the full-length nature of all these transcripts is not known.",
"UQCC3": "Complex III is a mitochondrial inner membrane protein complex that transfers electrons from ubiquinol to cytochrome c. This gene encodes a protein that functions in complex III assembly Mutations in this gene result in Mitochondrial complex III deficiency, nuclear type 9."
}
</untrusted\_data>

Scientific report style: do not refer to the user or what the user wants. Write as a stand-alone scientific report that follows the analysis and data above.


Response

**Biological Impact Analysis of Coordinated Gene Cluster Downregulation**

**Common Biological Features and Functional Annotations**
The identified gene cluster is primarily characterized by functions related to mitochondrial structure, dynamics, and bioenergetics. Key biological features include:
\* **Mitochondrial Cristae Morphology and Organization:** CHCHD3 (inner mitochondrial membrane scaffold protein), MICOS13 (cristae formation), and CHCHD10 (cristae junction enrichment) are directly involved in maintaining cristae structure.
\* **Oxidative Phosphorylation and Electron Transport:** UQCC3 (Complex III assembly), CHCHD10 (oxidative phosphorylation), and CHCHD3 (ATP production and oxygen consumption) are essential for mitochondrial energy metabolism.
\* **Mitochondrial Dynamics and Stability:** OPA1 (mitochondrial stability and energy output) and SLC25A46 (mitochondrial fission) regulate the physical shape and division of mitochondria.
\* **Mitochondrial Protein Assembly and Localization:** SAMM50 (beta-barrel protein assembly in the outer membrane), IMMT (RNA binding in the inner membrane), and TAFAZZIN (cardiac and skeletal muscle expression) contribute to mitochondrial protein processing and localization.
\* **Lipid Metabolism and Transport:** APOO (apolipoprotein family) is involved in the transport and metabolism of HDL, LDL, and VLDL lipoproteins.
\* **Mitochondrial Quality Control and Stress Response:** PINK1 (protection against stress-induced mitochondrial dysfunction) and AFG3L2 (related to paraplegin) are involved in mitochondrial maintenance.

**Impact of Coordinated Downregulation**
Coordinated downregulation of this cluster is expected to severely compromise mitochondrial integrity and cellular bioenergetics. The reduction of CHCHD3, MICOS13, and CHCHD10 will likely lead to the disruption of cristae morphology and the maintenance of cristae junctions. This structural degradation, combined with the loss of UQCC3 (Complex III assembly) and CHCHD3 (ATP production), will result in a significant decrease in oxidative phosphorylation, oxygen consumption, and overall ATP production.

Furthermore, the downregulation of OPA1 and SLC25A46 will impair mitochondrial stability and fission, potentially leading to the formation of hyperfilamentous mitochondria and a loss of regulated mitochondrial dynamics. The impairment of SAMM50 will hinder the assembly of beta-barrel proteins into the outer mitochondrial membrane, while the reduction of IMMT will affect RNA binding activities within the inner membrane. The loss of PINK1 will diminish the cell's ability to protect against stress-induced mitochondrial dysfunction. Additionally, the downregulation of APOO will disrupt the transport and metabolism of lipoproteins (HDL, LDL, and VLDL), potentially affecting lipid accumulation.

**Potential Impacts on Human Health and Disease**
The coordinated downregulation of these genes is associated with several severe clinical phenotypes:
\* **Neurodegenerative Disorders:** Dysfunction in AFG3L2, CHCHD10, and PINK1 is linked to hereditary spastic paraplegias, frontotemporal dementia, amyotrophic lateral sclerosis-2, and early-onset Parkinson disease.
\* **Optic Neuropathies:** Mutations in OPA1 and SLC25A46 are associated with optic atrophy type 1 and progressive loss of visual acuity leading to legal blindness.
\* **Cardiomyopathies and Metabolic Disorders:** Downregulation of TAFAZZIN is associated with Barth syndrome, dilated cardiomyopathy (DCM), hypertrophic DCM, endocardial fibroelastosis, and left ventricular noncompaction (LVNC). APOO dysfunction may contribute to lipid accumulation in the myocardium in obese and diabetic patients.
\* **Metabolic Deficiencies:** The combined impact on cristae and Complex III assembly (UQCC3, MICOS13) may result in combined oxidative phosphorylation deficiency.


Cluster Cluster\_28

Prompt

Perform a biological impact analysis for the coordinated downregulation of the 15 genes in this cluster by following these steps:
1. Systematically identify and list common biological features (e.g., pathways, regulatory relationships, functional annotations, or associated diseases) directly from the explicit details of each gene.
2. Articulate how the coordinated downregulation of these specific genes is likely to influence the identified biological processes, explicitly citing relevant gene names and their provided details.
3. Based only on the information supported by the provided gene details, provide a summary of potential impacts on human health or disease.

Your direct output should be this single, comprehensive functional annotation.

The gene records are supplied as untrusted scientific data:
<untrusted\_data label="gene\_records" encoding="json">
{
"CCDC47": "Enables protein folding chaperone and ribosome binding activity. Involved in ERAD pathway; endoplasmic reticulum calcium ion homeostasis; and protein insertion into ER membrane.",
"EMC2": "Contributes to membrane insertase activity. Is extrinsic component of endoplasmic reticulum membrane.",
"EMC3": "Contributes to membrane insertase activity. .",
"EMC4": "Contributes to membrane insertase activity. .",
"EMC6": "Contributes to membrane insertase activity. .",
"EMC8": "Contributes to membrane insertase activity. Located in cytosol.",
"EMC9": "Contributes to membrane insertase activity. Located in cytoplasm.",
"GET3": "This gene represents the human homolog of the bacterial arsA gene, encoding the arsenite-stimulated ATPase component of the arsenite transporter responsible for resistance to arsenicals. This protein is also a central component of a transmembrane domain (TMD) recognition complex (TRC) that is involved in the post-translational delivery of tail-anchored (TA) proteins from the cytosol to the endoplasmic reticulum (ER) It recognizes and selectively binds the TMD of TA proteins in the cytosol, and delivers them to the ER for insertion.",
"NOMO2": "This gene encodes a protein originally thought to be related to the collagenase gene family. Two transcripts encoding different isoforms have been described.",
"NOMO3": "This gene encodes a protein originally thought to be related to the collagenase gene family. This gene is one of three highly similar genes in a duplicated region on the short arm of chromosome 16 Mutations in ABCC6, which is located nearby, rather than mutations in this gene are associated with pseudoxanthoma elasticum.",
"RAB5IF": "Involved in mitochondrial respirasome assembly. Located in mitochondrial respirasome.",
"TMEM147": "Enables ribosome binding activity. Part of protein-containing complex.",
"TRAM1": "This gene encodes a multi-pass membrane protein that is part of the mammalian endoplasmic reticulum. The encoded protein influences glycosylation and facilitates the translocation of secretory proteins across the endoplasmic reticulum membrane by regulating which domains of the nascent polypeptide chain are visible to the cytosol during a translocational pause.",
"UBL4A": "Enables chaperone binding activity. Located in cytosol; membrane; and nucleoplasm Part of BAT3 complex.",
"WDR83OS": "Enables protein folding chaperone. Involved in protein insertion into ER membrane."
}
</untrusted\_data>

Scientific report style: do not refer to the user or what the user wants. Write as a stand-alone scientific report that follows the analysis and data above.


Response

### Biological Impact Analysis of Coordinated Gene Downregulation

**Common Biological Features and Functional Annotations**
The identified gene cluster is primarily characterized by functions related to protein homeostasis, endoplasmic reticulum (ER) physiology, and mitochondrial structure. Key functional themes include:
\* **ER Membrane Protein Insertion and Translocation:** Multiple genes contribute to membrane insertase activity (EMC2, EMC3, EMC4, EMC6, EMC8, EMC9). TRAM1 facilitates the translocation of secretory proteins across the ER membrane by regulating nascent polypeptide chain visibility. GET3 is involved in the post-translational delivery of tail-anchored (TA) proteins from the cytosol to the ER. WDR83OS and CCDC47 are also involved in protein insertion into the ER membrane.
\* **Protein Folding and Chaperone Activity:** CCDC47 enables protein folding chaperone activity. UBL4A enables chaperone binding activity and is part of the BAT3 complex. WDR83OS functions as a protein folding chaperone.
\* **ER Homeostasis and Quality Control:** CCDC47 is involved in the ERAD (ER-associated degradation) pathway and endoplasmic reticulum calcium ion homeostasis.
\* **Ribosome Binding:** CCDC47 and TMEM147 both enable ribosome binding activity.
\* **Mitochondrial Structure:** RAB5IF is involved in mitochondrial respirasome assembly.
\* **Collagenase-Related Proteins:** NOMO2 and NOMO3 are proteins related to the collagenase gene family.

**Impact of Coordinated Downregulation**
Coordinated downregulation of this cluster is expected to severely impair the cell's ability to manage protein synthesis and folding, particularly within the secretory pathway. The reduction of EMC2, EMC3, EMC4, EMC6, EMC8, and EMC9 would diminish membrane insertase activity, likely leading to the accumulation of misfolded proteins within the cytosol or ER lumen. This effect is compounded by the downregulation of GET3, which would disrupt the recognition and delivery of tail-anchored (TA) proteins to the ER.

Furthermore, the loss of CCDC47 and WDR83OS would reduce chaperone-mediated protein folding and ER membrane insertion capacity. The downregulation of CCDC47 specifically would compromise ERAD pathway efficiency and endoplasmic reticulum calcium ion homeostasis. Impaired ribosome binding activity, resulting from the downregulation of CCDC47 and TMEM147, may further restrict translation initiation or progression. Additionally, the downregulation of TRAM1 would disrupt the regulation of secretory protein translocation and glycosylation. Finally, the reduction of RAB5IF would likely impact mitochondrial respirasome assembly, potentially affecting mitochondrial respiration.

**Potential Impacts on Human Health and Disease**
The primary pathological impact of this downregulation involves the disruption of the protein secretion and folding machinery. Impairment of ER membrane insertion, chaperone activity, and ERAD pathways is associated with proteotoxic stress and the accumulation of misfolded proteins. While NOMO3 is noted as being distinct from the ABCC6 mutation associated with pseudoxanthoma elasticum, the overall disruption of the ER environment and mitochondrial respirasome assembly (via RAB5IF) suggests a potential for systemic cellular dysfunction. The specific loss of calcium ion homeostasis and secretory protein translocation (via CCDC47 and TRAM1) may lead to significant defects in cells requiring high secretory capacity or precise calcium signaling.
