## Supplementary figures and images for "CoreEnrich: A Local LLM-Assisted Tool for Interpreting GSEA Results"

### silhouette_scores_global_23_sets.png

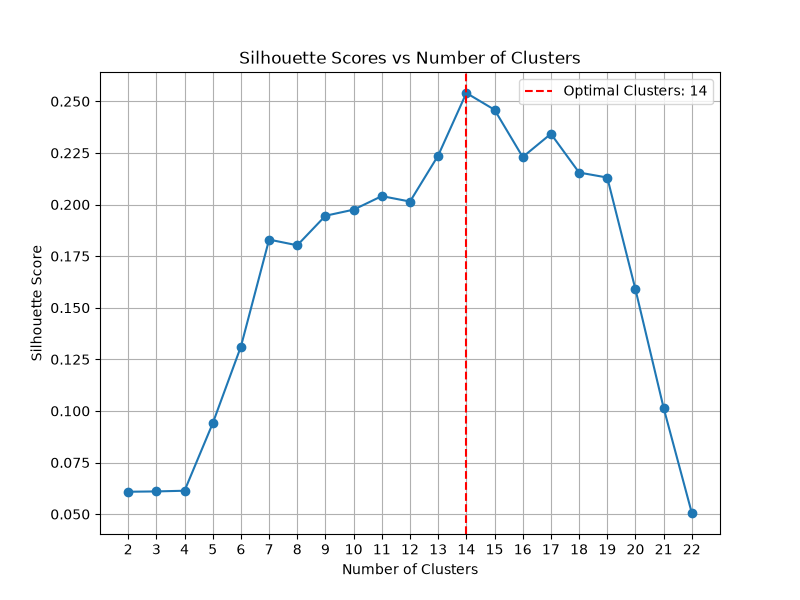

### silhouette_scores_global_41_sets.png

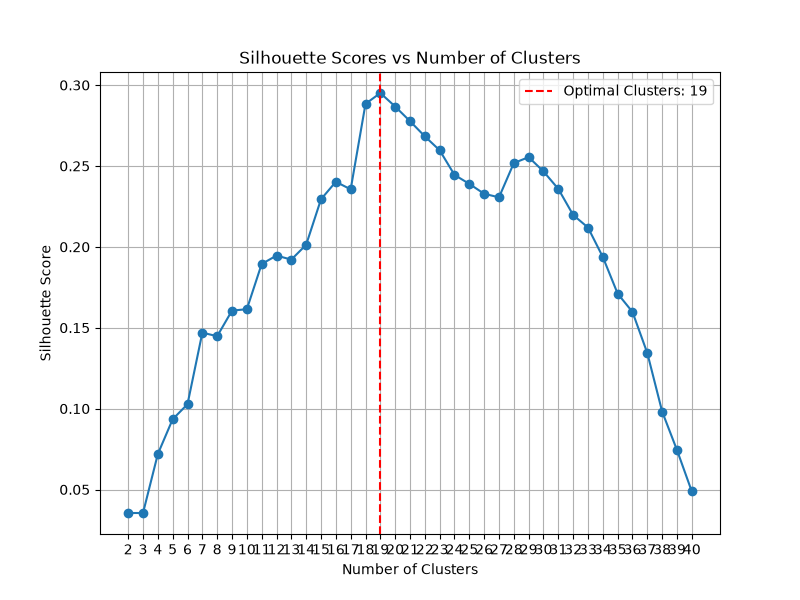

### silhouette_scores_global_46_sets.png

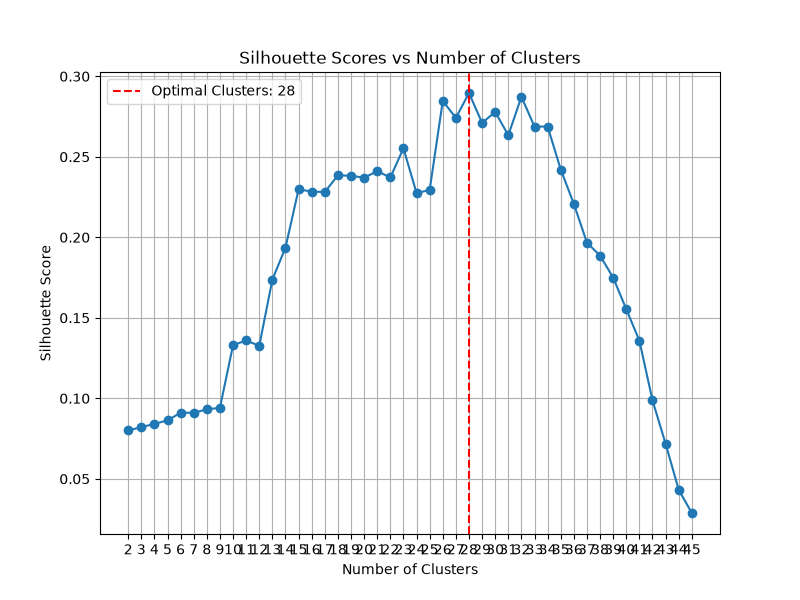
